# Recent introgression is absorbing a genomically eroded relict population of European catfish (*Silurus glanis*)

**DOI:** 10.64898/2026.12.22.776094

**Authors:** Hendrik-Jan Megens, Remko Verspui, Jan Kamman, Niels Brevé, Jan Kranenbarg, Bart Schaub, Mike Dijkstra, Martijn van der Bent, Bert Dibbits, Jacco van Rijssel, Mirte Bosse, Reindert Nijland

## Abstract

Small, isolated populations can persist despite severe genomic erosion, but renewed contact with differentiated conspecifics may rapidly transform their diversity and identity. The Westeinderplassen (the Netherlands) has long harboured a relict population of European catfish (*Silurus glanis*) at the species’ northwestern range margin; estimated catfish abundance in the lake roughly quadrupled within a decade. We sequenced 43 fish with Oxford Nanopore technology, assembled a new reference genome, and analysed nuclear structure, heterozygosity, mitogenomes and phased haplotype sharing. Five large fish (111–148 cm) were nearly homozygous across most of the genome, consistent with prolonged isolation and a very small effective population size; we interpret them as survivors of the relict population. In contrast, one fish, exceptionally long for this lake (178 cm), carried a highly heterozygous, strongly divergent genome with almost no relict-like haplotypes; we interpret it as a representative of an external lineage. Thirty-seven fish (86%) were admixed: 26 combined relict-like ancestry with this external background and 11 carried additional external ancestry. The exceptional longevity of European catfish allowed us to observe surviving relict-like adults alongside several generations of admixed fish, including F1-like individuals, intercrosses and backcrosses. Long ancestry tracts indicate that substantial introgression occurred within the past few generations. All 16 fish shorter than 70 cm were later-generation admixed. All five relict-like fish shared a mitochondrial haplogroup markedly divergent from the 11 published *S. glanis* mitogenomes examined, whereas the other haplogroups closely matched published sequences. This divergent maternal lineage may represent a remnant of a formerly more widespread northwestern European lineage. Gene flow has increased heterozygosity in admixed descendants and may alleviate the effects of recessive genetic load. Yet the demographic expansion of European catfish appears to coincide with the genomic absorption of the relict population, whose ancestry persists widely among admixed descendants. Conservation must now balance protecting the surviving relict-like adults, retaining relict ancestry among admixed fish and managing an expanding top predator.

## Introduction

Small and isolated populations are expected to lose genetic diversity through genetic drift as effective population size declines (Frankham, 1995). Increased mating among relatives can further expose recessive deleterious variation and contribute to inbreeding depression, with potential consequences for survival, reproduction and population growth (Bertorelle et al., 2022; Hedrick & Garcia-Dorado, 2016). Yet these effects can remain difficult to recognise in natural populations, particularly in long-lived species that may persist for many generations despite substantial genomic erosion (Gargiulo et al., 2025). Renewed contact with genetically differentiated conspecifics can rapidly alter this situation. Gene flow may restore genetic diversity and reduce the expression of deleterious recessive alleles, potentially resulting in genetic rescue (Bell et al., 2019; Frankham, 2015; Todesco et al., 2016). At the same time, it can erode the genetic distinctiveness of the recipient population.

The European catfish, *Silurus glanis*, provides an unusual system in which to examine these processes. The species is native to large parts of central and eastern Europe and western Asia, but has expanded considerably through western Europe during recent decades, aided by deliberate introductions, escapes, secondary dispersal and increasingly suitable environmental conditions (Baer et al., 2025; Copp et al., 2009; Cucherousset et al., 2018). The situation in the Netherlands differs from that in much of this recently colonised range. Archaeological remains demonstrate the presence of *S. glanis* in the region several millennia ago, while historical sources document its continued occurrence in the western Netherlands into the early modern period (Boeseman, 1975; Brinkhuizen, 1979; Kranenbarg et al., 2026; Van Neer & Ervynck, 2009). By the nineteenth century, the Haarlemmermeer region had become the principal refuge of a relict population at the northwestern margin of the species’ range.

Records of European catfish in Dutch rivers increased markedly from the 1990s onwards (Brevé et al., 2014; Kranenbarg et al., 2026; van Aalderen & Beelen, 2011). The species now occurs in all major Dutch rivers and increasingly in smaller connected waters (Claus et al., 2021; Kranenbarg et al., 2022; Romeijn, 2022). Releases, escapes from aquaculture and subsequent dispersal through connected water systems probably all contributed to this expansion (Copp et al., 2009; Cucherousset et al., 2018; Franquet et al., 2025; Hutchings, 2014; van Emmerik, 2009). The precise origins of many Dutch populations remain unknown.

The Haarlemmermeer was drained between 1848 and 1852, eliminating a large area of aquatic habitat (Boeseman, 1975; Lubach, 1854). The adjacent Westeinderplassen subsequently became the dominant source of reported catches in the region (Kranenbarg et al., 2026). Westeinderplassen catfish were reported to have a relatively small adult body size and distinctive morphology, including shorter barbels (Boeseman, 1975; Hoorweg et al., 2014).

The Westeinderplassen catfish population changed markedly in the decade following the 2012–2013 survey. A mark–recapture survey in 2022 estimated approximately 3,200 catfish larger than 25 cm, roughly four times the estimate for 2012–2013 obtained by reanalysing the earlier data with the same method (Derks et al., 2022; Hoorweg et al., 2014). Recruitment was substantial, and reports of catfish also increased throughout connected waters of the Rijnland system.

Slow growth had traditionally been considered characteristic of Westeinderplassen catfish, fish much longer than 150 cm were rare, although this length is commonly surpassed elsewhere, and reports of catfish over 2 m were increasing in the Netherlands (Hoorman, 2016; Kranenbarg et al., 2026). Long-term recaptures confirmed low annual growth rates, particularly in large adults. The comparison between 2012–2013 and 2022 did not demonstrate an increase in somatic growth rate or maximum body size (Derks et al., 2022).

A population-genetic study based on ten microsatellite loci showed that Westeinderplassen catfish contained less genetic variation than fish from the rivers Meuse and Oude IJssel and were genetically differentiated from these riverine populations (Vroom et al., 2016). Unexpectedly, the Westeinderplassen sample itself separated into two genetic clusters. In one cluster, no adult individuals larger than 70 cm were sampled, whereas the other included fish up to 159 cm. The available markers could not distinguish local subdivision from recent introgression or establish whether external input involved a single source or several genomic backgrounds.

The combination of historical isolation, recent demographic change and exceptional longevity makes the Westeinderplassen particularly suitable for genomic investigation of recent population history. Sexual maturity is generally reported from approximately four to seven years, and individuals in slow-growing peripheral populations may survive for more than 50 years (Alp et al., 2004; Bergström et al., 2022; Copp et al., 2009). Fish born before the recent expansion may therefore remain present alongside first-generation crosses and later admixed generations. Whole-genome data provide substantially greater resolution than sparse marker panels to characterise genome-wide diversity, ancestry and haplotype sharing, and thereby to distinguish long-term population structure from recent introgression (Allendorf et al., 2010; Holborn et al., 2025; Segelbacher et al., 2022).

Our primary objectives were to determine whether the historically isolated Westeinderplassen population could still be genetically identified, to quantify its genomic diversity, and to establish whether the previously observed population structure could be explained by genetic contributions from outside the lake. We used Oxford Nanopore whole-genome sequencing of 43 European catfish to reconstruct relationships among individuals from nuclear variation, mitochondrial haplotypes and haplotype sharing. We then examined how the inferred ancestry patterns related to body size and the recent population expansion.

## Methods

### Sampling, DNA extraction and sequencing

The Westeinderplassen form a shallow lake system connected to the surrounding waters of Rijnland via the Ringvaart, the canal encircling the Haarlemmermeer polder (Fig. 1). Sportvisunie collected fin clips from European catfish (*Silurus glanis*) in 2022 and 2023 under the Dutch Experiments on Animals Act (project licence AVD22600202010064). Body length was recorded for each fish. All fish were released immediately after sampling. The genomic analyses included 43 individuals (Sigl001– Sigl043).

**Figure 1.**
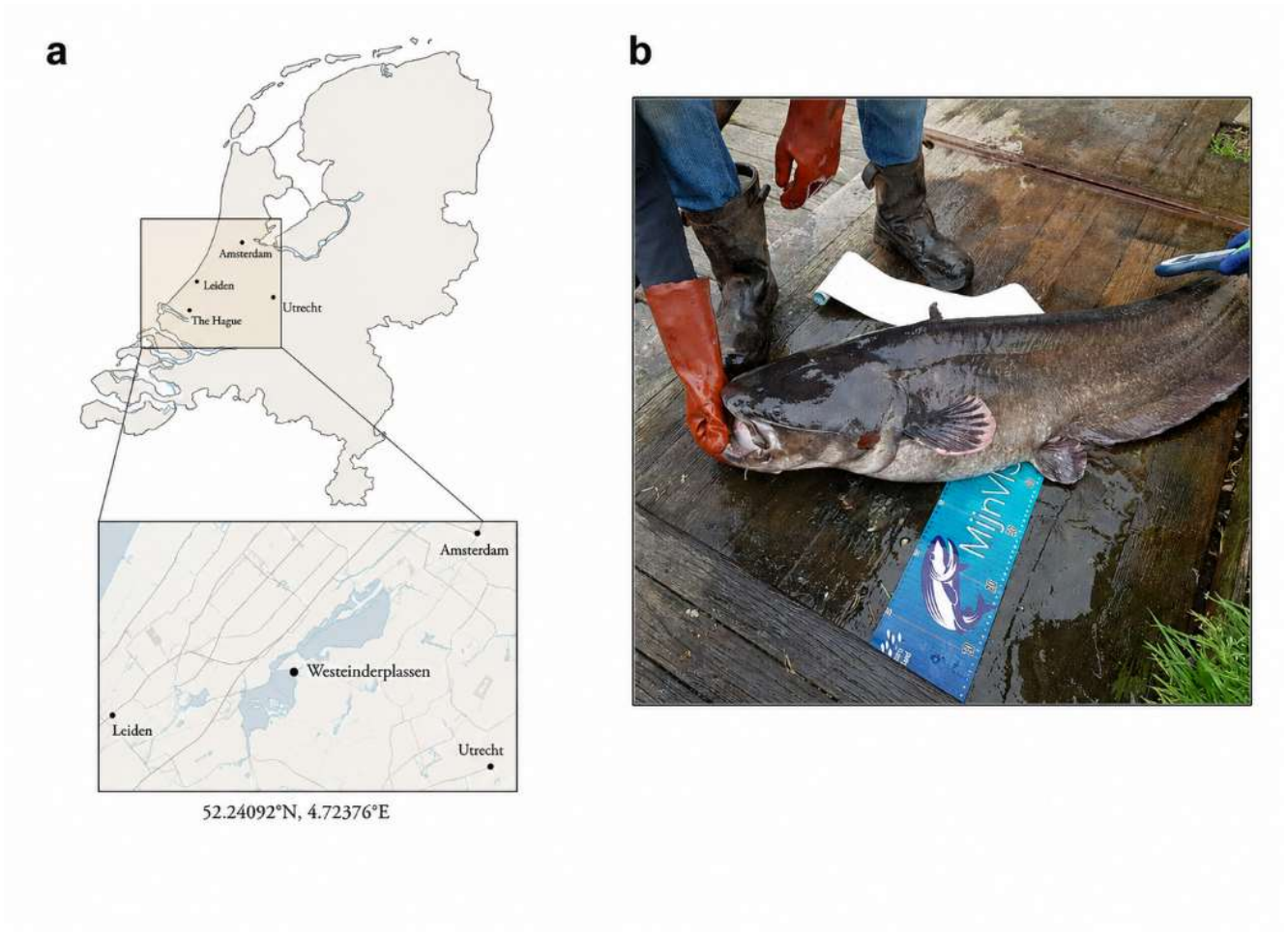
Study area and representative relict individual. **(A)** Location of the Westeinderplassen in the Netherlands, indicating the approximate sampling area (52.24092°N, 4.72376°E). **(B)** European catfish Sigl001, caught in the Westeinderplassen on 10 May 2023. This fish measured 148 cm and weighed 25 kg.

Fin clips from Sigl001 and Sigl002 were snap-frozen in liquid nitrogen in the field. The other fin clips were preserved in 96% ethanol or RNAlater. High-molecular-weight DNA was extracted using a modified Gentra protocol. DNA concentration was measured by Qubit fluorometry and NanoDrop spectrophotometry, and integrity was assessed by agarose gel electrophoresis (Supplementary Method S1).

We prepared separate, unbarcoded libraries for the two assembly candidates, Sigl001 and Sigl002, using the Oxford Nanopore Ultra-Long DNA Sequencing Kit. Libraries for the other 41 fish were multiplexed using the Native Barcoding Kit 24 (SQK-NBD114-24). All libraries were sequenced on PromethION R10.4 flow cells. Twenty-four fish reached a mean coverage of at least 5× and the remaining 19 had lower coverage (Supplementary Table S1).

### Genome assembly and sequence processing

Based on the initial sequencing results, we selected Sigl001 for de novo assembly and generated additional reads from this fish to obtain sufficient coverage. We retained both Sigl001 and Sigl002 for the population-genomic analyses. Only Sigl001 reads >10 kb were assembled using Flye v2.9-b1786 (Kolmogorov et al., 2019) with default settings for raw Nanopore reads (--nano-raw). No subsequent polishing or scaffolding was performed. The resulting assembly was 783.8 Mb, with a contig N50 of 7.42 Mb. Fifty-six contigs exceeded 5 Mb and together represented approximately 519 Mb of the assembly.

Assembly completeness was assessed using BUSCO v5.2 (Manni et al., 2021) against the vertebrata_odb10 lineage dataset. Large-scale assembly contiguity was visually assessed against the chromosome-level *Silurus aristotelis* assembly using the D-GENIES web interface (Cabanettes & Klopp, 2018).

Raw POD5 data were basecalled using Dorado v0.5.0 in super-accuracy mode. During basecalling, reads were aligned to the Sigl001 de novo assembly using Dorado’s --reference option. Barcoded reads were demultiplexed into individual BAM files. Alignments were coordinate-sorted and indexed using SAMtools v1.19 (Danecek et al., 2021; Li et al., 2009), and read-group identifiers were standardised for downstream joint variant calling.

### Nuclear variant calling and filtering

Nuclear variants were jointly called across samples using FreeBayes v0.9.21 (Garrison & Marth, 2012), separately for each assembly contig. Calling assumed diploidy and used minimum mapping and base qualities of 10 and 4, respectively, a minimum alternate allele fraction of 0.30 and at least three observations supporting the alternate allele.

Population-genomic analyses were restricted to the 56 contigs >5 Mb. We retained single-nucleotide polymorphisms (SNPs) with an alternate allele frequency strictly between 0.05 and 0.95.

### Mitochondrial genome reconstruction and analysis

The mitochondrial genome was present as a duplicated tandem representation within contig_1394 of the primary assembly. This sequence was manually reduced to a single mitochondrial genome copy and annotated using the MitoAnnotator web server of MitoFish (Iwasaki et al., 2013). The corrected mitochondrial genome was 16,525 bp and contained the expected 13 protein-coding genes, 22 tRNA genes and two rRNA genes.

Because of the duplicated representation in the original assembly, mitochondrial variation was analysed separately from nuclear variation. Reads initially mapping to contig_1394 were extracted for each individual and remapped to the corrected mitochondrial sequence using minimap2 v2.17 (Li, 2018) with the Oxford Nanopore preset (-x map-ont). Mitochondrial variants were jointly recalled using FreeBayes v0.9.21 under a haploid model, requiring mapping quality ≥30, base quality ≥4, alternate allele fraction ≥0.10, and at least three alternate-supporting observations. Complete individual mitochondrial consensus sequences were reconstructed using bcftools v1.9 (Danecek et al., 2021). Alignments and variant calls were additionally inspected visually in IGV (Robinson et al., 2011).

The reconstructed mitogenomes were analysed together with 11 complete *S. glanis* mitochondrial genomes from GenBank (Supplementary Table S3), including sequences from a genus-wide study (Chen et al., 2023). Sequences were aligned using CLUSTAL (Larkin et al., 2007) as implemented in MEGA11 (Tamura et al., 2021). Relationships among haplotypes were visualised by neighbour joining (Saitou & Nei, 1987) using uniform rates among sites and pairwise deletion of missing data.

### Population-genetic analyses

Principal component analysis (PCA) was performed using PLINK v1.9 (Chang et al., 2015). Variants missing in >10% of individuals were removed (--geno 0.1), leaving 563,897 SNPs for PCA of the complete 43-individual dataset.

Exploratory model-based ancestry analysis was performed with ADMIXTURE v1.3 (Alexander et al., 2009) using the 24 higher-coverage individuals. Single analyses were performed for K = 2 and K = 3. These analyses were used to visualise major ancestry components and admixture rather than to estimate an optimal number of ancestral populations.

Genome-wide individual diversity was examined for the 24 higher-coverage individuals using VCFtools v0.1.16 (Danecek et al., 2011). Windowed nucleotide diversity was calculated separately for each diploid individual in 100-kb windows (--window-pi 100000). The genome-wide distributions of these values were used to compare local heterozygosity patterns among genomic ancestry classes.

### Phasing and haplotype-sharing analysis

Genotypes were phased using Beagle v5.4 (22Jul22.46e) (Browning et al., 2021) with default settings and without an external reference panel. Phasing was initially evaluated using the 24 higher-coverage individuals and subsequently extended to all 43 individuals.

A custom Python procedure was used to identify extended regions of phased haplotype similarity. Both phased haplotypes of a focal reference individual were compared with both haplotypes of the other individuals in non-overlapping blocks of 50 consecutive SNPs. Blocks containing fewer than five allele mismatches were considered similar, and consecutive qualifying blocks were merged into continuous sharing intervals. Analyses were restricted to contigs >5 Mb.

Sigl001 was used as a representative of the putative original Westeinder genomic background, whereas Sigl010 was used as a representative of the principal contrasting external-like genomic background. Haplotype sharing was examined directly along individual genomic regions, summarised for the 24 higher-coverage individuals in a pairwise heatmap (Supplementary Fig. S7), and projected onto approximately 1-Mb genomic bins. For the latter analysis, one statistic summarised the extent of reference-like sharing across either homologous chromosome (binsharing), whereas a second summarised the genomic extent over which both homologues simultaneously showed reference-like sharing (binoverlap). These statistics were used diagnostically rather than as formal ancestry-proportion estimates.

### Integrated genomic classification

Individual genomic status was assigned by integrating complementary lines of evidence rather than through a single formal pedigree-classification algorithm. Phased haplotype sharing with Sigl001 and Sigl010 provided the primary diagnostic evidence and was interpreted together with PCA position, ADMIXTURE profiles and genome-wide distributions of windowed nucleotide diversity. Mitochondrial haplotypes provided independent information on maternal ancestry. Body size and the historically described Westeinder phenotype provided additional biological context but were not themselves treated as genomic ancestry measures.

Individuals were classified as relict-like, external-like, F1-like, later-generation admixed or backcross-like where the combined genomic evidence supported these categories. More specific F2/F3-like assignments were retained only where supported by the genomic sharing patterns; ambiguous assignments, particularly among lower-coverage individuals, were retained as tentative classifications (Supplementary Table S2).

## Results

### Long-read sequencing, de novo assembly and variant discovery

Mean nuclear coverage was 71.1× for Sigl001, 26.6× for Sigl002 and 1.8–32.6× for the 41 multiplexed samples (Supplementary Fig. S1 and Table S1).

Twenty-four individuals with mean coverage of at least 5× were retained for ADMIXTURE, windowed nucleotide diversity and initial phased haplotype-sharing analyses. The remaining 19 were included in the PCA, mitochondrial analysis and extended haplotype-sharing analysis. We interpreted their ancestry classifications more cautiously.

Sigl001 yielded 8,949,841 raw reads totalling 58.90 Gbp (Supplementary Table S1). The assembly summary reported a read N50 of 16,290 bp before length selection. We assembled the nuclear reference genome de novo from 2,053,925 reads longer than 10 kb (41.94 Gbp), the longest of which was 407,747 bp. The resulting unpolished and unscaffolded assembly was 783,817,058 bp long and comprised 579 contigs, with a contig N50 of 7,423,449 bp. Fifty-six contigs exceeded 5 Mb and together represented 519,040,174 bp, or 66.2% of the assembly, providing a substantial contiguous fraction for long-range haplotype-sharing analyses. BUSCO analysis indicated high completeness. Of 3,354 BUSCO groups, 3,275 (97.6%) were complete, comprising 3,247 single-copy (96.8%) and 28 duplicated BUSCOs (0.8%); 24 BUSCOs (0.7%) were fragmented and 55 (1.7%) were missing. Comparison with the chromosome-level assembly of *Silurus aristotelis* (Bista et al., 2025) showed broad correspondence and high contiguity.

Reads from all 43 fish were mapped against the Sigl001 assembly and variants were called jointly. After quality filtering, 595,495 biallelic nuclear SNPs were retained. A further missing-genotype filter used for PCA across all individuals retained 563,897 SNPs. The 595,495-SNP dataset formed the basis of analyses in the 24 higher-coverage fish, whereas the more stringent missingness-filtered set was used to describe broad genomic structure across all 43 individuals.

### Nuclear genomic structure identifies relict-like, external-like and admixed fish

PCA revealed pronounced genomic differentiation among fish sampled from the same lake (Fig. 2A). PC1 and PC2 explained 17.3% and 10.2% of the variation, respectively (27.5% combined). Five individuals - Sigl001, Sigl002, Sigl005, Sigl018 and Sigl020 - formed an exceptionally compact cluster at one extreme of PC1 and were designated relict-like. Sigl010 occupied the strongly divergent opposite endpoint and was designated external-like. The remaining fish occupied intermediate or displaced positions relative to these endpoints.

**Figure 2.**
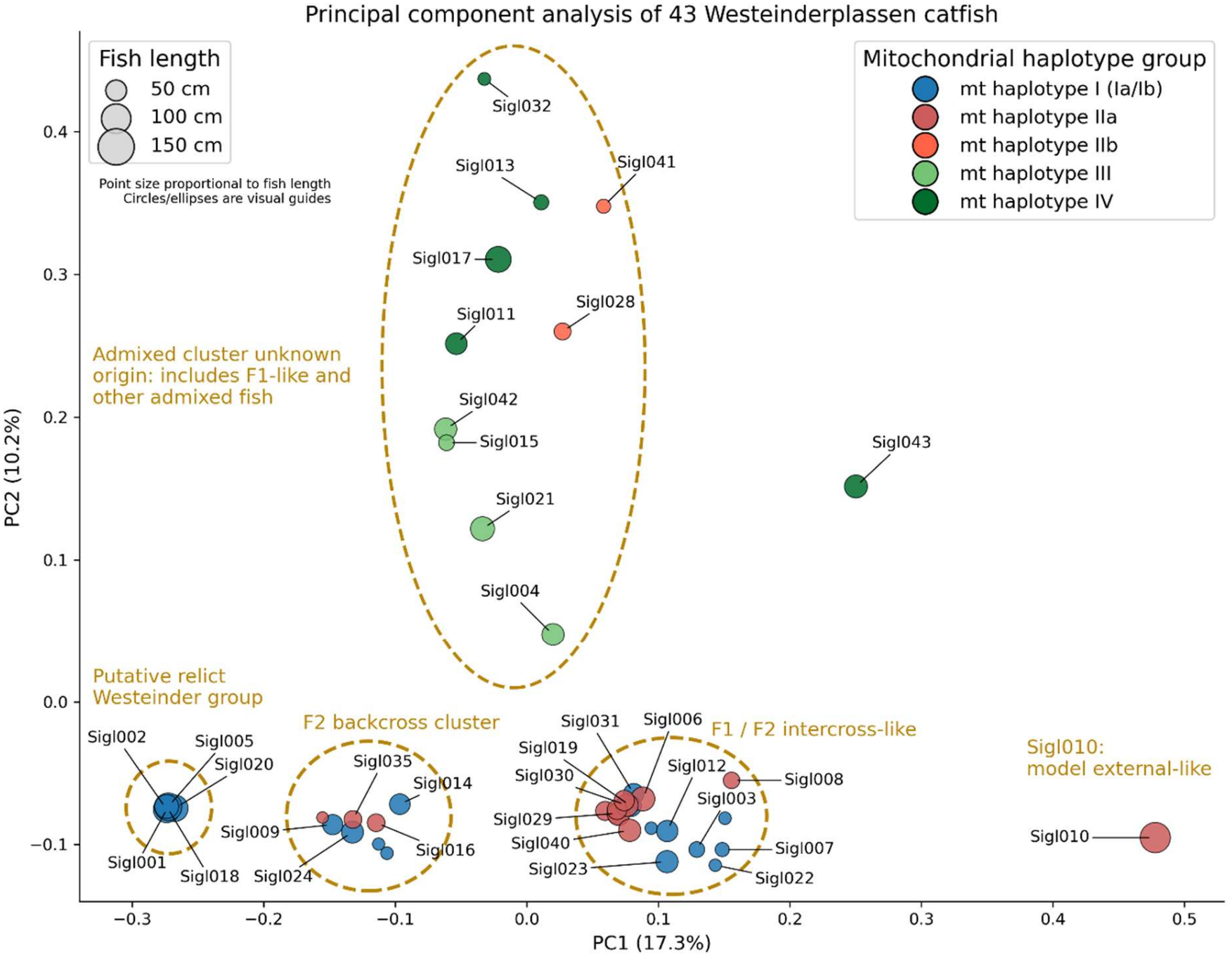
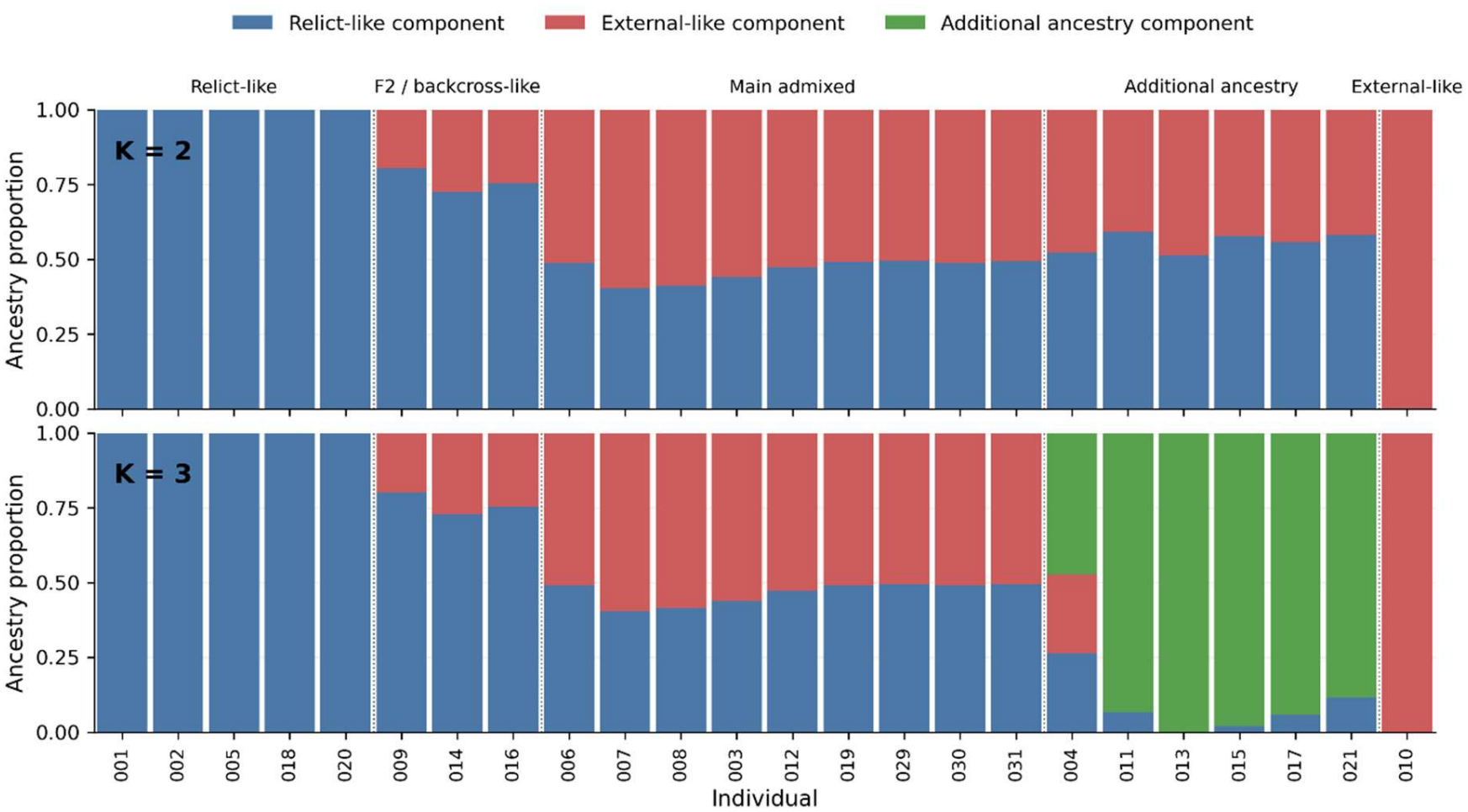
Nuclear genomic structure and ancestry composition of Westeinderplassen European catfish. **(A)** PCA of all 43 individuals based on 563,897 nuclear SNPs. In the upper panel, point size is proportional to body length and colour indicates mitochondrial haplogroup. Ellipses are visual guides. **(B)** The lower panel shows ADMIXTURE profiles of the 24 fish with mean coverage ≥5× at K = 2 and K = 3. Individuals are ordered by integrated genomic classification. Numbers refer to the Sigl identifiers in Supplementary Table S2.

The intermediate individuals did not form a single homogeneous group. Several lay approximately between the relict-like cluster and Sigl010, consistent with F1-like ancestry. Others were displaced towards the relict-like endpoint or along PC2, consistent with later-generation recombination, backcrossing or ancestry not fully represented by Sigl010. Thus, PCA indicated extensive admixture but also a more complex history than a simple division into two contemporary clusters.

ADMIXTURE analysis of the 24 higher-coverage individuals supported this interpretation (Fig. 2B). At K = 2, one component was concentrated in the five relict-like fish and the contrasting component in Sigl010, while intermediate individuals carried varying proportions of both. At K = 3, an additional component became prominent in a subset of admixed individuals and was not concentrated in either sampled endpoint, consistent with further external ancestry. With one exploratory run per value of K, we did not assess the relative support for K = 2 and K = 3.

### Genome-wide nucleotide diversity reveals two distinct demographic histories

Genome-wide nucleotide-diversity distributions differed qualitatively among reconstructed ancestry classes (Fig. 3). In the relict-like individual Sigl002, most 100-kb windows had π values at or close to zero, indicating near-homozygosity across much of the genome. In contrast, the external-like individual Sigl010 showed a broad distribution centred at substantially higher π, with heterozygosity spread across most of the genome. This contrast was not merely a difference in average diversity: it represented two fundamentally different genomic architectures.

**Figure 3.**
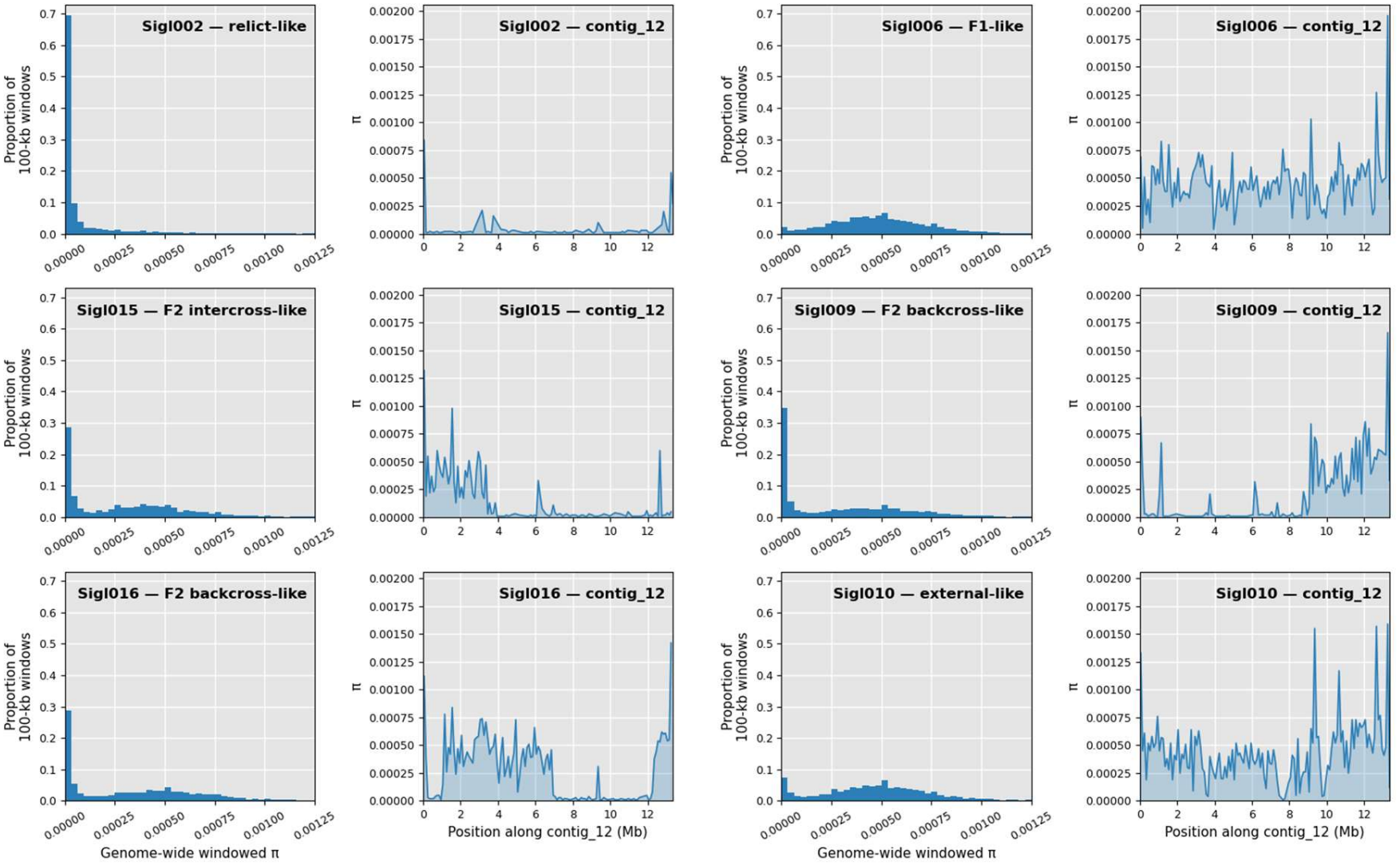
Genome-wide nucleotide-diversity distributions and local profiles in representative ancestry classes. Each pair of panels shows the proportion of non-overlapping 100-kb windows in each π interval (left) and π along the 13.3-Mb contig_12 (right). The six examples are relict-like Sigl002, external-like Sigl010, F1-like Sigl006, F2 intercross-like Sigl015 and F2 backcross-like Sigl009 and Sigl016. Supplementary Figs. S3 and S4 include all 24 higher-coverage individuals.

The F1-like individual Sigl006 also showed widespread heterozygosity, as expected when homologous chromosomes derive from strongly differentiated backgrounds. Later-generation individuals showed more heterogeneous distributions. Sigl015, classified as F2 intercross-like, combined intermediate and elevated π with an increased proportion of near-zero windows. The F2 backcross-like individuals Sigl009 and Sigl016 showed still stronger mixtures of low- and intermediate-diversity windows.

Profiles along the 13.3-Mb contig_12 illustrated this mosaic structure. Sigl002 was nearly invariant across most of the contig, whereas Sigl006 and Sigl010 retained broadly distributed heterozygosity. Sigl015, Sigl009 and Sigl016 contained extended high- and low-diversity regions, consistent with recombinant ancestry blocks.

The qualitative contrast between the relict-like and external-like profiles cannot readily be reconciled with ordinary variation within a single demographic background. Instead, it provides compelling evidence that fish now present in the lake descend from at least two highly distinct demographic histories, with later-generation fish carrying recombinant combinations of those backgrounds. Figure 3 shows representative individuals; complete profiles for the higher-coverage dataset are provided in Supplementary Figs. S3 and S4.

### Haplotype sharing reconstructs intercrossing and backcrossing

Phased haplotype-sharing analyses tested whether the ancestry classes inferred from PCA, ADMIXTURE and nucleotide diversity were consistent with recent genealogical configurations (Fig. 4). Sigl001 represented the relict-like background and Sigl010 the contrasting external-like background. These were treated as genomic references, not assumed direct parents.

**Figure 4.**
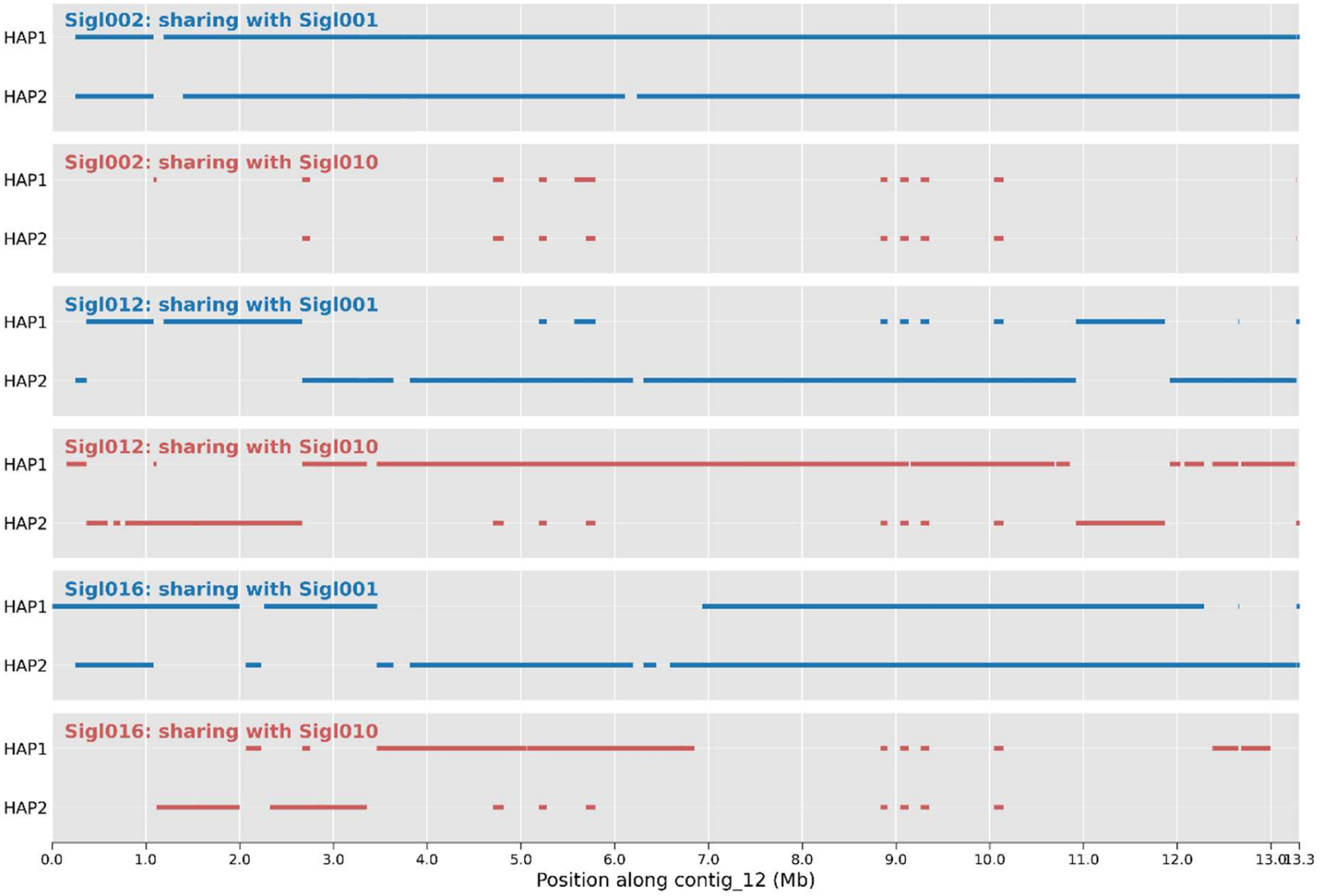
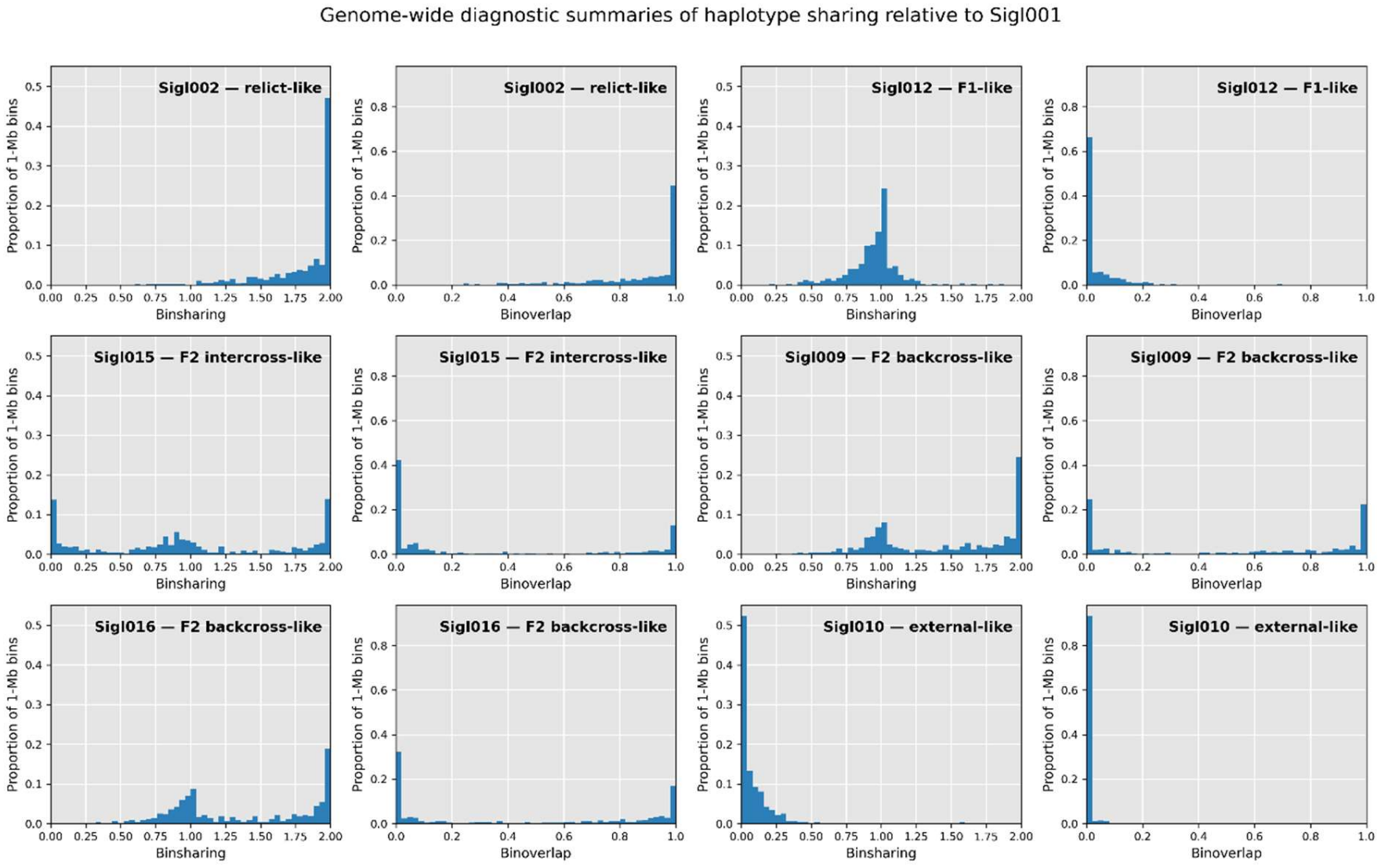
Example of haplotype-sharing patterns used to reconstruct recent ancestry. **(A)** Sharing along contig_12 with relict-like Sigl001 (blue) and external-like Sigl010 (red). HAP1 and HAP2 denote the two phased haplotypes. From top to bottom, the focal fish are relict-like Sigl002, F1-like Sigl012 and backcross-like Sigl016. **(B)** Sharing with Sigl001 in approximately 1-Mb bins. Binsharing measures the extent of sharing across both haplotypes and binoverlap measures simultaneous sharing on both. See Supplementary Figs. S5 and S6.

Along contig_12, Sigl002 shared almost continuously with Sigl001 across both phased haplotypes and showed little sharing with Sigl010, consistent with a relict-like genome (Fig. 4A). Sigl012 showed complementary sharing with Sigl001 and Sigl010 across its two haplotypes, consistent with an F1-like genomic constitution. Sigl016 shared extensively with Sigl001 across both haplotypes but retained more restricted Sigl010-like tracts, consistent with later-generation backcrossing towards the relict-like background.

Genome-wide diagnostic summaries showed the same class-specific patterns (Fig. 4B). Relict-like Sigl002 was enriched for bins with high Sigl001-like sharing on both haplotypes. F1-like Sigl012 was concentrated around one-copy sharing, whereas F2 intercross-like Sigl015 showed a broader mixture of bins carrying zero, one or two Sigl001-like haplotypes. Backcross-like Sigl009 and Sigl016 were shifted towards greater relict-like sharing while retaining externally derived segments. Sigl010 showed little genome-wide sharing with Sigl001.

Extensive Sigl010-like sharing in Sigl012 and discrete Sigl010-like tracts in Sigl016 indicate that at least part of the external ancestry is closely related to the background represented by Sigl010. This does not establish that Sigl010 itself was a direct founder; a related individual from the same source population would produce a similar pattern. The additional ADMIXTURE component and the mitochondrial results further indicate that external ancestry was not fully represented by Sigl010 alone. Supplementary Figs. S5–S7 show the individual profiles, diagnostic distributions and pairwise heatmap.

### Nuclear admixture encompasses several mitochondrial lineages

Complete mitochondrial genomes from all 43 fish were compared with publicly available *Silurus glanis* mitogenomes (Fig. 5). Four principal mitochondrial haplogroups were distinguished for Westeinderplassen. All five nuclear relict-like individuals occurred within haplogroup I, although Sigl005 belonged to subdivision Ib and the other four to Ia. Haplogroup I also contained admixed fish and therefore did not uniquely identify the relict-like nuclear background.

**Figure 5.**
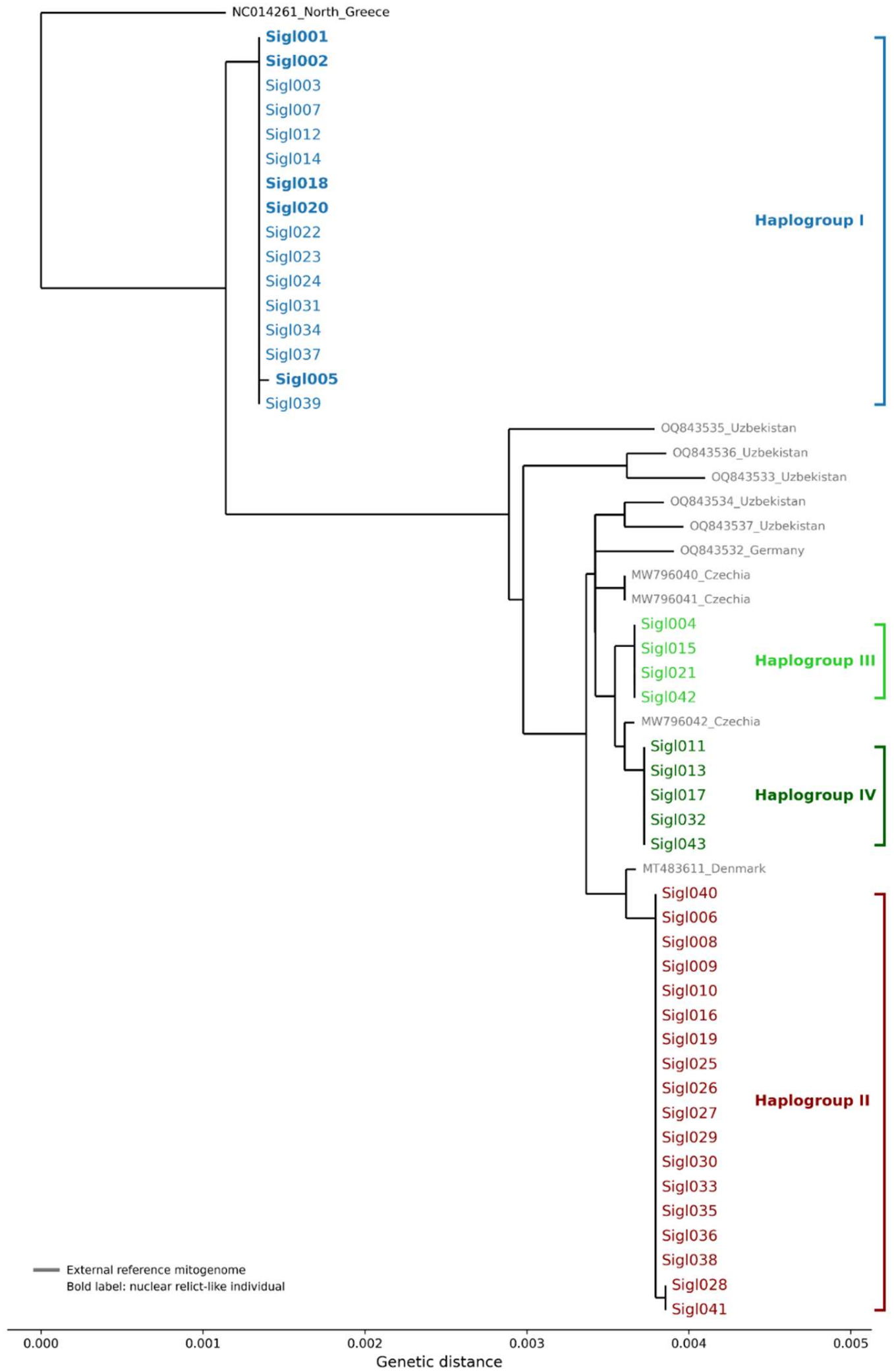
Mitochondrial haplotype relationships among Westeinderplassen European catfish. Neighbour-joining tree of 43 study fish and 11 external *Silurus glanis* sequences. The tree was rerooted on the branch leading to NC_014261.1 for display. Colours denote mitochondrial haplogroups, bold labels identify nuclear relict-like fish and grey labels identify external sequences (Supplementary Table S3).

Sigl010 carried mitochondrial haplogroup IIa, which was also common among F1-like and F2-like admixed individuals, whereas others carried haplogroups III and IV. Sigl028 and Sigl041 carried haplogroup IIb but showed nuclear ancestry resembling that of fish with haplogroups III and IV, primarily associated with PC2 (Fig. 2A). This pattern suggests an external contribution distinct from the main ancestry gradient along PC1. The admixed population therefore contains several maternal lineages and cannot be explained by a single external maternal source. Mitochondrial and nuclear ancestry were only partly associated, as expected because mitochondrial genomes trace one maternal lineage, whereas nuclear ancestry recombines across generations.

### Integrated ancestry diagnosis and association with body length

Final ancestry assignments integrated PCA, ADMIXTURE, nucleotide-diversity distributions and phased haplotype sharing. Individual classifications, together with body length, coverage and mitochondrial haplogroup, are reported in Supplementary Table S2. Of the 43 fish, five were relict-like, one was external-like, 15 were F1-like and 22 showed later-generation admixture. Thus, 37 individuals (86.0%) were admixed. Twenty-six fish, representing 60.5% of the full sample and 70.3% of admixed individuals, showed ancestry consistent with the principal relict-like × Sigl010-like external pathway. The remaining 11 fish (25.6% of the sample) carried additional external ancestry, expressed mainly along PC2, and may derive from one or several further sources. Later-generation assignments included intercross-like, backcross-like and more complex configurations; these labels describe genomic patterns rather than confirmed pedigrees.

Body length also differed among ancestry classes (Table 1). Relict-like fish averaged 130.6 cm, Sigl010 measured 178 cm, F1-like fish averaged 94.5 cm and later-generation admixed fish averaged 54.9 cm. All 16 fish shorter than 70 cm were classified as later-generation admixed. The smallest relict-like fish measured 111 cm. Although length is not a direct proxy for age, this size distribution is consistent with recent introgression followed by successive generations of reproduction and recombination. Relict ancestry was also widespread as genomic segments within admixed fish.

**Table 1.**
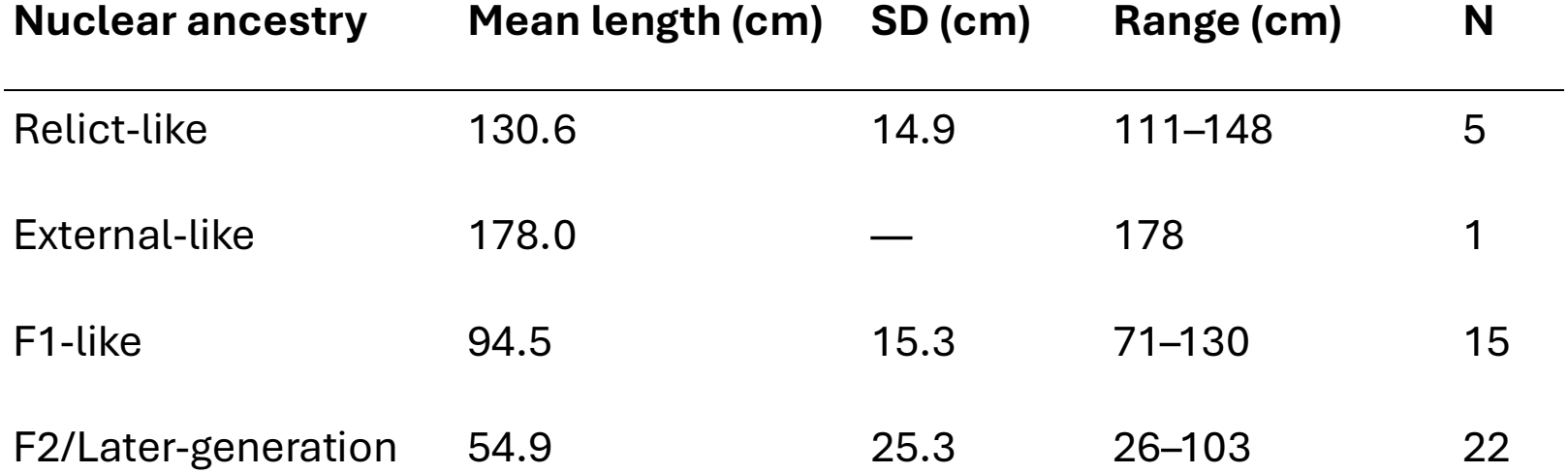
Body length by reconstructed nuclear genomic ancestry class. Values are the mean, standard deviation, observed range and number of individuals. The external-like class contains one individual and therefore has no standard deviation. Classifications were derived from the integrated nuclear analyses summarized in Supplementary Table S2; body length should not be interpreted directly as age.

## Discussion

### Two demographic histories within one contemporary population

The contemporary European catfish population of the Westeinderplassen is undergoing rapid genomic transformation following recent introgression. At its basis lie two sharply contrasting demographic histories. Five large individuals retain an exceptionally homogeneous, low-diversity relict-like background, consistent with prolonged isolation, strong drift and reproduction within a population of very small effective size. By contrast, Sigl010 and the external ancestry represented among the admixed fish derive from substantially more diverse and strongly differentiated genomic backgrounds. Its length (178 cm), which was not used as an ancestry measure, points the same way.

Westeinderplassen catfish rarely grew much beyond 150 cm, whereas reports of fish over 2 m have been increasing in the Netherlands (Hoorman, 2016). None of the relict-like fish sampled exceeded 148 cm. Size alone cannot establish origin, but it agrees with the genomic evidence. The primary contrast is therefore not simply between two clusters within a structured lake population, but between a severely eroded historical population and recently arrived fish with a fundamentally different demographic history.

Most sampled fish now combine these histories. Thirty-seven of the 43 individuals carry admixed genomes composed of relict-like and external-like ancestry tracts. The length, distribution and copy number of these tracts are consistent with first-generation crosses, second-generation intercrossing, backcrossing and more complex later-generation ancestry. Because long genomic regions still retain clear affinity to one or the other background, the data are consistent with recent contact, before recombination fragmented the contributing genomes beyond recognition. These findings resolve the ambiguity left by the earlier microsatellite study, which detected reduced diversity and two clusters but could not distinguish local structure from inbreeding, stocking or recent external contribution (Vroom et al., 2016). The present results suggest that the earlier clusters reflected introgression between a genomically eroded historical population and several external ancestry backgrounds.

### A biogeographic discontinuity revealed by the mitogenome

The mitochondrial data add a deeper historical dimension. All five relict-like individuals carry the same relict-associated haplogroup, whereas the principal external contribution includes a strongly divergent haplogroup, and further mitochondrial lineages occur among fish with additional external nuclear ancestry. The fish now meeting in the Westeinderplassen therefore include lineages with markedly different demographic and phylogeographic trajectories, not merely different families or local subpopulations (Triantafyllidis et al., 2002).

This raises the possibility that the historical population is not only a genetic relict, but also a biogeographic relict. Its mitochondrial lineage may represent a remnant of a formerly broader northwestern European branch of *S. glanis* that contracted during the late Holocene or historical period. Archaeological and historical evidence indicates a formerly wider northwestern distribution, while peripheral populations remain in southern Scandinavia and the Low Countries (Kranenbarg et al., 2026; Van Neer & Ervynck, 2009). Comparing nuclear and mitochondrial genomes from the Westeinderplassen with those of southern Scandinavian populations and, where possible, historical specimens would test this hypothesis.

### Haplotype sharing dissects recent introgression

Much of the resolution derives from the haplotype-sharing analysis. PCA and ADMIXTURE identify broad axes of differentiation, while windowed heterozygosity reveals the contrast between highly homozygous relict-like genomes and more variable external-like genomes. These approaches alone do not show how ancestry is arranged within individual fish. By comparing phased haplotypes with the relict-like reference Sigl001 and the contrasting external-like reference Sigl010, long genomic segments with affinity to either background can be followed along the genome. The widespread presence of one relict-like and one external-like haplotype is consistent with F1-like ancestry, whereas alternating one- and two-copy sharing distinguishes intercross-like and backcross-like configurations. The method therefore converts broad population structure into individually interpretable genomic mosaics and allows several stages of introgression to be reconstructed from one contemporary sample.

Because ancestry tracts remain long, haplotype sharing can reveal recent introgression more directly than marker-by-marker similarity alone (Bosse et al., 2015; Goedbloed et al., 2013). The present procedure is diagnostic, not a formal local-ancestry or identity-by-descent method. Sigl001 and Sigl010 represent contrasting backgrounds rather than assumed founders; F1-like, intercross-like and backcross-like therefore describe genomic configurations, not confirmed pedigrees. Convergence with PCA, ADMIXTURE, mitochondrial ancestry and heterozygosity nevertheless provides compelling support for the assignments.

### Recent contact and multiple external contributions

The long ancestry tracts suggest that introgression began only a few generations ago. A timescale of roughly 25 years is consistent with the recent expansion of catfish in Dutch waters, although the genomic data do not date first contact. In *S. glanis*, sexual maturity is generally reported from approximately four to seven years, reproductive output rises with body size, and individuals in slow-growing peripheral populations may survive for more than 50 years (Alp et al., 2004; Bergström et al., 2022; Copp et al., 2009). Fish born before the main external contribution can therefore remain alive alongside F1-like offspring and later admixed generations. This overlap makes it possible to reconstruct several stages of introgression from a single contemporary sample.

This local change coincided with rapid national expansion. Human-mediated transfers have contributed to catfish spread elsewhere in western Europe, after which fish can disperse through connected waters (Copp et al., 2009; Cucherousset et al., 2018; Franquet et al., 2025). Warmer conditions and altered prey communities may have favoured establishment and growth (Baer et al., 2025), but their contribution and the sequence of events in the Westeinderplassen remain uncertain.

Of the 43 fish, 26 carry ancestry consistent with crosses between the relict-like population and the background represented by Sigl010. Sigl010 is therefore best viewed as a representative of a major external lineage. F1-like fish along this axis carry either relict-associated or external-associated mitochondrial haplogroups, consistent with reciprocal crosses involving more than one external individual. Related fish from a common hatchery stock could account for some of the nuclear similarity (Hutchings, 2014; Linhart et al., 2002), although the source and route of arrival remain unknown.

The 11 fish with evidence of additional external ancestry, primarily along PC2, carried mitochondrial haplotypes IIb, III or IV. The six higher-coverage individuals in this group also share the third ADMIXTURE component at K = 3. The population therefore contains at least three distinguishable genomic backgrounds: the relict-like lineage, the major Sigl010-like lineage and one or more additional external backgrounds. Several releases, related source stocks or a heterogeneous propagated population could produce the same pattern. The number of introduction events remains uncertain.

### Extreme genomic erosion and probable fitness consequences

The five relict-like fish show an extraordinary loss of variation: their genomes are dominated by windows with little or no heterozygosity, and they are exceptionally similar to one another. This qualitatively different architecture is consistent with prolonged drift in a population of very small effective size (Bosse et al., 2012; Yıldız et al., 2022). Drainage of the Haarlemmermeer and subsequent regional contraction provide a plausible setting (Kranenbarg et al., 2026), although the bottleneck cannot be dated directly.

The survival of large relict-like adults shows how genomic erosion can remain demographically concealed in a long-lived species (Gargiulo et al., 2025). We did not measure fitness components, so the magnitude of inbreeding depression cannot be quantified. Extensive homozygosity can expose partially recessive deleterious alleles, while prolonged small effective size weakens selection against mildly deleterious variants (Bortoluzzi et al., 2020; Doekes et al., 2021). Purging may remove part of the strongly recessive load, but cannot eliminate all costs or restore diversity lost through drift (Hedrick & Garcia-Dorado, 2016; Pérez-Pereira et al., 2022). Theory and empirical evidence therefore predict negative effects on at least some fitness-related traits (Bertorelle et al., 2022; Bosse et al., 2019; Hedrick & Garcia-Dorado, 2016).

The absence of small relict-like fish provides circumstantial evidence that these effects may be demographically relevant. The contrast between large relict-like adults and admixed fish in smaller size classes is consistent with weak contemporary recruitment from the intact relict-like background. However, length is an imperfect indicator of age, and targeted sampling of large fish and differences among cohorts limit this inference.

### Genetic rescue and genomic absorption

Crossing a highly homozygous relict-like fish with a differentiated external fish would immediately restore heterozygosity across much of the offspring genome and mask many recessive deleterious alleles (Frankham, 2015; Hedrick & Garcia-Dorado, 2016). F1 offspring could therefore experience relief from the recessive component of inbreeding depression. Mixed ancestry has also been implicated in rapid population expansion in other species (Smyser et al., 2020). Any fitness benefits may be transient. Intercrossing and backcrossing can recreate homozygosity, expose deleterious variants or disrupt favourable combinations (Bortoluzzi et al., 2020). The survival of F1-like fish and the presence of later-generation admixed fish raise the possibility of genetic rescue.

Improved fitness was not measured directly, and environmental change, particularly rising temperatures, may also have contributed to the approximately fourfold population increase (Baer et al., 2025). The earliest stages of admixture cannot be reconstructed in full detail, and the number of external founders may therefore be underestimated. Without estimates of their initial contribution or comparative data on survival and reproductive success, we cannot establish whether admixed offspring had a fitness advantage or whether genetic rescue contributed to the expansion.

The increase in heterozygosity coincides with a loss of population distinctiveness (Bell et al., 2019). Relict-derived haplotypes persist in admixed descendants, including backcross-like fish, whereas the intact relict-like background was found only in large fish.

Management must distinguish among preserving surviving relict-like individuals, retaining relict ancestry in the admixed population, and managing an increasingly abundant top predator. Over the next few decades, repeated haplotype-based monitoring could track the persistence of relict ancestry in new cohorts and detect further external contributions, while comparative sampling could identify sources and test whether related relict populations survive elsewhere (San Román et al., 2025; Valk et al., 2026).

More broadly, the Westeinderplassen provides an unusually complete genomic record of rapid population transformation. The coexistence of relict-like fish, F1-like crosses and later-generation admixed individuals shows how, within a few generations, gene flow can restore heterozygosity while the historical population loses its distinct genomic identity.

## Supporting information

Supplementary Figures, tables, and mitogenomes

## Data availability

Raw Oxford Nanopore sequencing data generated for this study were deposited in the European Nucleotide Archive under project accession PRJEB88523 (ERP171616). The de novo *Silurus glanis* genome assembly was deposited under GenBank accession GCA_965642575.1. Complete mitogenome of Sigl001 was deposited under GenBank accession <approval pending>. Individual coverage estimates and genomic classifications are provided in Supplementary Tables S1 and S2. Supplementary Resource S1 contains the mitochondrial alignment.

## Acknowledgements

We thank Theo Rekelhof for catching the European catfish included in this study and for his long-standing dedication to the Westeinderplassen and its fish community. We thank Marcus de Boer, Paul Wijmans, Gerrit van Eck, Gerard de Laak and Emiel Derks for their help with the catfish study. We also thank colleagues who contributed historical records, population monitoring and data interpretation.

## SUPPLEMENTARY METHODS

### S1. Sampling, sequencing strategy and sequence depth

Forty-three European catfish from the Westeinderplassen were analysed (Sigl001– Sigl043). Fin clips were collected from 32 fish on 17, 20 and 31 May and 12 July 2022 and from 11 fish on 10 and 29 May 2023 under project licence AVD22600202010064. The 2022 survey used fyke nets and longlines and included a July sampling round targeting large fish (Derks et al., 2022). Body length was recorded in centimetres.

Fin clips from Sigl001 and Sigl002 were snap-frozen in liquid nitrogen in the field for extraction of high-molecular-weight DNA. Fin clips from the remaining fish were preserved in 96% ethanol or RNAlater.

High-molecular-weight DNA was extracted using a modified Gentra protocol. Fin tissue (20–30 mg) was lysed overnight at 55 °C in 600 µL of Cell Lysis Solution with 10 µL of proteinase K (20 mg/mL). Lysates were treated with 2 µL of RNase A for 15 min at 37 °C. After addition of 200 µL of Protein Precipitation Solution, samples were chilled on ice for at least 10 min and centrifuged at 16,000 × g for 5 min at 4 °C. The supernatant was transferred to a fresh tube, chilled and centrifuged as above.

DNA was precipitated with 600 µL of cold isopropanol, washed with 300 µL of cold 70% ethanol and air-dried for 5 min. DNA pellets were incubated for 5–15 min at 50 °C in 50– 60 µL of Hydration Solution, then refrigerated for approximately five days. DNA concentration was measured by Qubit fluorometry and NanoDrop spectrophotometry. DNA integrity was assessed by electrophoresis on a 0.8% agarose gel (100 ng per sample, 40 V for 3 h).

Sigl001 and Sigl002 were each sequenced separately without barcoding. Multiplexed libraries were prepared using the Oxford Nanopore Native Barcoding Kit 24 (SQK-NBD114-24). The aim was to pool libraries at approximately equal molarity, but DNA quality and library performance varied among samples.

Sequencing was performed on Oxford Nanopore PromethION R10.4 flow cells. The higher-coverage subset comprised 24 fish with mean nuclear coverage ≥5× (Sigl001– Sigl021 and Sigl029–Sigl031). The other 19 fish were retained for analyses in which the major genomic patterns remained interpretable at lower coverage.

Tables S1 and S2 report coverage to one decimal place. For Sigl022, 3,881,106,448 aligned bases divided by the 783,817,058-bp assembly length give 4.95×. This rounds to 5.0× but falls below the threshold.

### S2. Basecalling, demultiplexing and alignment

Raw Oxford Nanopore POD5 files were processed using Dorado v0.5.0. Basecalling was performed in super-accuracy mode. Modified-base calling for 5mCG and 5hmCG was enabled during basecalling but modified-base information was not used in the analyses reported here.

A representative command was:

dorado-0.5.0-linux-x64/bin/dorado basecaller sup,5mCG_5hmCG \

--recursive [POD5_DIRECTORY] \

--reference Sigl_asm.fasta \

--device cuda:0 \

--kit-name SQK-NBD114-24 \

> [POOL_OUTPUT].bam

Reads were therefore aligned to the Sigl001 de novo assembly during Dorado processing. Multiplexed sequence data were subsequently separated by barcode into individual BAM files.

Individual BAM files were coordinate-sorted using SAMtools v1.19, for example:

samtools sort -@8 input.bam -o input.sorted.bam

and subsequently indexed using samtools index. Read-group information was manually standardized so that each BAM carried an unambiguous sample identifier required for joint FreeBayes calling. This correction changed sample metadata rather than read sequence or alignment information.

### S3. Sigl001 de novo assembly

Sigl001 generated approximately 58.7 Gb of Oxford Nanopore sequence, comprising 6,689,671 reads with a read N50 of 16.29 kb. Reads longer than 10 kb were selected for de novo assembly.

Assembly was performed with Flye v2.9-b1786 using:

--nano-raw

and otherwise default settings. The primary assembly contained 579 contigs totalling 783,817,058 bp, with a contig N50 of 7,423,449 bp. Fifty-six contigs exceeded 5 Mb and together represented 519,040,174 bp (66.2% of the assembly). No additional sequence polishing or scaffolding was performed.

BUSCO v5.2 was run against vertebrata_odb10. Of 3,354 BUSCO groups searched, 3,275 were complete (97.6%), comprising 3,247 complete single-copy BUSCOs (96.8%) and 28 duplicated BUSCOs (0.8%). Twenty-four BUSCOs were fragmented (0.7%) and 55 missing (1.7%).

Large-scale contiguity and correspondence with a chromosome-level silurid assembly were assessed visually by comparison with *Silurus aristotelis* using the D-GENIES web interface

Sequence data underlying the study have been deposited in the European Nucleotide Archive under project accession PRJEB88523 (ERP171616).

### S4. Nuclear variant calling

Joint nuclear variant calling was performed with FreeBayes v0.9.21 separately for individual assembly contigs. A representative command was:

freebayes \

-f $REFERENCE \

-r $CONTIG \

--bam-list bams_all.txt \

-v output_${CONTIG}.vcf \

--min-mapping-quality 10 \

--min-base-quality 4 \

--min-alternate-fraction 0.3 \

--ploidy 2 \

-C 3 \

--skip-coverage 1000 \

--pooled-continuous

Variant discovery was deliberately permissive to accommodate heterogeneous sequence depth among individuals. The --pooled-continuous option was used during joint discovery, while diploid genotypes were retained for individual samples.

For downstream population-genomic analysis, variants were restricted to reference contigs >5 Mb. Only simple single-nucleotide substitutions were retained, operationally identified through the FreeBayes annotation:

CIGAR=1X

Sites were further required to have a FreeBayes alternate allele frequency:

0.05 < AF < 0.95

No additional stringent site-level QUAL filter was imposed at this stage. Individual analyses applied their own sample- or missingness-related restrictions as described below.

### S5. Mitochondrial reference sequence

The mitochondrial genome was assembled as a tandem duplication within contig_1394 of the primary Flye assembly. The duplicated representation was manually extracted and reduced to a single mitochondrial-genome copy. The corrected sequence was 16,525 bp.

The sequence was submitted to the MitoAnnotator web server within MitoFish. Annotation recovered the standard vertebrate mitochondrial gene complement of 13 protein-coding genes, two rRNA genes and 22 tRNA genes, together with the control region.

Because the original whole-genome alignment used the duplicated mitochondrial representation, mitochondrial genotypes were not derived directly from the nuclear whole-genome VCF.

### S6. Mitochondrial read remapping, variant calling and consensus reconstruction

For each fish, reads mapping to the original mitochondrial assembly contig (contig_1394) were extracted from the individual whole-genome BAM file and converted to FASTQ format. The extracted reads were remapped to the corrected mitochondrial reference using minimap2 v2.17 with the Oxford Nanopore mapping preset:

minimap2 \

-R ‘@RG\tID:[ID]\tSM:[ID]’ \

-a -x map-ont \

Sigl001_deNovo_mitoannotator_final.fasta \

sample.fq.gz

The alignments were converted to BAM, coordinate-sorted and indexed with SAMtools v1.19. Mitochondrial sequence depth was substantially higher than nuclear sequence depth, including in samples with low genome-wide coverage.

Mitochondrial variants were recalled jointly across all 43 fish using FreeBayes v0.9.21 with haploid ploidy:

freebayes \

-f Sigl001_deNovo_mitoannotator_final.fasta \

--bam-list bams_lst.txt \

-v mt43_re.vcf \

--min-mapping-quality 30 \

--min-base-quality 4 \

--min-alternate-fraction 0.1 \

--ploidy 1 \

-C 3 \

--pooled-continuous

Sample identities and read-group consistency were checked during processing. filename changes appear to reflect sample/read-group consistency checks rather than additional genotype filtering.

Complete individual mitochondrial sequences were generated using bcftools v1.9:

bcftools consensus \

[MITO_VCF] \

--sample [ID] \

< Sigl001_deNovo_mitoannotator_final.fasta \

> mtConsensus[ID].fa

Mitochondrial alignments and variant calls were visually inspected using IGV. No problematic low-coverage mitochondrial regions were identified.

### S7. Mitochondrial sequence relationships

Complete mitochondrial consensus sequences for the 43 study animals were combined with available complete *S. glanis* mitochondrial genome sequences retrieved from GenBank.

Sequences were aligned using CLUSTAL in MEGA11. Relationships were visualized with a Neighbor-Joining analysis assuming uniform evolutionary rates among sites and pairwise deletion of missing data. No bootstrap analysis was performed because the analysis was used descriptively to visualize relationships among closely related complete mitochondrial haplotypes rather than to infer a deeply resolved species phylogeny.

Mitochondrial groups were subsequently designated Ia, Ib, IIa, IIb, III, IV.

### S8. PCA and model-based ancestry analysis

Principal component analysis was performed using PLINK v1.9. Analyses were initially inspected in the 24 ≥5× individuals and subsequently performed for all 43 samples.

Sites missing genotypes in >10% of individuals were excluded:

plink \

--vcf Sigl_ont_fltSNPs_afterPool4.vcf \

--geno 0.1 \

--pca header \

--out pca_p4.plink \

--allow-extra-chr

A total of 563,897 SNPs passed the PCA missing-data filter.

Exploratory ancestry decomposition was performed with ADMIXTURE v1.3 using only the 24 higher-coverage individuals. Single runs were performed at K = 2 and K = 3. These analyses were intended to assist interpretation of major genomic backgrounds and admixed individuals rather than to determine a statistically optimal K.

### S9. Windowed individual nucleotide diversity

Genome-wide variation within individuals was examined with VCFtools v0.1.16. For each of the 24 higher-coverage individuals, nucleotide diversity was calculated in 100-kb windows:

vcftools \

--vcf Sigl_ont_fltSNPs.vcf \

--window-pi 100000 \

--indv [SAMPLE] \

--out [SAMPLE]

Because each calculation contained a single diploid individual, the resulting windowed π values primarily reflect local differences between the two homologous chromosome copies and were used comparatively as a measure of the distribution of individual genomic heterozygosity.

The complete distributions of windowed π were examined rather than relying only on genome-wide means. Relict-like, external-like and admixed individuals showed characteristically different distributions, and these patterns formed one line of evidence in the integrated genomic classification.

### S10. Phasing

Genotype phasing was performed using Beagle v5.4 (22Jul22.46e):

java -Xmx4g \

-jar beagle.22Jul22.46e.jar \

gt=tobeagle_afterPool4.vcf \

out=first43phased

Default Beagle phasing settings were used. No external reference panel or genetic map was supplied. As for the other genotype-sensitive analyses, phasing and initial haplotype-sharing analyses were first evaluated in the higher-coverage subset and subsequently extended to all 43 individuals.

### S11. Detection of haplotype-sharing intervals

A custom Python procedure was developed to identify genomic regions over which phased haplotypes showed high sequence similarity.

For each analysis, both phased haplotypes of a selected reference individual were compared independently with both phased haplotypes of every other fish. Comparisons were performed in successive non-overlapping blocks of 50 SNPs. For each block, the number of allele differences between the two haplotypes was counted. A block was considered similar when:

number of mismatches < 0.10 × 50

i.e. when it contained 0–4 mismatching SNPs. Consecutive qualifying 50-SNP blocks were merged into a single continuous physical sharing interval.

The analysis was applied only to assembly contigs >5 Mb.

The procedure was run using two biologically informative reference individuals. **Sigl001** represented the genomic background inferred from the preceding analyses to correspond to the original Westeinder population. **Sigl010** represented the principal strongly divergent external-like genomic background sampled from the lake. These references were used diagnostically; they should not be interpreted as complete representations of all ancestral populations contributing to the contemporary sample.

Pairwise sharing intervals were used to construct direct haplotype-sharing plots and an individual-by-individual sharing heatmap. Figure S5 shows the sharing intervals along each contig. Figure S7 summarises pairwise haplotype sharing among all 24 higher-coverage individuals.

### S12. Binned haplotype-sharing summaries

To summarize reference-like sharing across the genome, contigs >5 Mb were divided into approximately 1-Mb bins. Bin widths were calculated so that each contig was divided into approximately equal intervals close to 1 Mb.

For each target individual and genomic bin, two complementary quantities were calculated.

The first, termed **binsharing**, summed the physical extent of sharing intervals between either target haplotype and either haplotype of the reference individual. The resulting total was normalized by bin length and by two:

binsharing = total shared interval length / bin length / 2

Where the two haplotypes of the reference were themselves highly similar, this statistic behaved approximately as a 0–2 diagnostic of reference-like haplotype content: values near zero indicated little reference-like sharing; values around one were expected when predominantly one of the two homologues was reference-like; and values approaching two indicated extensive sharing involving both homologues. These values were used diagnostically rather than as formal local-ancestry probabilities.

The second statistic, **binoverlap**, quantified physical overlap between sharing intervals assigned to HAP1 and HAP2 of the target individual. Pairwise overlaps among the possible target-haplotype/reference-haplotype matches were summed, normalized by bin length and divided by four:

binoverlap = overlapping shared interval length / bin length / 4

This statistic therefore emphasized regions in which **both homologous chromosomes simultaneously showed reference-like sharing**. It was particularly useful for distinguishing F1-like patterns, in which reference-like sharing was predominantly associated with one chromosome copy, from later-generation or backcrossed genomes in which genomic regions with two reference-like homologues reappeared through segregation and recombination.

Equivalent diagnostic distributions were generated separately with Sigl001 and Sigl010 as reference individuals and are shown in Supplementary Figures.

### S13. Integrated classification of genomic ancestry

The final demographic/genomic status of each individual was inferred by integrating several complementary analyses. No single statistic or formal pedigree-assignment program was used.

The greatest weight was given to phased haplotype-sharing patterns, including direct pairwise sharing, genome-wide reference-sharing heatmaps, and the distributions of binsharing and binoverlap relative to Sigl001 and Sigl010. These patterns were evaluated against PCA position, ADMIXTURE profiles and distributions of individual windowed π.

Mitochondrial haplotypes provided independent information about maternal ancestry. Consequently, concordance did not require mitochondrial lineage to match the dominant nuclear genomic background. For example, F1-like individuals carrying either a relict-associated or external-associated mitochondrial haplotype were interpreted as indicating reciprocal maternal directions of recent hybridization.

Individuals showing genomic patterns closely matching Sigl001 and the other highly similar, low-diversity individuals were designated **relict-like**. Sigl010 represented the clearest **external-like** genomic endpoint. Individuals carrying extended haplotypes from both backgrounds without extensive recombinant mosaicism were designated **F1-like**. Recombinant genomes showing combinations of genomic regions with zero, one or two relict-like chromosome copies were classified more broadly as **later-generation admixed**, with F2/F3-like or backcross-like descriptors applied where the combined sharing pattern supported such an interpretation.

Some admixed individuals could not be satisfactorily reconstructed from the Sigl001– Sigl010 contrast. Where these patterns were also supported by PCA, model-based ancestry or mitochondrial information, they were interpreted as evidence for additional external genomic contributions for which no clear unadmixed adult representative was present in the sample.

Because sequence depth was lower for 19 individuals, classifications of these fish were treated more cautiously and uncertainty was retained explicitly where necessary. The resulting working classifications are provided in Supplementary Table 2.

## SUPPLEMENTARY RESULTS

### Sequencing output and coverage

Oxford Nanopore output varied substantially among the 43 libraries (Figure S1, Table S1). Twenty-four individuals reached mean nuclear coverage of at least 5×, while 19 remained between approximately 1× and 4×. The uneven output reflects the practical difficulty of obtaining equal representation from multiplexed long-read libraries when samples differ in DNA quality and effective library contribution. The coverage threshold was therefore used in downstream analysis: genotype-sensitive analyses were restricted to the higher-coverage subset, while lower-coverage samples were retained for mitochondrial analysis and broad population-structure inference.

### Reference assembly

The Sigl001 assembly contained 579 contigs and had a contig N50 of 7.42 Mb. More than half a gigabase occurred in contigs longer than 5 Mb, which were used for long-range haplotype-sharing analyses. Comparison with the chromosome-level *S. aristotelis* assembly showed broad chromosome-scale correspondence (Fig. S2), indicating that the assembly was sufficiently contiguous for the intended population-genomic analyses despite the absence of polishing and scaffolding.

### Complete nucleotide-diversity profiles

Main-text Figure 3 shows six individuals selected to illustrate the principal reconstructed ancestry classes. Genome-wide 100-kb π distributions for all 24 higher-coverage fish are shown in Figure S3, and corresponding profiles along contig_12 and other >5Mb contigs are shown in Figure S4. The complete dataset confirms that the relict-like individuals share an exceptional excess of windows with little or no diversity. F1-like fish generally show broadly elevated diversity, whereas intercross-like and backcross-like individuals show mixtures of low- and higher-diversity windows. The exact distribution varies among individuals, as expected under recombination and segregation, but the distinction is not restricted to the examples selected for the main text.

### Complete haplotype-sharing profiles

Figure 4 presents representative sharing profiles for a relict-like, F1-like and relict-backcross-like fish. Complete phased sharing profiles relative to Sigl001 and Sigl010 are provided in Figure S5. These profiles show whether each phased focal haplotype is locally similar to the relict-like or external-like reference background.

Genome-wide distributions of binsharing and binoverlap for all higher-coverage individuals are provided in Figure S6. Relict-like fish are dominated by two-copy sharing with Sigl001, F1-like fish mainly by one-copy sharing, intercross-like fish by mixtures of zero-, one- and two-copy states, and relict-backcross-like fish by increased one- and two-copy relict sharing while retaining external-like tracts. These patterns formed an important component of the classifications in Table S2.

A clustered pairwise summary of haplotype-sharing similarity is shown in Figure S7. The heatmap recovers the compact relict-like group, the divergent position of Sigl010 and substructure among the admixed fish. This overview was not used alone to assign genealogical classes.

### Individual classification and mitochondrial haplogroups

Supplementary Table S2 provides the final individual-level synthesis. Five fish were classified as relict-like, one as external-like, 15 as F1-like and 22 as later-generation admixed. The latter group was subdivided where the combined data were consistent with intercrossing, backcrossing towards the relict-like background or more complex later-generation ancestry. Qualified labels indicate uncertainty and should be interpreted as reconstructed genomic configurations rather than confirmed pedigrees.

The same table records the finer mitochondrial assignments Ia, Ib, IIa, IIb, III and IV. All relict-like fish belonged to haplogroup I, but haplogroup I was not exclusive to them. F1-like and later-generation admixed fish occurred across all four broad mitochondrial groups. External reference sequences used in the mitochondrial tree, are listed in .

## Supplementary table captions

**Supplementary Table S1**

**Supplementary Table S1. Oxford Nanopore sequencing output and estimated nuclear-genome coverage for the 43 Westeinderplassen European catfish.** Reported fields include sample identifier, total sequence yield, number of reads, mean genome coverage and assignment to the higher- or lower-coverage analytical tier.

[Separate file: Supplementary_Table_S1_Coverage_Stats.xlsx]

**Supplementary Table S2.** Individual metadata and integrated genomic classification of the 43 Westeinderplassen European catfish. For each fish, the table reports body length, mean sequencing coverage, reconstructed nuclear ancestry class and mitochondrial haplogroup. Nuclear classifications integrate PCA, ADMIXTURE, nucleotide-diversity and phased haplotype-sharing evidence. R denotes relict-like, E external-like, F1 F1-like, F2i intercross-like and F2br backcross-like towards the relict background. Additional qualified classes are defined in table footnotes; question marks and asterisks indicate uncertain or qualified assignments. The classifications describe genomic configurations and do not represent confirmed pedigrees.

| **Sample ID** | **Length** | **Coverage** | **Ancestry** | **Mt group** | **Sample ID** | **Length** | **Coverage** | **Ancestry** | **Mt group** |
|---|---|---|---|---|---|---|---|---|---|
| Sigl001 | 148 | 71.1 | **R** | Ia | Sigl023 | 96 | 2.9 | F1 | Ia |
| Sigl002 | 138 | 26.6 | **R** | Ia | Sigl024 | 94 | 3.7 | F2br | Ia |
| Sigl003 | 48 | 9.6 | F2i | Ia | Sigl025 | 76 | 2.9 | F1 | IIa |
| Sigl004 | 96 | 14.1 | F2i | III | Sigl026 | 97 | 3.3 | F1 | IIa |
| Sigl005 | 120 | 10.2 | **R** | Ib | Sigl027 | 81 | 3.0 | F1 | IIa |
| Sigl006 | 112 | 8.9 | F1 | IIa | Sigl028 | 56 | 2.5 | F2i* | IIb |
| Sigl007 | 39 | 14.7 | F2i | Ia | Sigl029 | 96 | 5.8 | F1 | IIa |
| Sigl008 | 53 | 32.6 | F2i | IIa | Sigl030 | 98 | 6.4 | F1 | IIa |
| Sigl009 | 80 | 17.3 | F2br | IIa | Sigl031 | 81 | 6.7 | F1 | Ia |
| Sigl010 | 178 | 14.8 | **E** | IIa | Sigl032 | 32 | 3.9 | F2i | IV |
| Sigl011 | 91 | 24.0 | F2i | IV | Sigl033 | 26 | 2.2 | F2br | IIa |
| Sigl012 | 89 | 20.1 | F1 | Ia | Sigl034 | 31 | 2.3 | F2br | Ia |
| Sigl013 | 44 | 12.5 | F3i* | IV | Sigl035 | 62 | 2.8 | F2br | IIa |
| Sigl014 | 83 | 9.0 | F2br | Ia | Sigl036 | 71 | 3.3 | F1 | IIa |
| Sigl015 | 49 | 15.7 | F2i | III | Sigl037 | 29 | 2.2 | F2br | Ia |
| Sigl016 | 61 | 13.1 | F2br | IIa | Sigl038 | 30 | 1.8 | F2/3i | IIa |
| Sigl017 | 130 | 7.6 | F1 | IV | Sigl039 | 31 | 2.4 | F2/3i | Ia |
| Sigl018 | 111 | 19.5 | **R** | Ia | Sigl040 | 97 | 3.5 | F1 | IIa |
| Sigl019 | 86 | 8.7 | F1 | IIa | Sigl041 | 39 | 2.1 | F2/3i* | IIb |
| Sigl020 | 136 | 7.7 | **R** | Ia | Sigl042 | 96 | 2.8 | F1 | III |
| Sigl021 | 112 | 6.4 | F1 | III | Sigl043 | 103 | 4.1 | F2be* | IV |
| Sigl022 | 30 | 5.0 | F2i | Ia |  |  |  |  |  |

Length is body length (cm). Coverage values are estimated nuclear-genome coverage. Ancestry is inferred nuclear genome ancestry. Mt group denotes mitochondrial haplogroup.
**Code** **Meaning**
**R** Relict-like
**E** External-like
**F1** F1-like
**F2i** F2 intercross-like
**Code** **Meaning**
**F2br** F2 backcross-like towards the relict background
**F2be** Putative backcross to external source
**F2/3i** Possible later-generation (e.g. 3<sup>rd</sup> gen) admixed ancestry
**\*** asterisks indicate uncertainty.

**Supplementary Table S3.** External mitochondrial reference sequences included in the phylogenetic analysis. The table lists GenBank accession, isolate if known, and full descriptive name in the aligned fasta file (see Supplementary Online Resource File [N]. Accessions starting with ‘Q’ are from (Chen et al., 2023).

| **Accession** | **Isolate** | **Description in supplied FASTA** |
|---|---|---|
| NC 014261.1 |  | NC_014261.1 Silurus glanis mitochondrion complete genome |
| MT483611.1 | DM853 | MT483611.1 Silurus glanis isolate DM853 mitochondrion complete genome |
| OQ843535.1 | ON4 | OQ843535.1 Silurus glanis isolate ON4 mitochondrion complete genome |
| OQ843534.1 | ON3 | OQ843534.1 Silurus glanis isolate ON3 mitochondrion complete genome |
| OQ843532.1 | ON1 | OQ843532.1 Silurus glanis isolate ON1 mitochondrion complete genome |
| OQ843536.1 | ON5 | OQ843536.1 Silurus glanis isolate ON5 mitochondrion complete genome |
| OQ843537.1 | ON6 | OQ843537.1 Silurus glanis isolate ON6 mitochondrion complete genome |
| OQ843533.1 | ON2 | OQ843533.1 Silurus glanis isolate ON2 mitochondrion complete genome |
| MW796040.1 |  | MW796040.1 |
| MW796042.1 |  | MW796042.1 |
| MW796041.1 |  | MW796041.1 |

## Supplementary figure captions

**Supplementary Figure S1**

**Supplementary Figure S1. Oxford Nanopore sequence yield and estimated genome coverage for all 43 individuals.** Per-individual sequencing output and corresponding mean nuclear-genome coverage are shown. The 5× threshold distinguishes the 24-individual subset used for genotype-sensitive analyses from the 19 lower-coverage individuals retained for mitochondrial and broader population-structure analyses.

[Separate file: Supplementary_Fig_S1.png]

**Supplementary Figure S2.**
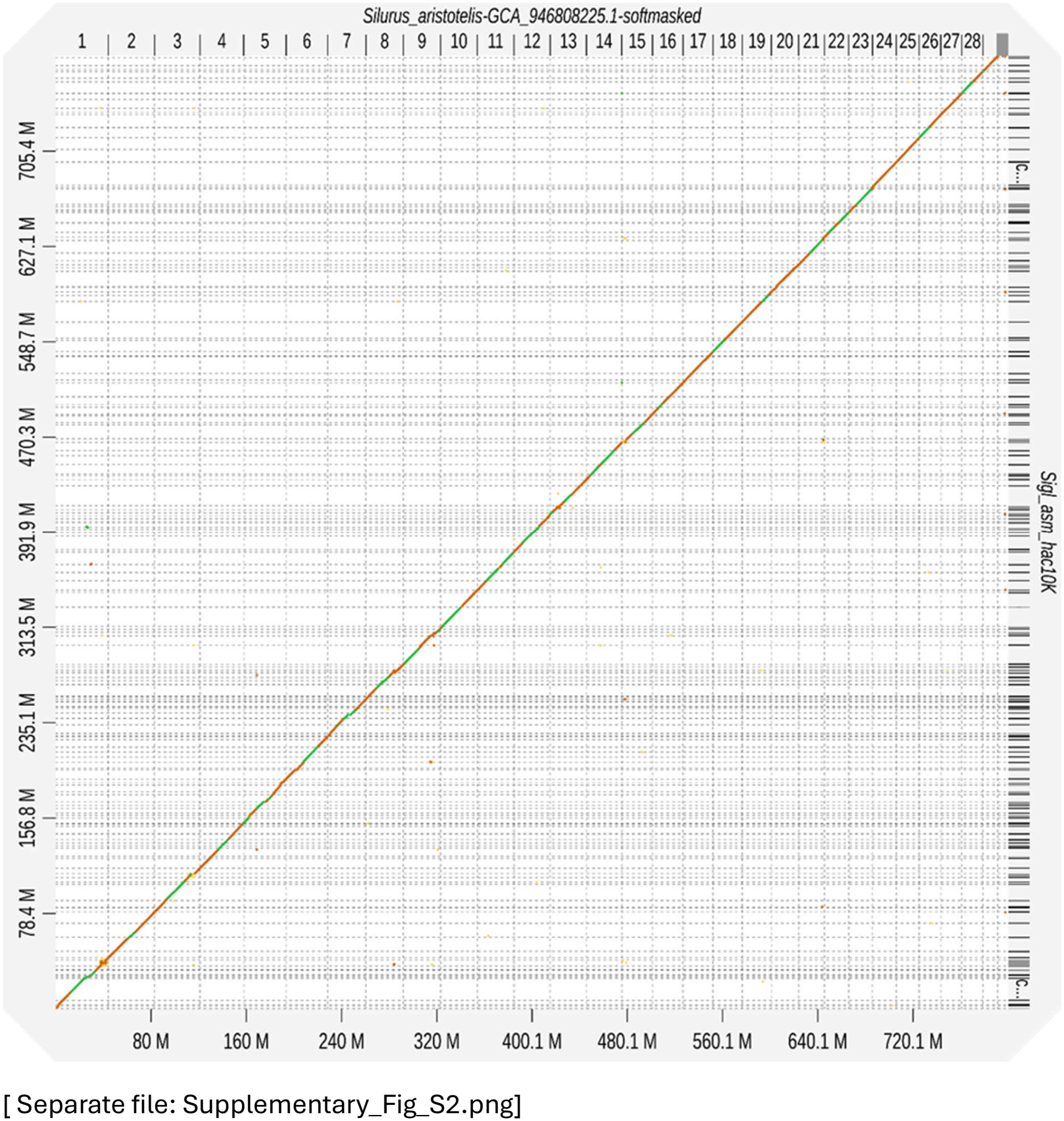
Genome-wide comparison of the Sigl001 de novo assembly with the chromosome-level *Silurus aristotelis* assembly. Dot-plot alignment showing broad correspondence between the long Sigl001 contigs and the reference chromosomes. The comparison was used to assess large-scale contiguity rather than to construct chromosome-level scaffolds.

**Supplementary Figure S3**

**Supplementary Figure S3. Genome-wide nucleotide-diversity distributions for the 24 higher-coverage individuals.** Nucleotide diversity was calculated in non-overlapping 100-kb windows. Histograms are normalized to the proportion of windows and use common bins and axes to permit direct comparison among individuals. Nuclear ancestry assignments are indicated in panel titles.

[Separate file: Supplementary_Fig_S3.png]

**Supplementary Figure S4**

**Supplementary Figure S4. Nucleotide diversity along contig_12 for the 24 higher-coverage individuals.** Windowed π is shown across all contigs. Profiles illustrate continuous heterozygosity, near-homozygosity and recombinant mosaics among the reconstructed ancestry classes.

[Folder: Supplementary_Fig_S4 – 56 files, 1 per contig]

**Supplementary Figure S5**

**Supplementary Figure S5. Complete phased haplotype-sharing profiles relative to Sigl001 and Sigl010.** Sharing intervals are shown separately for both phased haplotypes of each higher-coverage focal individual. Sigl001 represents the relict-like background and Sigl010 the contrasting external-like background. These custom similarity intervals are ancestry diagnostics and are not formal identity-by-descent estimates.

[Folder: Supplementary_Fig_S5 – 112 files, 2 per contig comparing to Sigl001 and Sigl010]

**Supplementary Figure S6**

**Supplementary Figure S6. Genome-wide haplotype-sharing diagnostic distributions for the 24 higher-coverage individuals.** For each fish, paired histograms show binsharing, summarizing Sigl001-like haplotype dosage, and binoverlap, summarizing simultaneous Sigl001-like sharing across both haplotypes, in approximately 1-Mb bins.

[Separate file: Supplementary_Fig_S6.png]

**Supplementary Figure S7**

**Supplementary Figure S7. Pairwise haplotype-sharing similarity among the 24 higher-coverage individuals.**

The yellow block at lower right shows high sharing among the five relict-like fish. The predominantly dark green first row and column show low sharing between external-like Sigl010 and most other fish. Colour encodes pairwise sharing, not ancestry class. Only off-diagonal cells compare different fish.

Pairwise haplotype-sharing similarity was calculated by summing the physical lengths of shared haplotype intervals across all four combinations of phased haplotypes between two individuals and dividing this sum by four times the total genomic length evaluated. The resulting 24 × 24 similarity matrix was visualised using the clustermap function in Seaborn. Individuals were hierarchically clustered according to Euclidean distances between their genome-wide haplotype-sharing profiles using average linkage (UPGMA).

**Supplementary Resource S1.**
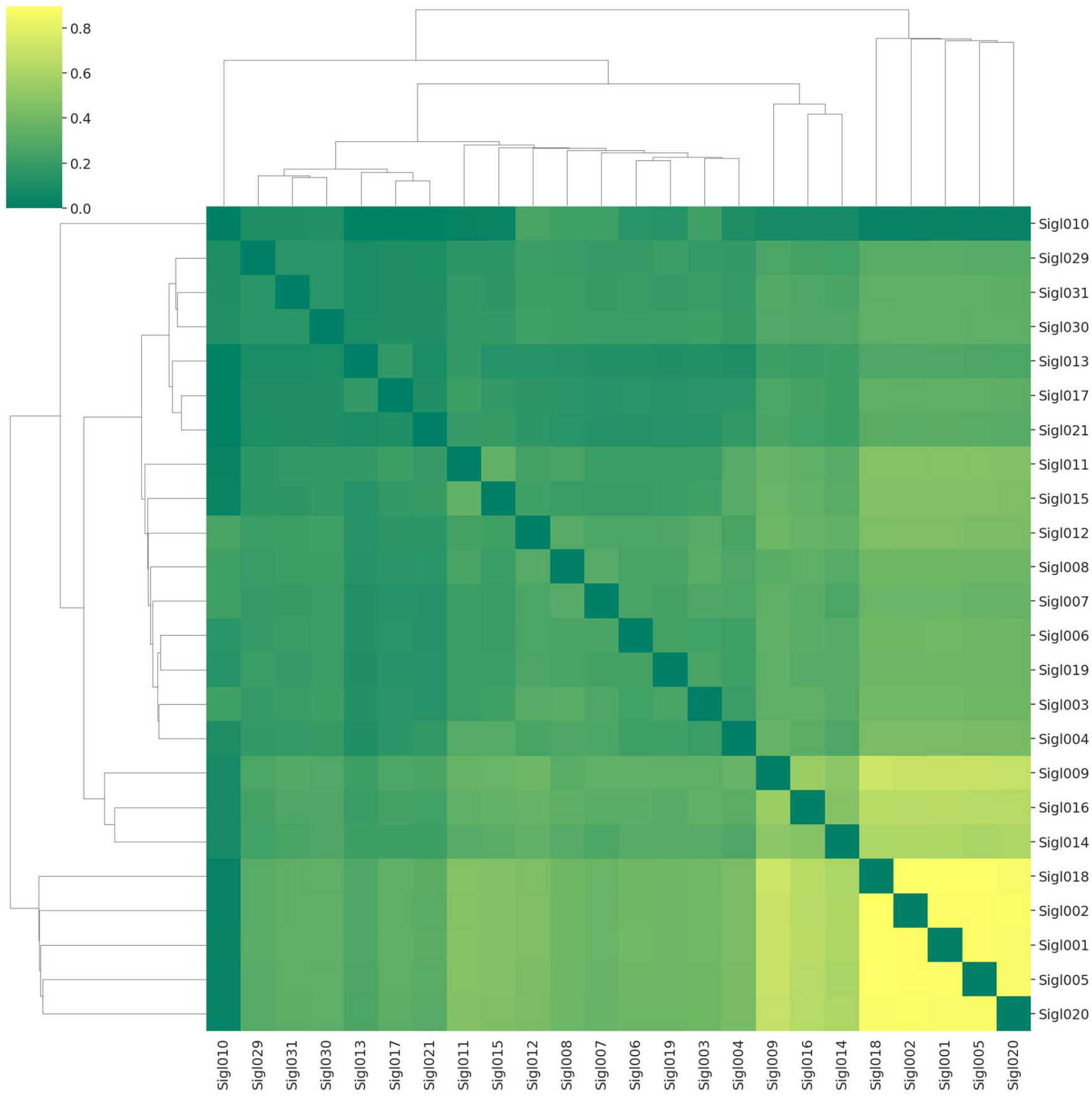
Alignment of complete European catfish mitochondrial genomes used for mitochondrial haplotype analysis. The FASTA alignment contains standardized mitochondrial consensus sequences from the 43 Westeinderplassen individuals and publicly available *Silurus glanis* reference sequences from GenBank. It additionally contains the mitochondrial sequence extracted directly from the primary Sigl001 genome assembly. A separate Sigl001 consensus was reconstructed from the sequencing reads using the same remapping, variant-calling and consensus procedure applied to the other study individuals. The two Sigl001 entries therefore represent alternative technical reconstructions of the same fish and not independent biological samples. The standardized Sigl001 consensus was used in individual-level comparisons and construction of Figure 5.

## References

1. Alexander, D. H., Novembre, J., & Lange, K. (2009). Fast model-based estimation of ancestry in unrelated individuals. Genome Research, 19(9), 1655–1664. 10.1101/gr.094052.109

2. Allendorf, F. W., Hohenlohe, P. a, & Luikart, G. (2010). Genomics and the future of conservation genetics. Nature Reviews. Genetics, 11(10), 697–709. 10.1038/nrg2844

3. Alp, A., Kara, C., & Büyükçapar, H. M. (2004). Reproductive biology in a native European catfish, Silurus glanis L., 1758, population in Menzelet Reservoir. Turkish Journal of Veterinary and Animal Sciences, *28*(3), 613–622.

4. Baer, J., Hüsgen, S., Fromherz, M., Geist, J., & Brinker, A. (2025). Drivers of the range expansion of the European catfish (Silurus glanis) within its native distribution. Journal of Fish Biology, 107, 1030–1044. 10.1111/jfb.70099

5. Bell, D. A., Robinson, Z. L., Funk, W. C., Fitzpatrick, S. W., Allendorf, F. W., Tallmon, D. A., & Whiteley, A. R. (2019). The exciting potential and remaining uncertainties of genetic rescue. Trends in Ecology & Evolution, 34(12), 1070–1079. 10.1016/j.tree.2019.06.006

6. Bergström, K., Nordahl, O., Söderling, P., Koch-Schmidt, P., Borger, T., Tibblin, P., & Larsson, P. (2022). Exceptional longevity in northern peripheral populations of Wels catfish (Silurus glanis). Scientific Reports, 12, 8070. 10.1038/s41598-022-12165-w

7. Bertorelle, G., Raffini, F., Bosse, M., Bortoluzzi, C., Iannucci, A., Trucchi, E., Morales, H. E., & van Oosterhout, C. (2022). Genetic load: genomic estimates and applications in non-model animals. Nature Reviews Genetics 2022 23:8, 23(8), 492–503. 10.1038/S41576-022-00448-X

8. Bista, I., Triantafyllidis, A., & Leonardos, I. (2025). The genome sequence of Aristotle’s catfish, Silurus aristotelis Garman, 1890 (Siluriformes: Siluridae). Wellcome Open Research, 10, 482. 10.12688/WELLCOMEOPENRES.24800.1

9. Boeseman, M. (1975). De Nederlandse meerval, Silurus glanis Linnaeus. Zoologische Bijdragen, 17, 48–62.

10. Bortoluzzi, C., Bosse, M., Derks, M. F. L., Crooijmans, R. P. M. A., Groenen, M. A. M., & Megens, H.-J. (2020). The type of bottleneck matters: Insights into the deleterious variation landscape of small managed populations. Evolutionary Applications, 13(2). 10.1111/eva.12872

11. Bosse, M., Lopes, M. S., Madsen, O., Megens, H.-J., Crooijmans, R. P. M. A., Frantz, L. A. F., Harlizius, B., Bastiaansen, J. W. M., & Groenen, M. A. M. (2015). Artificial selection on introduced Asian haplotypes shaped the genetic architecture in European commercial pigs. Proc. R. Soc. B, 282(1821), 20152019.

12. Bosse, M., Megens, H., Derks, M. F. L., Cara, Á. M. R., & Groenen, M. A. M. (2019). Deleterious alleles in the context of domestication, inbreeding, and selection. Evolutionary Applications, 12(1), 6–17. 10.1111/eva.12691

13. Bosse, M., Megens, H. J., Madsen, O., Paudel, Y., Frantz, L. A. F., Schook, L. B., Crooijmans, R. P. M. A., & Groenen, M. A. M. (2012). Regions of Homozygosity in the Porcine Genome: Consequence of Demography and the Recombination Landscape. PLoS Genetics, 8. 10.1371/journal.pgen.1003100

14. Brevé, N. W. P., Verspui, R., de Laak, G. A. J., Bendall, B., Breukelaar, A. W., & Spierts, I. L. Y. (2014). Explicit site fidelity of European catfish (Silurus glanis, L., 1758) to man-made habitat in the River Meuse, Netherlands. Journal of Applied Ichthyology, 30(3), 472–478. 10.1111/jai.12410

15. Brinkhuizen, D. C. (1979). On the finds of European catfish (Silurus glanis L.) in the Netherlands. In Archaeozoology I: Proceedings of the Third International Archaeozoological Conference (pp. 256–261).

16. Browning, B. L., Tian, X., Zhou, Y., & Browning, S. R. (2021). Fast two-stage phasing of large-scale sequence data. American Journal of Human Genetics, 108(10), 1880–1890. 10.1016/j.ajhg.2021.08.005

17. Cabanettes, F., & Klopp, C. (2018). D-GENIES: Dot plot large genomes in an interactive, efficient and simple way. PeerJ, 2018(6), e4958. 10.7717/PEERJ.4958/TABLE-2

18. Chang, C. C., Chow, C. C., Tellier, L. C. A. M., Vattikuti, S., Purcell, S. M., & Lee, J. J. (2015). Second-generation PLINK: Rising to the challenge of larger and richer datasets. GigaScience, 4(1). 10.1186/S13742-015-0047-8/2707533

19. Chen, W., Hubert, N., Li, Y., Zhu, S., Wang, J., Xiang, D., Gao, S., Kou, C., Wang, J., Wang, T., Liang, Z., Wu, J., Li, X., Li, J., Chen, W., Hubert, N., Li, Y., Zhu, S., Wang, J., … Li, J. (2023). Mitogenomic phylogeny, biogeography, and cryptic divergence of the genus *Silurus* (Siluriformes: Siluridae). Zoological Research, *2024*, *Vol. 45, Issue 4, Pages: 711-723*, 45(4), 711–723. 10.24272/J.ISSN.2095-8137.2023.311

20. Claus, M. P. A., van Kessel, N., & Olde Wolbers, R. (2021). De opmars van Europese meerval (Silurus glanis) in de Nederlandse wateren – huidige verspreiding en potentiële effecten (21–278). Bureau Waardenburg.

21. Copp, G. H., Britton, J. R., Cucherousset, J., García-Berthou, E., Kirk, R., Peeler, E., & Stakėnas, S. (2009). Voracious invader or benign feline? A review of the environmental biology of European catfish Silurus glanis in its native and introduced ranges. Fish and Fisheries, 10(3), 252–282. 10.1111/j.1467-2979.2008.00321.x

22. Cucherousset, J., Horký, P., Slavík, O., Ovidio, M., Arlinghaus, R., Boulêtreau, S., Britton, J. R., García-Berthou, E., & Santoul, F. (2018). Ecology, behaviour and management of the European catfish. Reviews in Fish Biology and Fisheries, 28(1), 177–190. 10.1007/s11160-017-9507-9

23. Danecek, P., Auton, A., Abecasis, G., Albers, C. A., Banks, E., DePristo, M. A., Handsaker, R. E., Lunter, G., Marth, G. T., Sherry, S. T., McVean, G., & Durbin, R. (2011). The variant call format and VCFtools. Bioinformatics, 27(15), 2156–2158. 10.1093/bioinformatics/btr330

24. Danecek, P., Bonfield, J. K., Liddle, J., Marshall, J., Ohan, V., Pollard, M. O., Whitwham, A., Keane, T., McCarthy, S. A., Davies, R. M., & Li, H. (2021). Twelve years of SAMtools and BCFtools. GigaScience, 10(2), giab008. 10.1093/gigascience/giab008

25. Derks, E. T., Verspui, R., Kamman, J. H., Schaub, B. E. M., & Dijkstra, M. (2022). Meervalonderzoek Rijnland. Populatieomvang Westeinderplassen en verspreiding over de Rijnlandse boezem. Sportvisserij Nederland & Hoogheemraadschap van Rijnland. https://www.sportvisserijnederland.nl/files/meervalonderzoek-rijnland-2022-definitief-pdf_15055.pdf

26. Doekes, H. P., Bijma, P., & Windig, J. J. (2021). How Depressing Is Inbreeding? A Meta-Analysis of 30 Years of Research on the Effects of Inbreeding in Livestock. Genes, 12(6). 10.3390/GENES12060926

27. Frankham, R. (1995). Conservation genetics. Annual Review of Genetics, 29, 305–327. 10.1146/annurev.ge.29.120195.001513

28. Frankham, R. (2015). Genetic rescue of small inbred populations: meta-analysis reveals large and consistent benefits of gene flow. Molecular Ecology, 24(11), 2610–2618. 10.1111/mec.13139

29. Franquet, S., Verhelst, P., Bervoets, L., Baeyens, R., Vermeersch, S., Schoelynck, J., Van den Neucker, T., & Pauwels, I. (2025). Large-scale movement patterns of European catfish (Silurus glanis L.) in the Scheldt River basin, Belgium. Journal of Fish Biology, 106(6), 1907–1913. 10.1111/jfb.16066

30. Gargiulo, R., Budde, K. B., & Heuertz, M. (2025). Mind the lag: understanding genetic extinction debt for conservation. Trends in Ecology & Evolution, 40(3), 228–237. 10.1016/j.tree.2024.10.008

31. Garrison, E., & Marth, G. (2012). Haplotype-based variant detection from short-read sequencing. In arXiv.

32. Goedbloed, D. J., van Hooft, P., Megens, H.-J., Langenbeck, K., Lutz, W., Crooijmans, R. P. M. A., van Wieren, S. E., Ydenberg, R. C., & Prins, H. H. T. (2013). Reintroductions and genetic introgression from domestic pigs have shaped the genetic population structure of Northwest European wild boar. BMC Genetics, 14, 43. 10.1186/1471-2156-14-43

33. Hedrick, P. W., & Garcia-Dorado, A. (2016). Understanding inbreeding depression, purging, and genetic rescue. Trends in Ecology & Evolution, 31(12), 940–952. 10.1016/j.tree.2016.09.005

34. Holborn, M. K., Kess, T., Nugent, C. M., Brodeur, N. N., Adesola, J., Cronmiller, E., Hamilton, L. C., Jones, R. A., Lenentine, B. L., MacDonnell, A., McBride, M., Messmer, A., de Mestral, L., Moreau, D. T. R., Wilson, T., Bradbury, I. R., & Wringe, B. F. (2025). Improved estimation of aquaculture associated European introgression in a captive breeding program for endangered Atlantic salmon. Conservation Genetics, 26, 235–247. 10.1007/s10592-024-01662-2

35. Hoorman, M. (2016). De opkomst van de Europese meerval. RAVON Magazine, 61, 24–27. https://www.ravon.nl/publicaties/de-opkomst-van-de-europese-meerval/

36. Hoorweg, M. K., Schaub, B. E. M., Dijkstra, M., Verspui, R., & Kamman, J. H. (2014). Europese meerval (Silurus glanis) in de Westeinderplassen: populatieschatting, habitateisen, migratiegedrag en implicaties voor waterbeheer. Sportvisserij Nederland.

37. Hutchings, J. A. (2014). Unintentional selection, unanticipated insights: introductions, stocking and the evolutionary ecology of fishes. Journal of Fish Biology, 85(6), 1907–1926. 10.1111/jfb.12545

38. Iwasaki, W., Fukunaga, T., Isagozawa, R., Yamada, K., Maeda, Y., Satoh, T. P., Sado, T., Mabuchi, K., Takeshima, H., Miya, M., & Nishida, M. (2013). MitoFish and MitoAnnotator: a mitochondrial genome database of fish with an accurate and automatic annotation pipeline. Molecular Biology and Evolution, 30(11), 2531–2540. 10.1093/molbev/mst141

39. Kolmogorov, M., Yuan, J., Lin, Y., & Pevzner, P. A. (2019). Assembly of long, error-prone reads using repeat graphs. Nature Biotechnology, 37(5), 540–546. 10.1038/s41587-019-0072-8

40. Kranenbarg, J., Megens, H.-J., & Groen, M. (2026). De Europese meerval in Nederland: van ijstijdrelict tot klimaatopportunist. RAVON, 28(1), 14–19.

41. Kranenbarg, Jan., Herder, Jelger., Emmerik, W. van., & Groen, Mark. (2022). Visatlas van Nederland. Stichting RAVON, Sportvisserij Nederland, en Noordboek.

42. Larkin, M. A., Blackshields, G., Brown, N. P., Chenna, R., McGettigan, P. A., McWilliam, H., Valentin, F., Wallace, I. M., Wilm, A., Lopez, R., Thompson, J. D., Gibson, T. J., & Higgins, D. G. (2007). Clustal W and Clustal X version 2.0. Bioinformatics, 23(21), 2947–2948. 10.1093/bioinformatics/btm404

43. Li, H. (2018). Minimap2: pairwise alignment for nucleotide sequences. Bioinformatics, 34(18), 3094–3100. 10.1093/bioinformatics/bty191

44. Li, H., Handsaker, B., Wysoker, A., Fennell, T., Ruan, J., Homer, N., Marth, G., Abecasis, G., & Durbin, R. (2009). The Sequence Alignment/Map format and SAMtools. Bioinformatics, 25(16), 2078–2079. 10.1093/bioinformatics/btp352

45. Linhart, O., Štěch, L., Švarc, J., Rodina, M., Audebert, J. P., Grecu, J., & Billard, R. (2002). The culture of the European catfish, Silurus glanis, in the Czech Republic and in France. Aquatic Living Resources, 15(2), 139–144. 10.1016/S0990-7440(02)01153-1

46. Lubach, D. (1854). Fragment uit het dagboek van een hengelaar, behandelende de vraag waar de visch gebleven is bij het droogmaken van het Haarlemmer Meer. Tijdschrift Voor Jagtkunde En Visscherij, 2, 16–48.

47. Manni, M., Berkeley, M. R., Seppey, M., Simão, F. A., & Zdobnov, E. M. (2021). BUSCO update: novel and streamlined workflows along with broader and deeper phylogenetic coverage for scoring eukaryotic, prokaryotic, and viral genomes. Molecular Biology and Evolution, 38(10), 4647–4654. 10.1093/molbev/msab199

48. Pérez-Pereira, N., Caballero, A., & García-Dorado, A. (2022). Reviewing the consequences of genetic purging on the success of rescue programs. Conservation Genetics, 23, 1–17. 10.1007/s10592-021-01405-7

49. Robinson, J. T., Thorvaldsdóttir, H., Winckler, W., Guttman, M., Lander, E. S., Getz, G., & Mesirov, J. P. (2011). Integrative Genomics Viewer. Nature Biotechnology, 29(1), 24–26. 10.1038/nbt.1754

50. Romeijn, W. (2022). De opkomst van de meerval in Nederland – 2022: Verspreidingsonderzoek. Sportvisserij Nederland.

51. Saitou, N., & Nei, M. (1987). The neighbor-joining method: a new method for reconstructing phylogenetic trees. Molecular Biology and Evolution, 4(4), 406–425. 10.1093/oxfordjournals.molbev.a040454

52. San Román, I. C., Fleming, I. A., Duffy, S. J., Holborn, M. K., Smith, N., Messmer, A., Davenport, D., & Bradbury, I. R. (2025). Genetic monitoring suggests ongoing genetic change in wild salmon populations due to hybridization with aquaculture escapees. Conservation Genetics, 26, 347–360. 10.1007/s10592-025-01672-8

53. Segelbacher, G., Bosse, M., Burger, P., Galbusera, P., Godoy, J. A., Helsen, P., Hvilsom, C., Iacolina, L., Kahric, A., Manfrin, C., Nonic, M., Thizy, D., Tsvetkov, I., Veličković, N., Vilà, C., Wisely, S. M., & Buzan, E. (2022). New developments in the field of genomic technologies and their relevance to conservation management. Conservation Genetics, 23, 217–242. 10.1007/s10592-021-01415-5

54. Smyser, T. J., Tabak, M. A., Slootmaker, C., Robeson, M. S. I. I., Miller, R. S., Bosse, M., Megens, H.-J., Groenen, M. A. M., Paiva, S. R., de Faria, D. A., Blackburn, H. D., Schmit, B. S., & Piaggio, A. J. (2020). Mixed ancestry from wild and domestic lineages contributes to the rapid expansion of invasive feral swine. Molecular Ecology, 29(6), 1103–1119. 10.1111/mec.15392

55. Tamura, K., Stecher, G., & Kumar, S. (2021). MEGA11: Molecular Evolutionary Genetics Analysis version 11. Molecular Biology and Evolution, 38(7), 3022–3027. 10.1093/molbev/msab120

56. Todesco, M., Pascual, M. A., Owens, G. L., Ostevik, K. L., Moyers, B. T., Hübner, S., Heredia, S. M., Hahn, M. A., Caseys, C., Bock, D. G., & Rieseberg, L. H. (2016). Hybridization and extinction. Evolutionary Applications, 9(7), 892–908. 10.1111/eva.12367

57. Triantafyllidis, A., Krieg, F., Cottin, C., Abatzopoulos, T. J., Triantaphyllidis, C., & Guyomard, R. (2002). Genetic structure and phylogeography of European catfish (Silurus glanis) populations. Molecular Ecology, 11(6), 1039–1055. 10.1046/j.1365-294X.2002.01501.x

58. Valk, S., Megens, H.-J., Kamermans, P., & Tonk, L. (2026). Insights into a native oyster restoration seascape: Genetic divergence between wild, foreign, and cultured Ostrea edulis populations. Conservation Genetics, 27, 56. 10.1007/s10592-026-01758-x

59. van Aalderen, R., & Beelen, P. (2011). De opkomst van de meerval in Nederland: Verspreidingsonderzoek. Sportvisserij Nederland.

60. van Emmerik, W. A. M. (2009). Kennisdocument Europese meerval, Silurus glanis (Linnaeus, 1758) (Kennisdocument 29). Sportvisserij Nederland. https://sportvisserijnederland.nl/files/europese-meerval_5372.pdf

61. Van Neer, W., & Ervynck, A. (2009). The Holocene occurrence of the European catfish (Silurus glanis) in Belgium: the archaeozoological evidence. Belgian Journal of Zoology, 139, 70–78.

62. Vroom, R., Kardinaal, E., Wullings, B., & Hoorweg, M. (2016). Meerval geïsoleerd: microsatelliet-analyse biedt inzicht in de verwantschappen tussen Nederlandse meervalpopulaties. VISionair, 42, 10–13.

63. Yıldız, B., Megens, H. J., Hvilsom, C., & Bosse, M. (2022). Genomic consequences of a century of inbreeding and isolation in the Danish wild boar population. Evolutionary Applications, 15(6), 954–966. 10.1111/EVA.13385

