## Supplementary Figures, tables, and mitogenomes for "Recent introgression is absorbing a genomically eroded relict population of European catfish (*Silurus glanis*)": README.txt

Westeinderplassen European catfish aligned mitogenomes
=========================================================

SUPPLEMENTARY PACKAGE
---------------------
Associated manuscript
---------------------
Rapid genomic transformation of a relict population of European catfish
(Silurus glanis) following recent introgression

Corresponding author
--------------------
Hendrik-Jan Megens
Animal Breeding and Genomics, Wageningen University & Research
hendrik-jan.megens@wur.nl

Package contents
----------------
1. Supplementary_Data_aligned_Mitogenomes.fas
   The supplied multiple-sequence alignment, preserved unchanged.

2. External_reference_mitogenomes.csv
   Machine-readable table listing the 11 external mitochondrial reference
   sequences present in the alignment.

3. External_reference_mitogenomes.xlsx
   Formatted version of the same table.

Alignment composition
---------------------
The alignment contains:
- 43 read-derived mitochondrial consensus sequences from Sigl001-Sigl043;
- one assembly-derived mitochondrial sequence from Sigl001;
- 11 external mitochondrial reference sequences.

Duplicate technical representation of Sigl001
---------------------------------------------
The assembly-derived Sigl001 sequence and the read-derived Sigl001 consensus
represent two technical reconstructions of the same biological individual.
They must not be treated as independent biological samples.

External-reference metadata
---------------------------
No geographic sampling locality or provenance has been inferred. Such
information must be obtained and verified directly from the corresponding
GenBank/RefSeq records or their associated BioSample records and
publications.

Data provenance
---------------
Raw Oxford Nanopore data and the primary genomic dataset are available from
the European Nucleotide Archive under project accession PRJEB88523
(ERP171616). External mitochondrial sequences remain available under their
respective GenBank/RefSeq accessions.
