## Supplementary Figures, tables, and mitogenomes for "Recent introgression is absorbing a genomically eroded relict population of European catfish (*Silurus glanis*)": Supplementary_Table_S2_catfish_ancestry_estimates.docx

**Supplementary Table S2. Individual metadata and integrated genomic classification**

European catfish from the Westeinderplassen. Nuclear classifications describe reconstructed genomic configurations rather than confirmed pedigrees.

| **Sample ID** | **Length** | **Coverage** | **Ancestry** | **Mt group** |
| --- | --- | --- | --- | --- |
| Sigl001 | 148 | 71.1 | **R** | Ia |
| Sigl002 | 138 | 26.6 | **R** | Ia |
| Sigl003 | 48 | 9.6 | F2i | Ia |
| Sigl004 | 96 | 14.1 | F2i | III |
| Sigl005 | 120 | 10.2 | **R** | Ib |
| Sigl006 | 112 | 8.9 | F1 | IIa |
| Sigl007 | 39 | 14.7 | F2i | Ia |
| Sigl008 | 53 | 32.6 | F2i | IIa |
| Sigl009 | 80 | 17.3 | F2br | IIa |
| Sigl010 | 178 | 14.8 | **E** | IIa |
| Sigl011 | 91 | 24.0 | F2i | IV |
| Sigl012 | 89 | 20.1 | F1 | Ia |
| Sigl013 | 44 | 12.5 | F3i* | IV |
| Sigl014 | 83 | 9.0 | F2br | Ia |
| Sigl015 | 49 | 15.7 | F2i | III |
| Sigl016 | 61 | 13.1 | F2br | IIa |
| Sigl017 | 130 | 7.6 | F1 | IV |
| Sigl018 | 111 | 19.5 | **R** | Ia |
| Sigl019 | 86 | 8.7 | F1 | IIa |
| Sigl020 | 136 | 7.7 | **R** | Ia |
| Sigl021 | 112 | 6.4 | F1 | III |
| Sigl022 | 30 | 5.0 | F2i | Ia |

| **Sample ID** | **Length** | **Coverage** | **Ancestry** | **Mt group** |
| --- | --- | --- | --- | --- |
| Sigl023 | 96 | 2.9 | F1 | Ia |
| Sigl024 | 94 | 3.7 | F2br | Ia |
| Sigl025 | 76 | 2.9 | F1 | IIa |
| Sigl026 | 97 | 3.3 | F1 | IIa |
| Sigl027 | 81 | 3.0 | F1 | IIa |
| Sigl028 | 56 | 2.5 | F2i* | IIb |
| Sigl029 | 96 | 5.8 | F1 | IIa |
| Sigl030 | 98 | 6.4 | F1 | IIa |
| Sigl031 | 81 | 6.7 | F1 | Ia |
| Sigl032 | 32 | 3.9 | F2i | IV |
| Sigl033 | 26 | 2.2 | F2br | IIa |
| Sigl034 | 31 | 2.3 | F2br | Ia |
| Sigl035 | 62 | 2.8 | F2br | IIa |
| Sigl036 | 71 | 3.3 | F1 | IIa |
| Sigl037 | 29 | 2.2 | F2br | Ia |
| Sigl038 | 30 | 1.8 | F2/3i | IIa |
| Sigl039 | 31 | 2.4 | F2/3i | Ia |
| Sigl040 | 97 | 3.5 | F1 | IIa |
| Sigl041 | 39 | 2.1 | F2/3i* | IIb |
| Sigl042 | 96 | 2.8 | F1 | III |
| Sigl043 | 103 | 4.1 | F2be* | IV |

Length is body length (cm). Coverage values are estimated nuclear-genome coverage. Ancestry is inferred nuclear genome ancestry. Mt group denotes mitochondrial haplogroup.

| **Code** | **Meaning** |
| --- | --- |
| **R** | Relict-like |
| **E** | External-like |
| **F1** | F1-like |
| **F2i** | F2 intercross-like |

| **Code** | **Meaning** |
| --- | --- |
| **F2br** | F2 backcross-like towards the relict background |
| **F2be** | Putative backcross to external source |
| **F2/3i** | Possible later-generation (e.g. 3^rd^ gen) admixed ancestry |
| ***** | asterisks indicate uncertainty. |
