## Supplementary figures and images for "Recent introgression is absorbing a genomically eroded relict population of European catfish (*Silurus glanis*)"

### Hapsharing24_Sigl001_contig_65_0.1.png

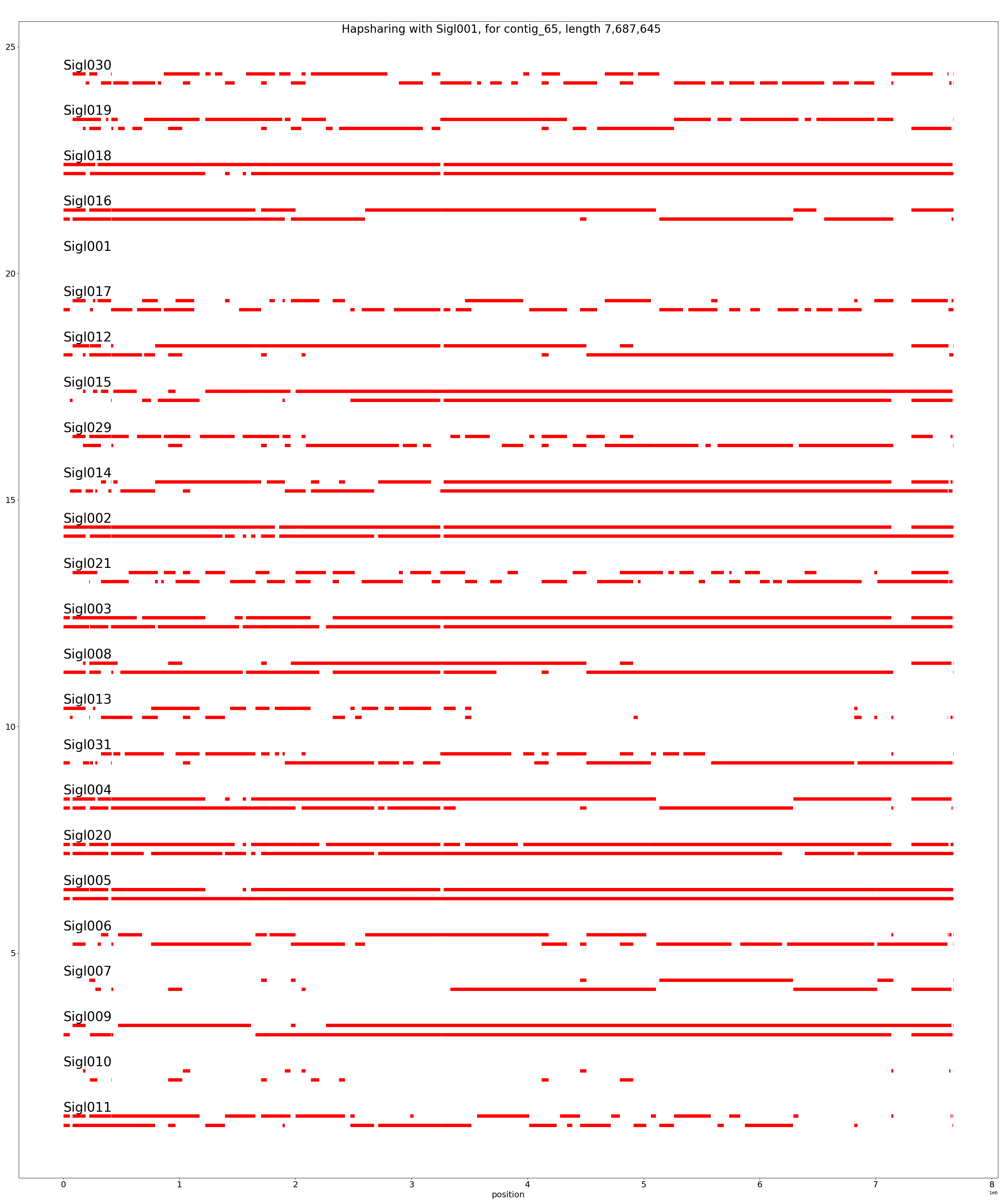

### Hapsharing24_Sigl001_contig_70_0.1.png

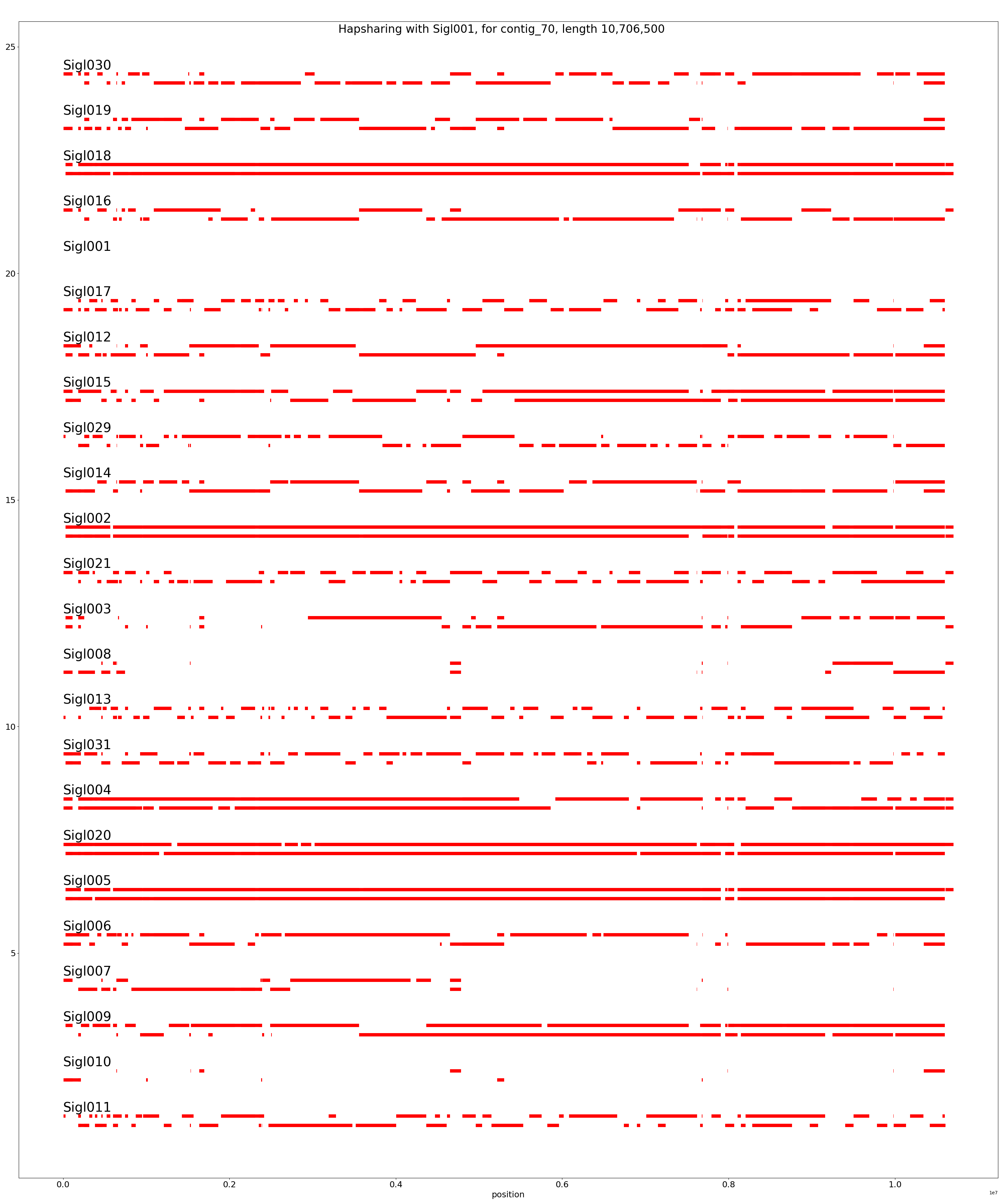

### Hapsharing24_Sigl001_contig_72_0.1.png

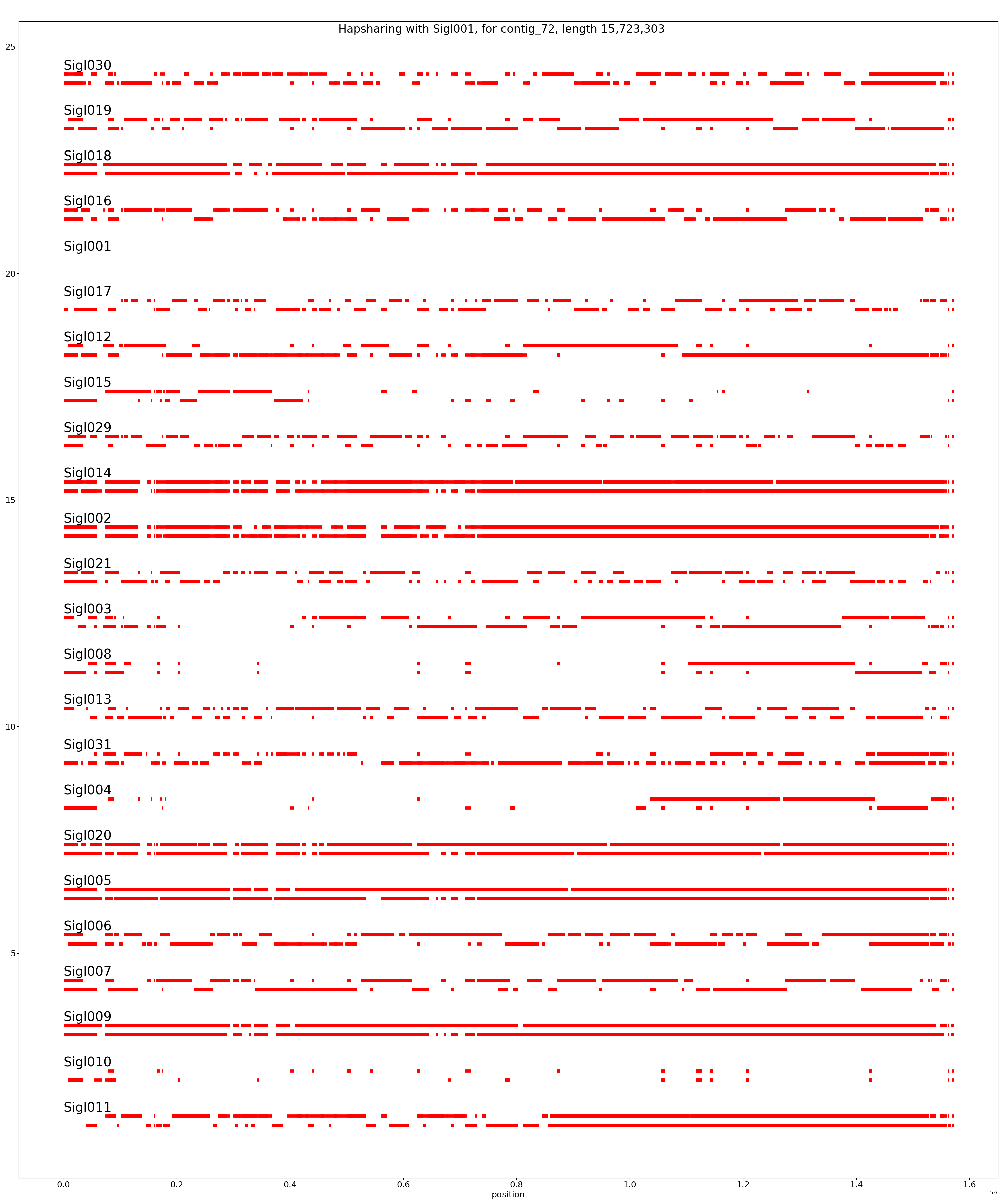

### Hapsharing24_Sigl001_contig_87_0.1.png

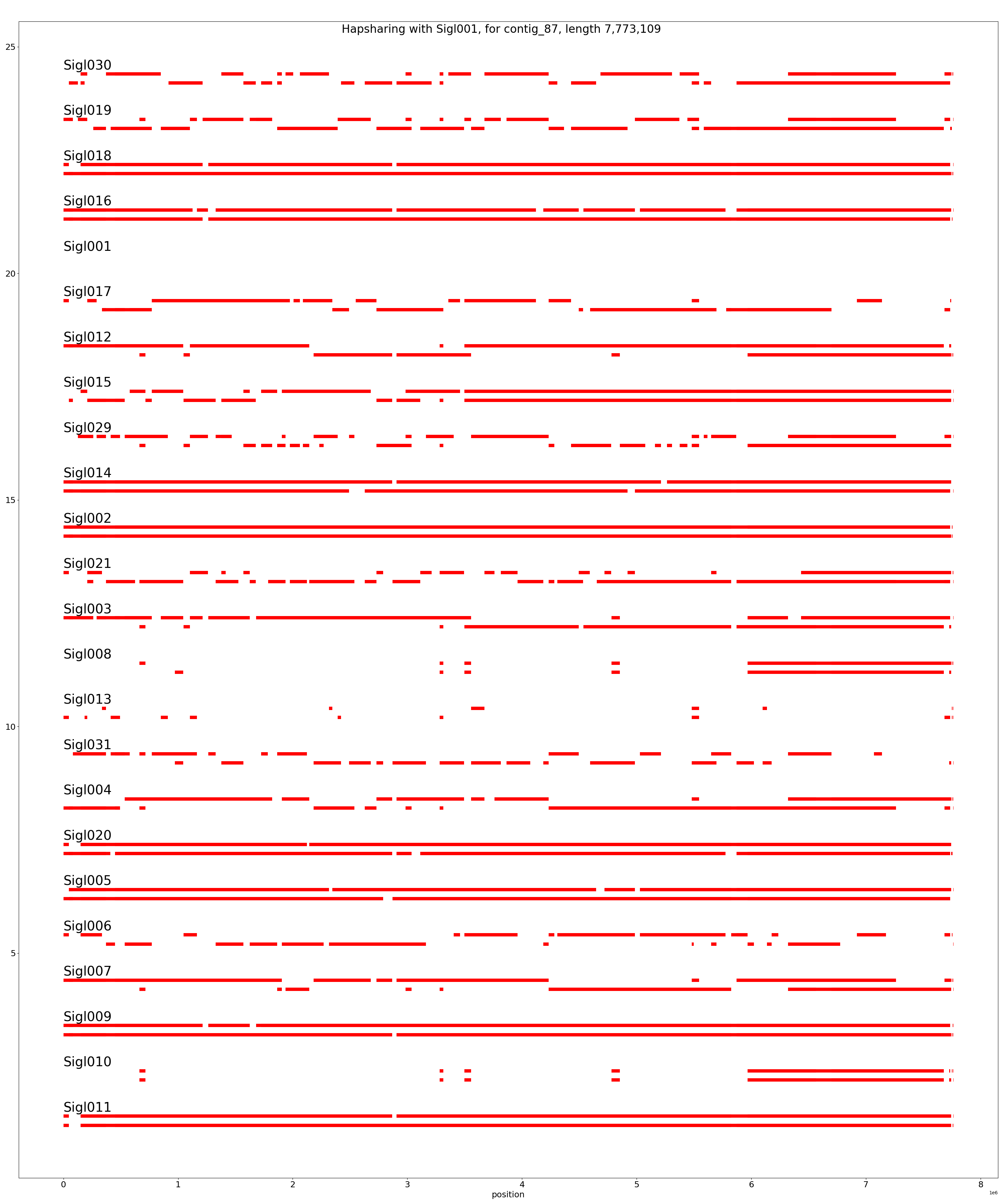

### Hapsharing24_Sigl001_contig_623_0.1.png

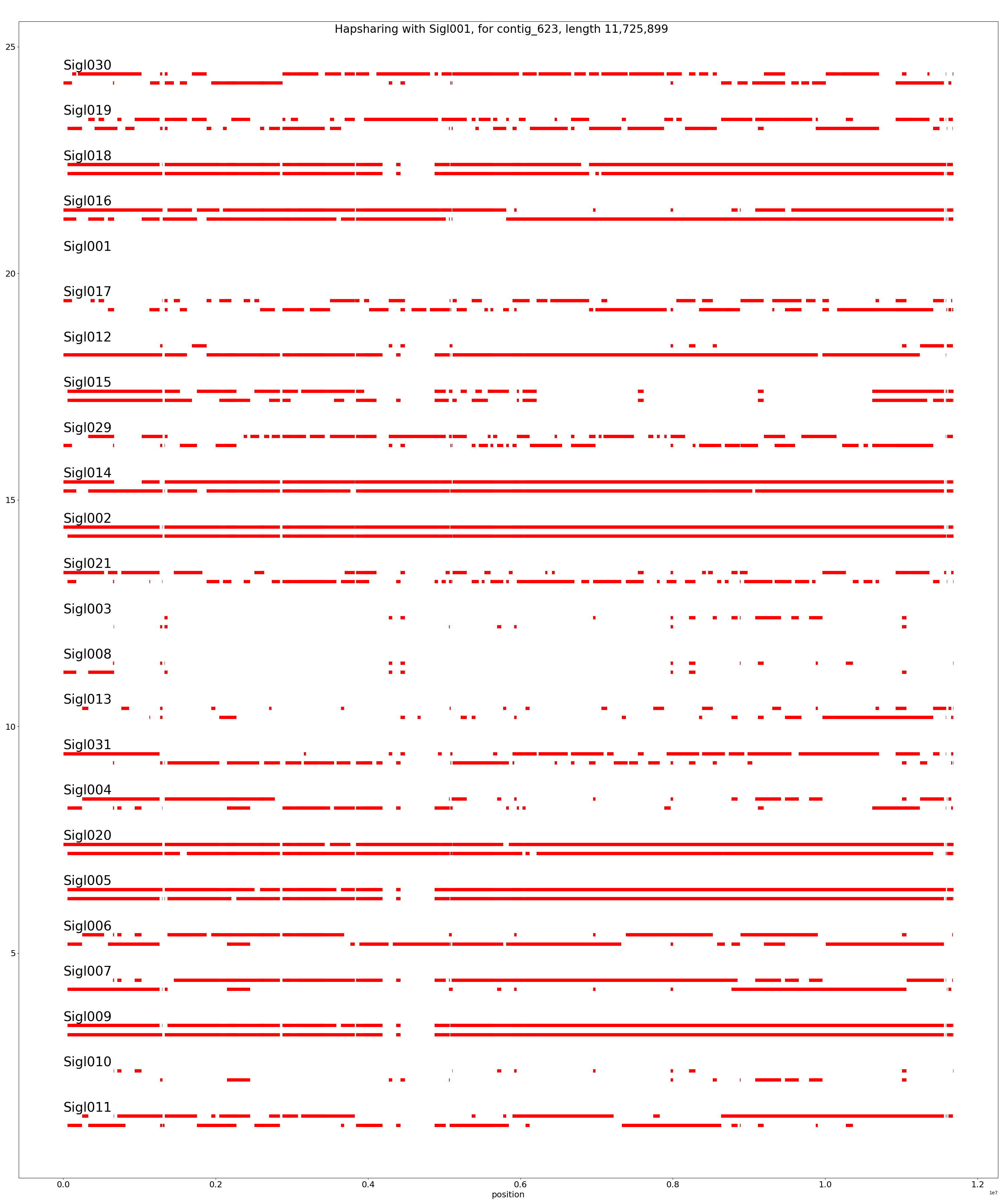

### Hapsharing24_Sigl001_contig_634_0.1.png

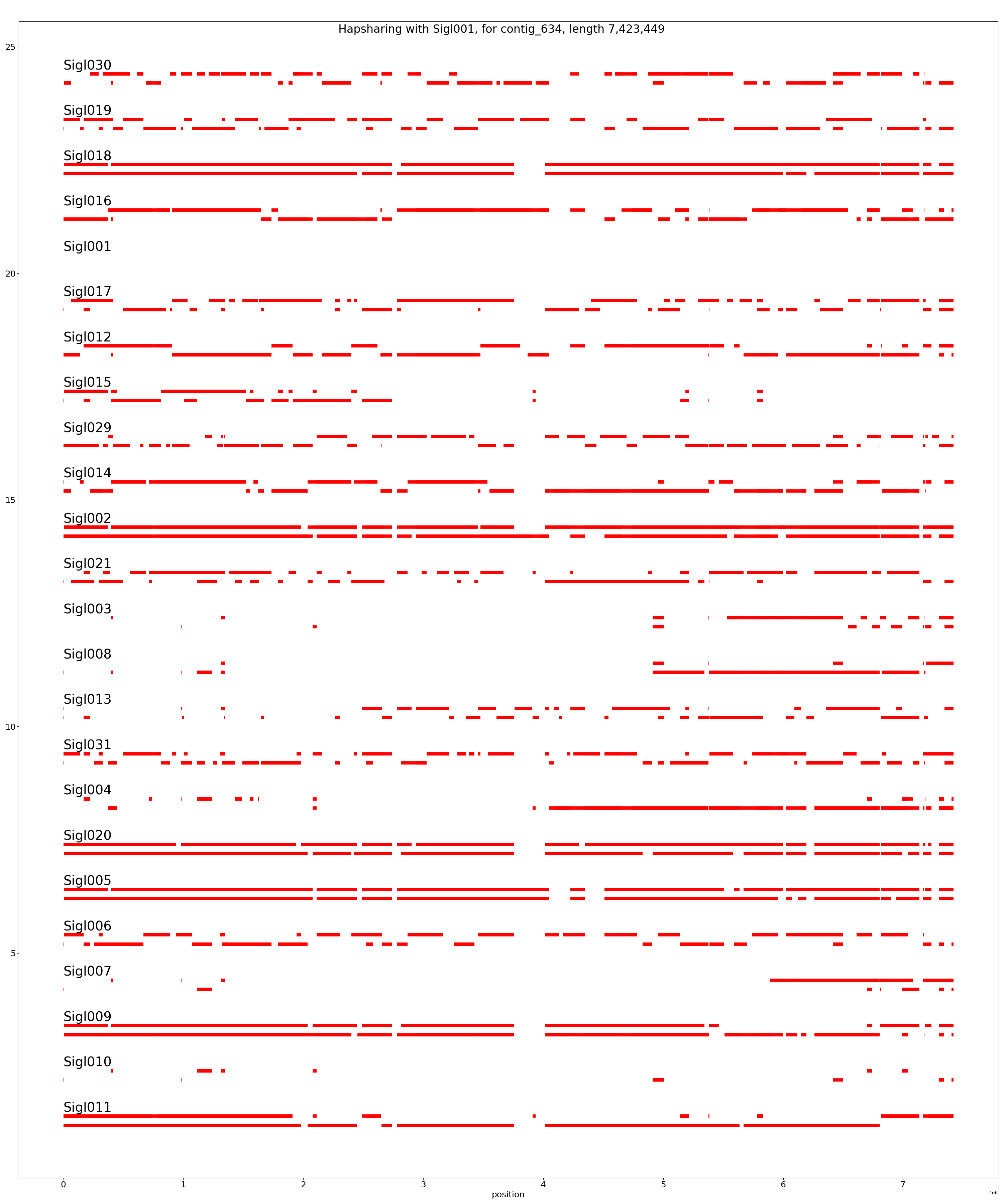

### Hapsharing24_Sigl001_contig_791_0.1.png

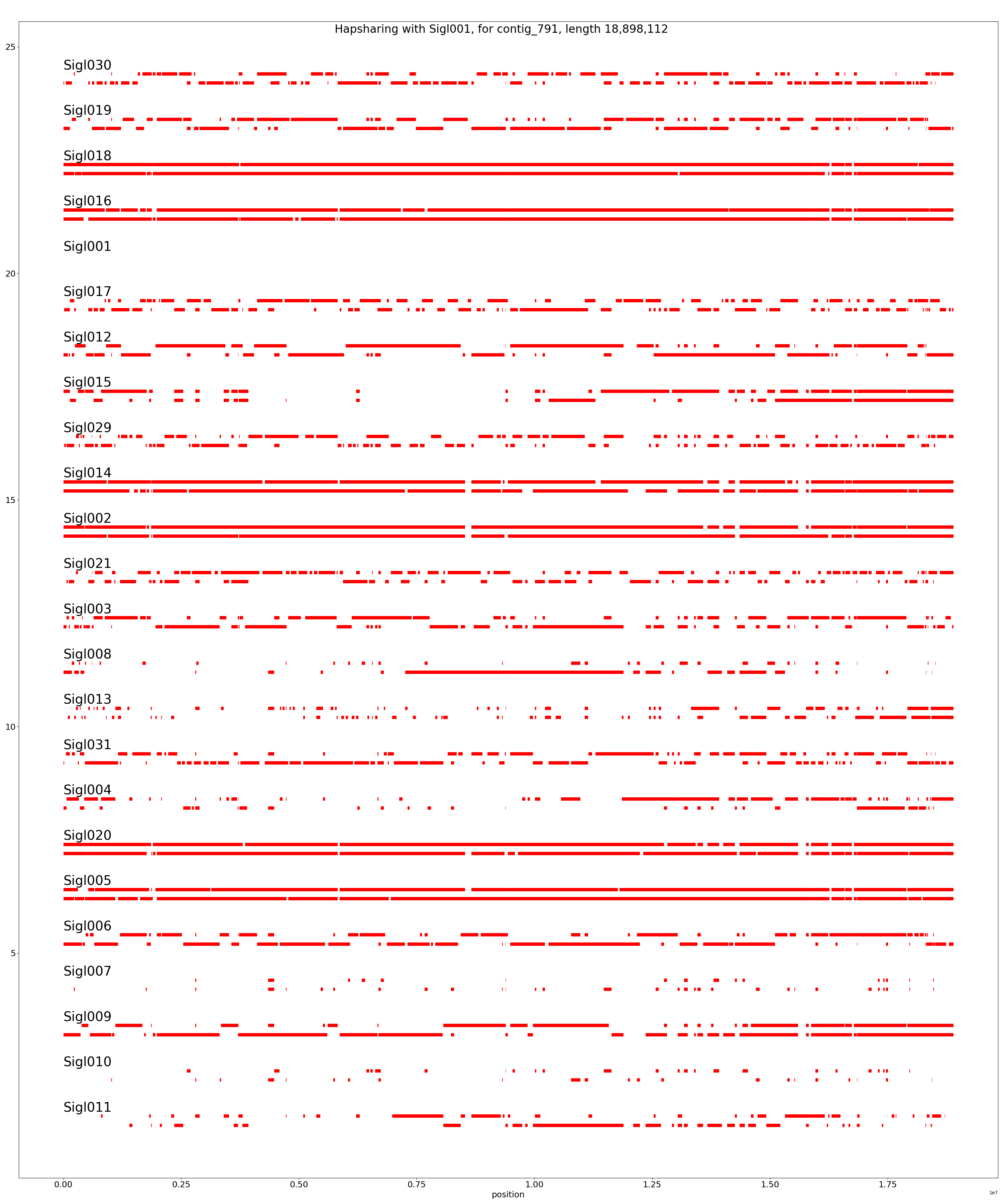

### Hapsharing24_Sigl001_contig_821_0.1.png

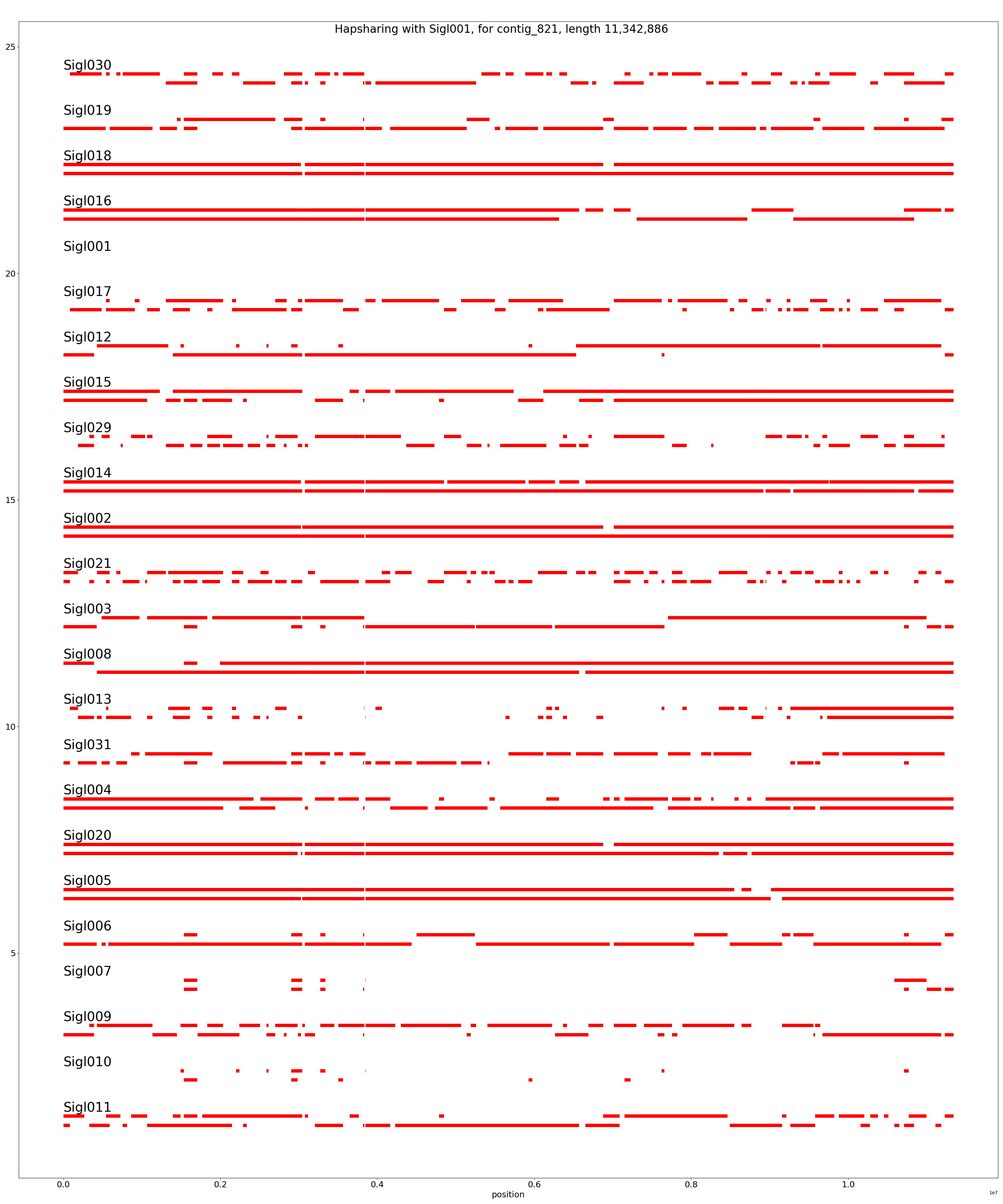

### Hapsharing24_Sigl001_contig_873_0.1.png

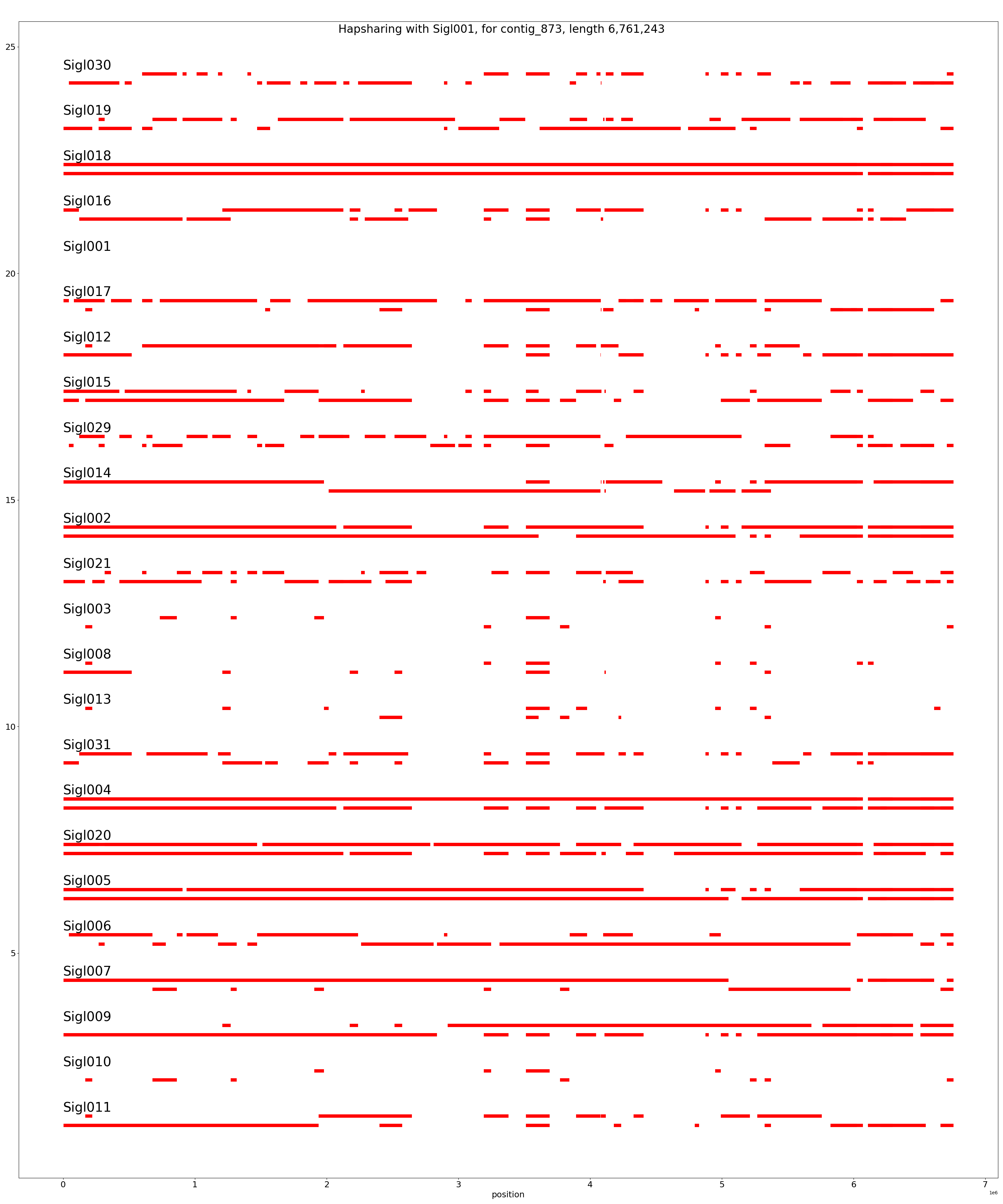

### Hapsharing24_Sigl001_contig_877_0.1.png

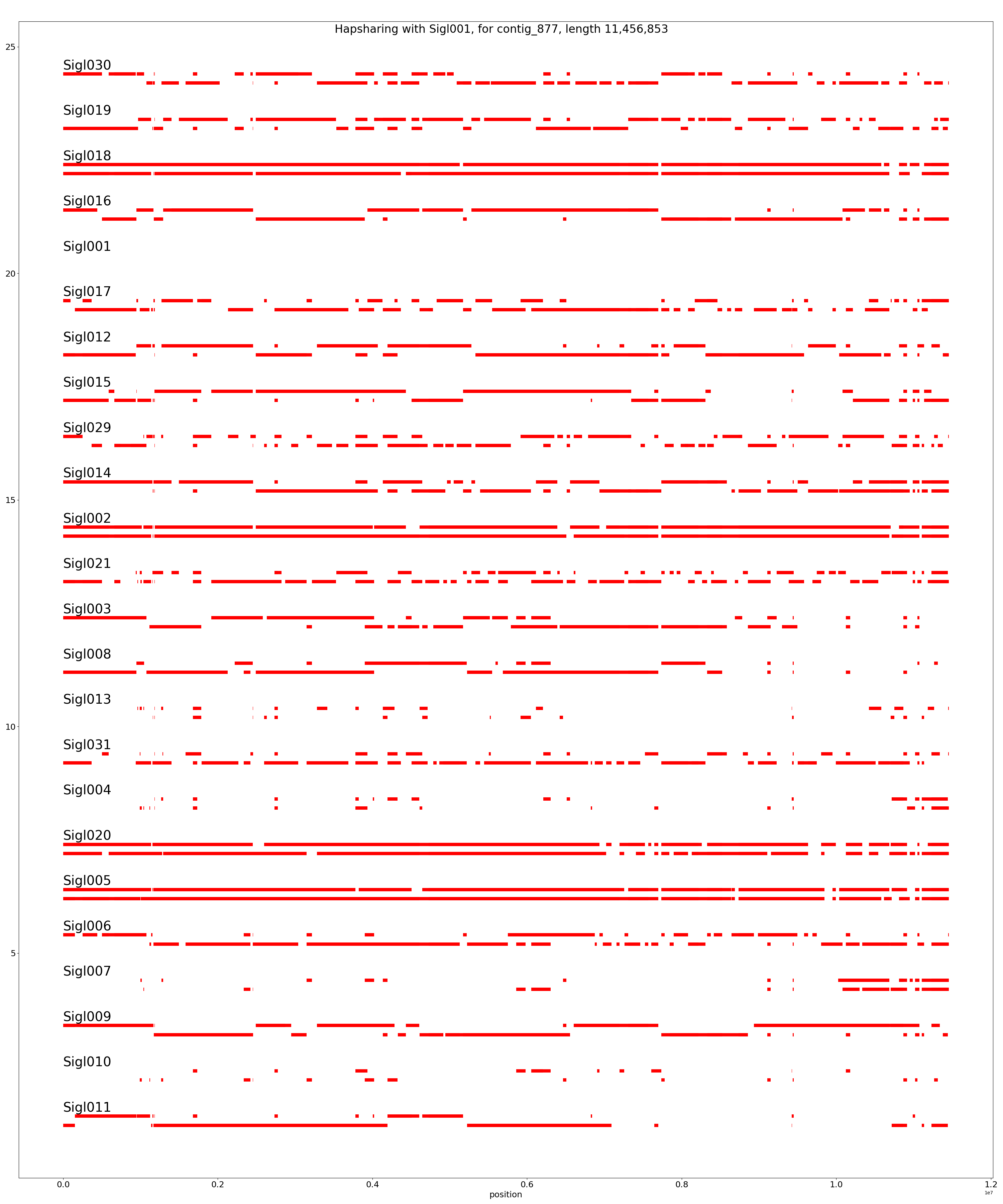

### Hapsharing24_Sigl001_contig_908_0.1.png

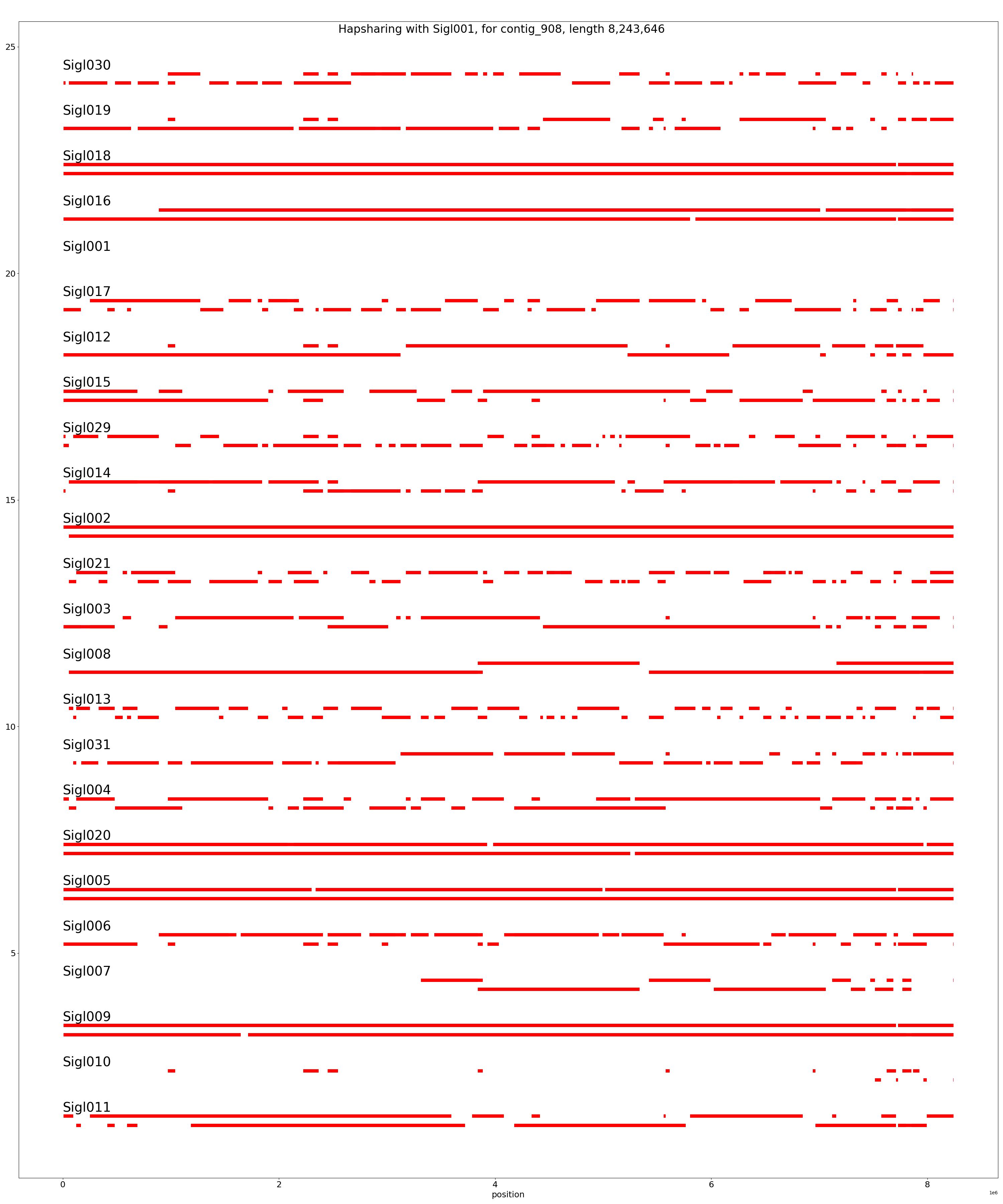

### Hapsharing24_Sigl001_contig_987_0.1.png

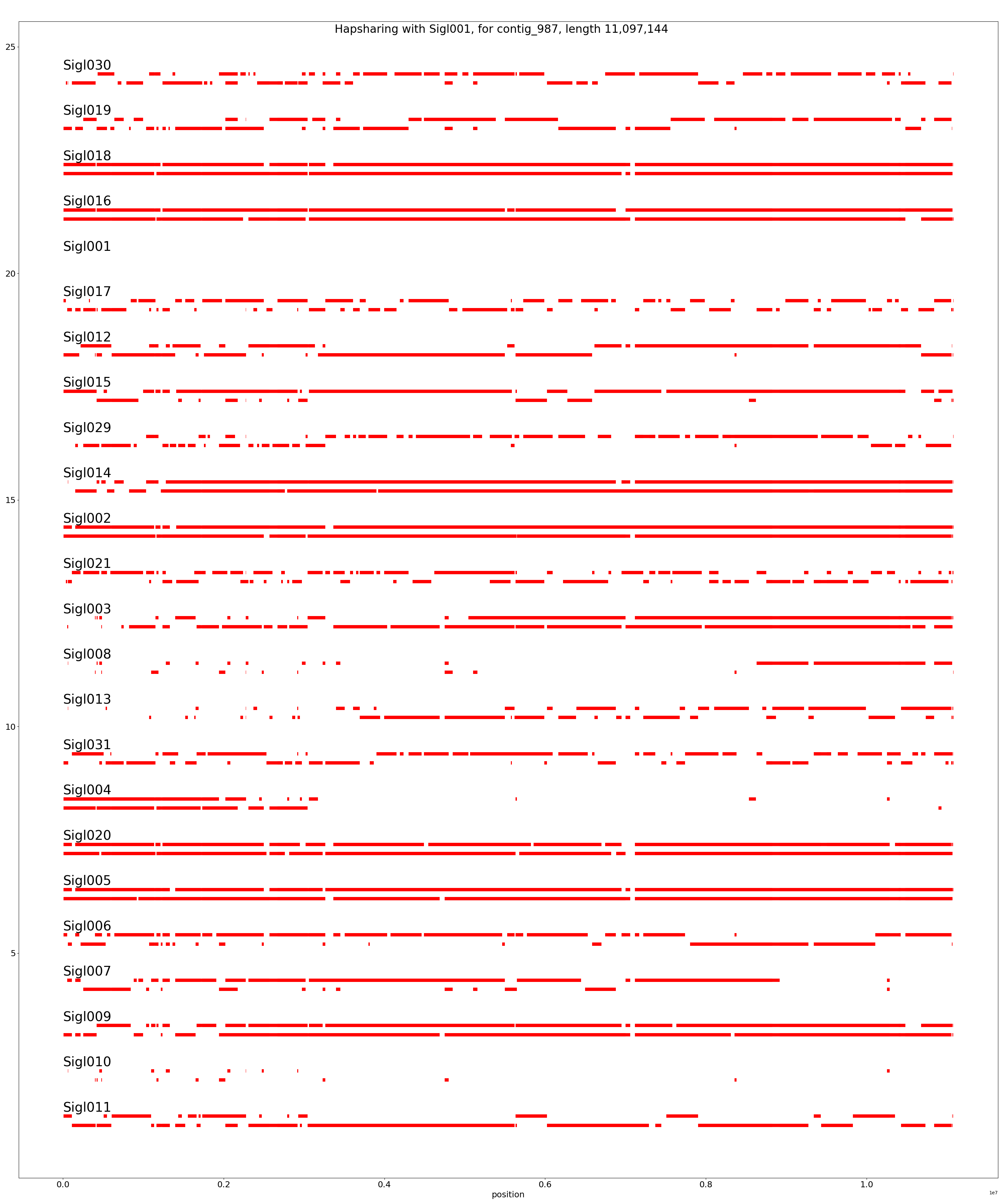

### Hapsharing24_Sigl010_contig_12_0.1.png

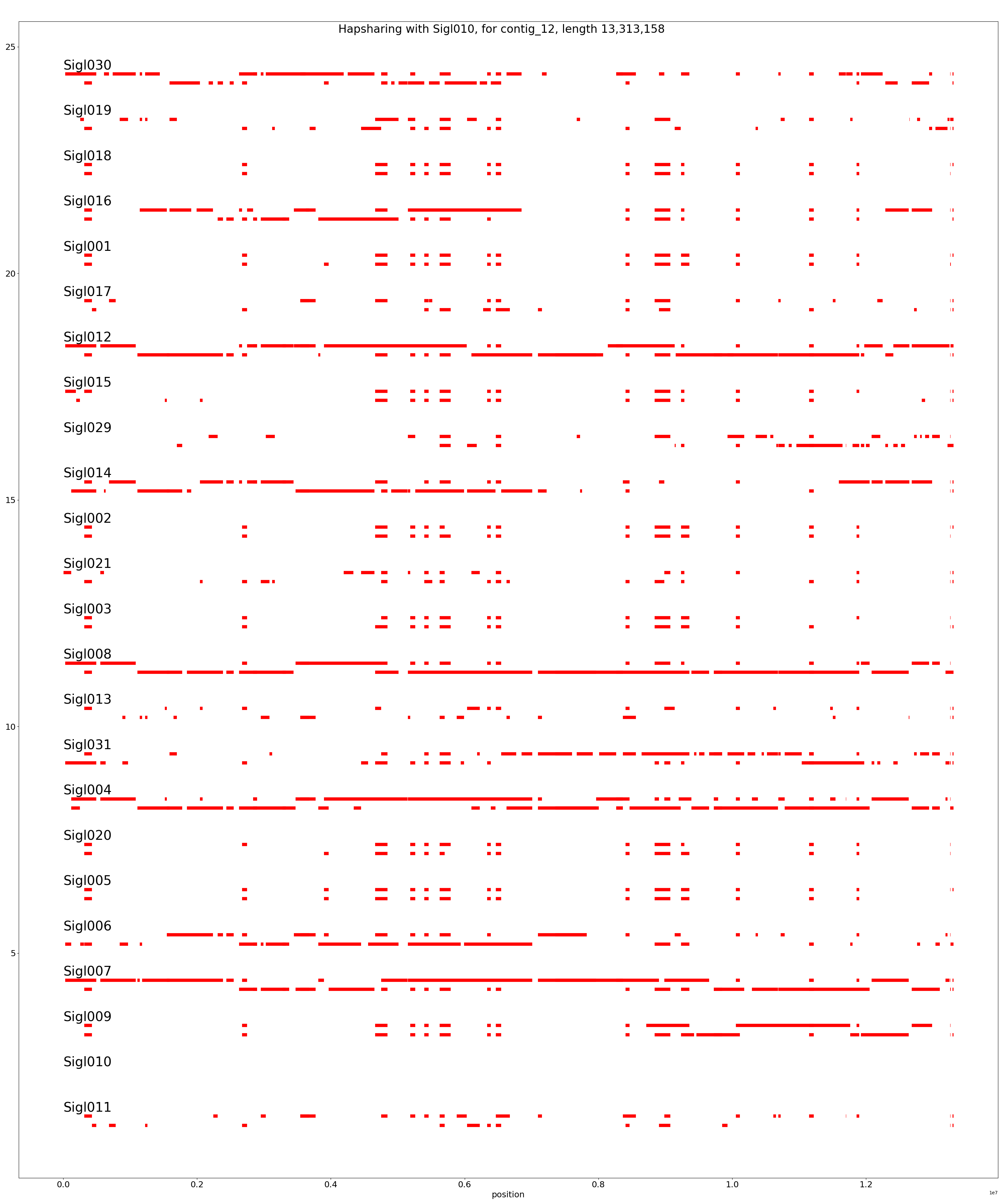

### Hapsharing24_Sigl010_contig_13_0.1.png

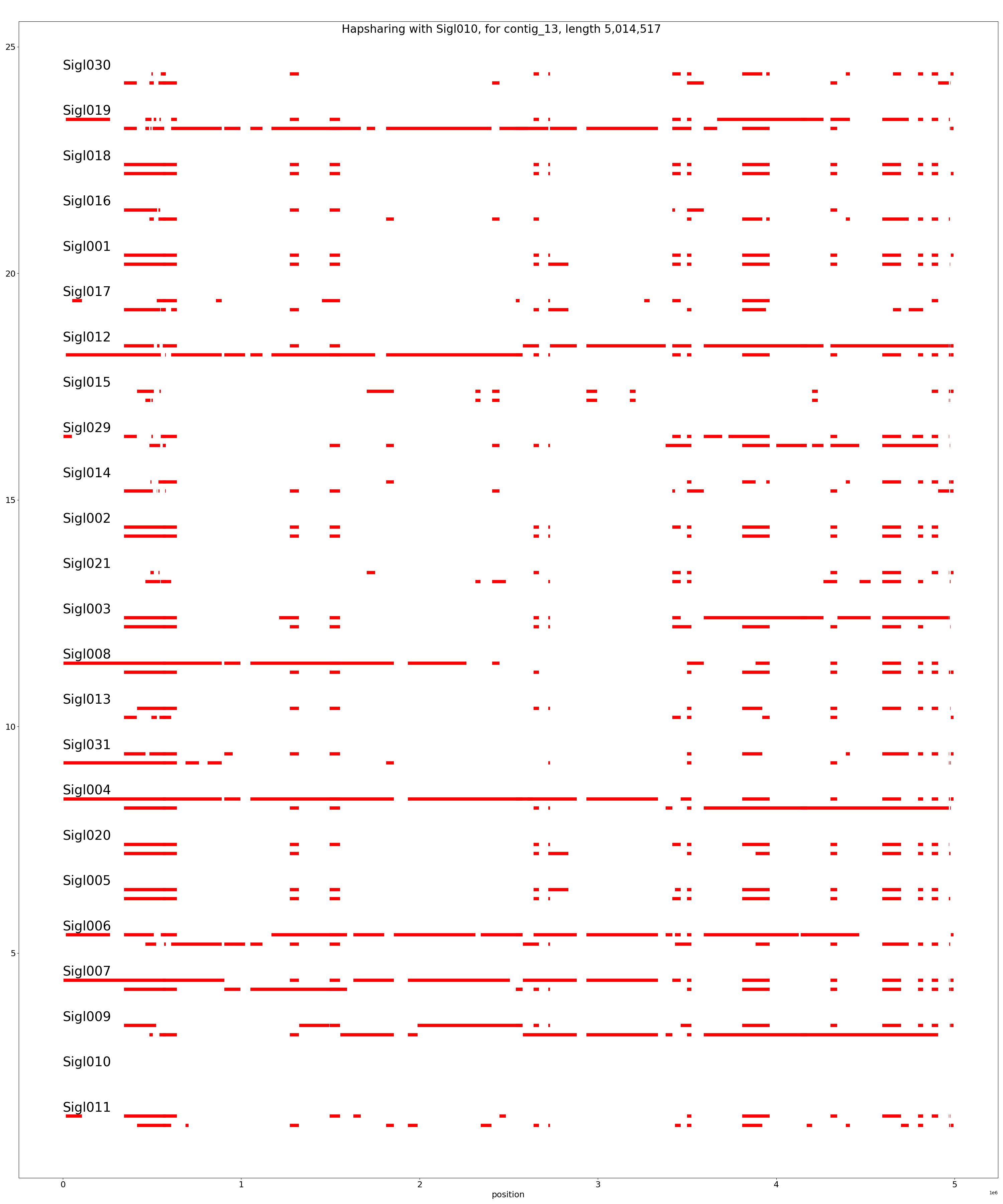

### Hapsharing24_Sigl010_contig_17_0.1.png

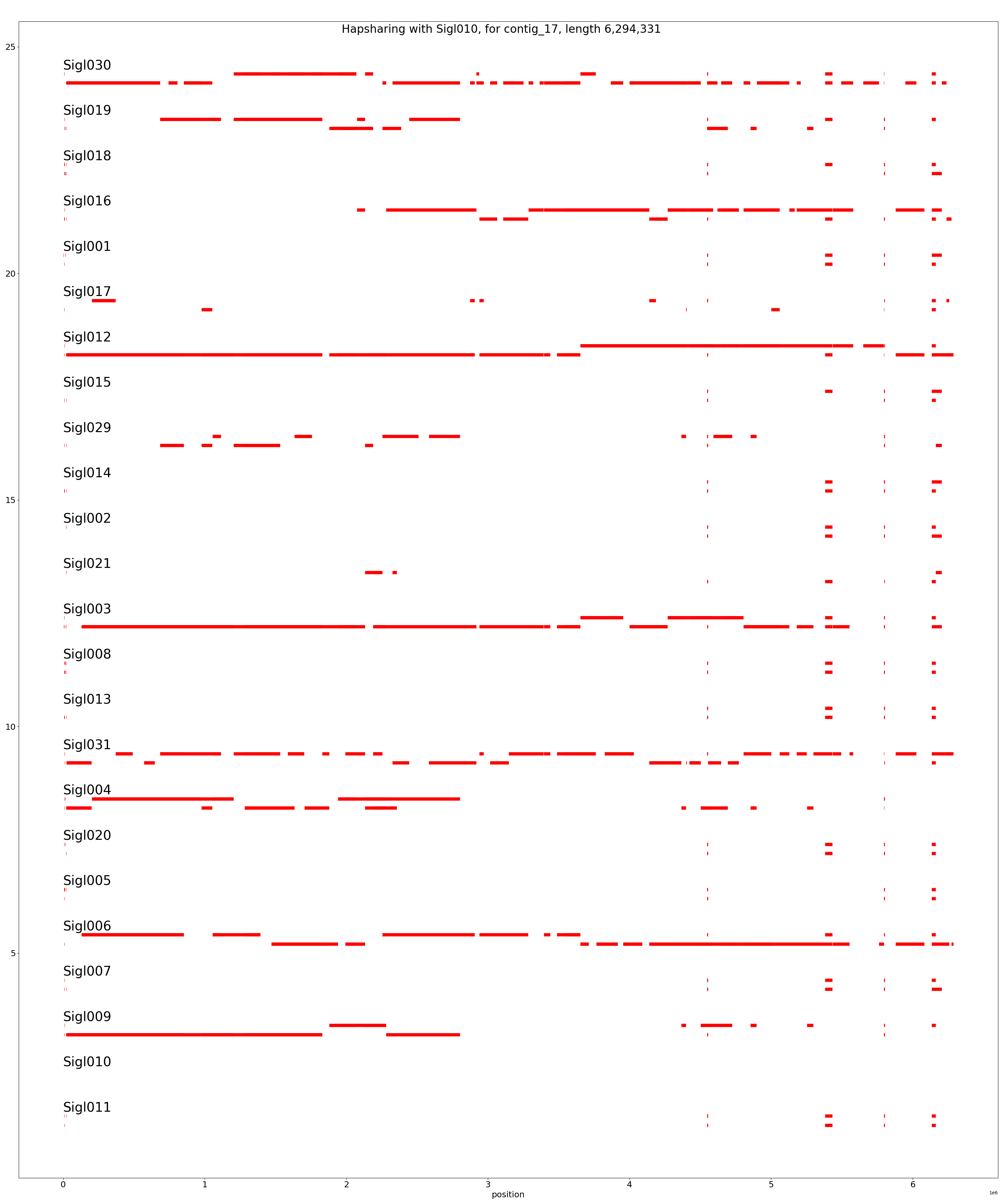

### Hapsharing24_Sigl010_contig_33_0.1.png

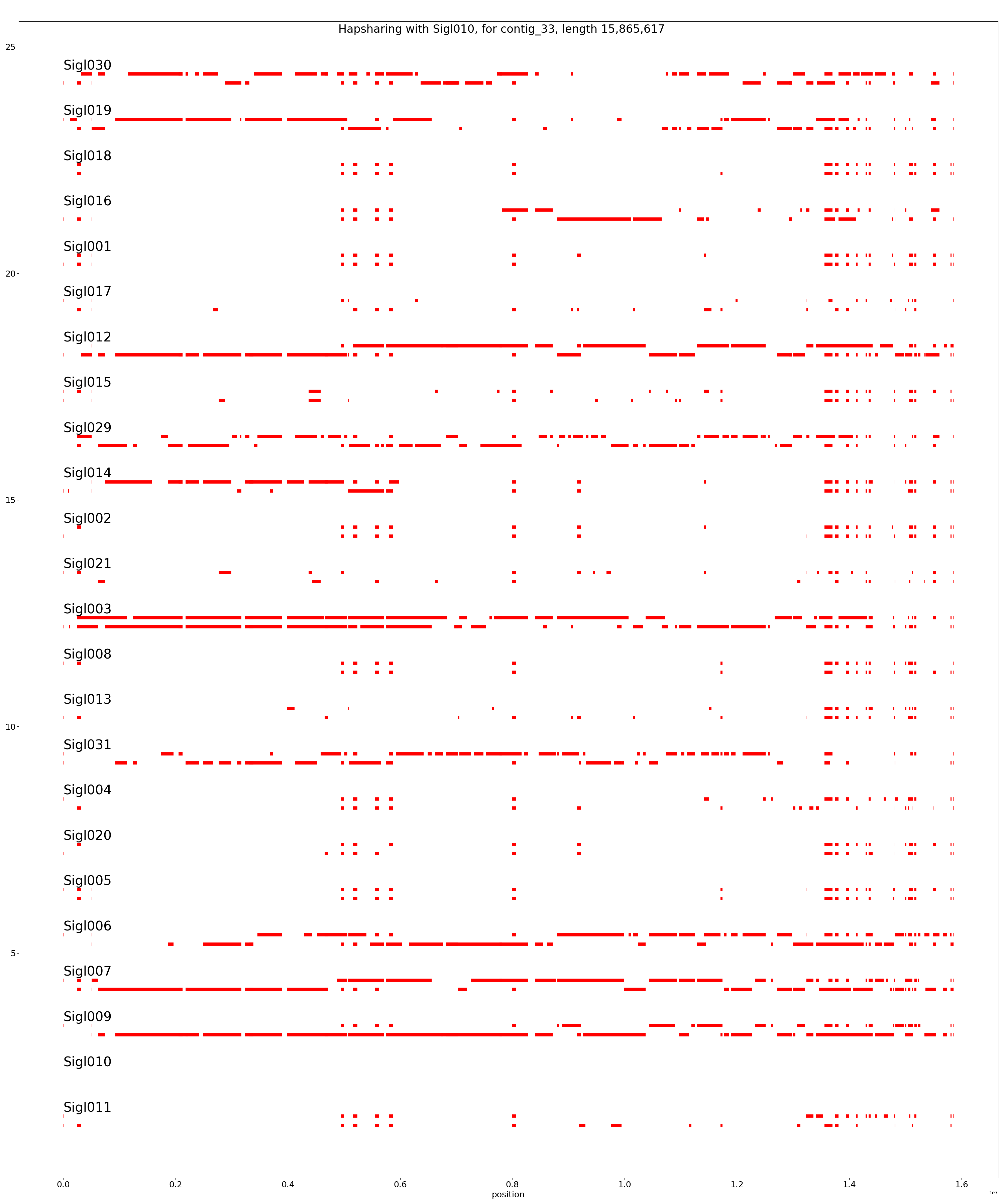

### Hapsharing24_Sigl010_contig_47_0.1.png

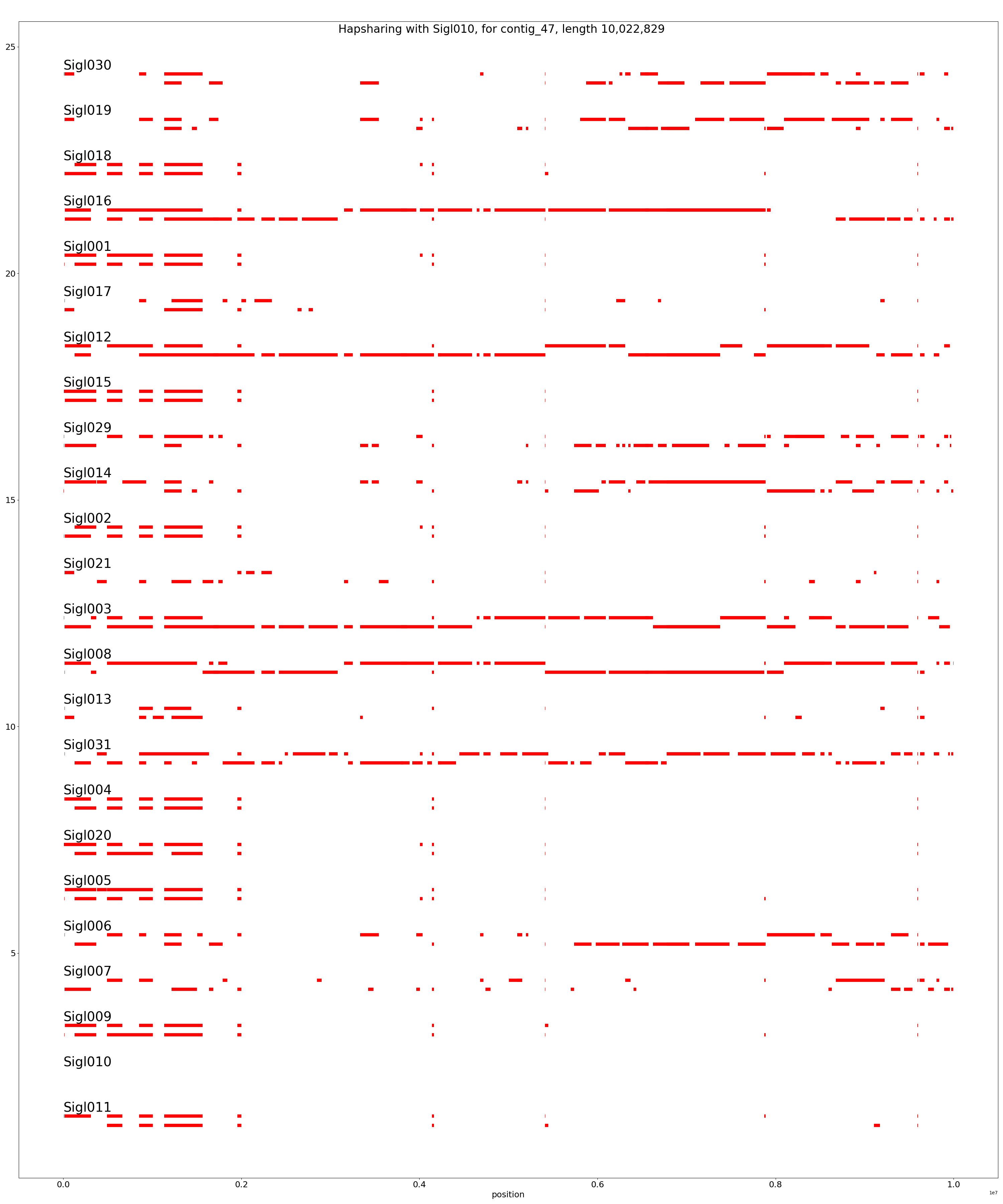

### Hapsharing24_Sigl010_contig_48_0.1.png

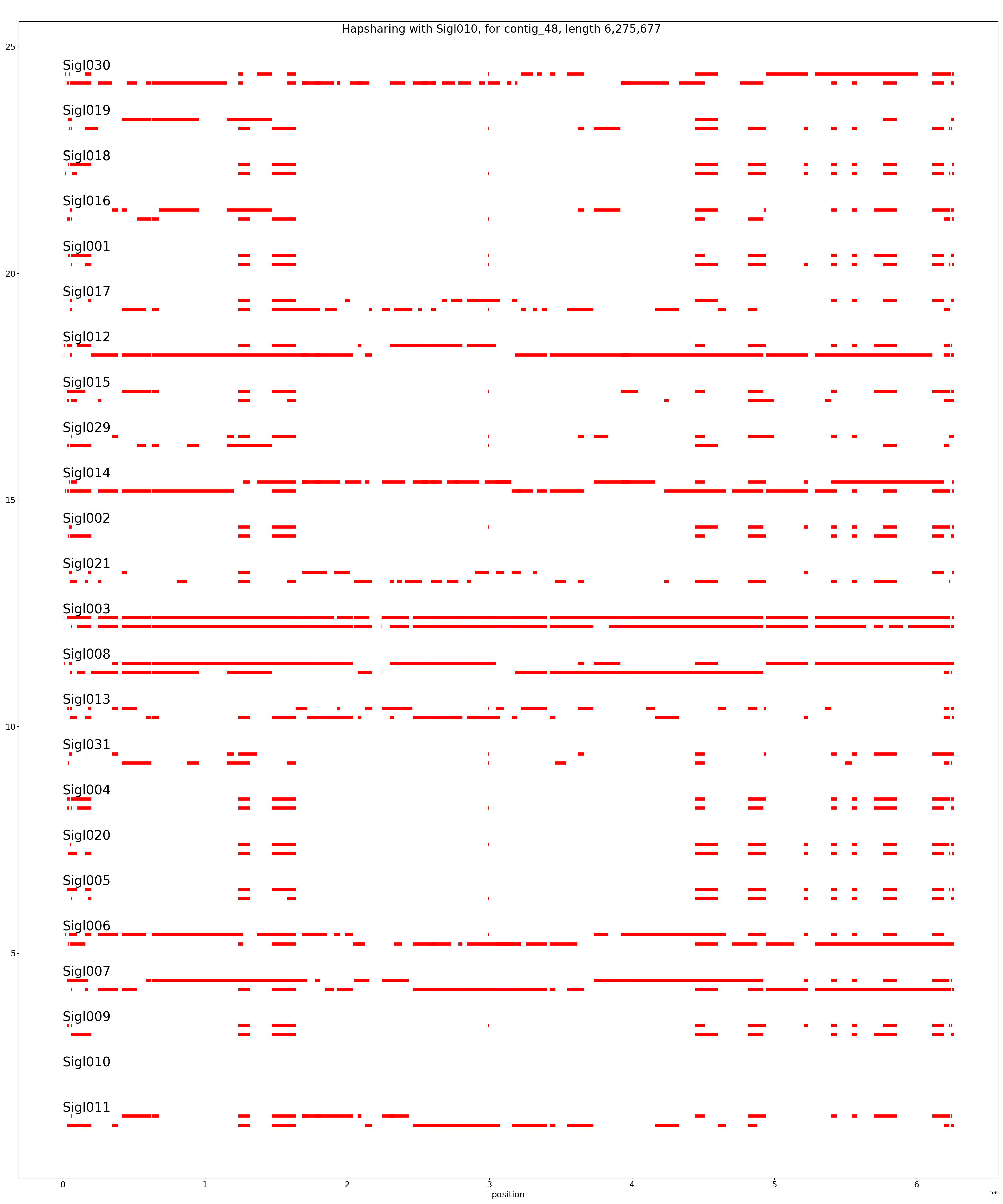

### Hapsharing24_Sigl010_contig_65_0.1.png

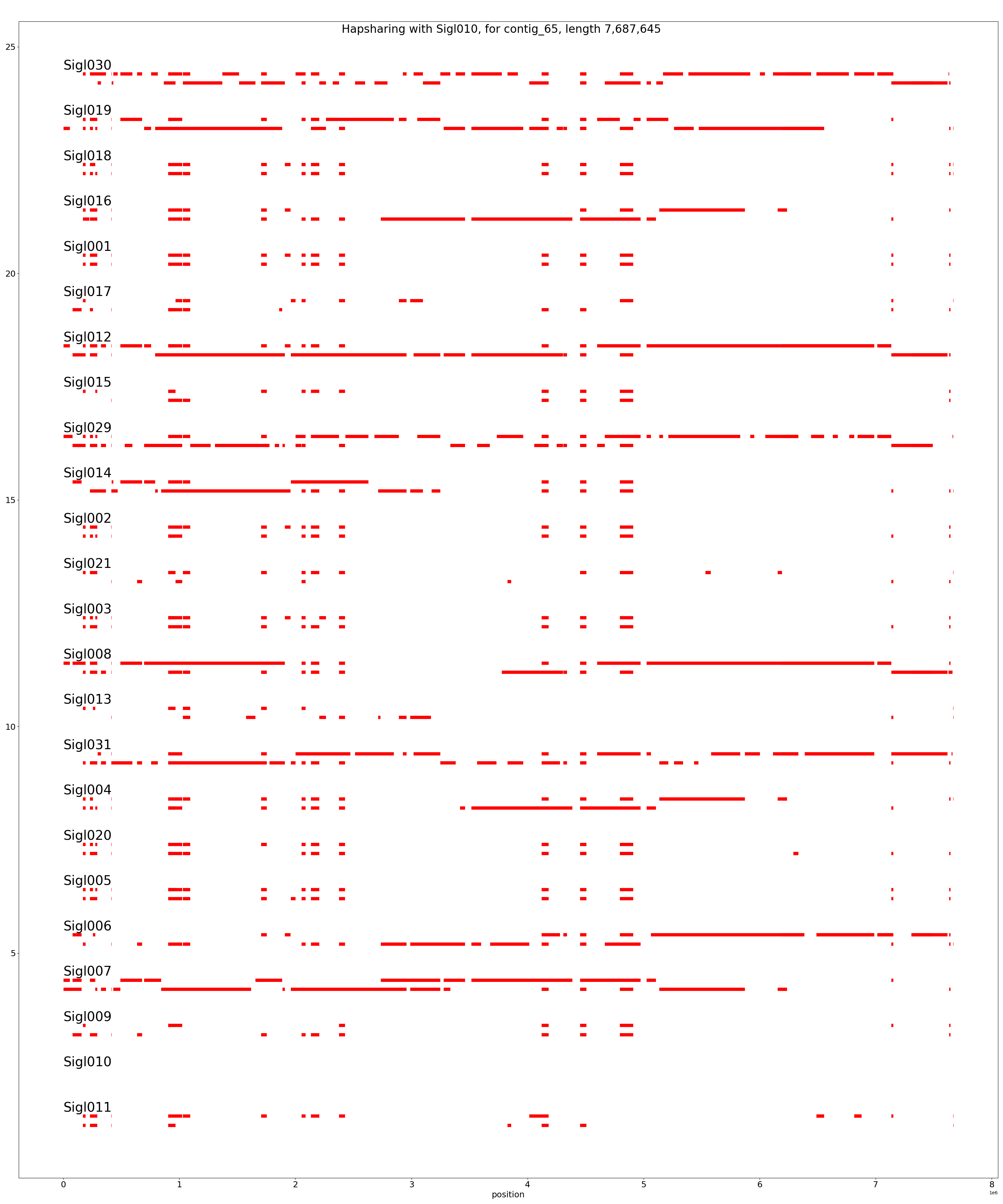

### Hapsharing24_Sigl010_contig_70_0.1.png

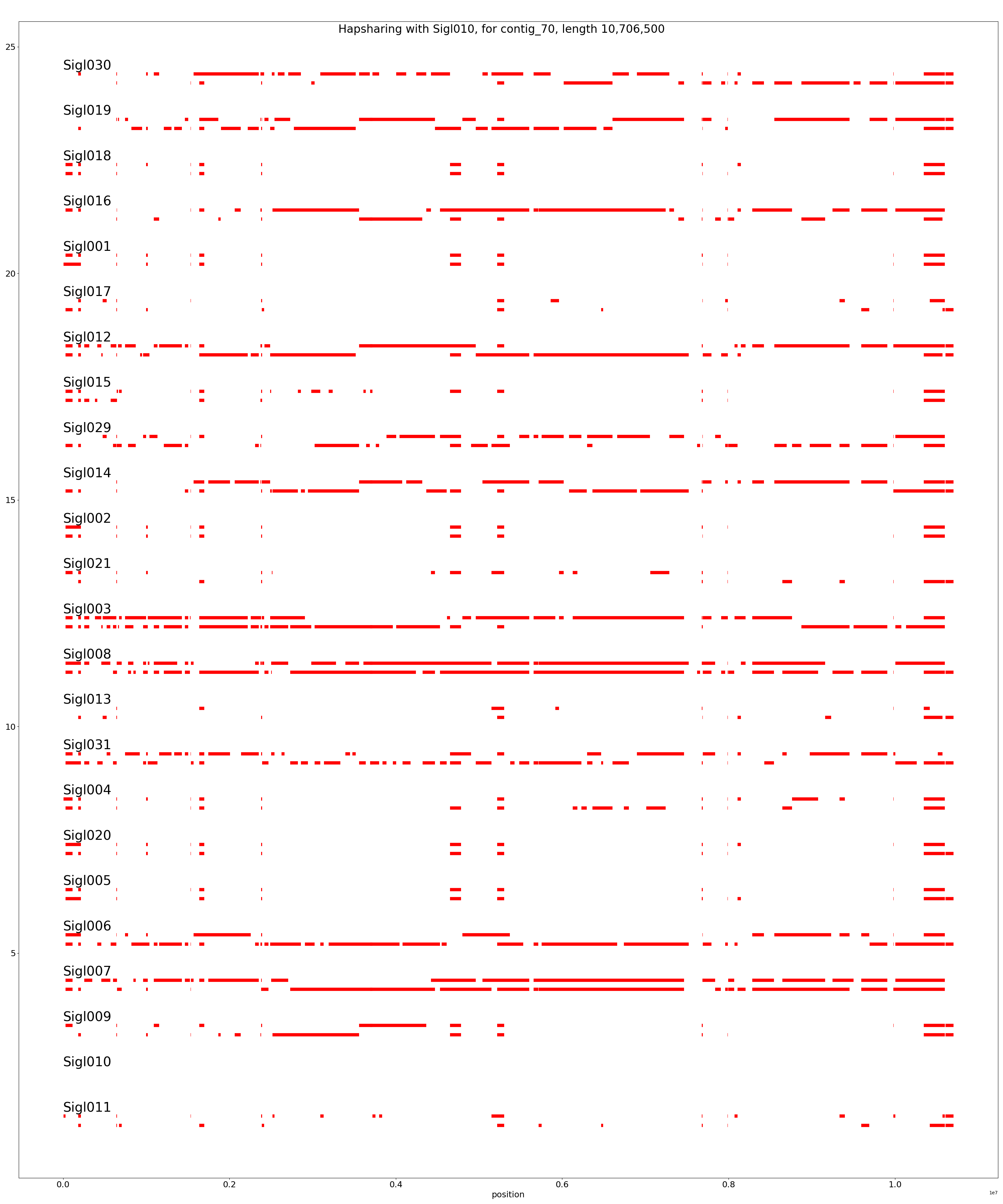

### Hapsharing24_Sigl010_contig_72_0.1.png

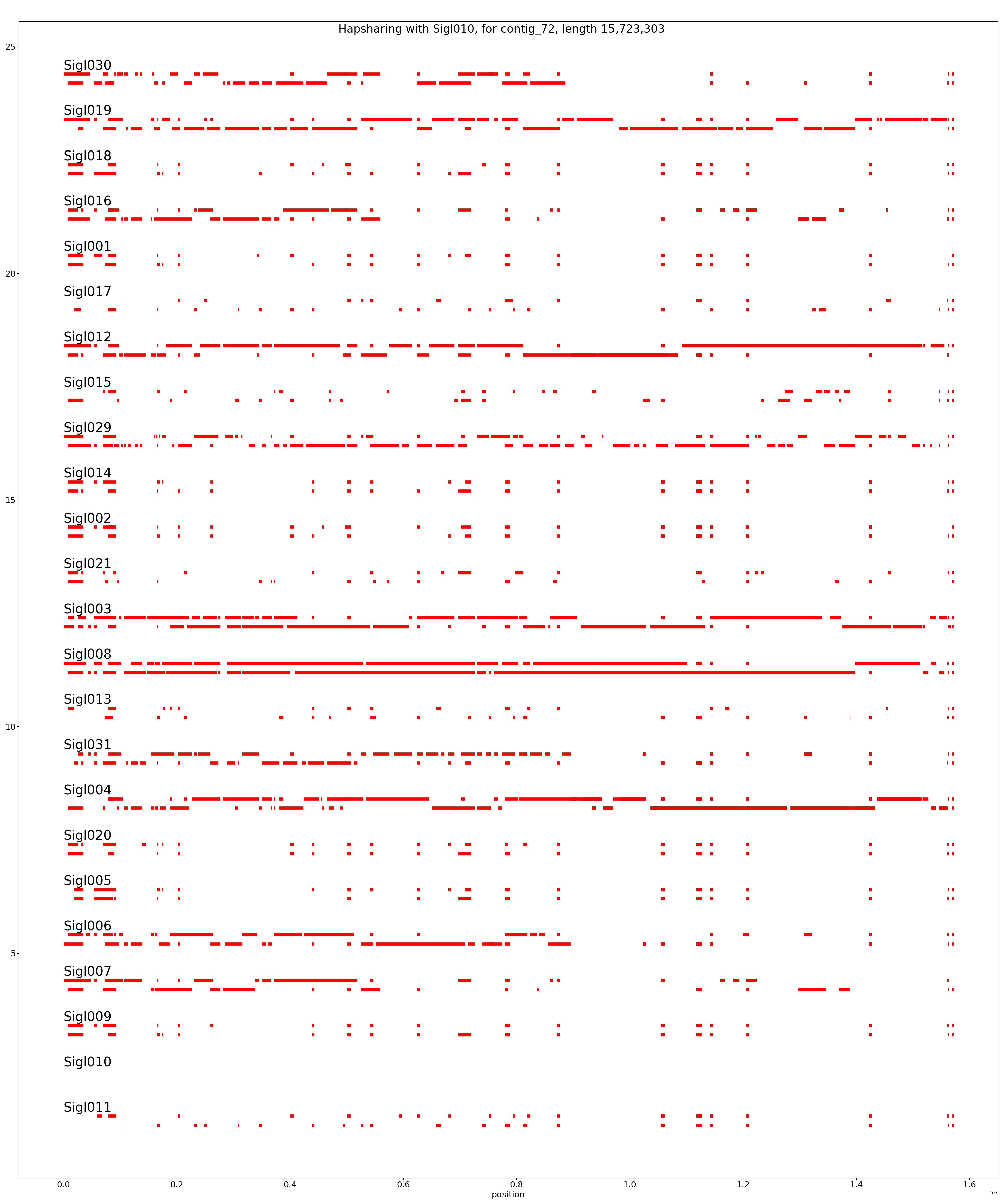

### Hapsharing24_Sigl010_contig_87_0.1.png

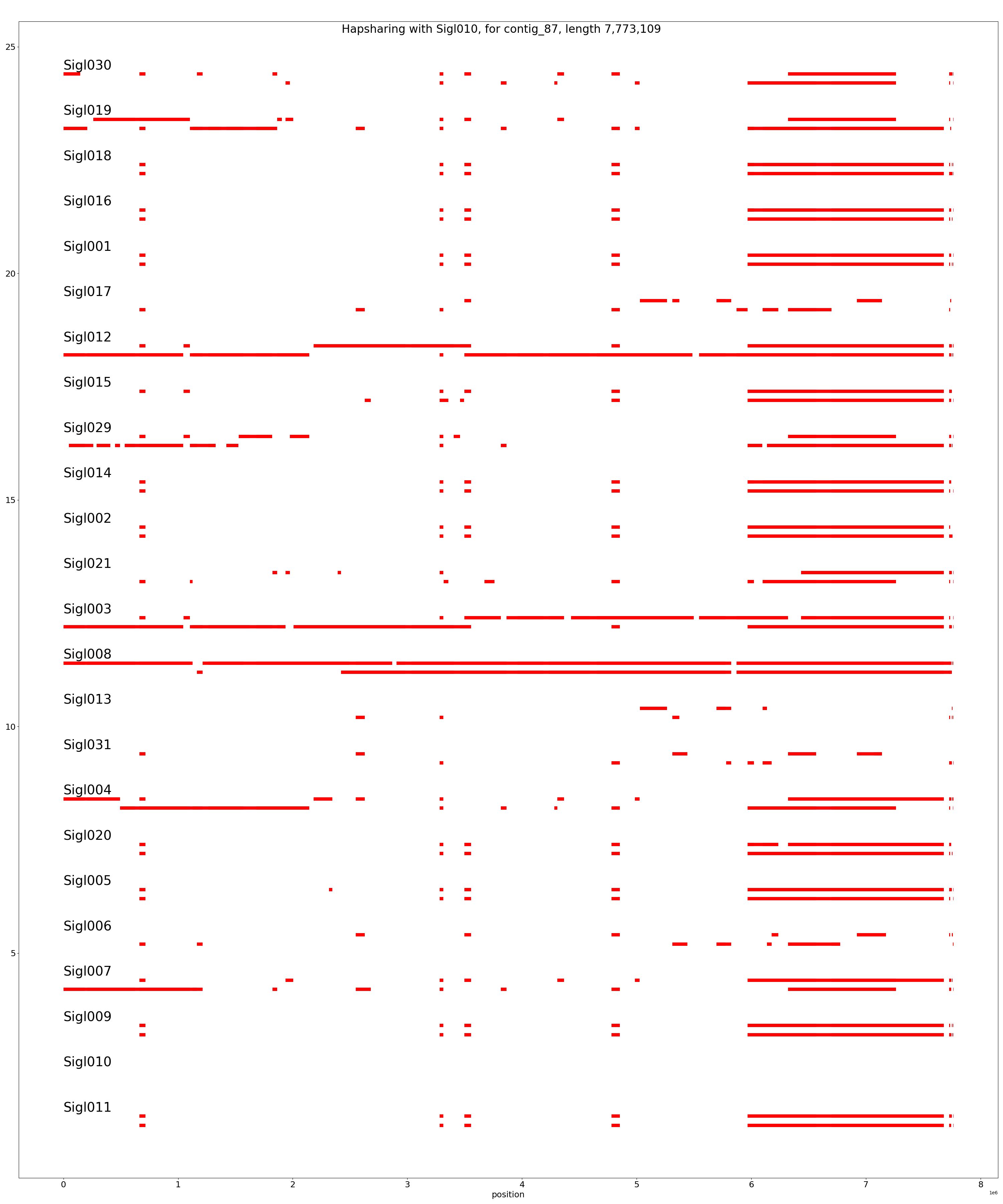

### Hapsharing24_Sigl010_contig_104_0.1.png

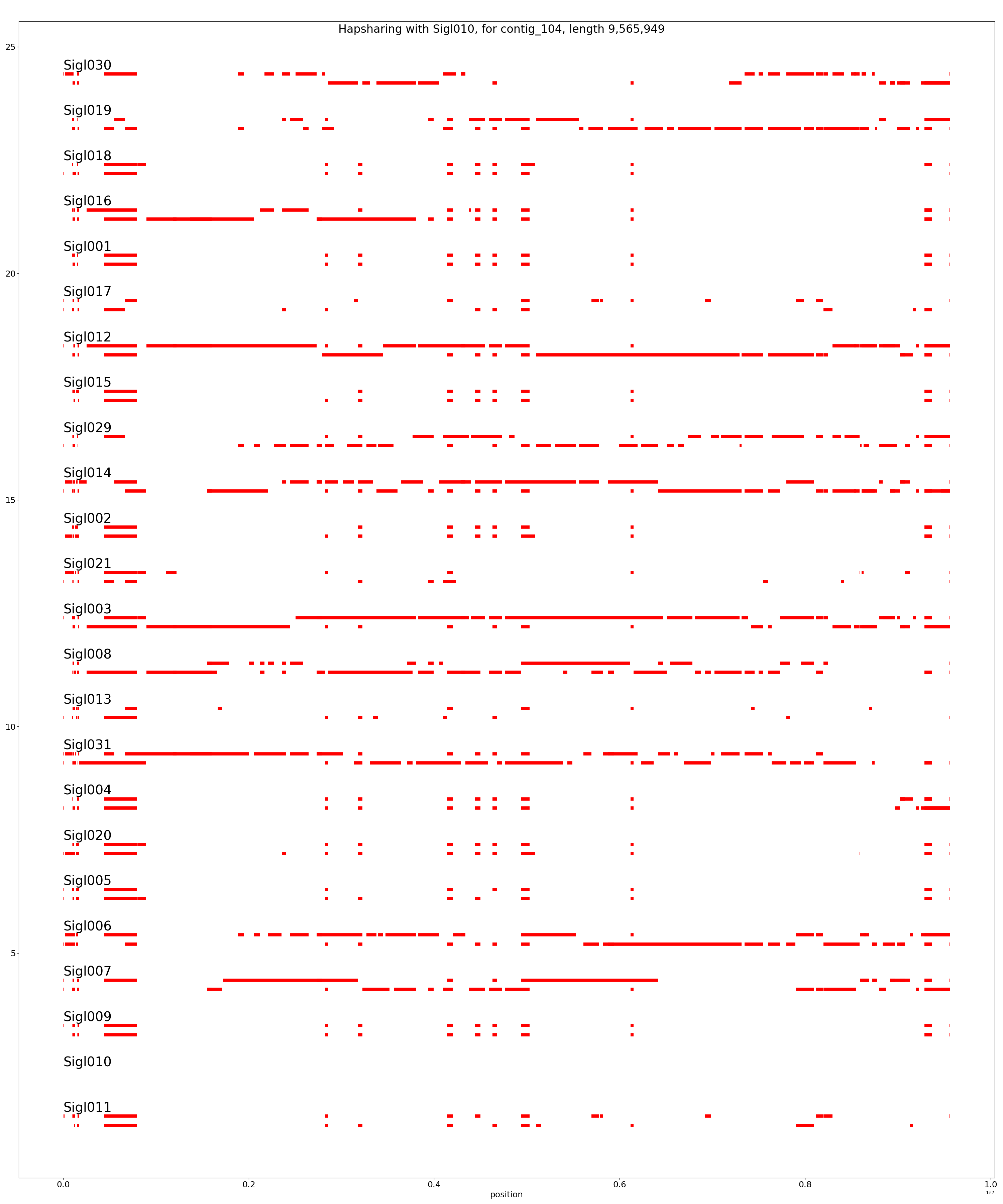

### Hapsharing24_Sigl010_contig_109_0.1.png

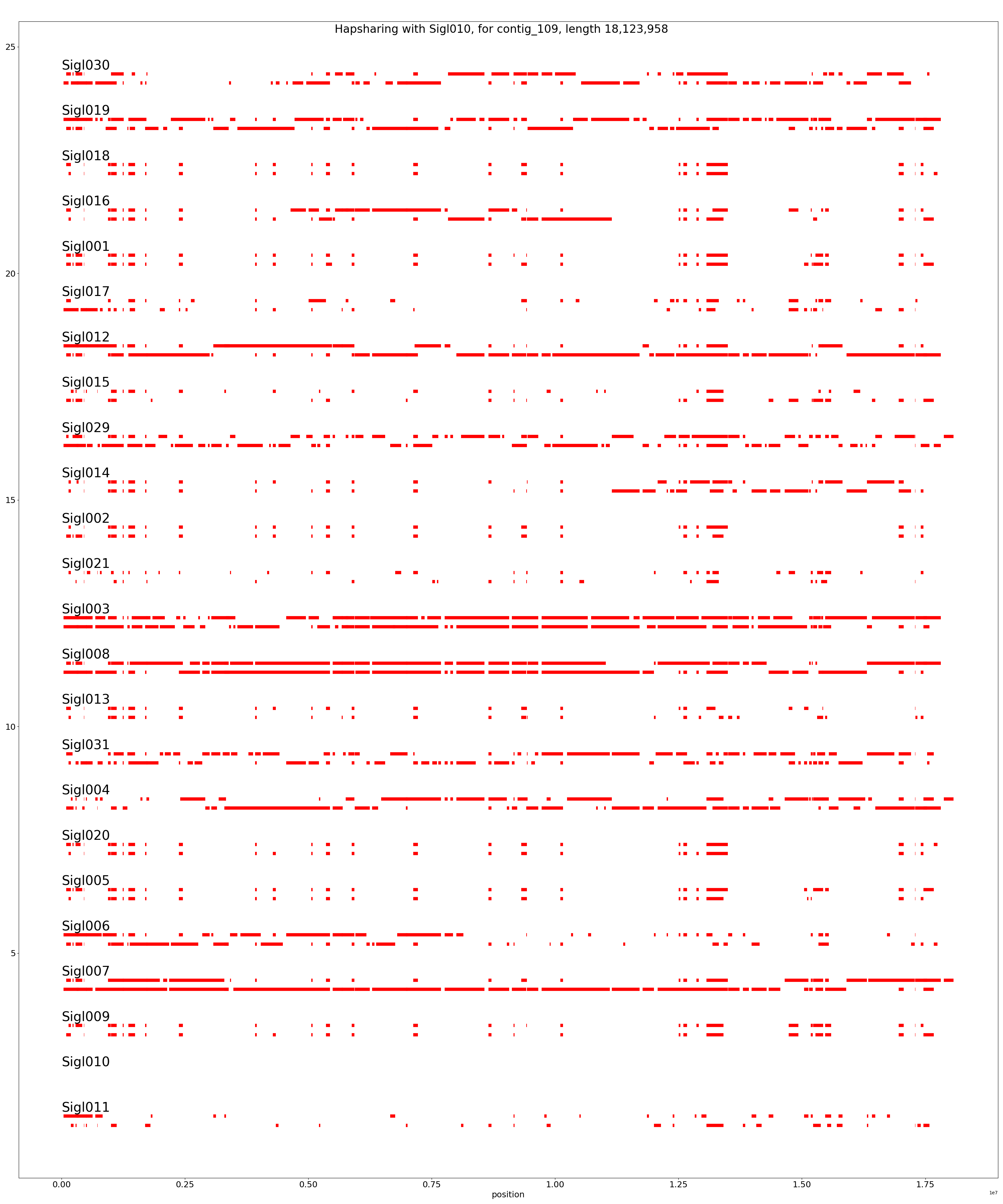

### Hapsharing24_Sigl010_contig_223_0.1.png

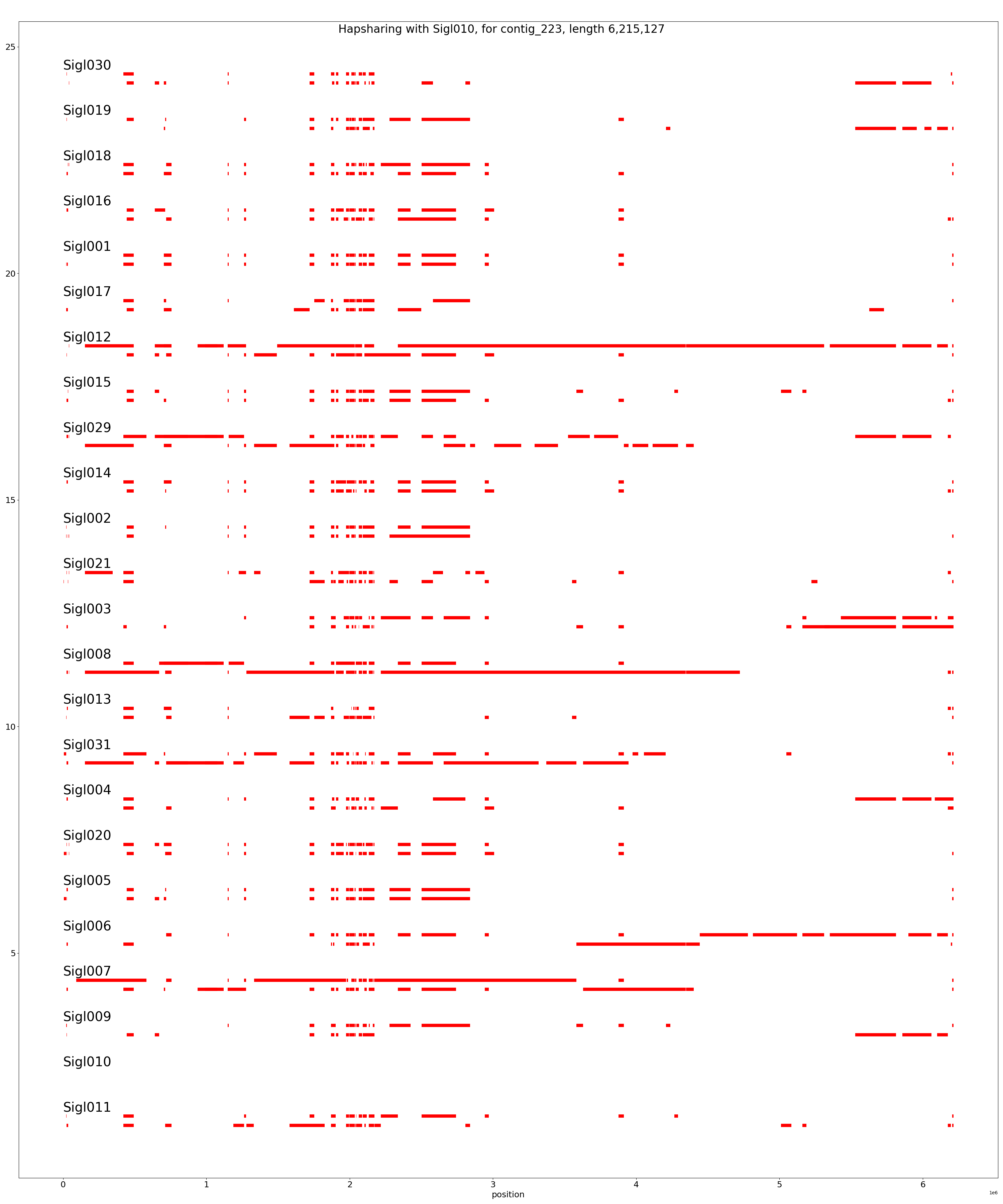

### Hapsharing24_Sigl010_contig_224_0.1.png

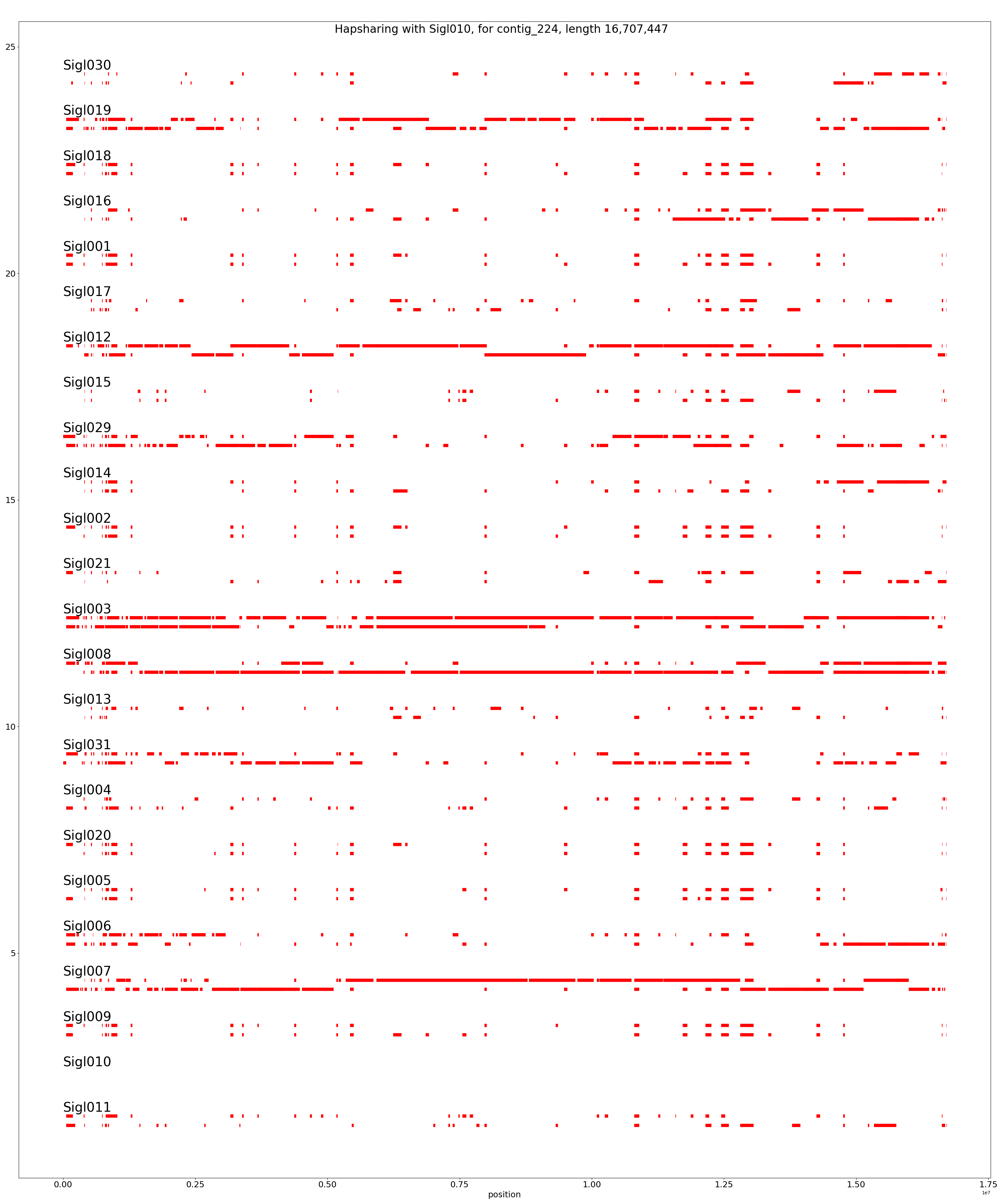

### Hapsharing24_Sigl010_contig_231_0.1.png

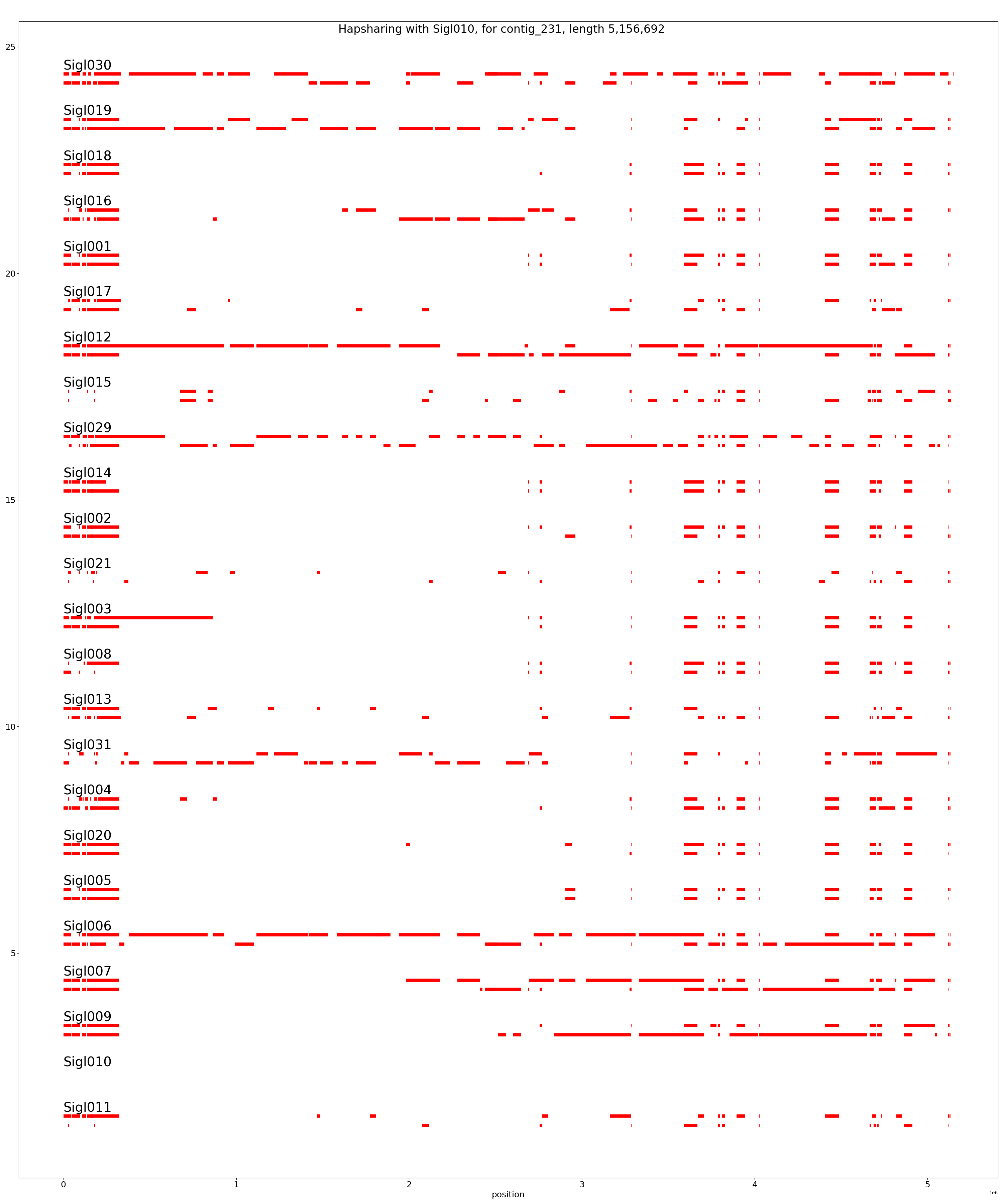

### Hapsharing24_Sigl010_contig_233_0.1.png

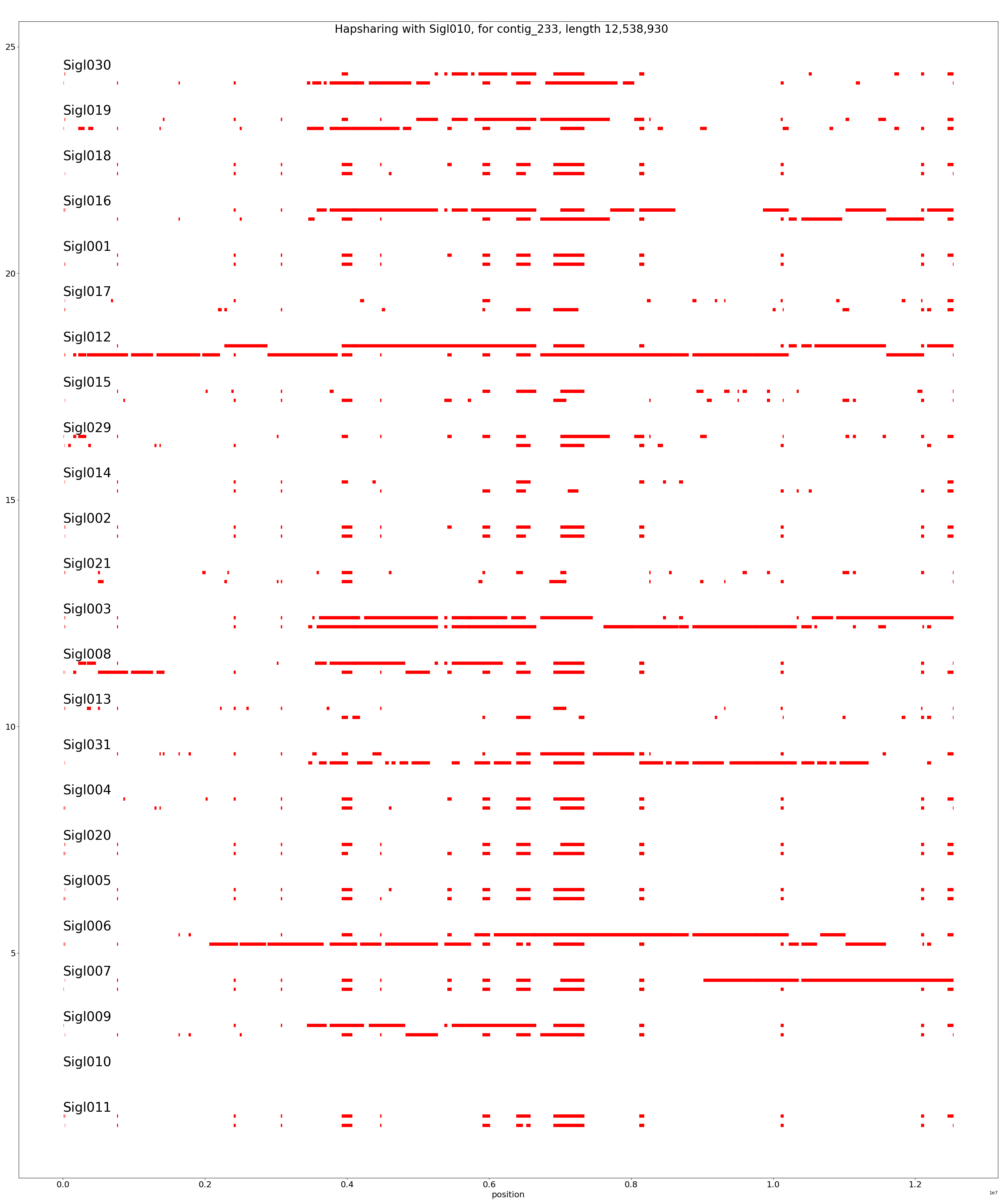

### Hapsharing24_Sigl010_contig_243_0.1.png

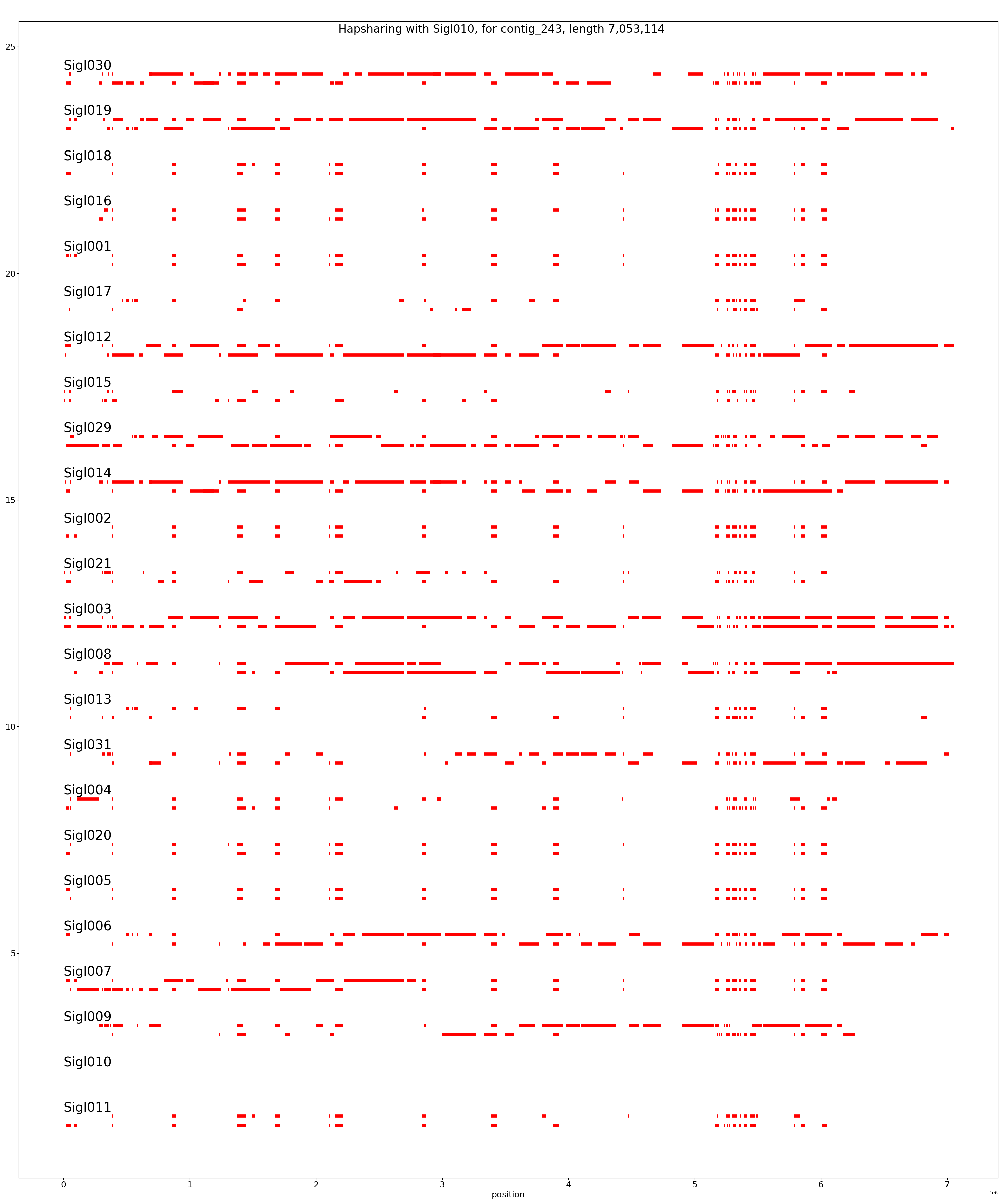

### Hapsharing24_Sigl010_contig_281_0.1.png

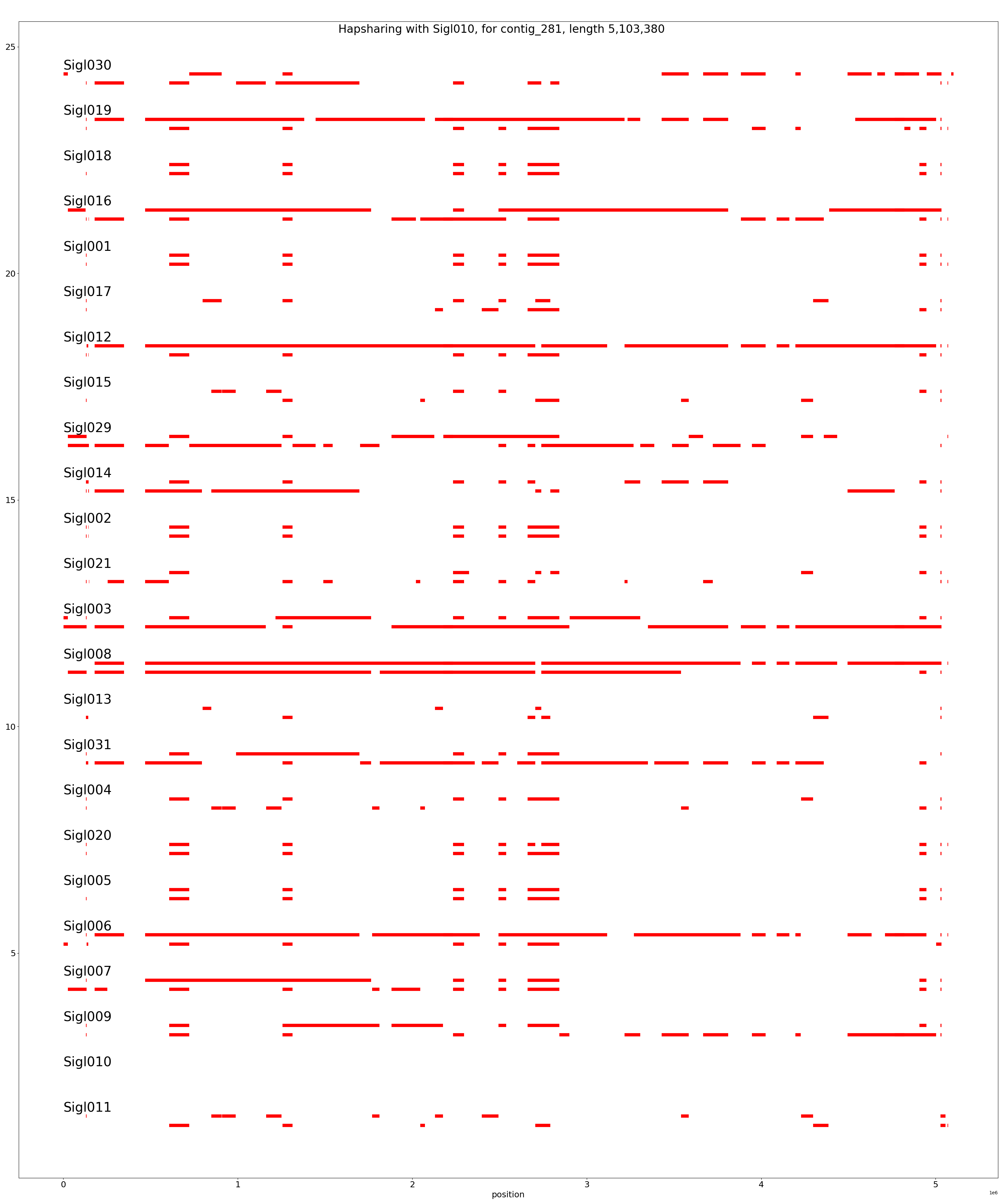

### Hapsharing24_Sigl010_contig_311_0.1.png

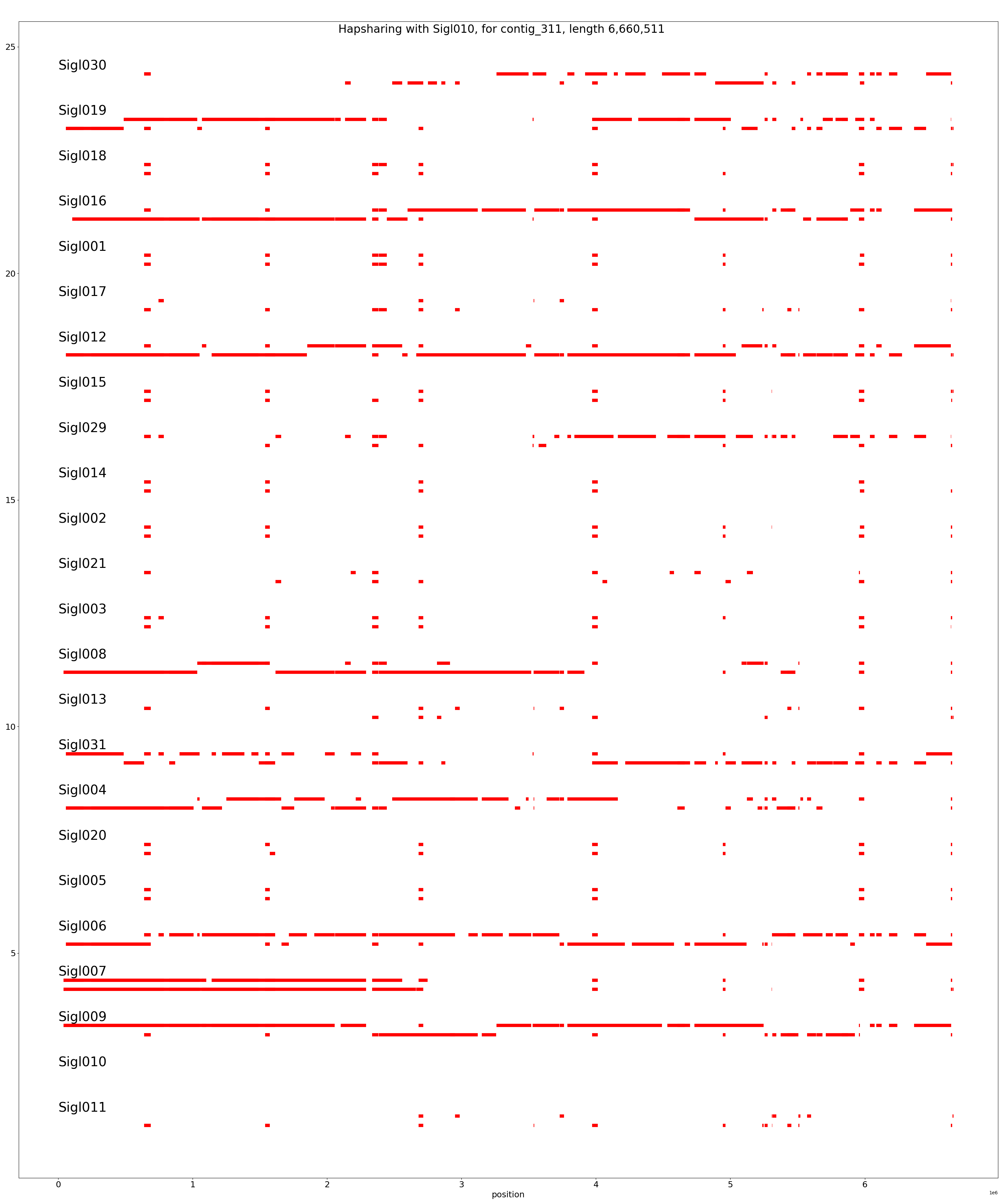

### Hapsharing24_Sigl010_contig_323_0.1.png

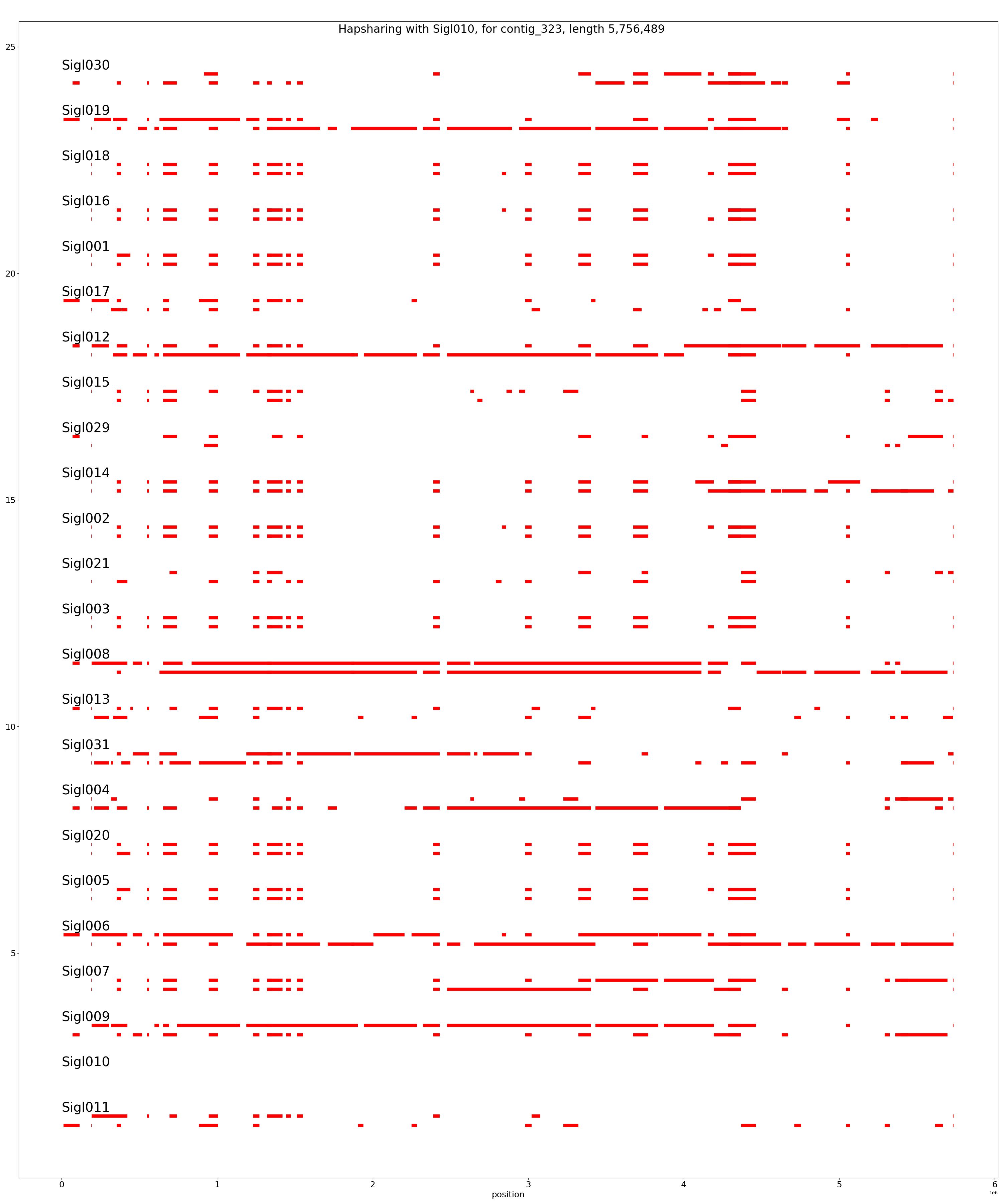

### Hapsharing24_Sigl010_contig_324_0.1.png

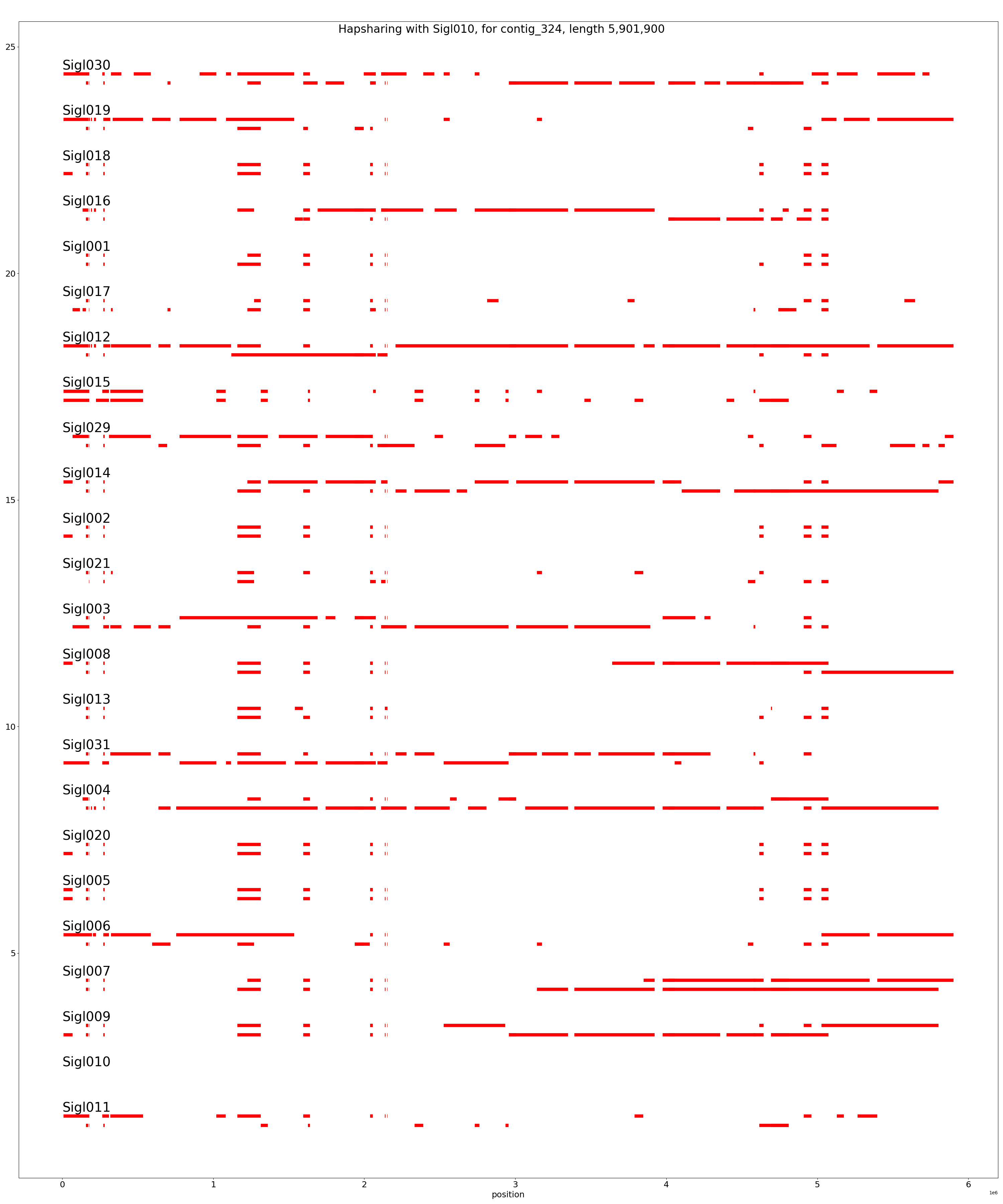

### Hapsharing24_Sigl010_contig_329_0.1.png

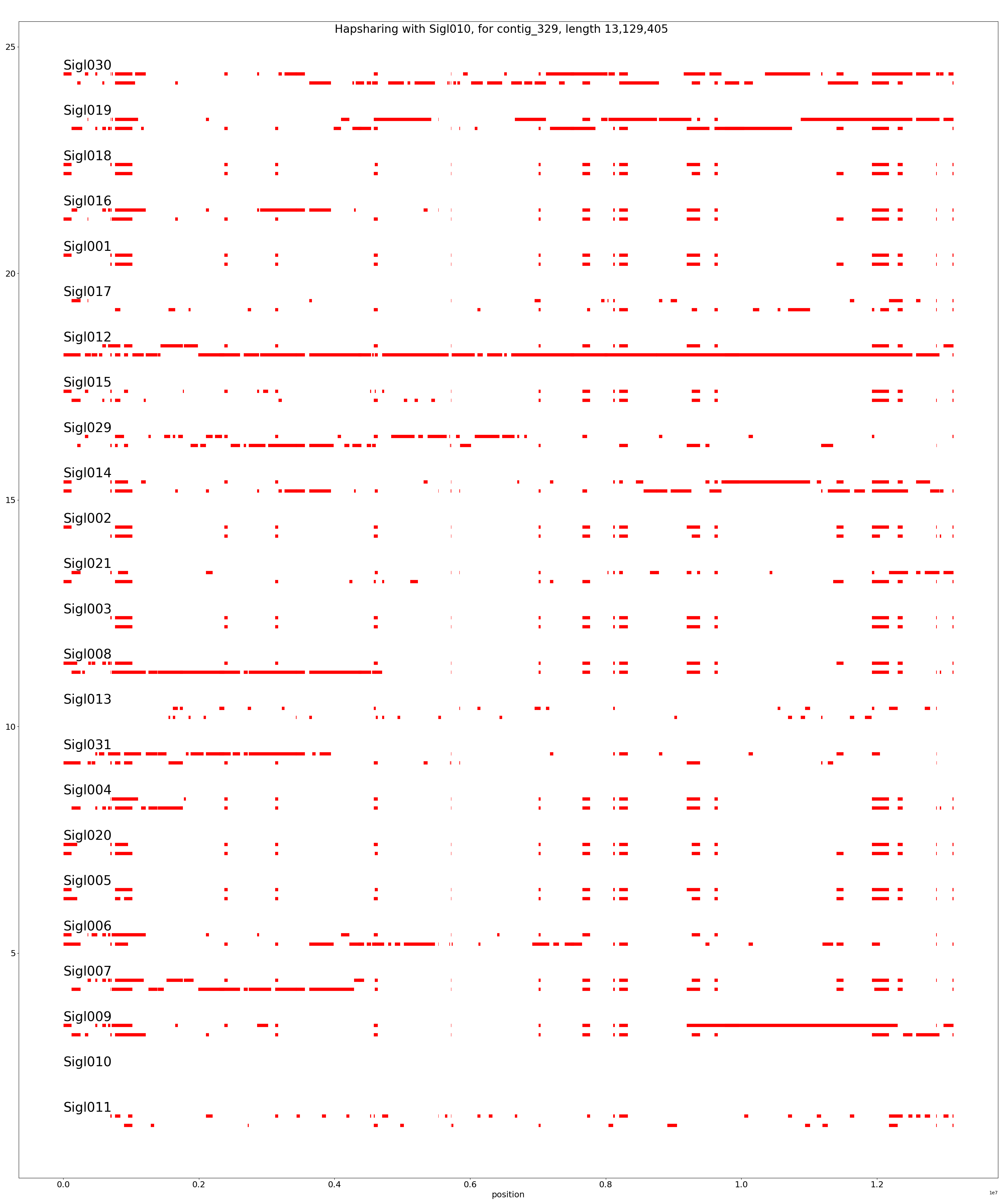

### Hapsharing24_Sigl010_contig_337_0.1.png

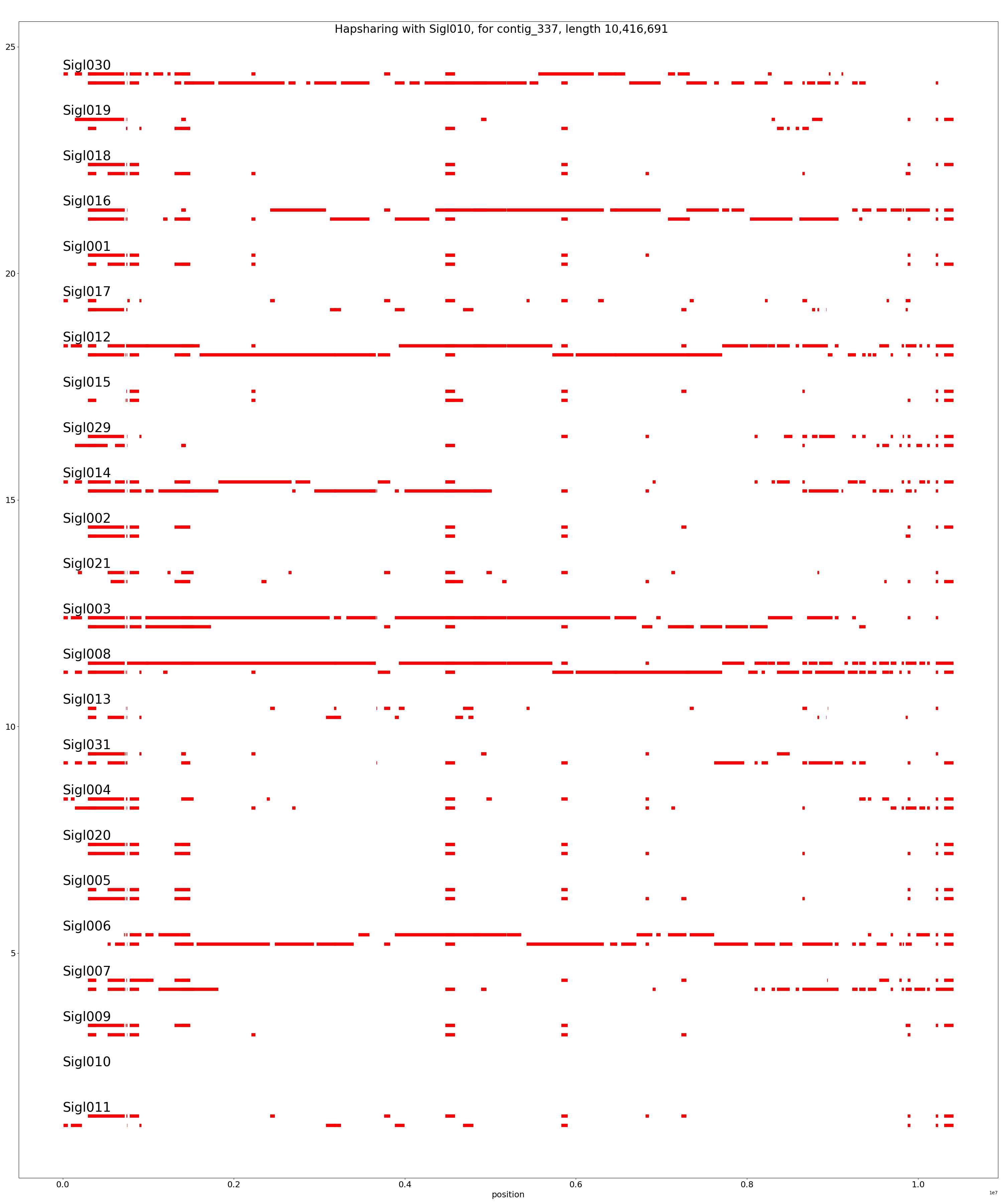

### Hapsharing24_Sigl010_contig_347_0.1.png

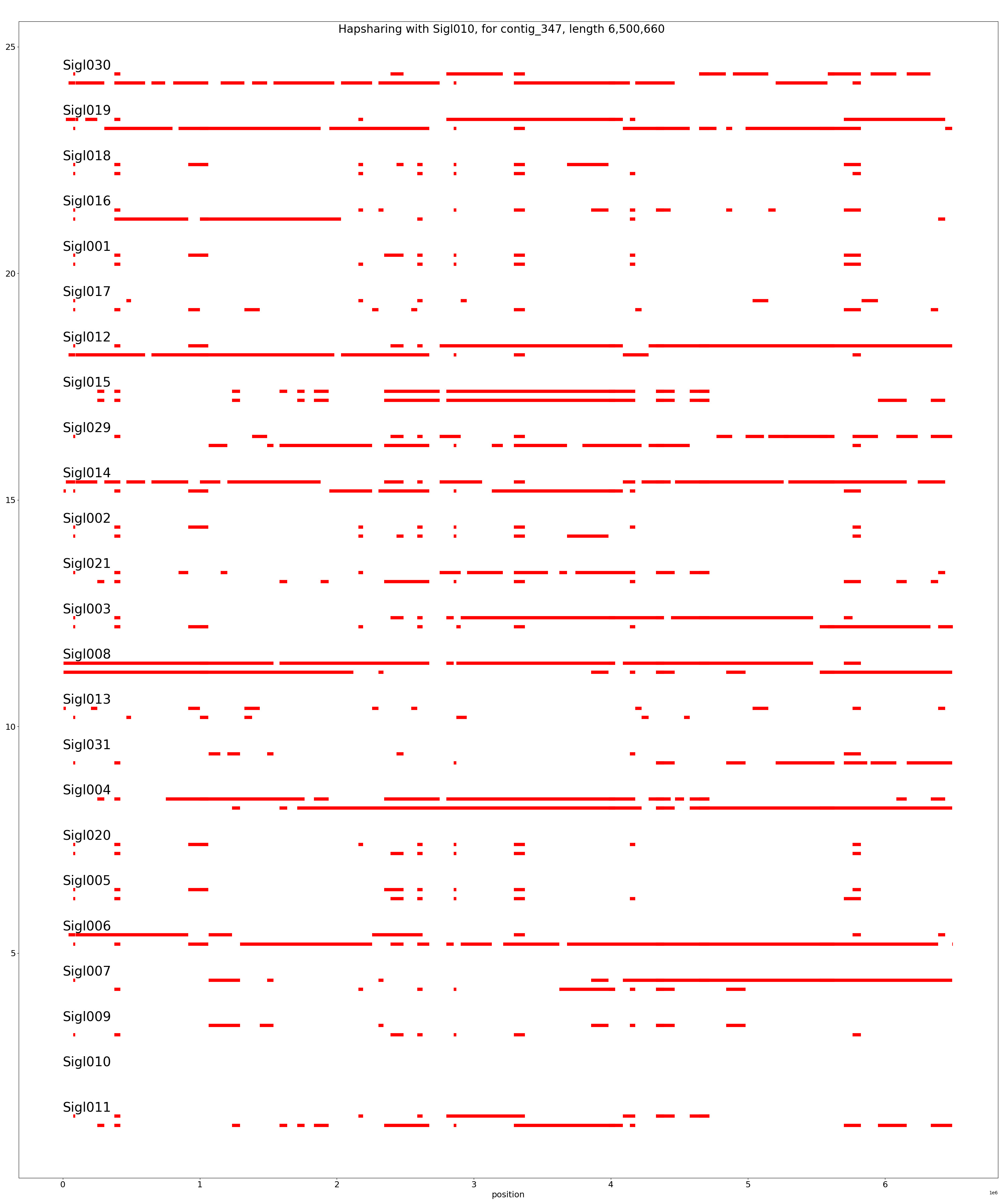

### Hapsharing24_Sigl010_contig_386_0.1.png

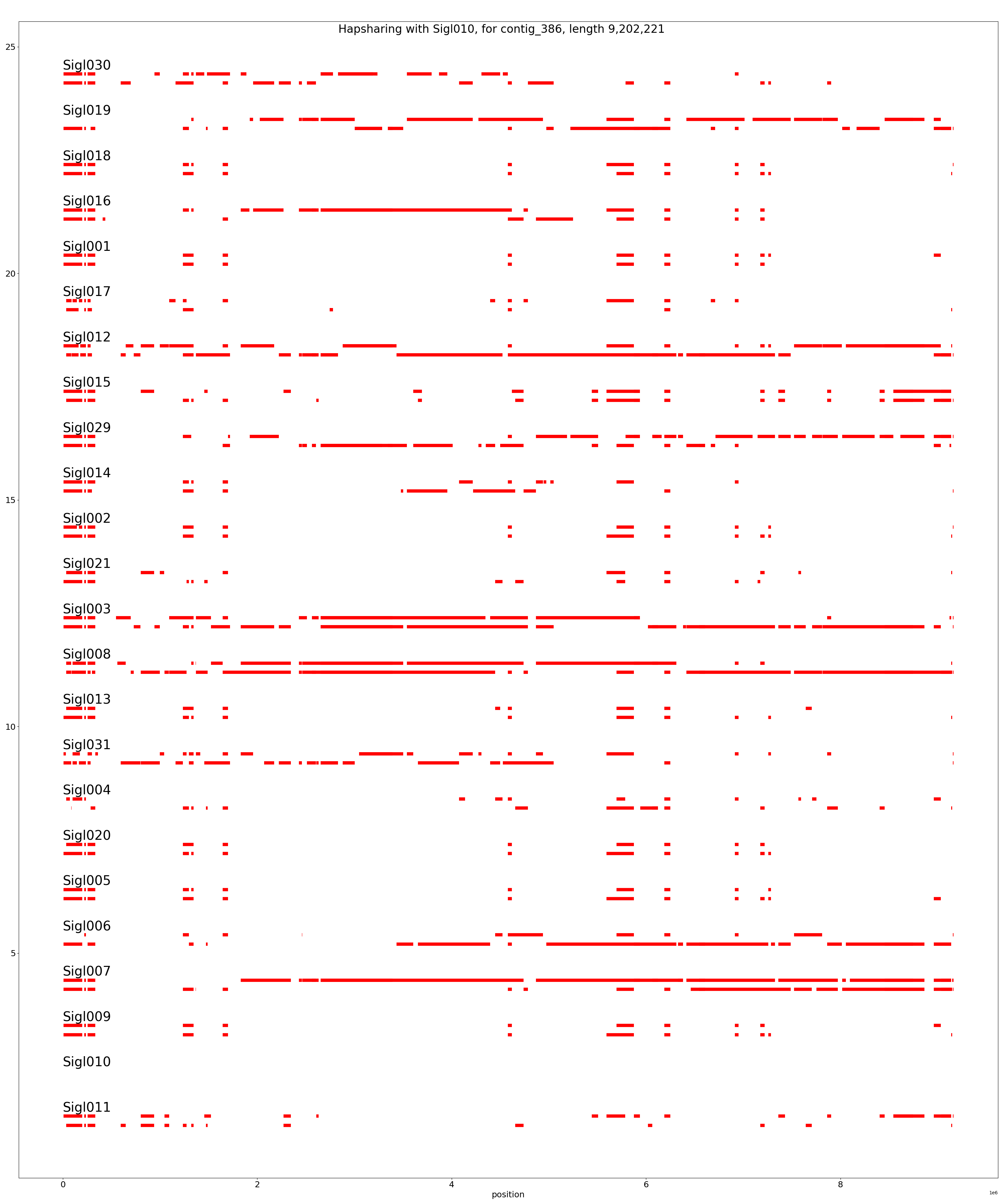

### Hapsharing24_Sigl010_contig_389_0.1.png

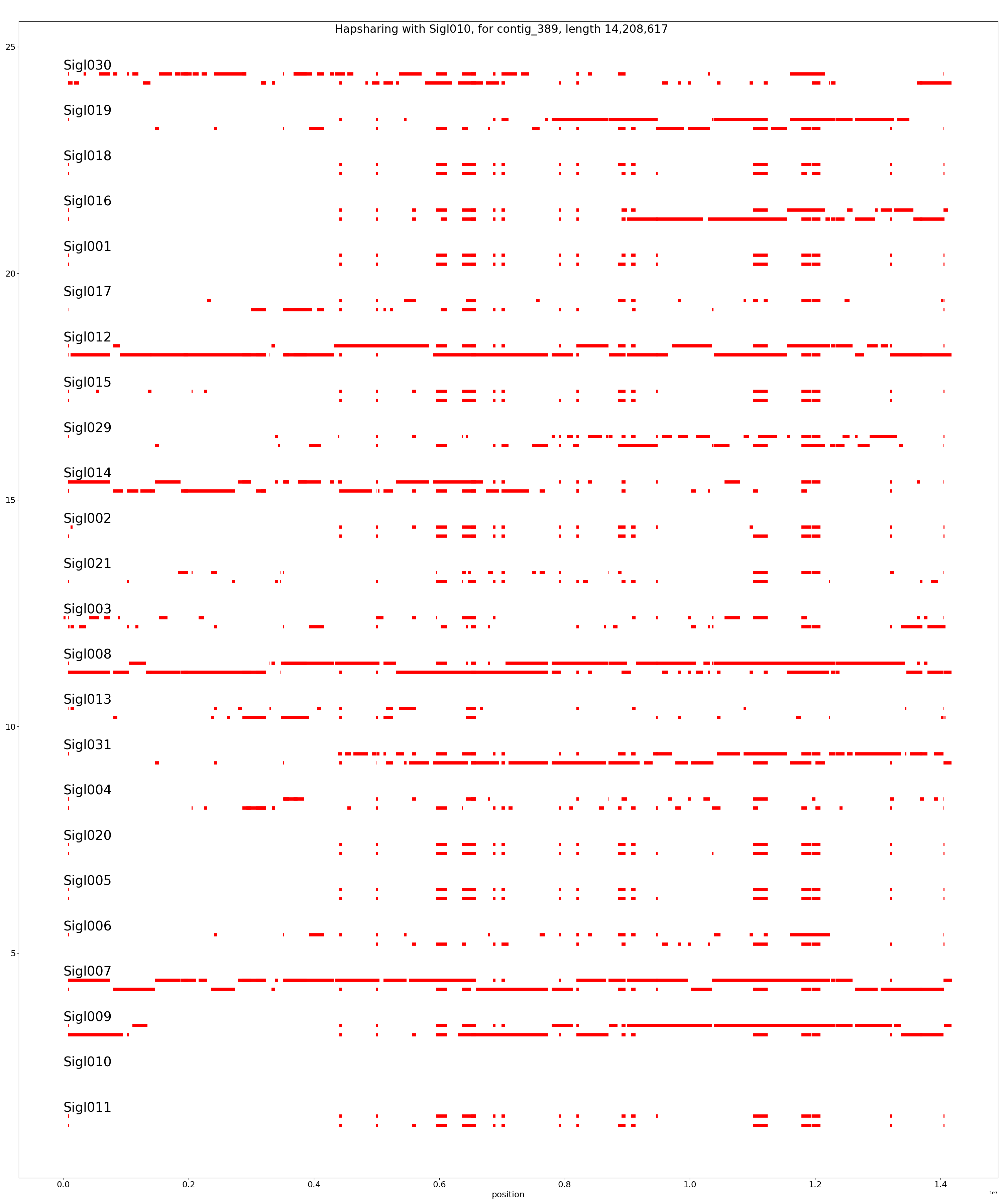

### Hapsharing24_Sigl010_contig_419_0.1.png

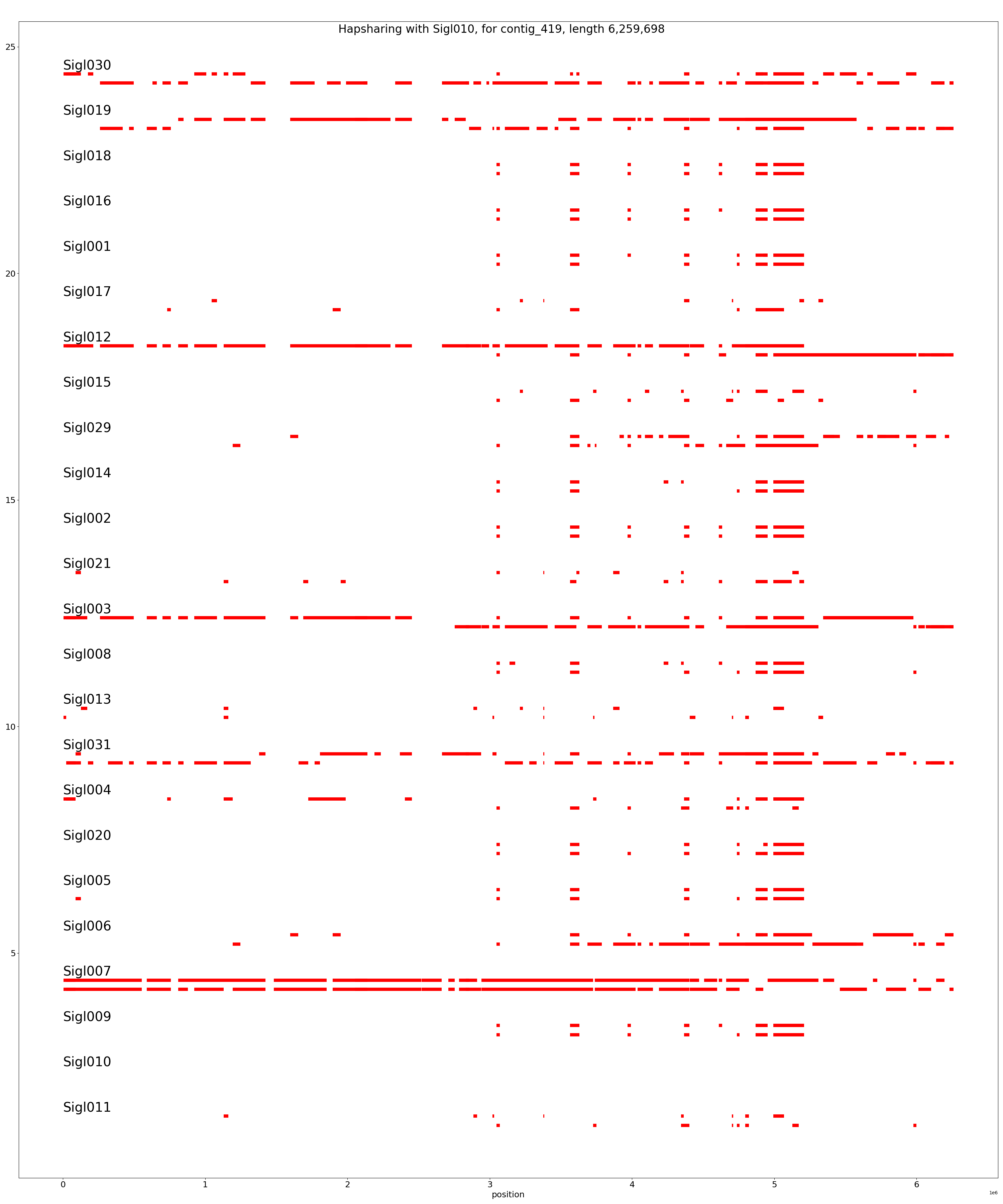

### Hapsharing24_Sigl010_contig_436_0.1.png

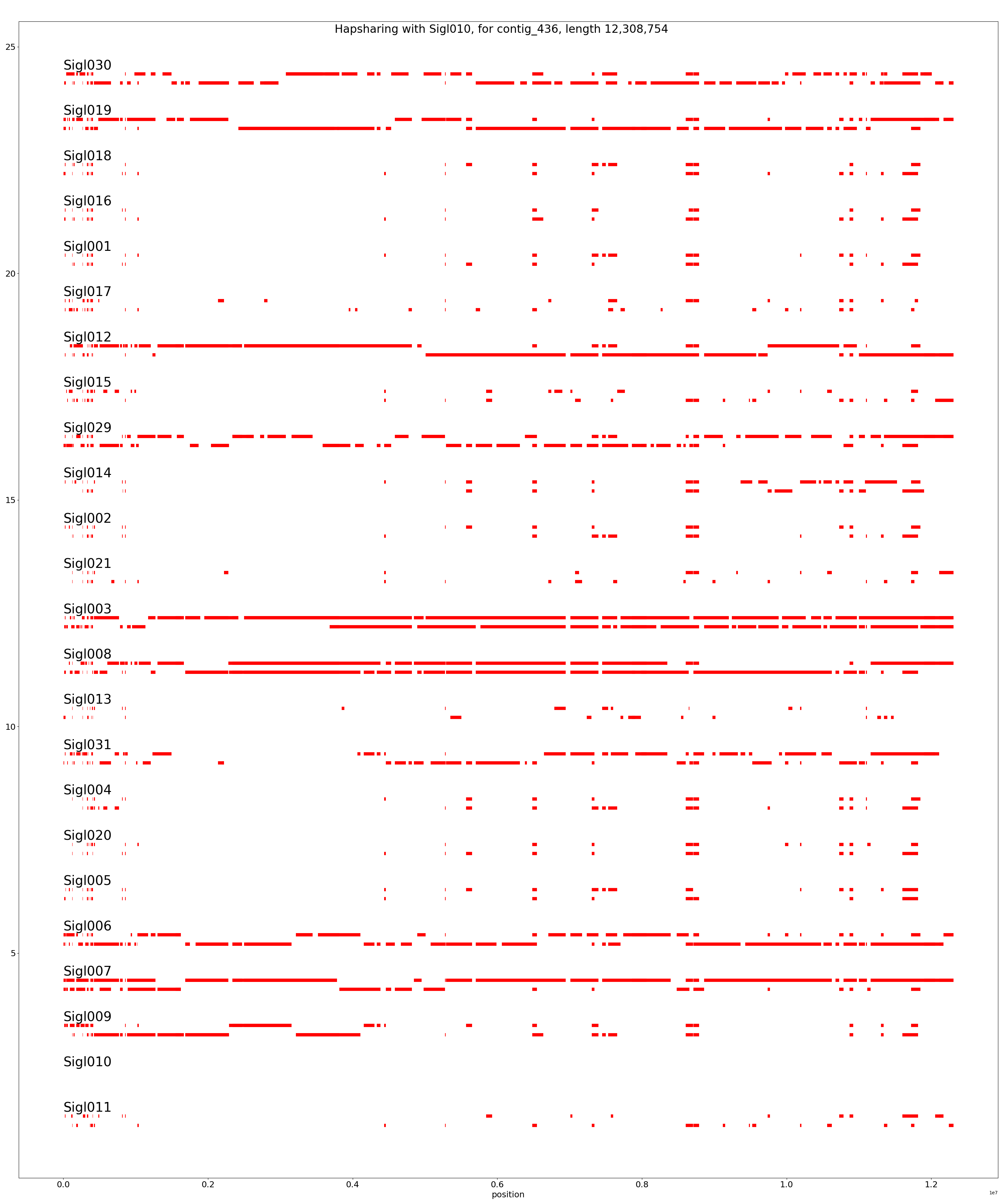

### Hapsharing24_Sigl010_contig_453_0.1.png

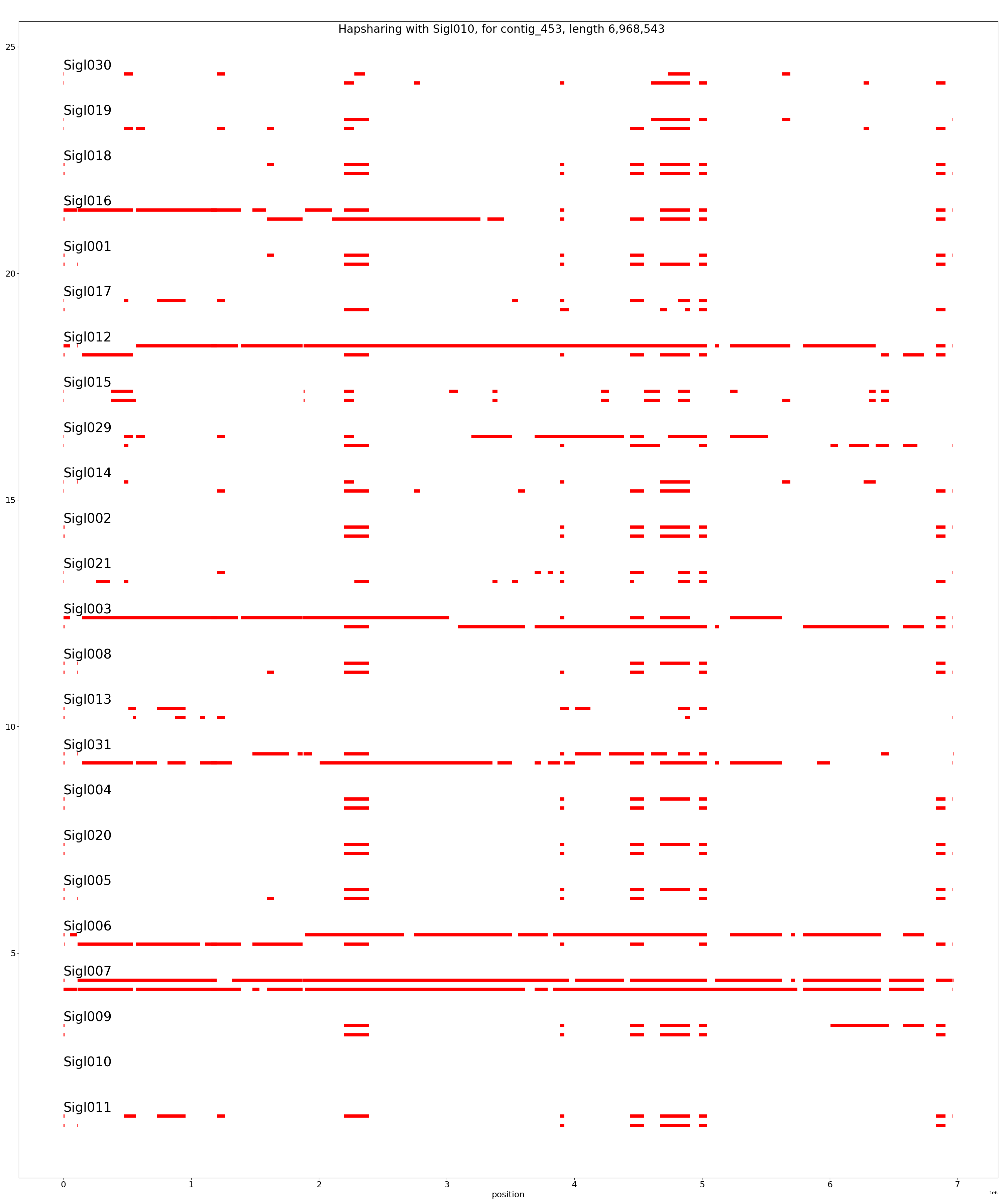

### Hapsharing24_Sigl010_contig_481_0.1.png

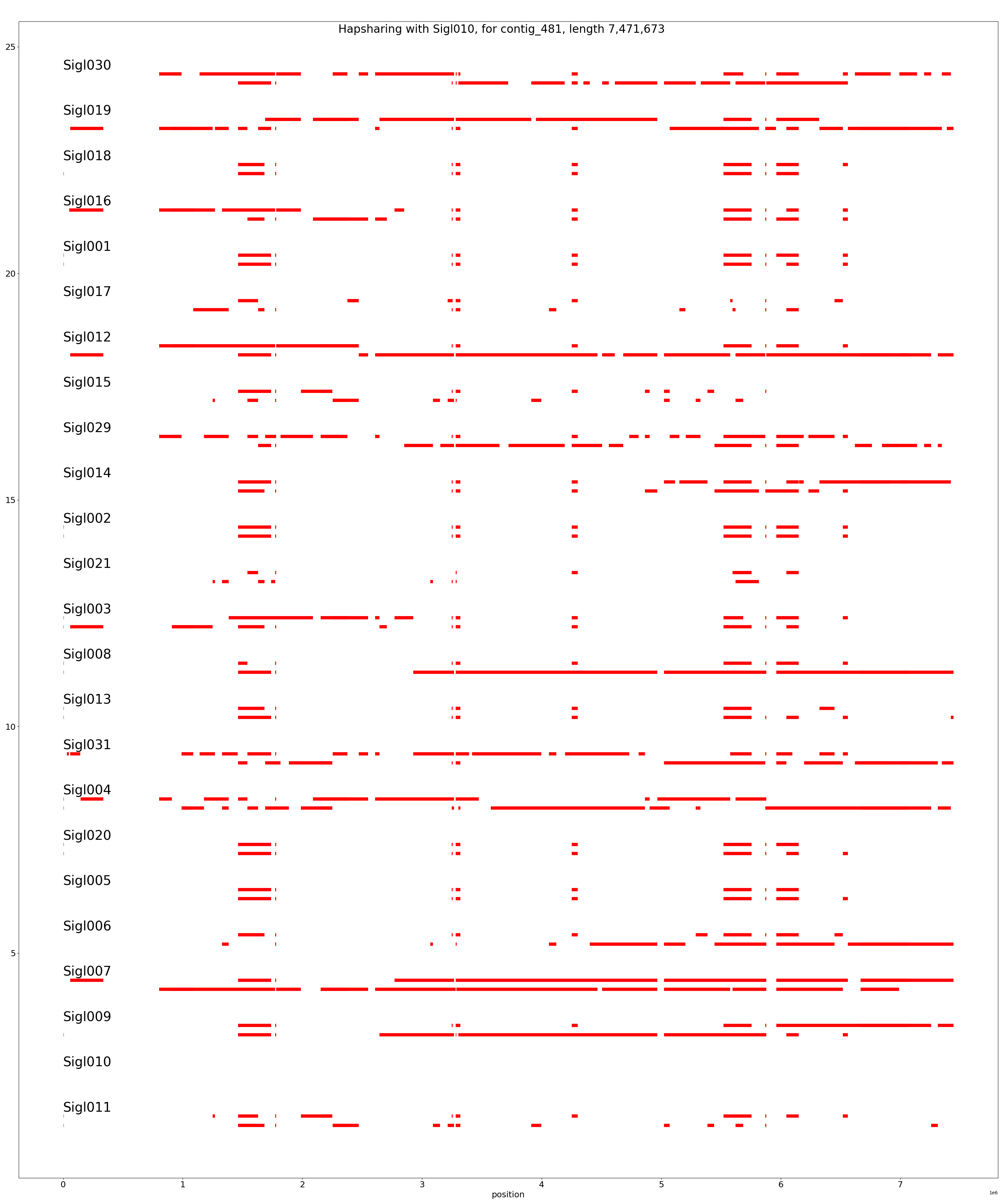

### Hapsharing24_Sigl010_contig_527_0.1.png

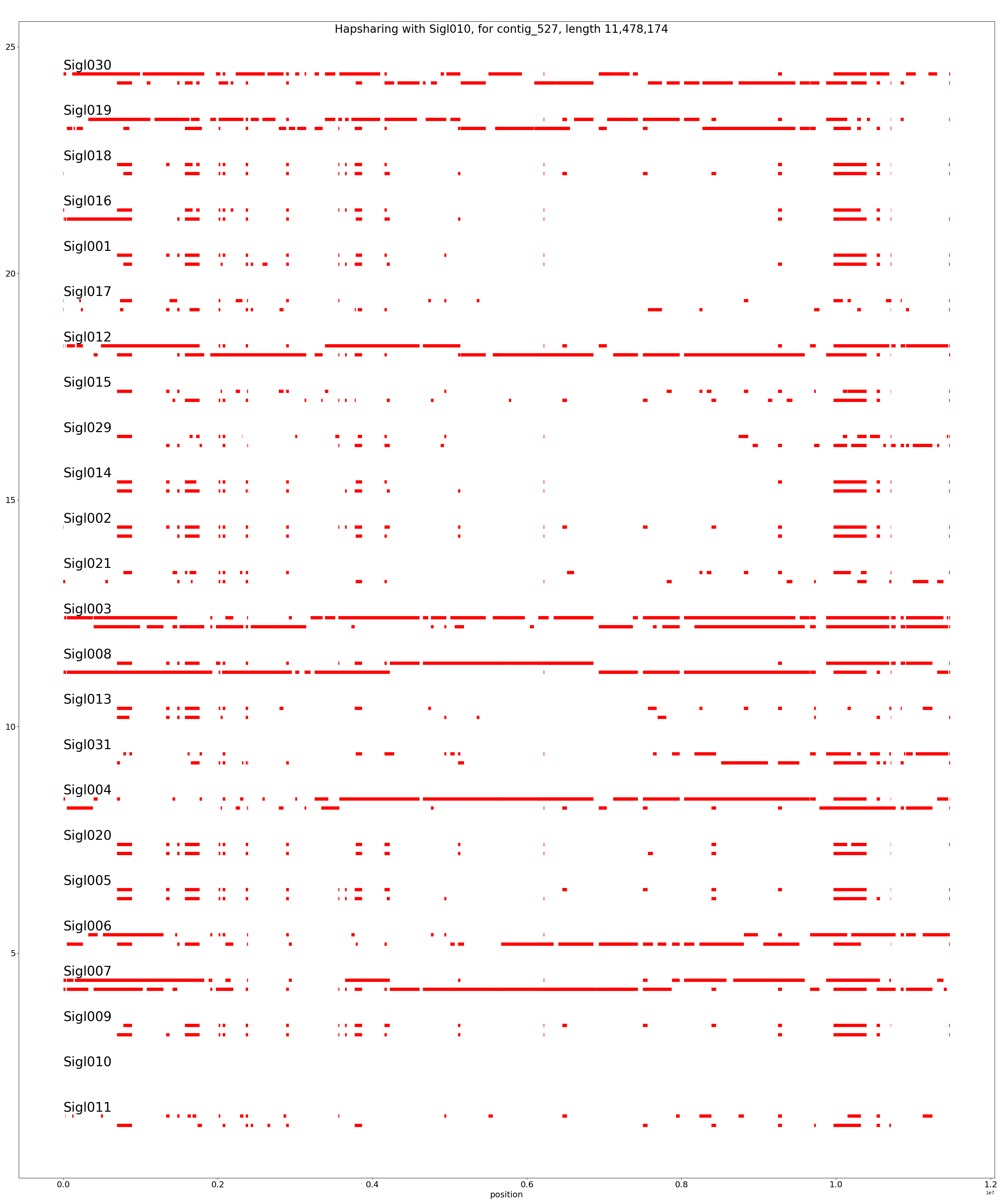

### Hapsharing24_Sigl010_contig_528_0.1.png

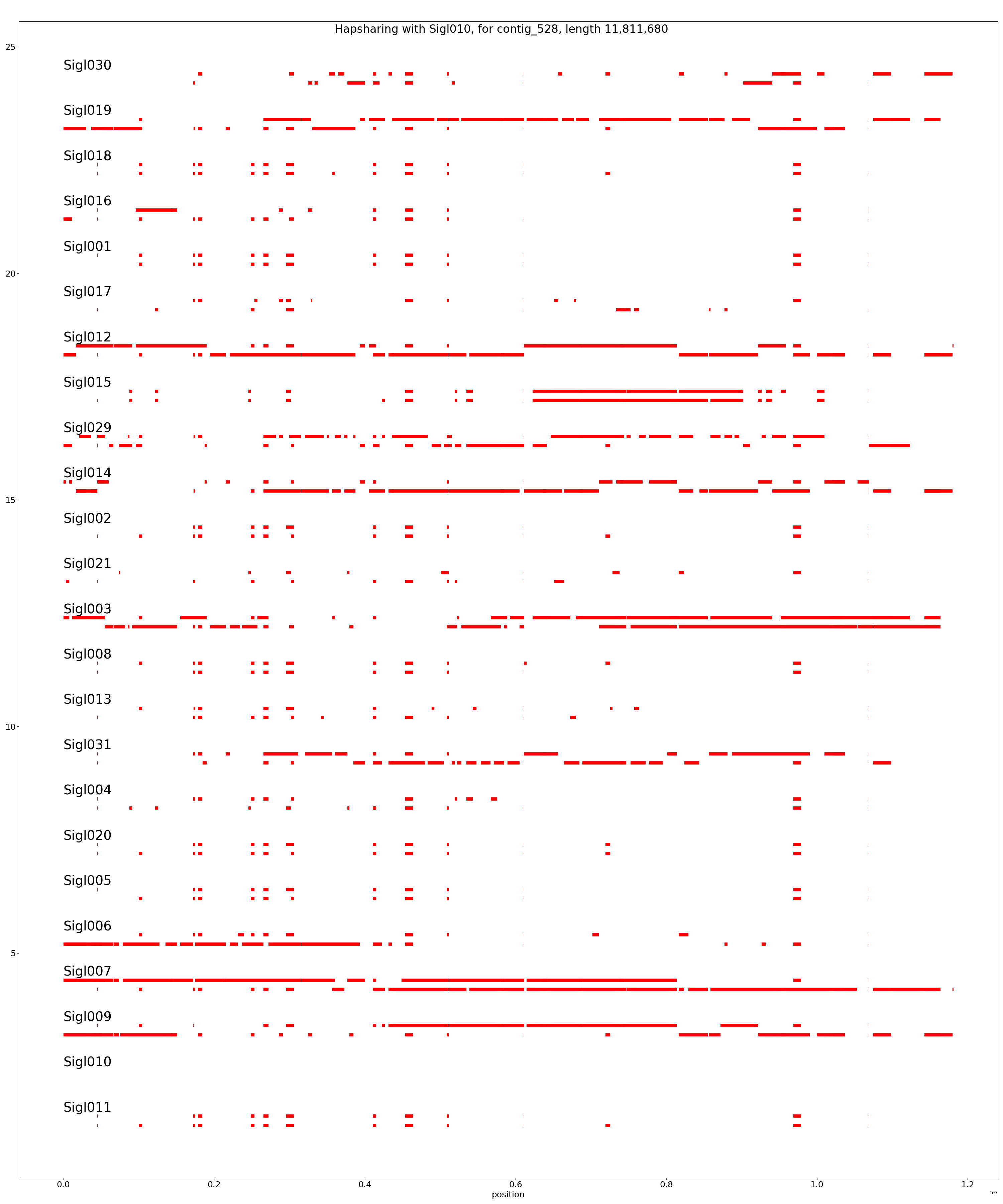

### Hapsharing24_Sigl010_contig_551_0.1.png

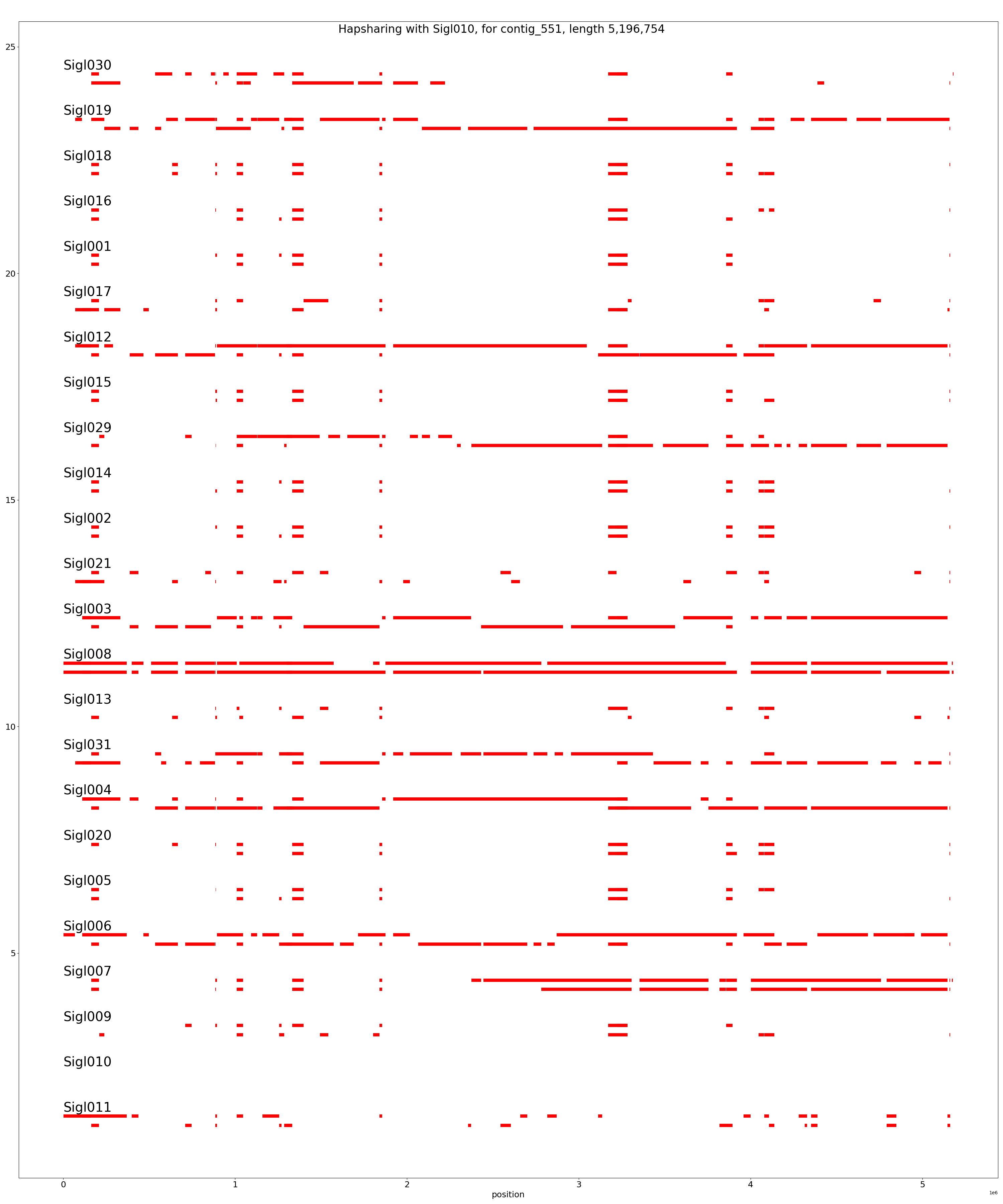

### Hapsharing24_Sigl010_contig_554_0.1.png

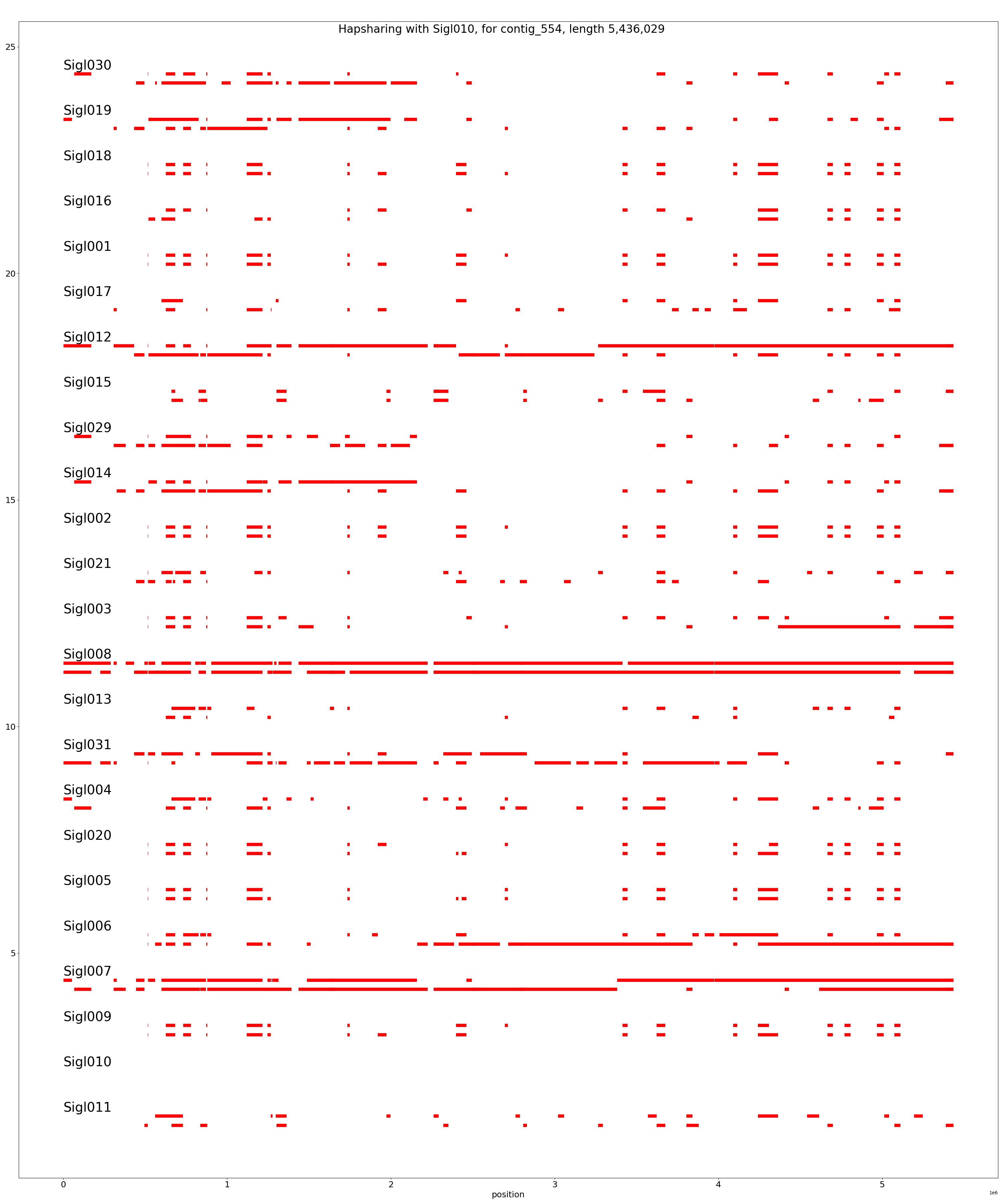

### Hapsharing24_Sigl010_contig_564_0.1.png

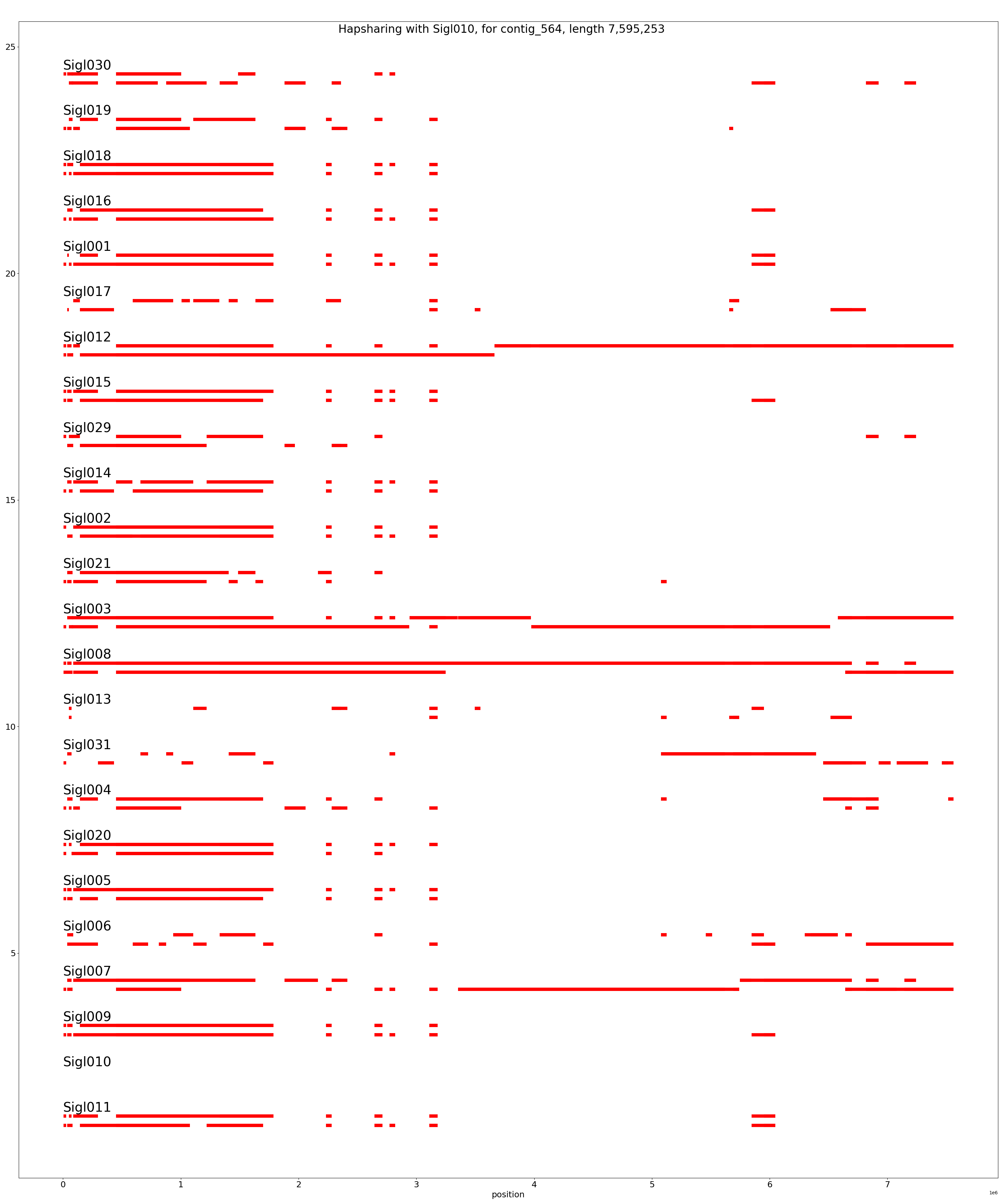

### Hapsharing24_Sigl010_contig_565_0.1.png

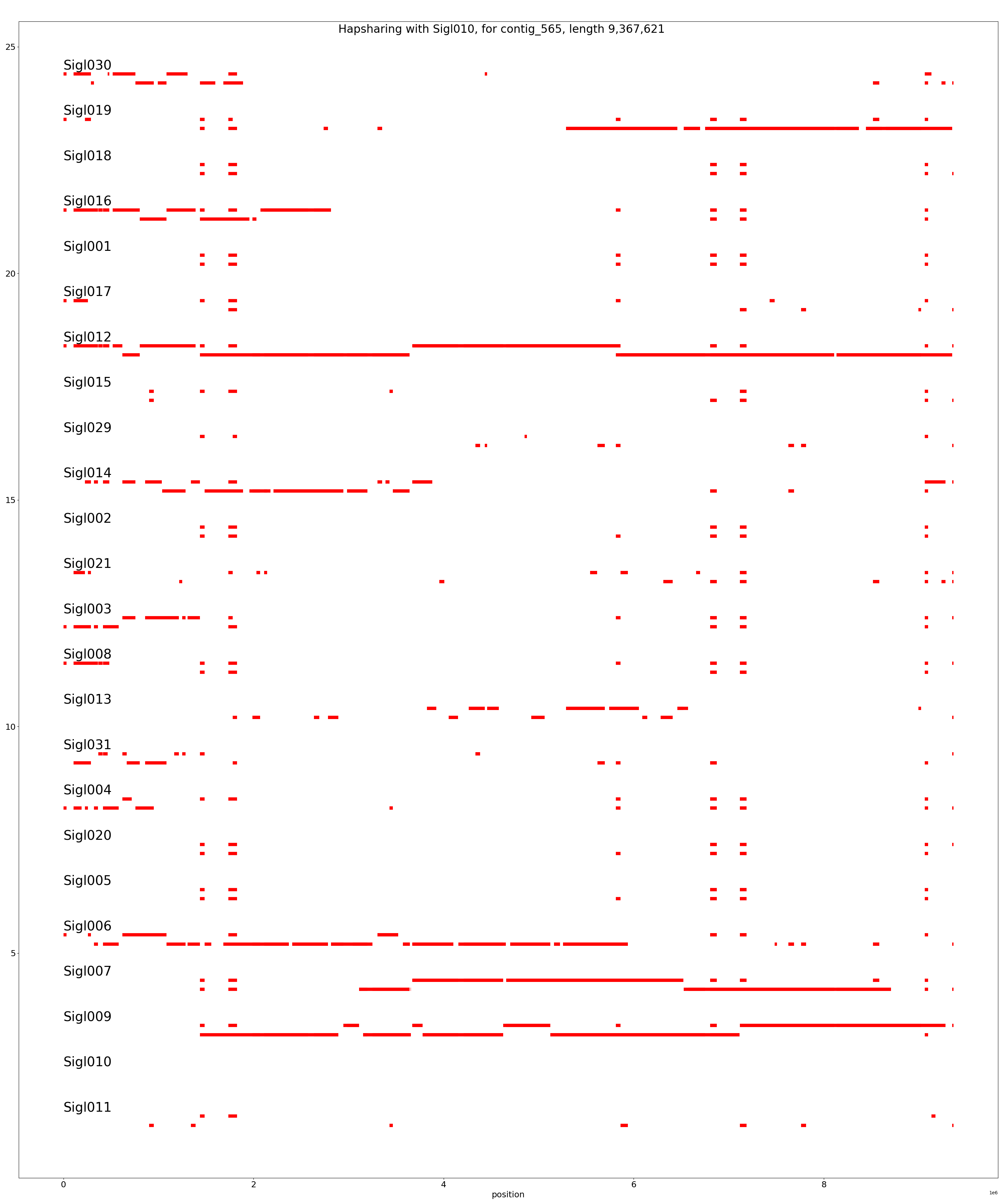

### Hapsharing24_Sigl010_contig_582_0.1.png

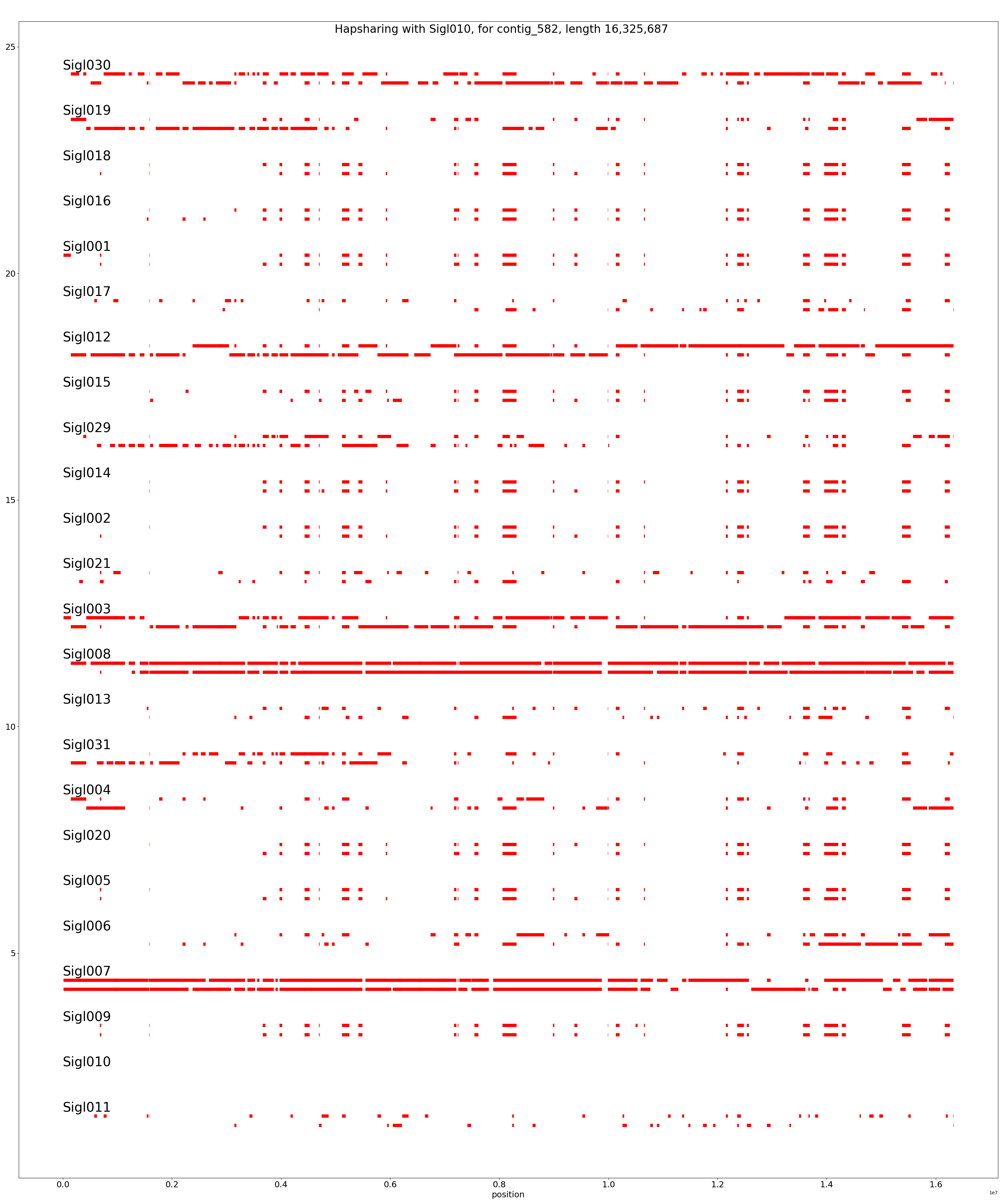

### Hapsharing24_Sigl010_contig_583_0.1.png

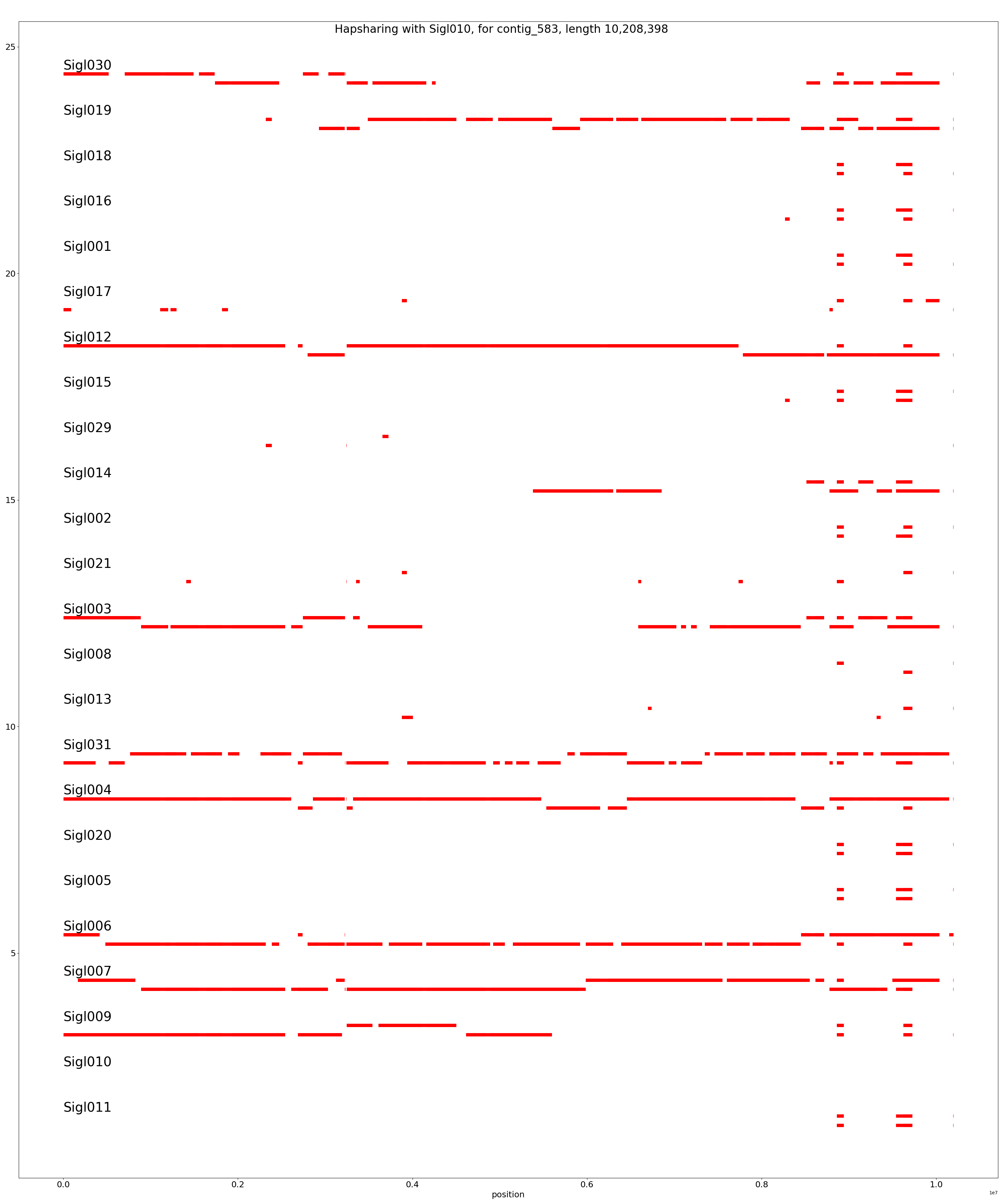

### Hapsharing24_Sigl010_contig_585_0.1.png

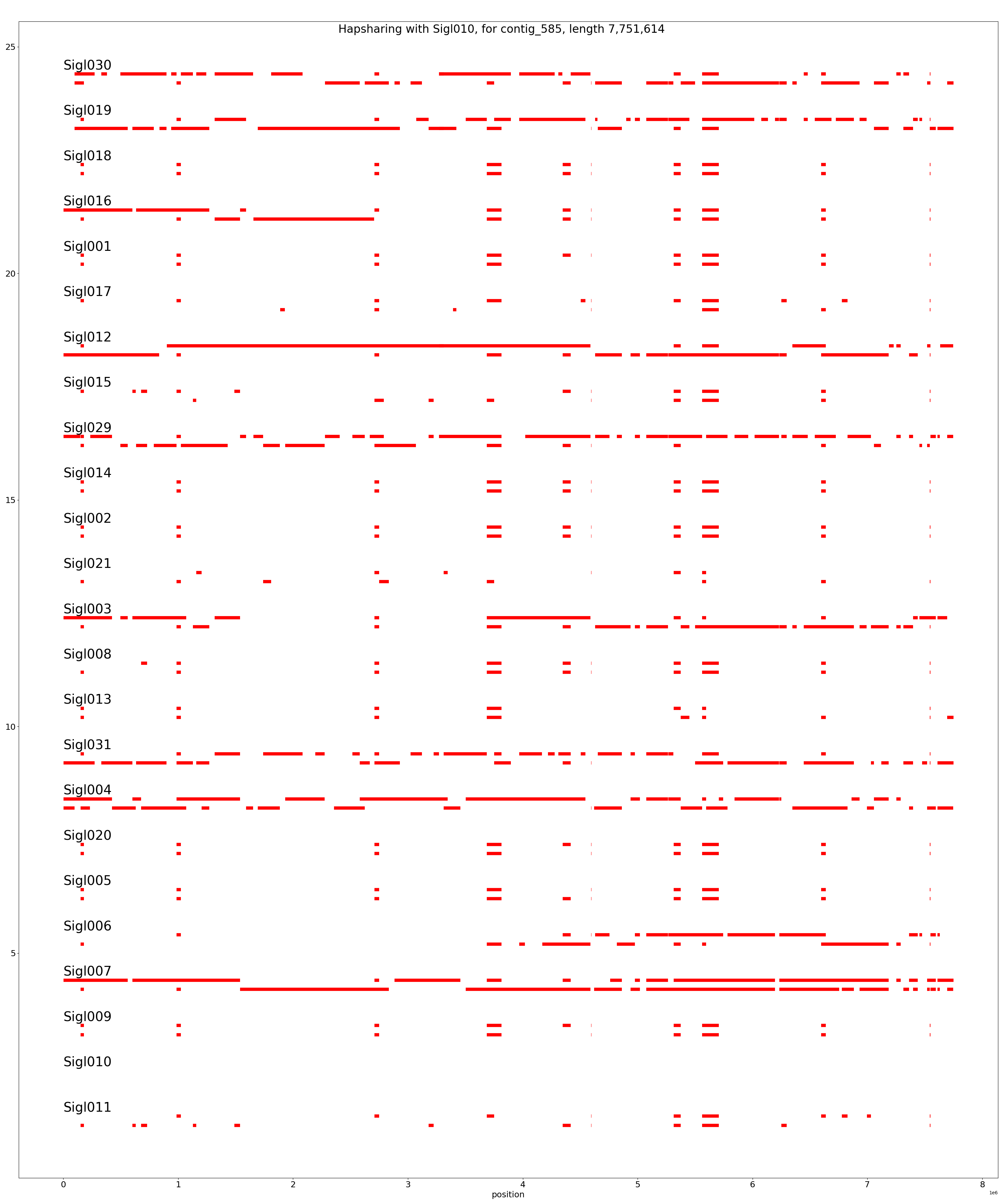

### Hapsharing24_Sigl010_contig_591_0.1.png

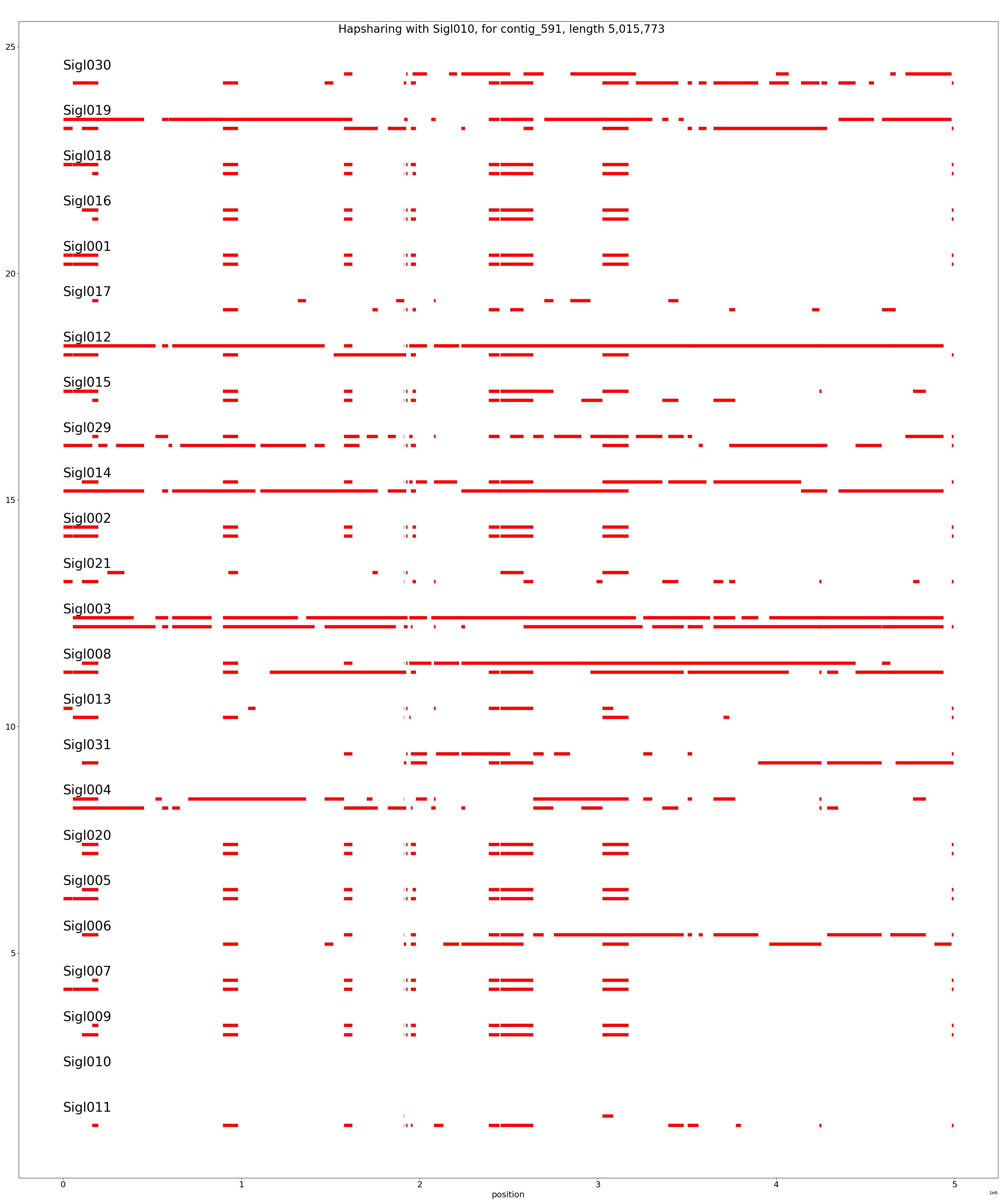

### Hapsharing24_Sigl010_contig_600_0.1.png

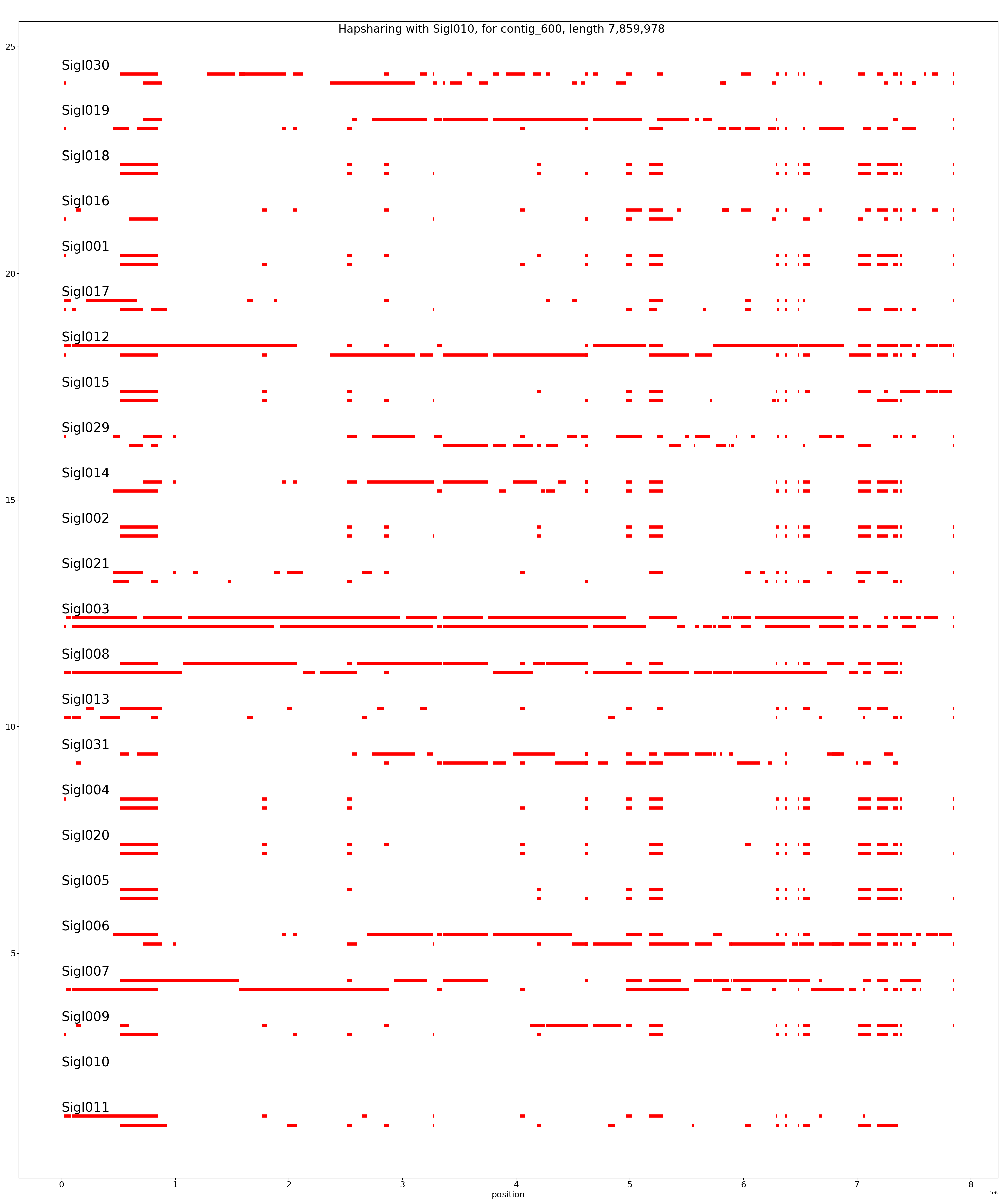

### Hapsharing24_Sigl010_contig_623_0.1.png

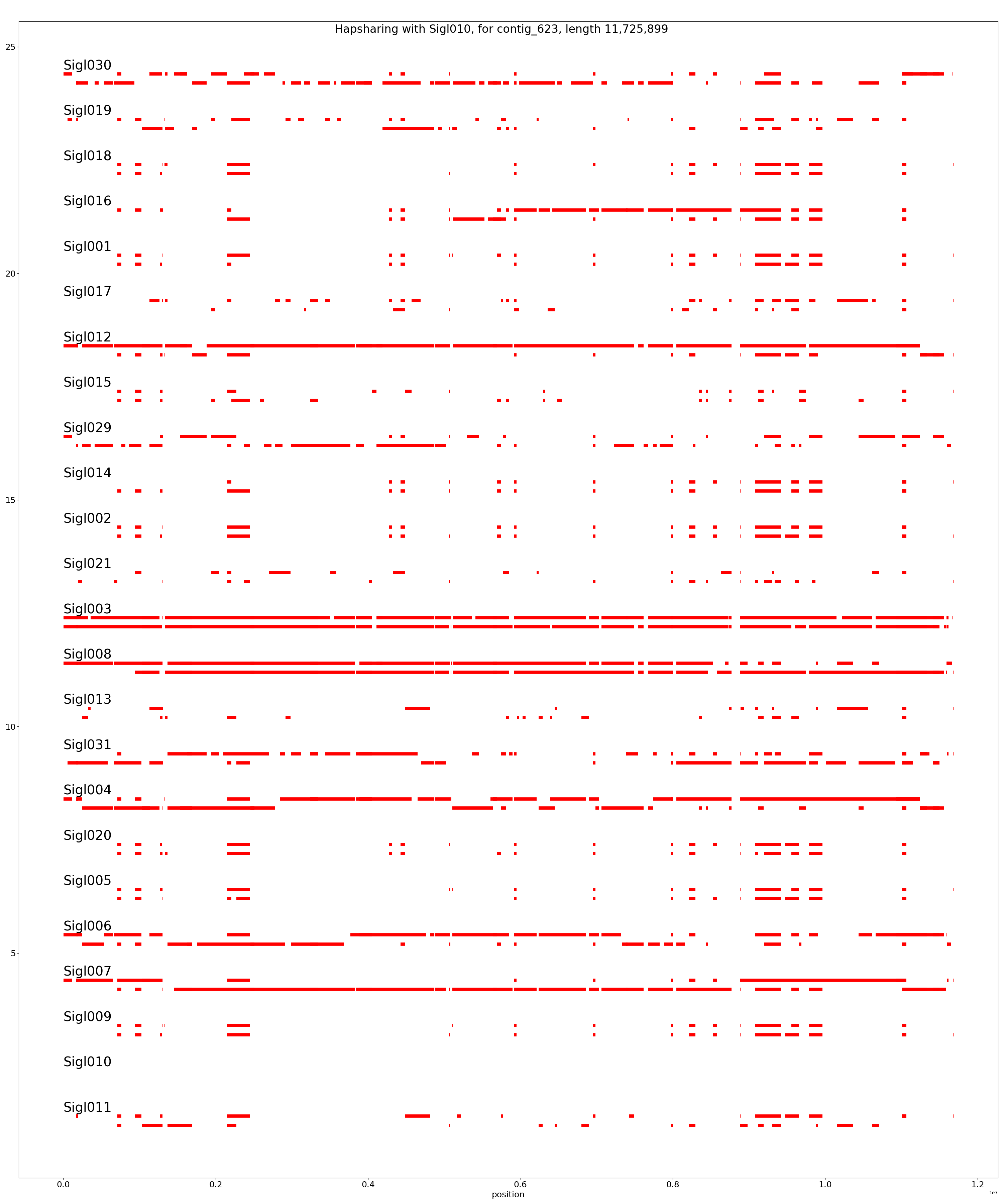

### Hapsharing24_Sigl010_contig_634_0.1.png

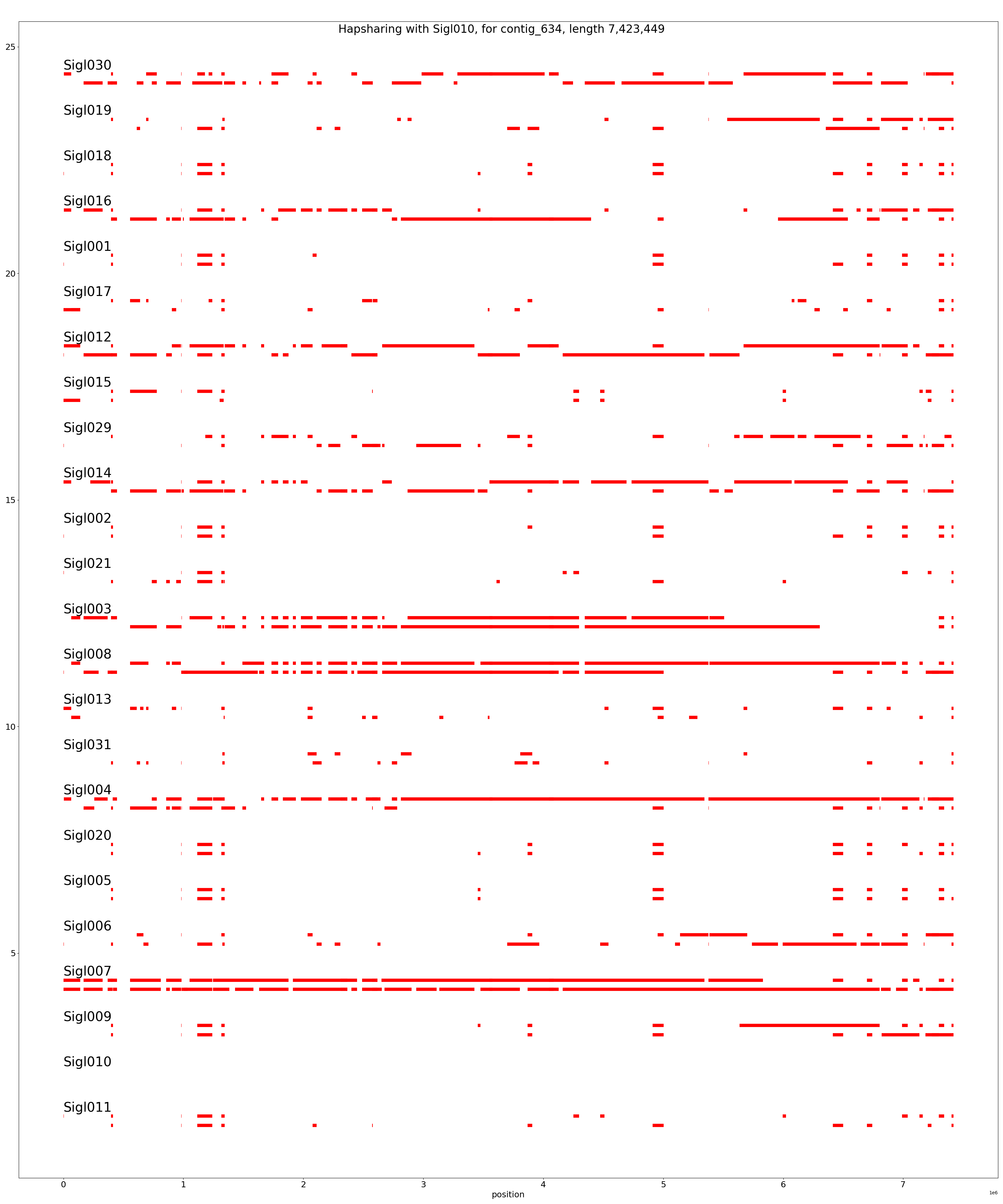

### Hapsharing24_Sigl010_contig_791_0.1.png

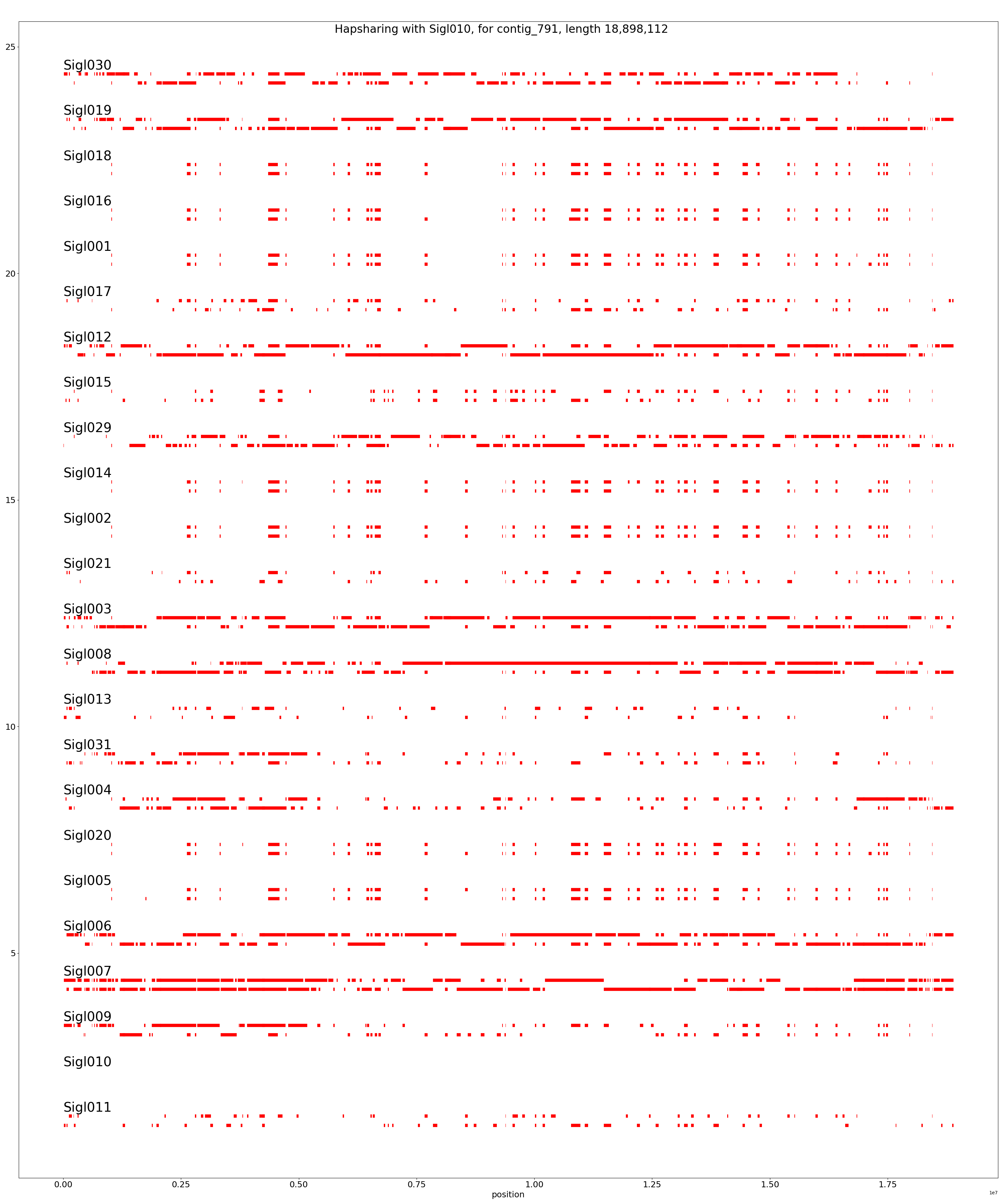

### Hapsharing24_Sigl010_contig_821_0.1.png

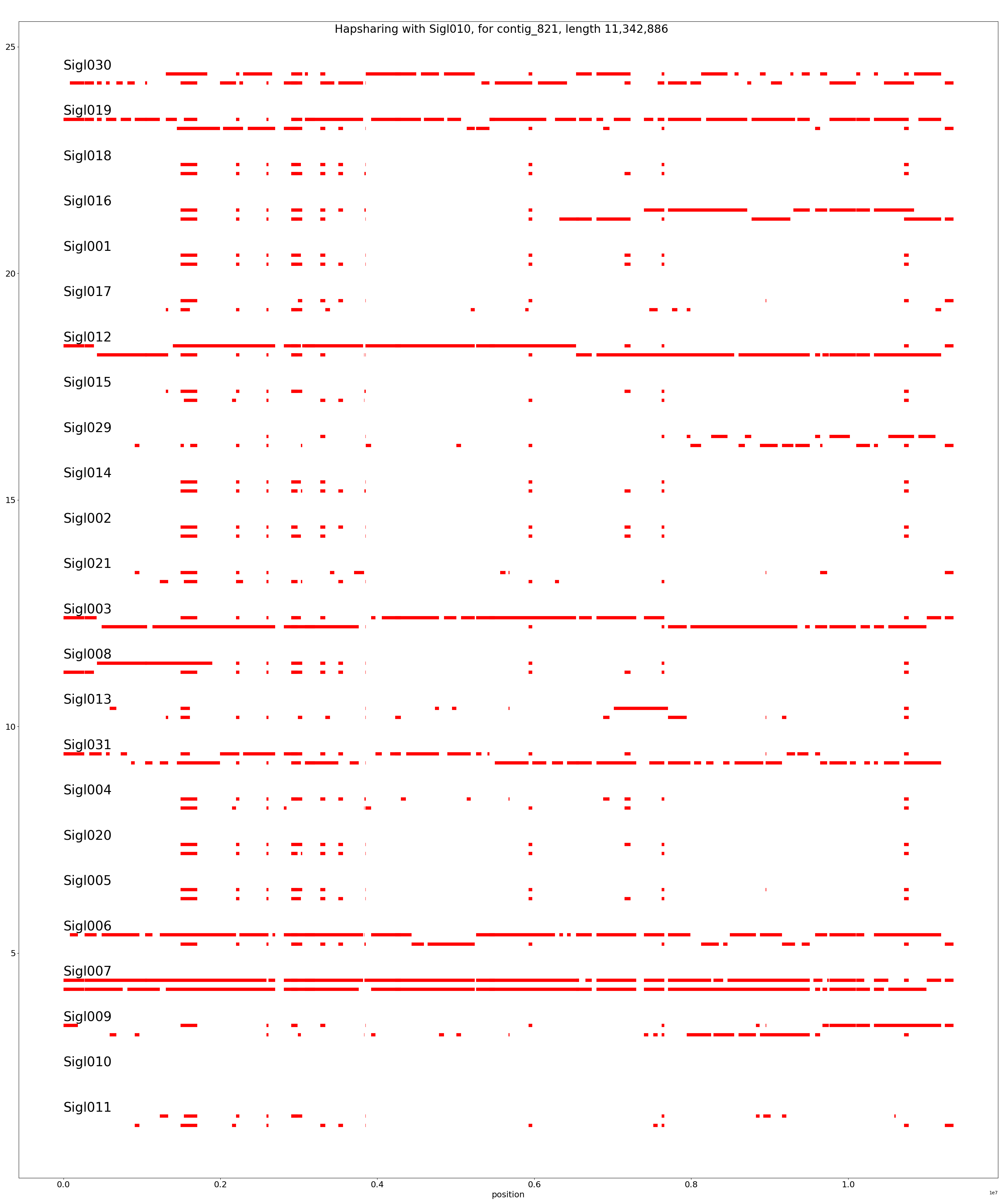

### Hapsharing24_Sigl010_contig_873_0.1.png

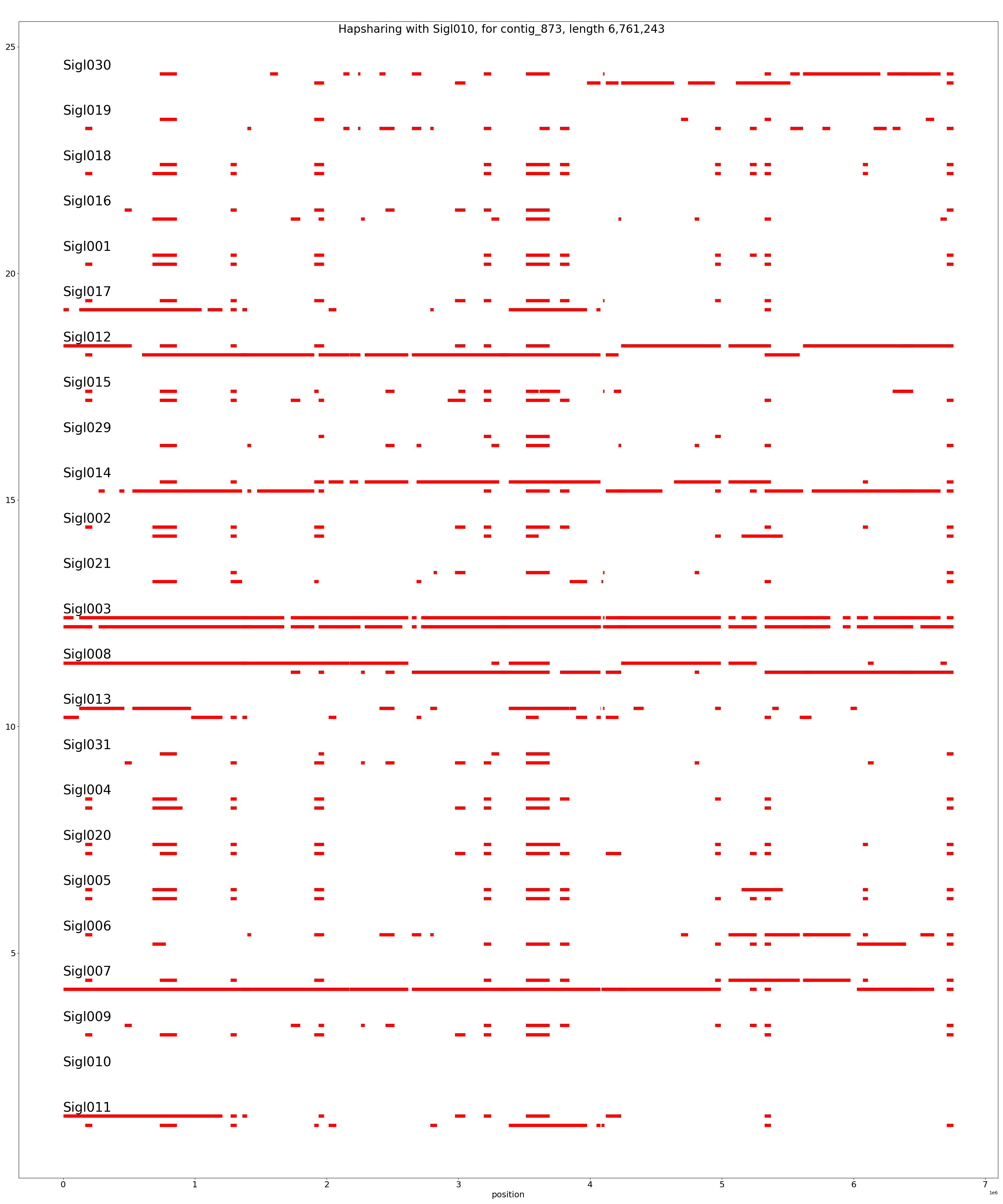

### Hapsharing24_Sigl010_contig_877_0.1.png

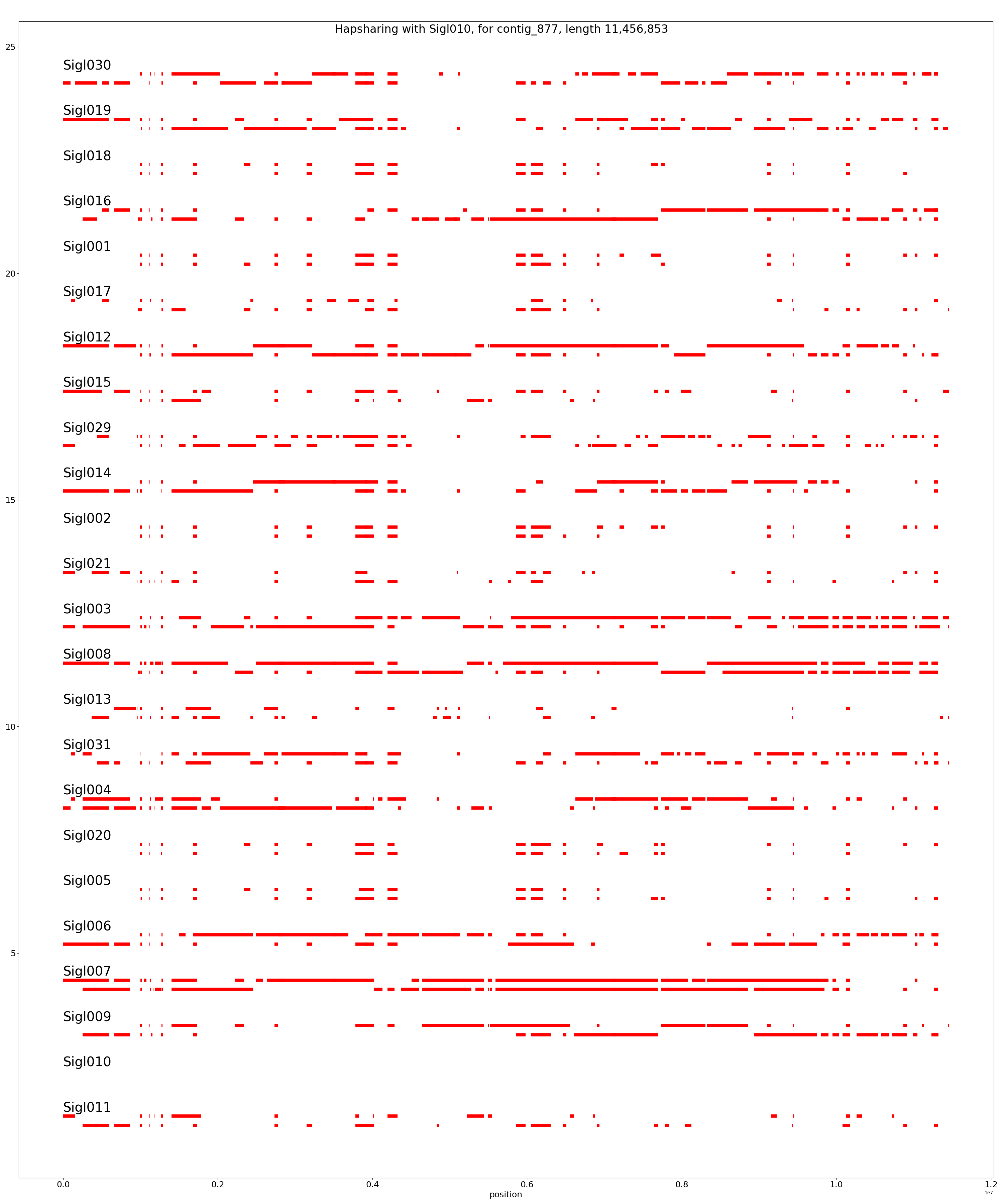

### Hapsharing24_Sigl010_contig_908_0.1.png

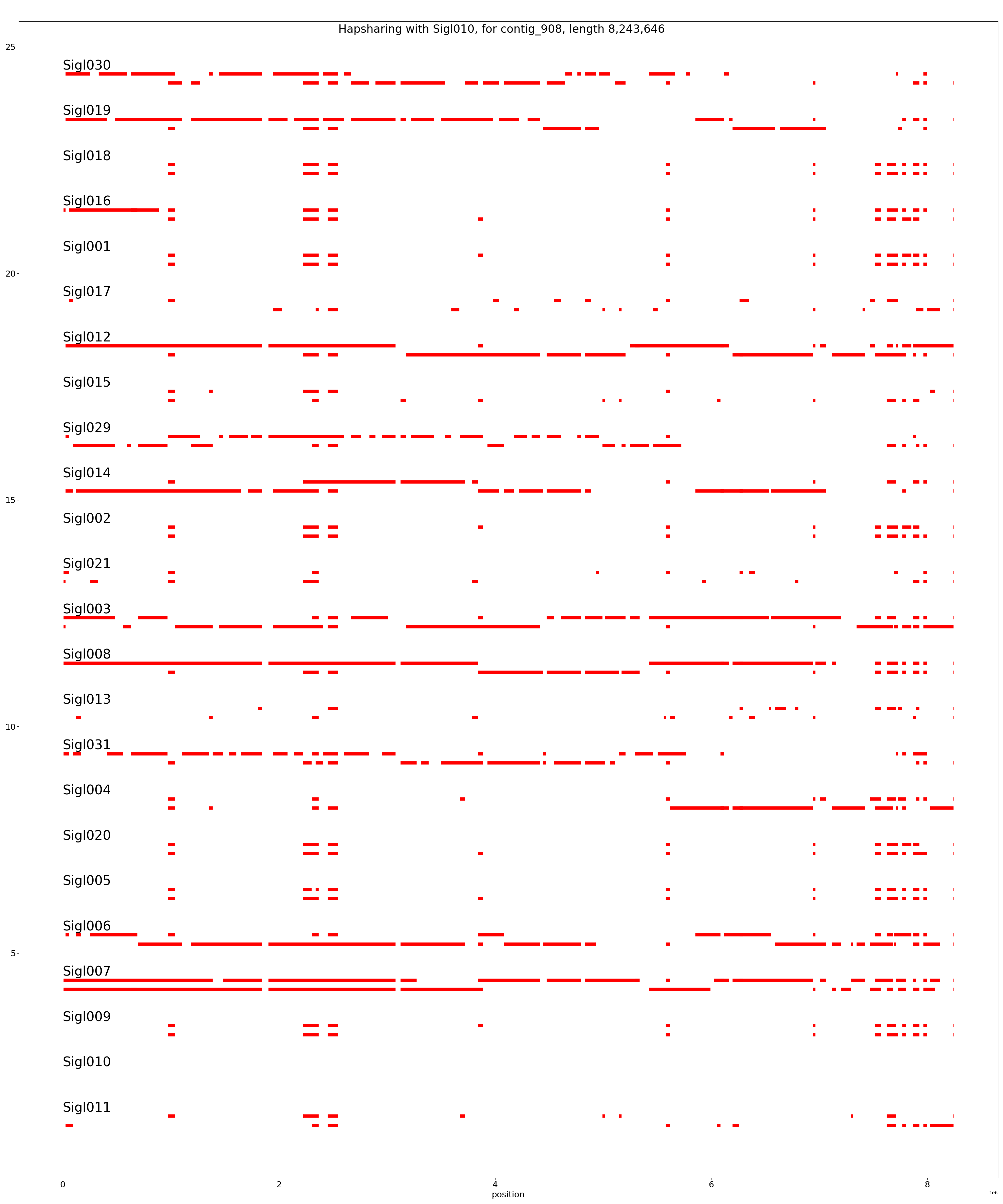

### Hapsharing24_Sigl010_contig_987_0.1.png

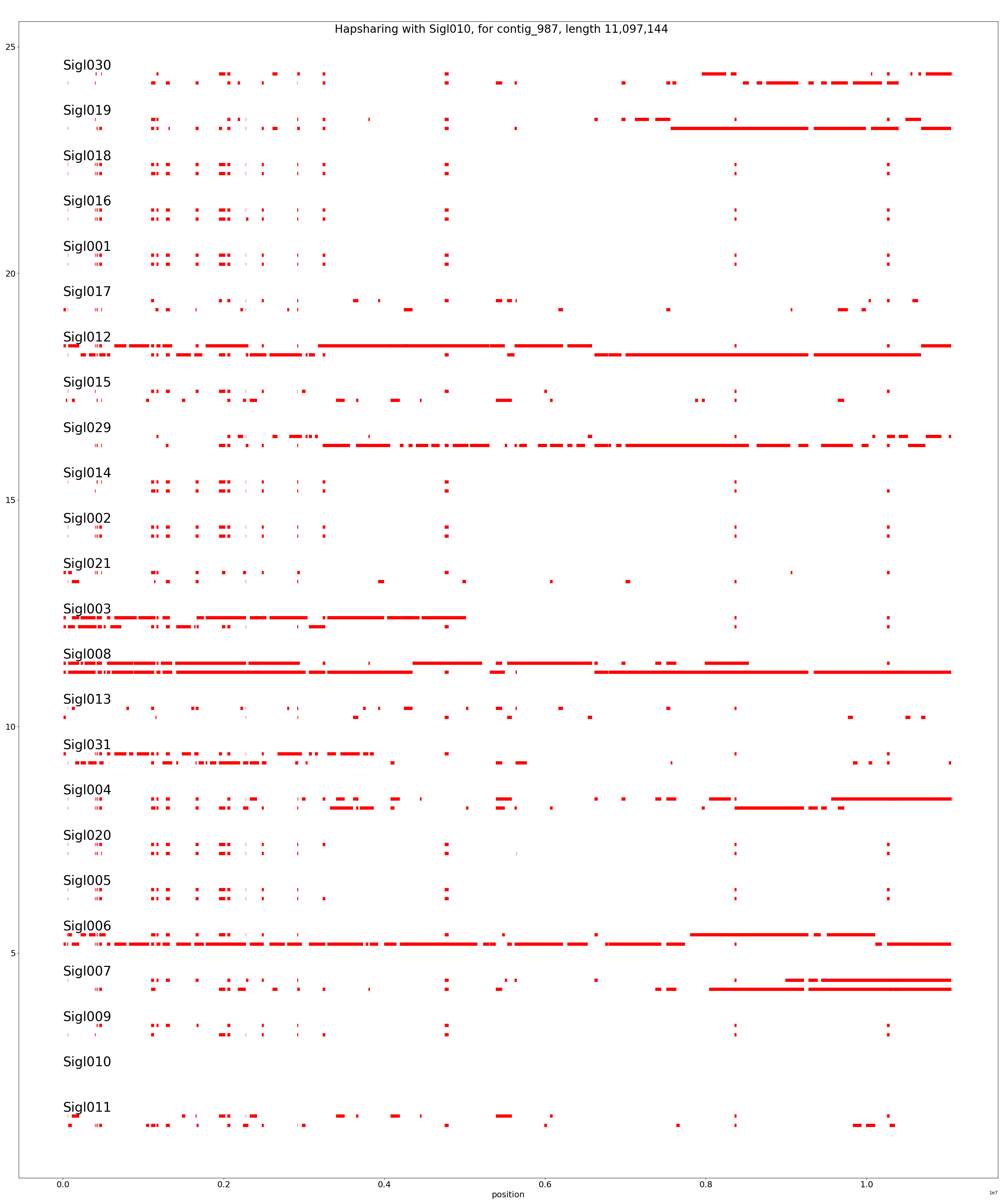

### Hapsharing24_Sigl010_contig_1078_0.1.png

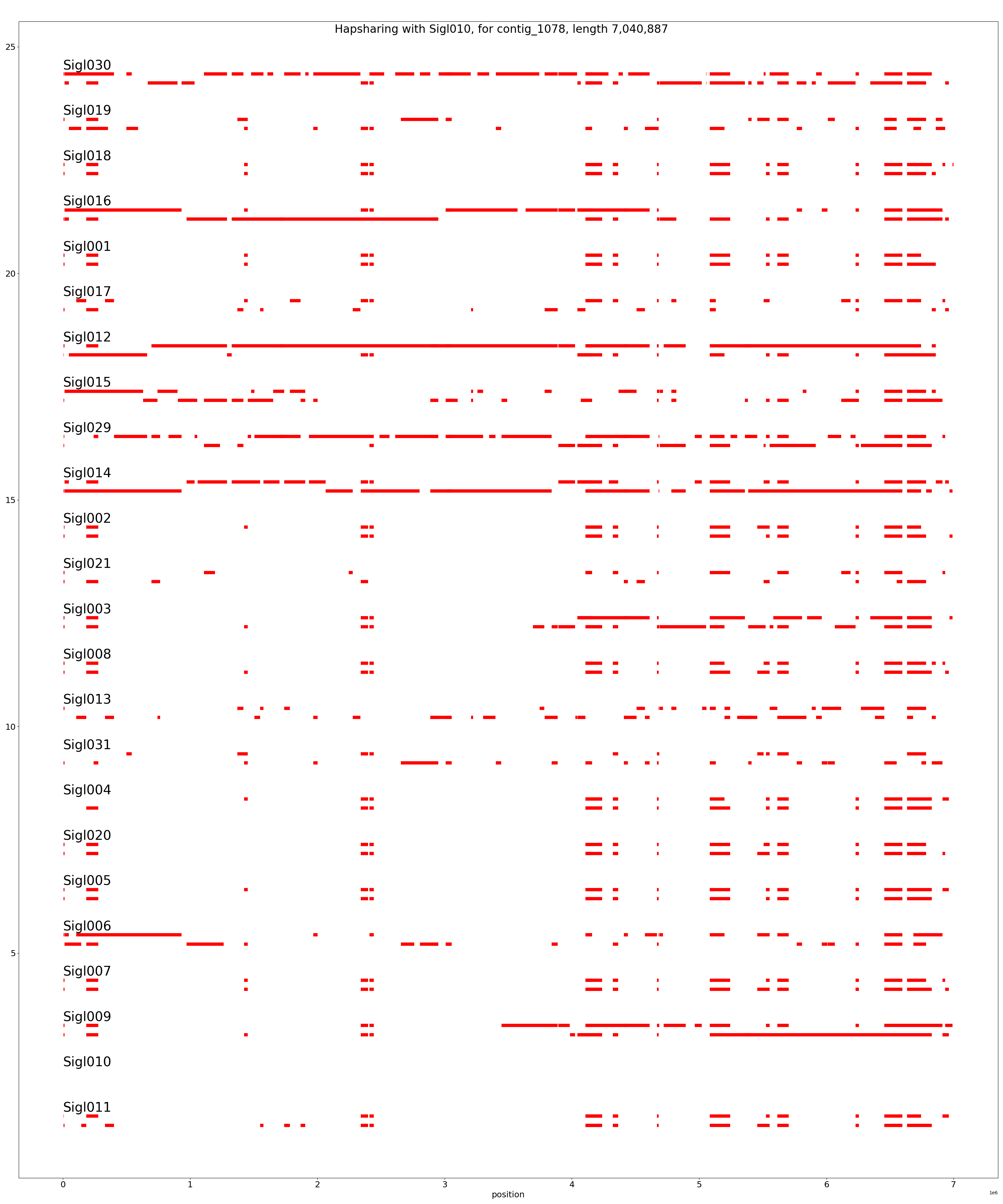

### Hapsharing24_Sigl010_contig_1215_0.1.png

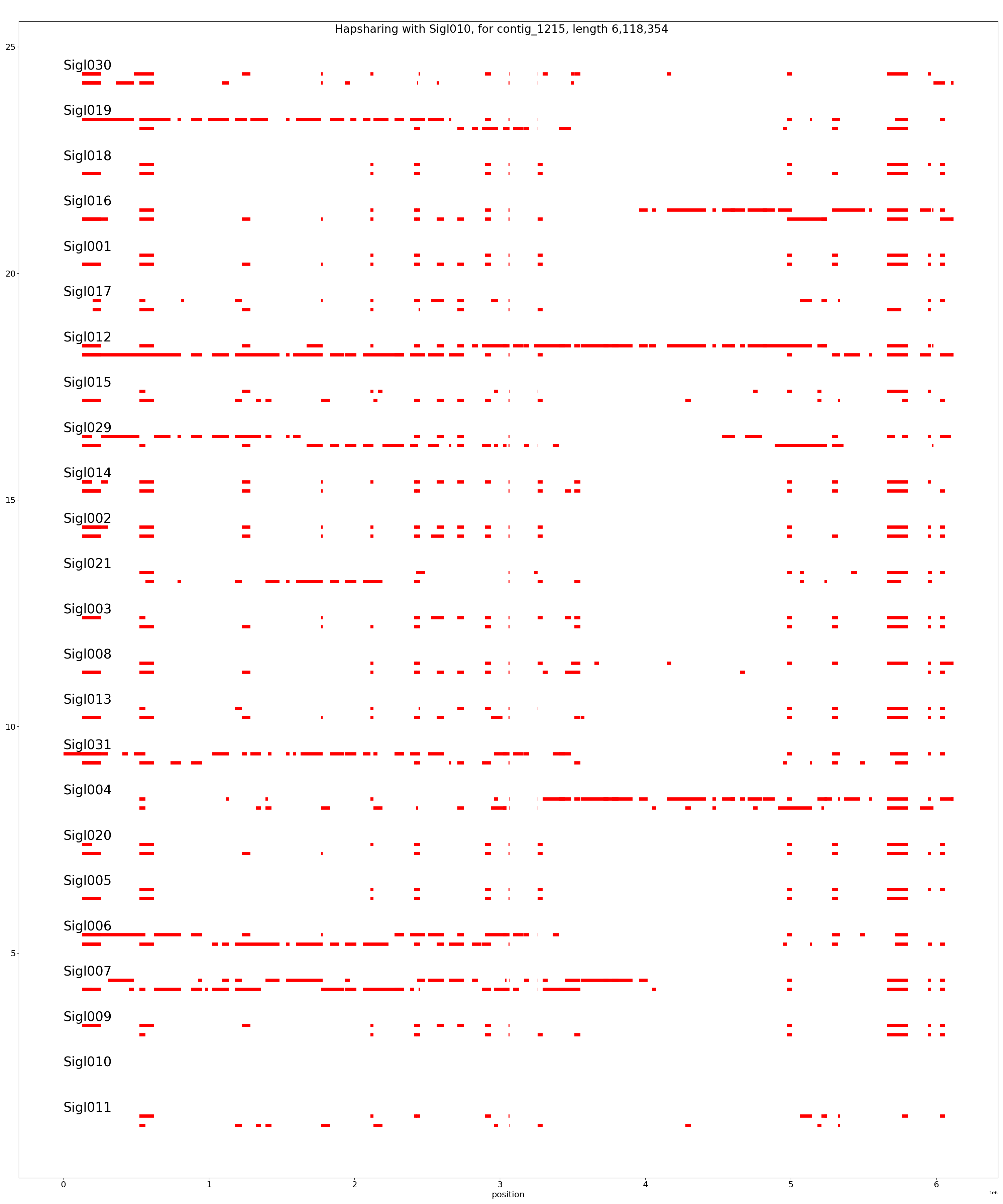

### Hapsharing24_Sigl010_contig_1261_0.1.png

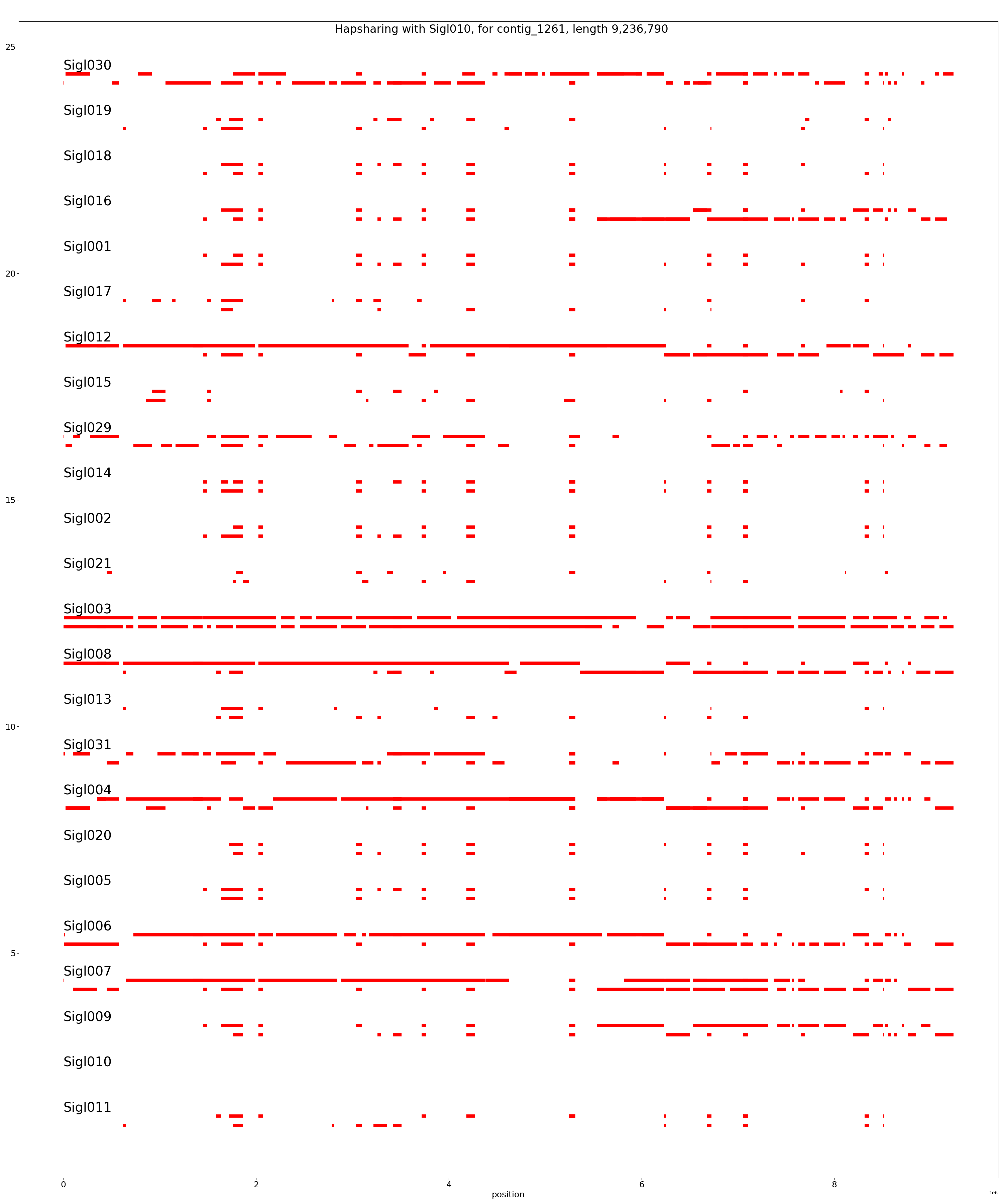

### Hapsharing24_Sigl010_contig_1305_0.1.png

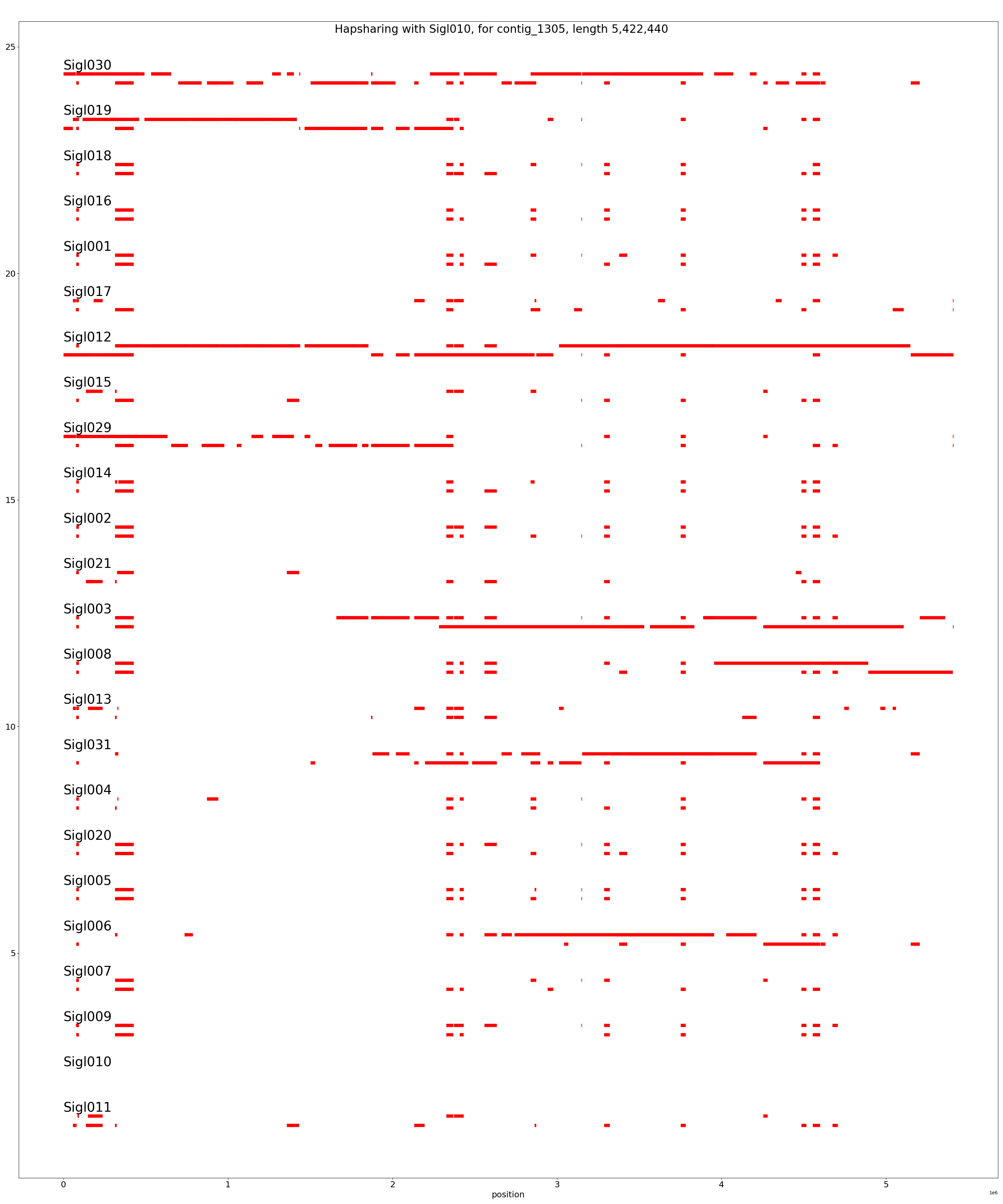

### Hapsharing24_Sigl010_contig_1343_0.1.png

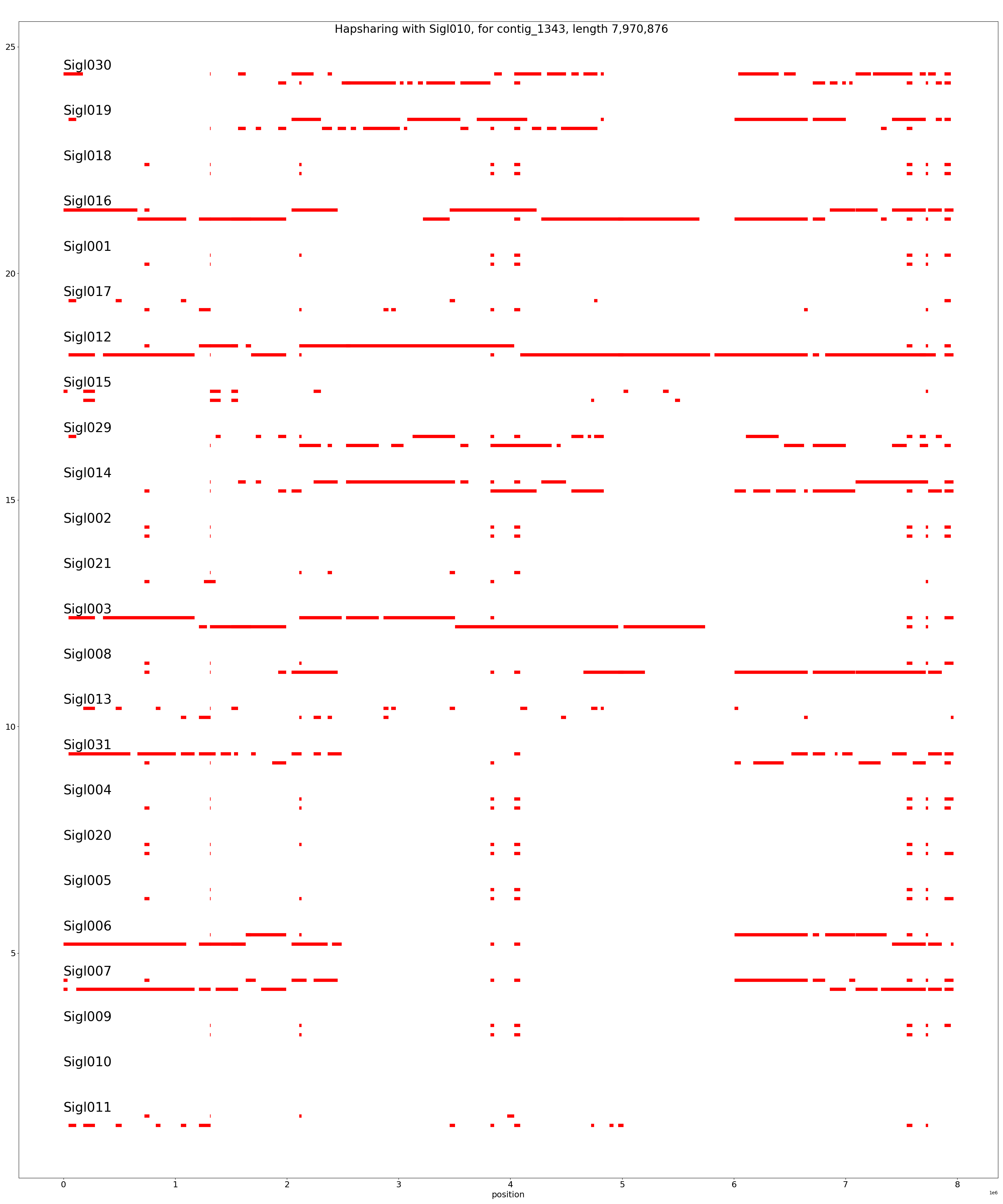

### Hapsharing24_Sigl010_contig_1369_0.1.png

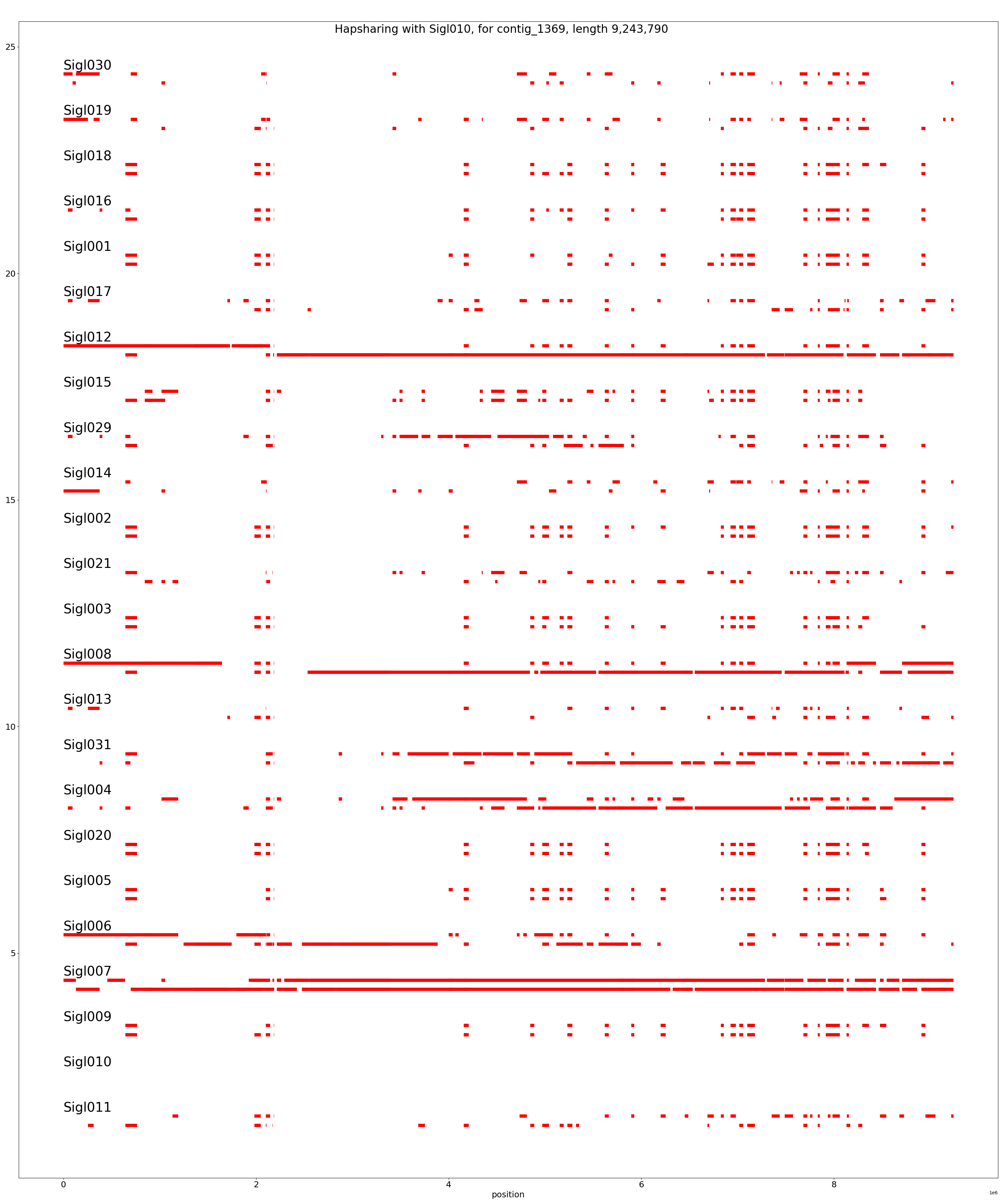

### Hapsharing24_Sigl010_contig_1388_0.1.png

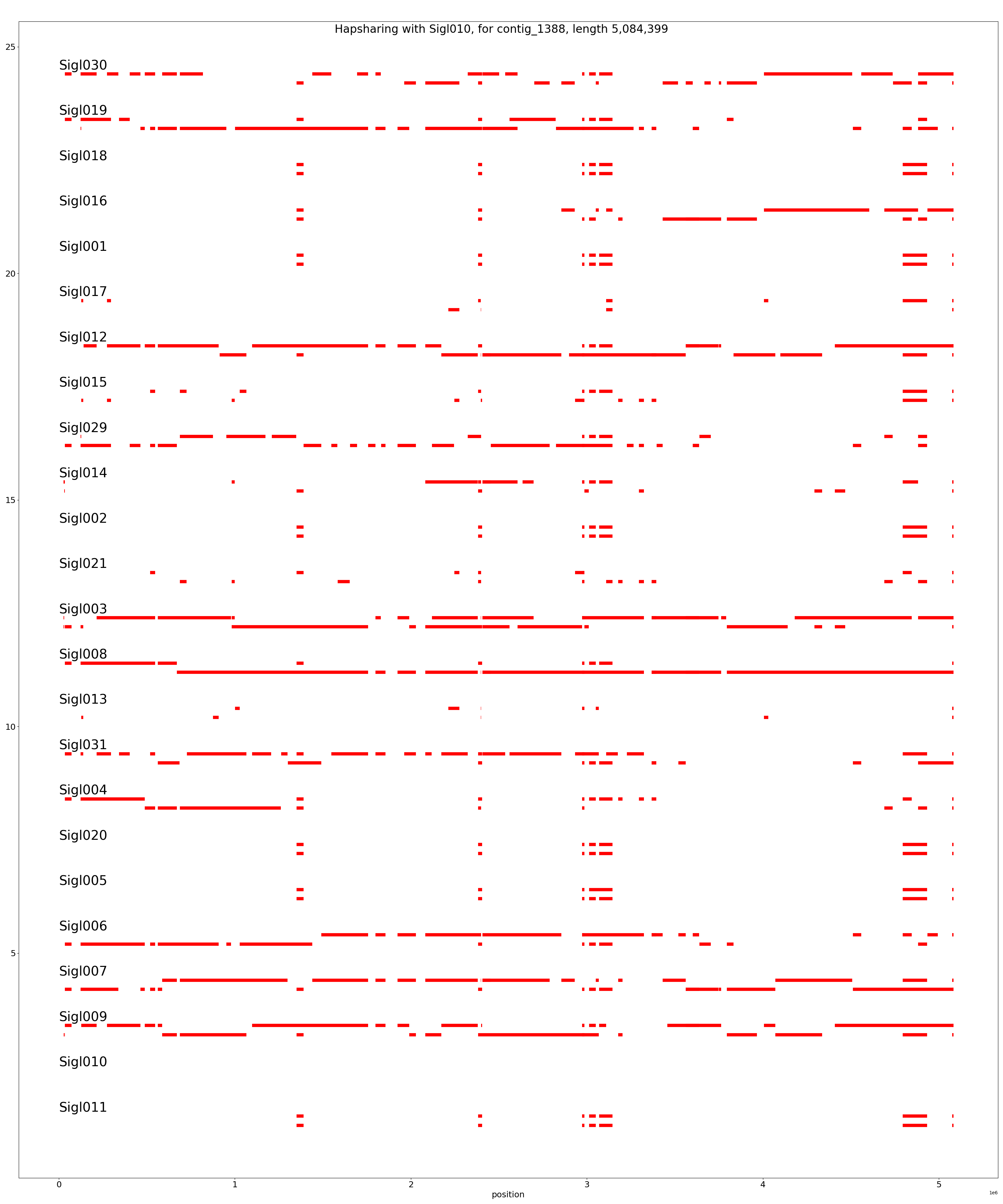

### Supplementary_Fig_S1.png

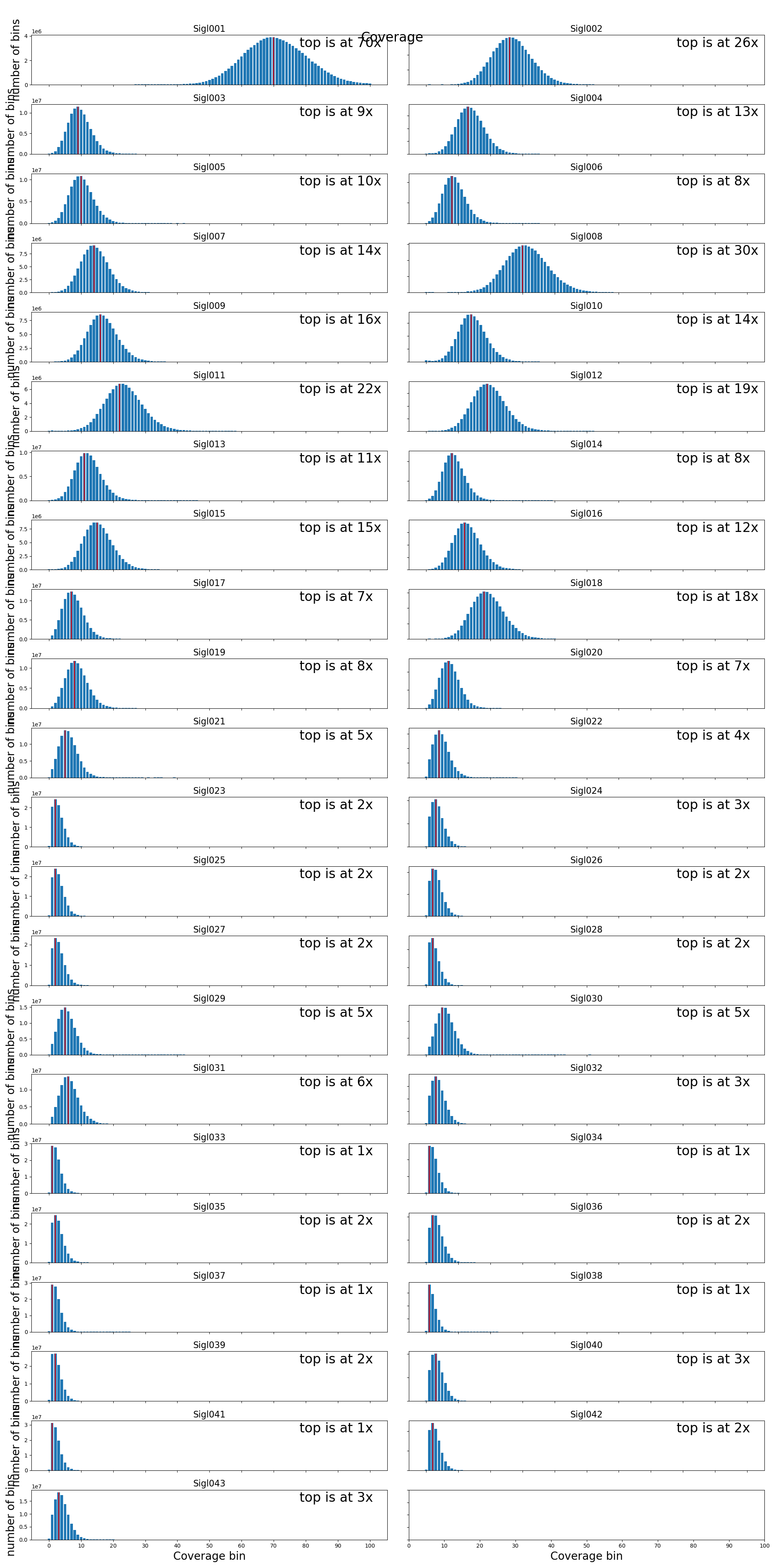

### Supplementary_Fig_S2.png

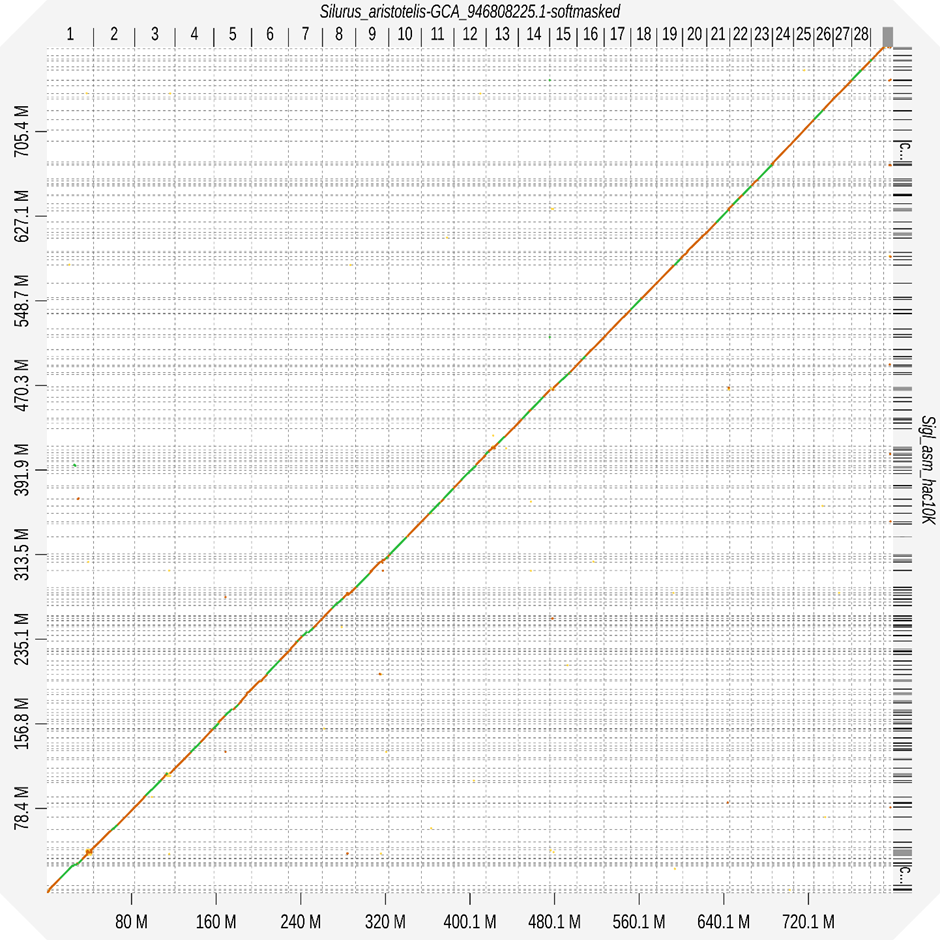

### Supplementary_Fig_S3.png

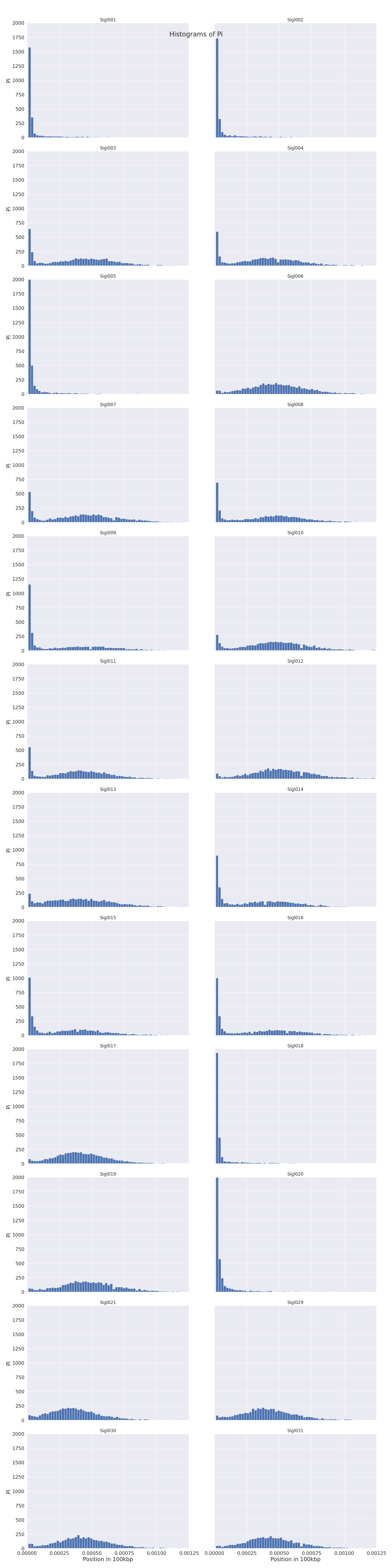

### Supplementary_Fig_S6.png

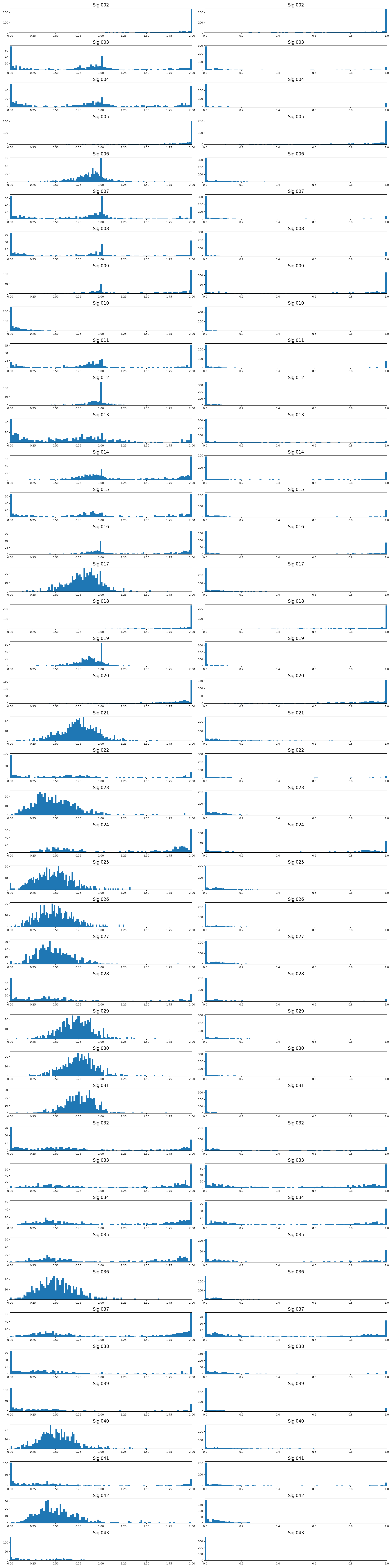

### Supplementary_Fig_S7.png

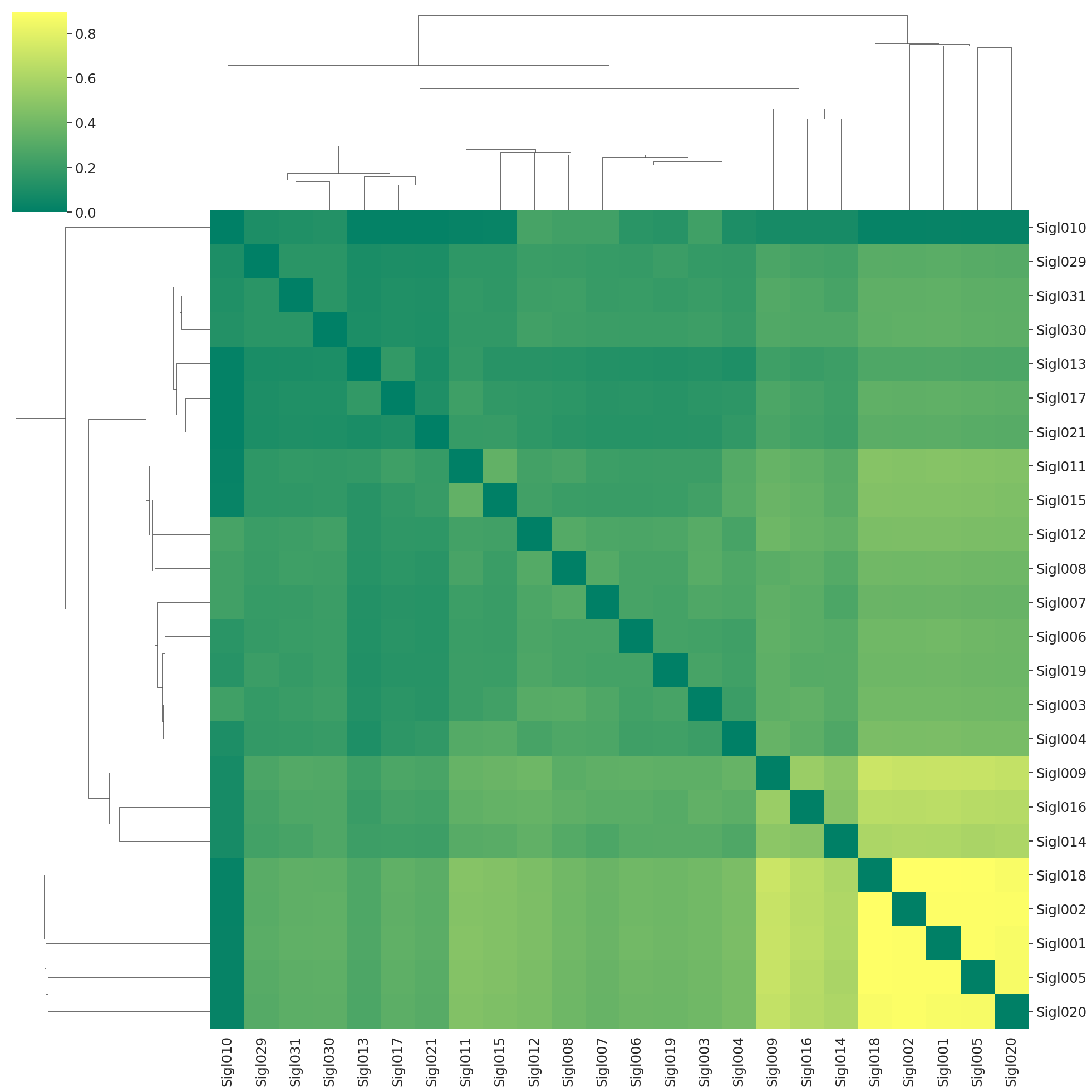
