## Supplementary figures and images for "Recent introgression is absorbing a genomically eroded relict population of European catfish (*Silurus glanis*)"

### contig_12_24_pi.png

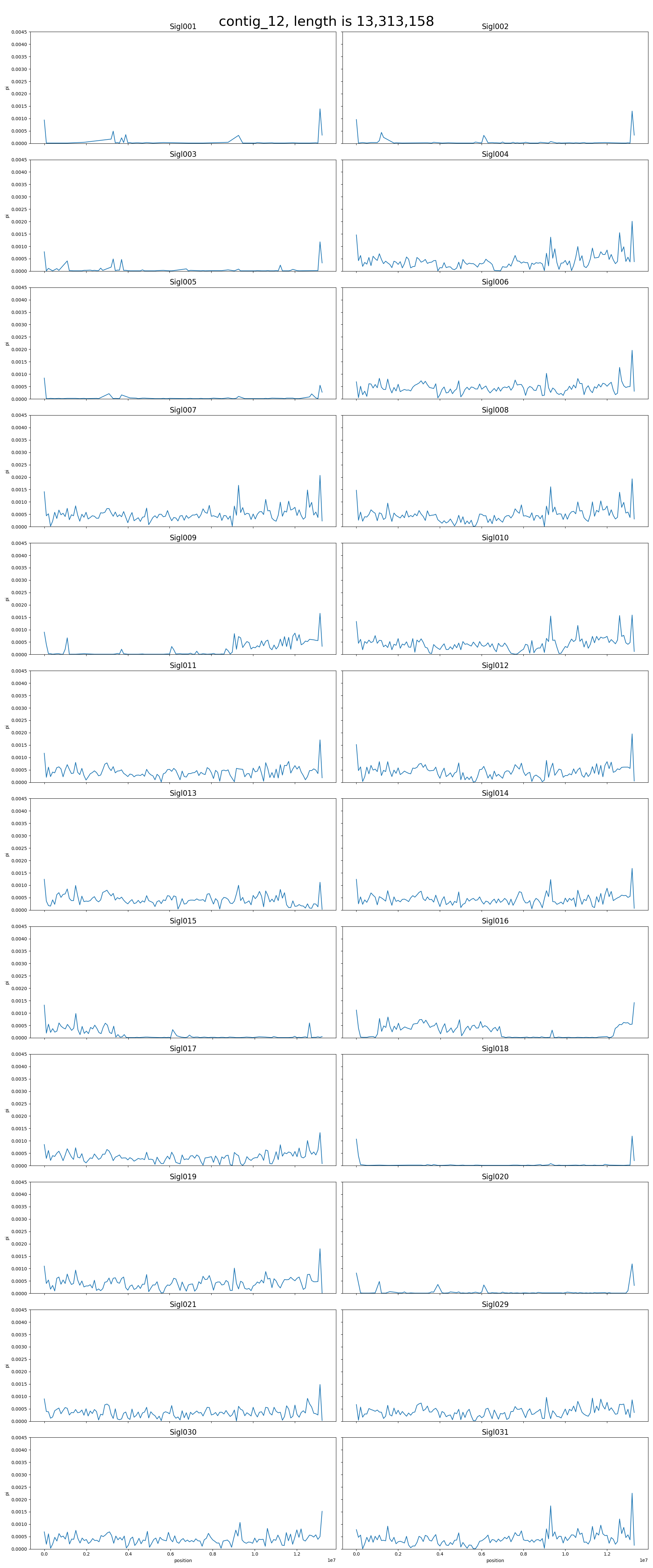

### contig_13_24_pi.png

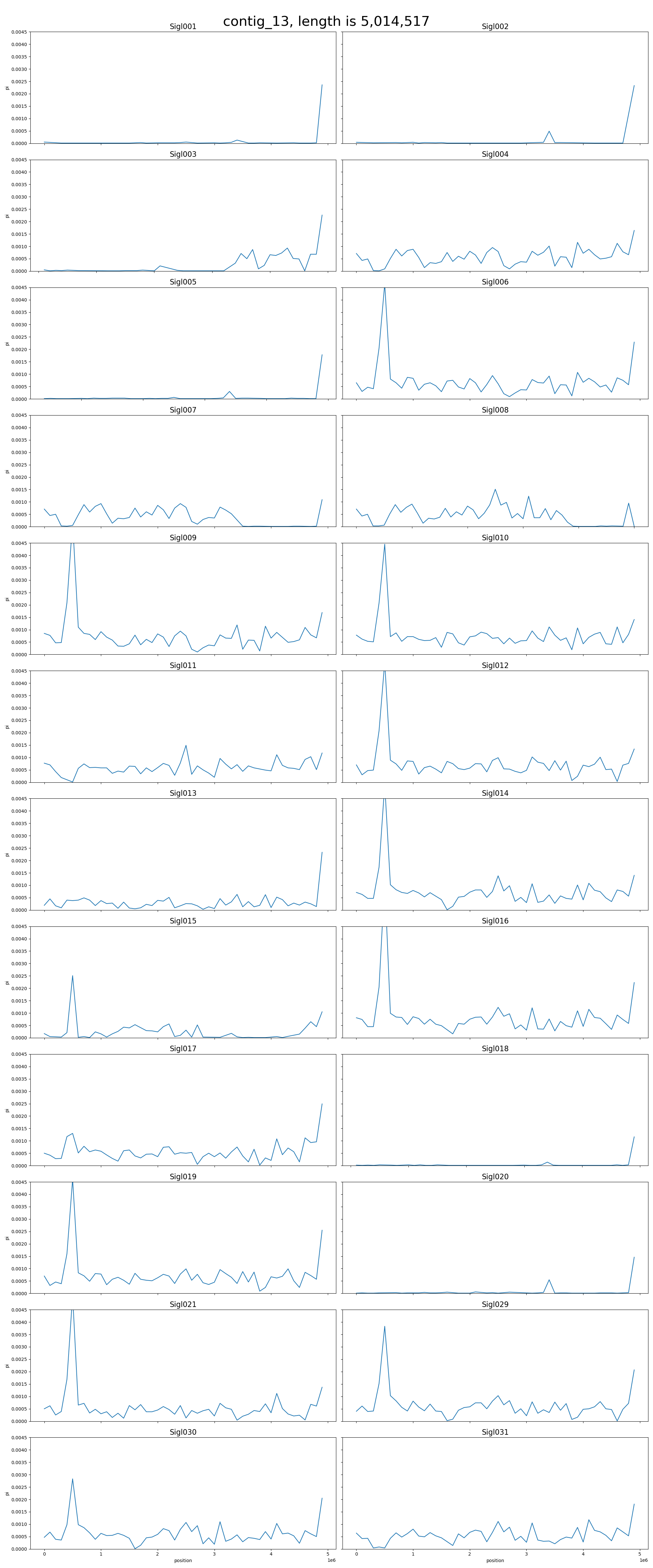

### contig_17_24_pi.png

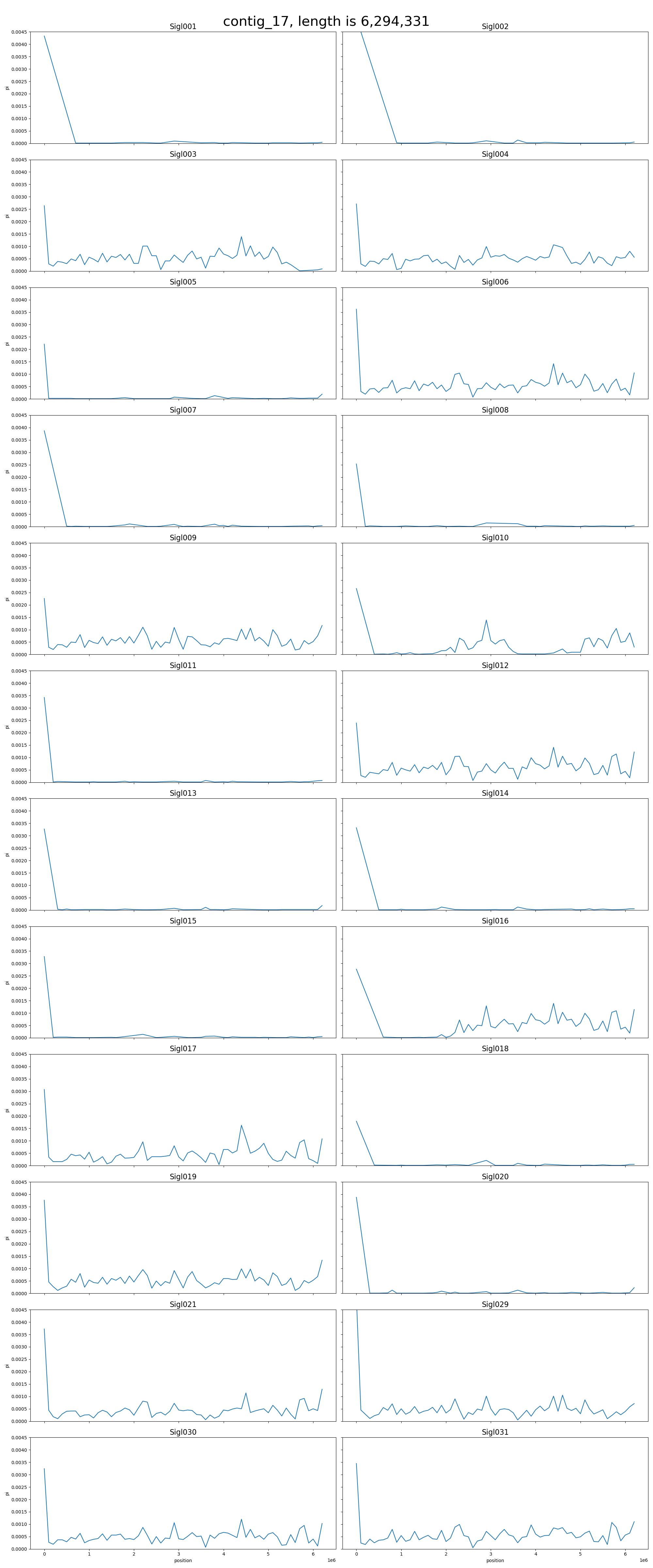

### contig_33_24_pi.png

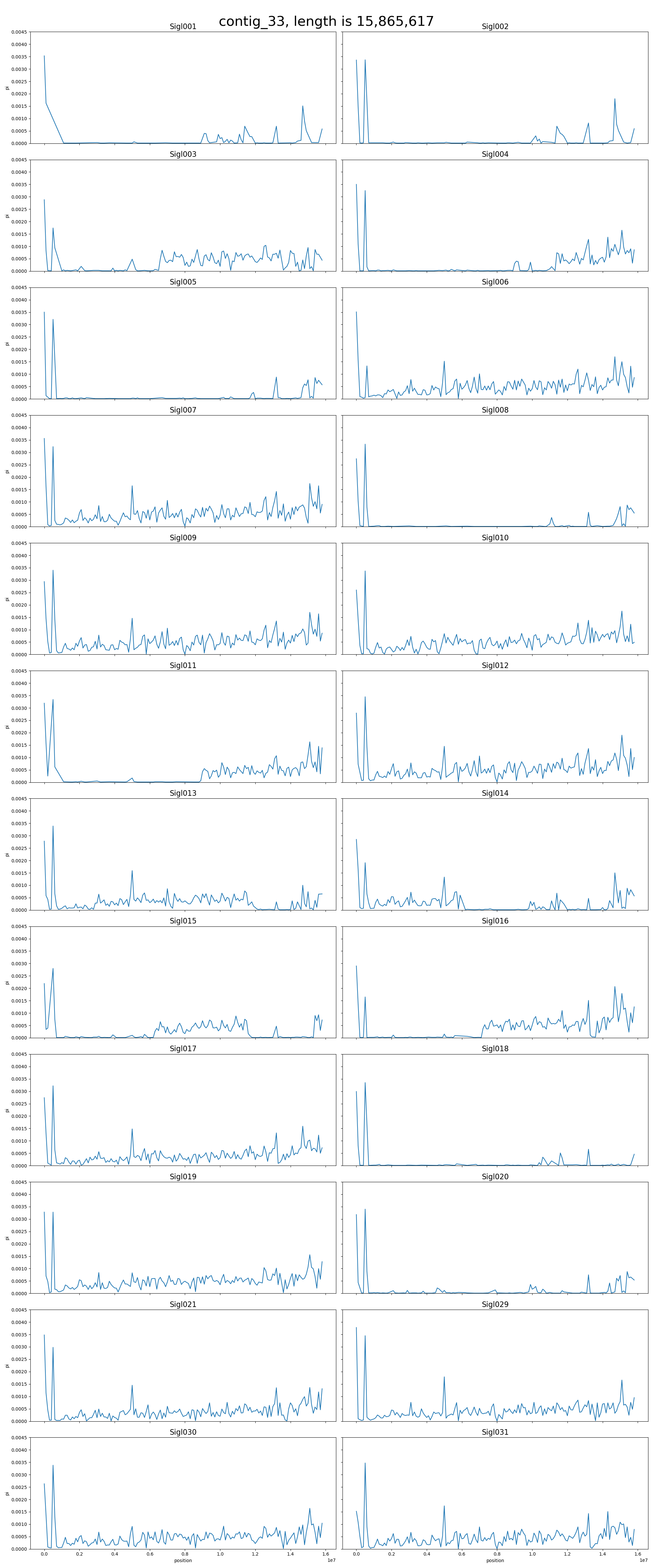

### contig_47_24_pi.png

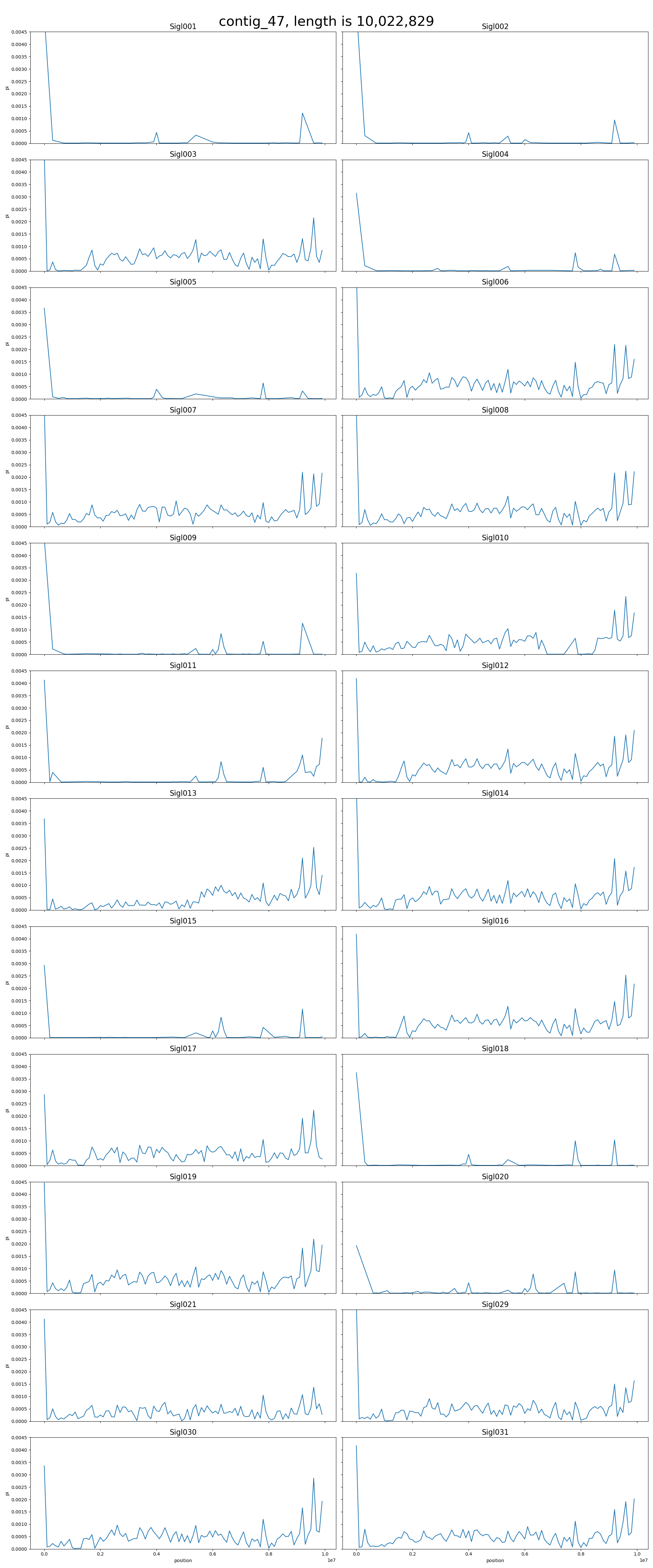

### contig_48_24_pi.png

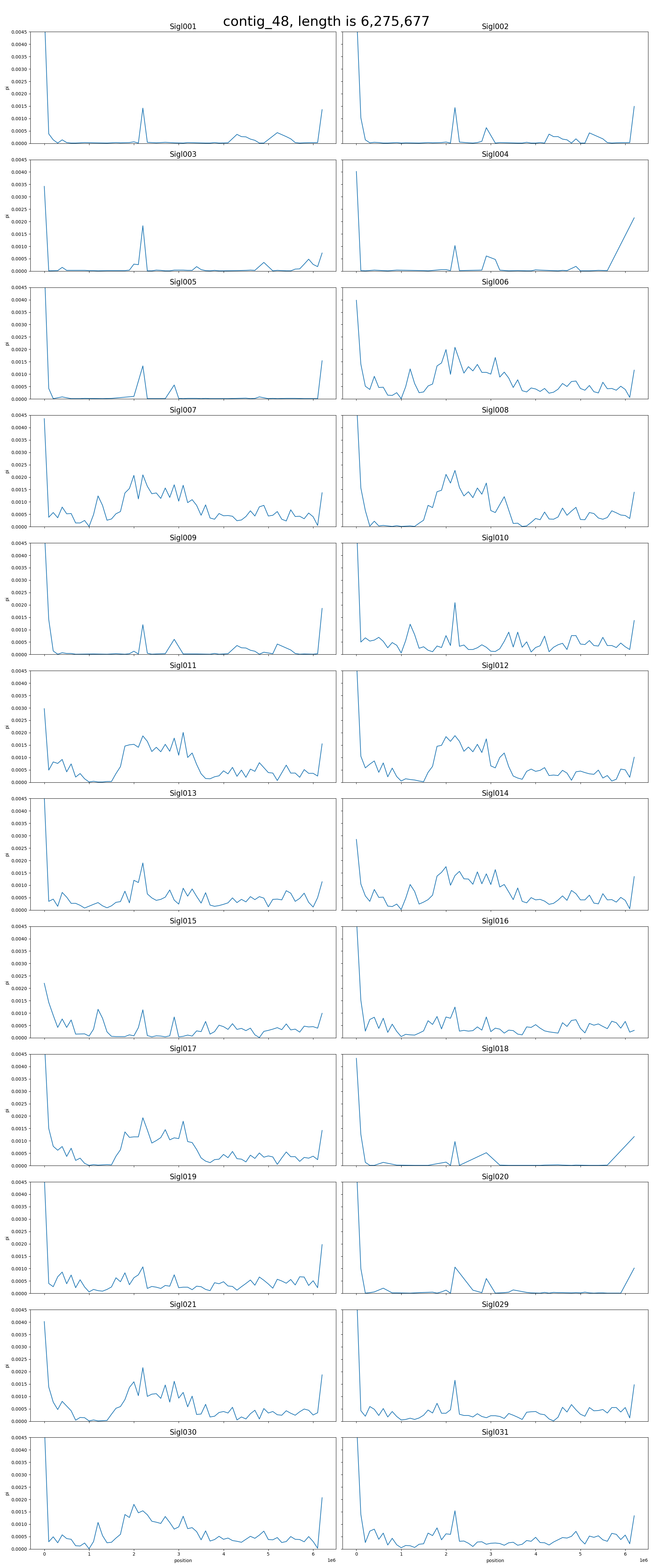

### contig_65_24_pi.png

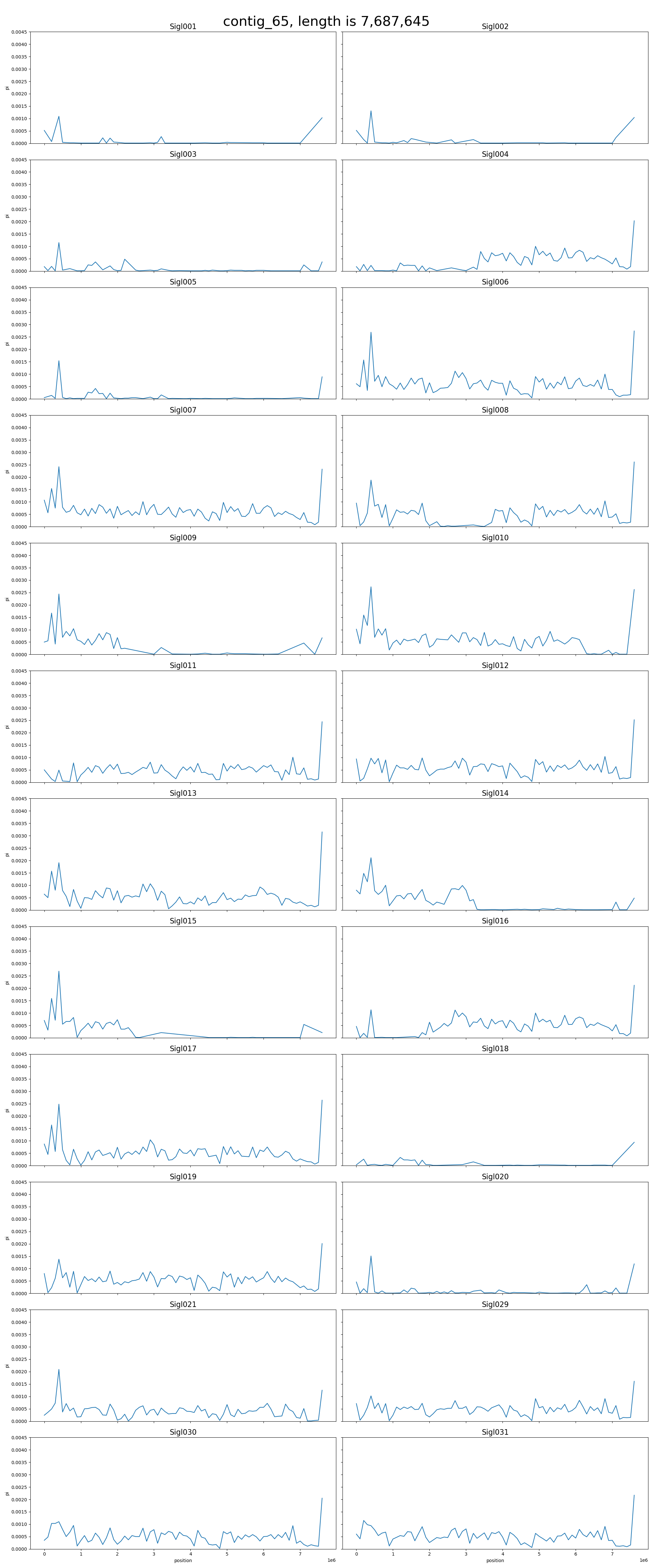

### contig_70_24_pi.png

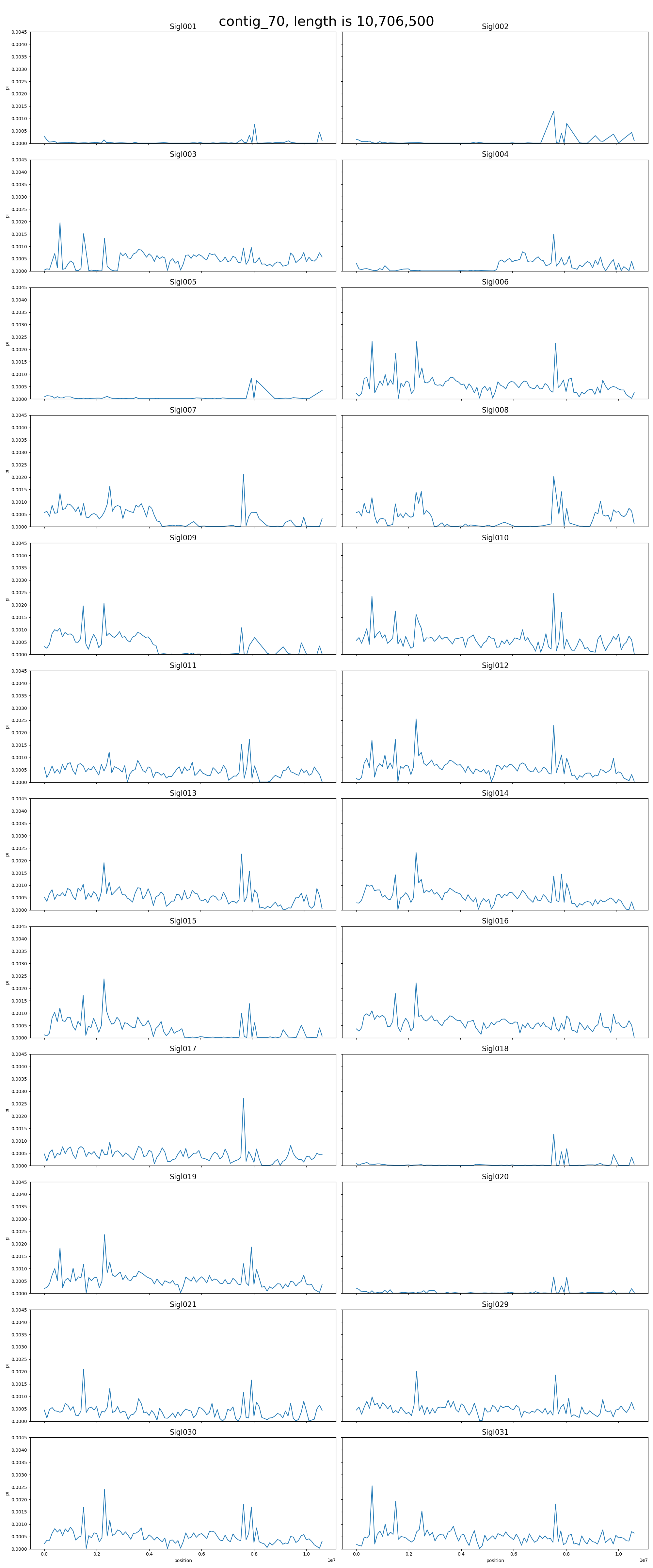

### contig_72_24_pi.png

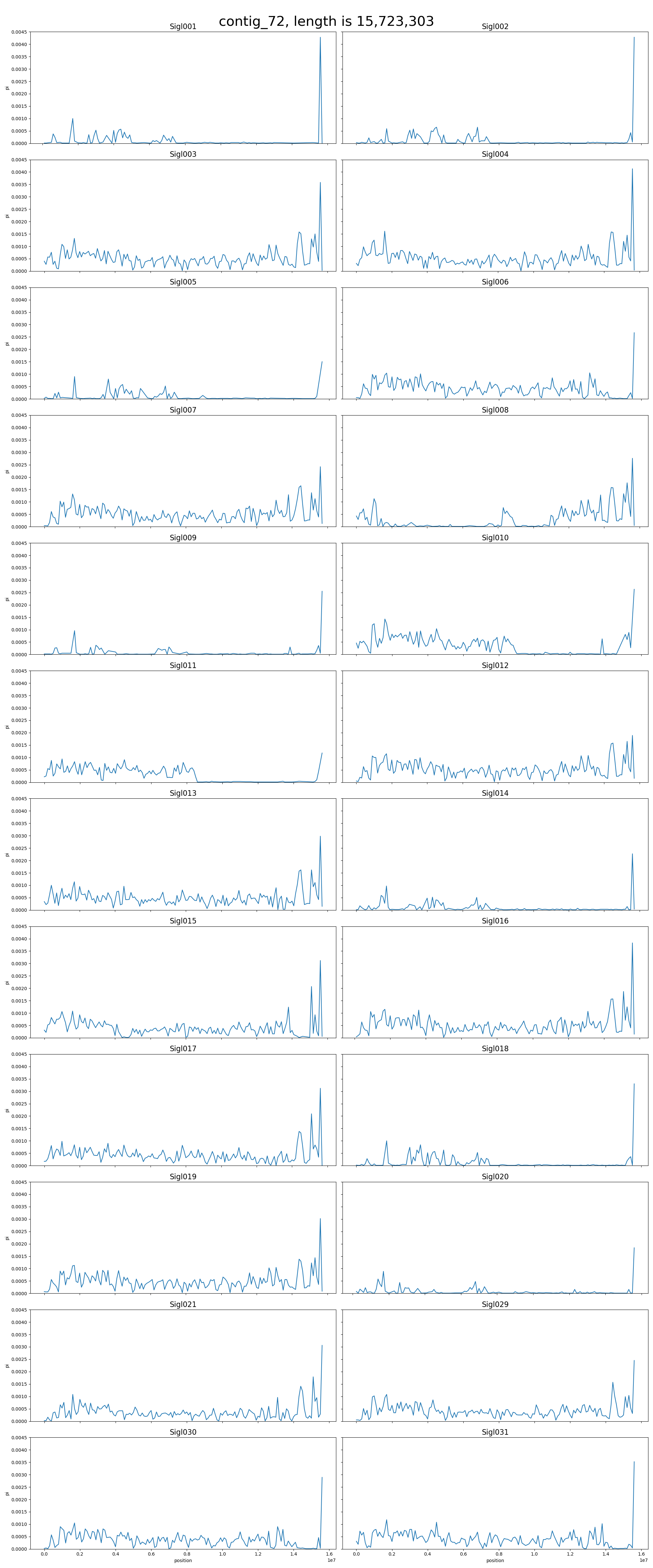

### contig_87_24_pi.png

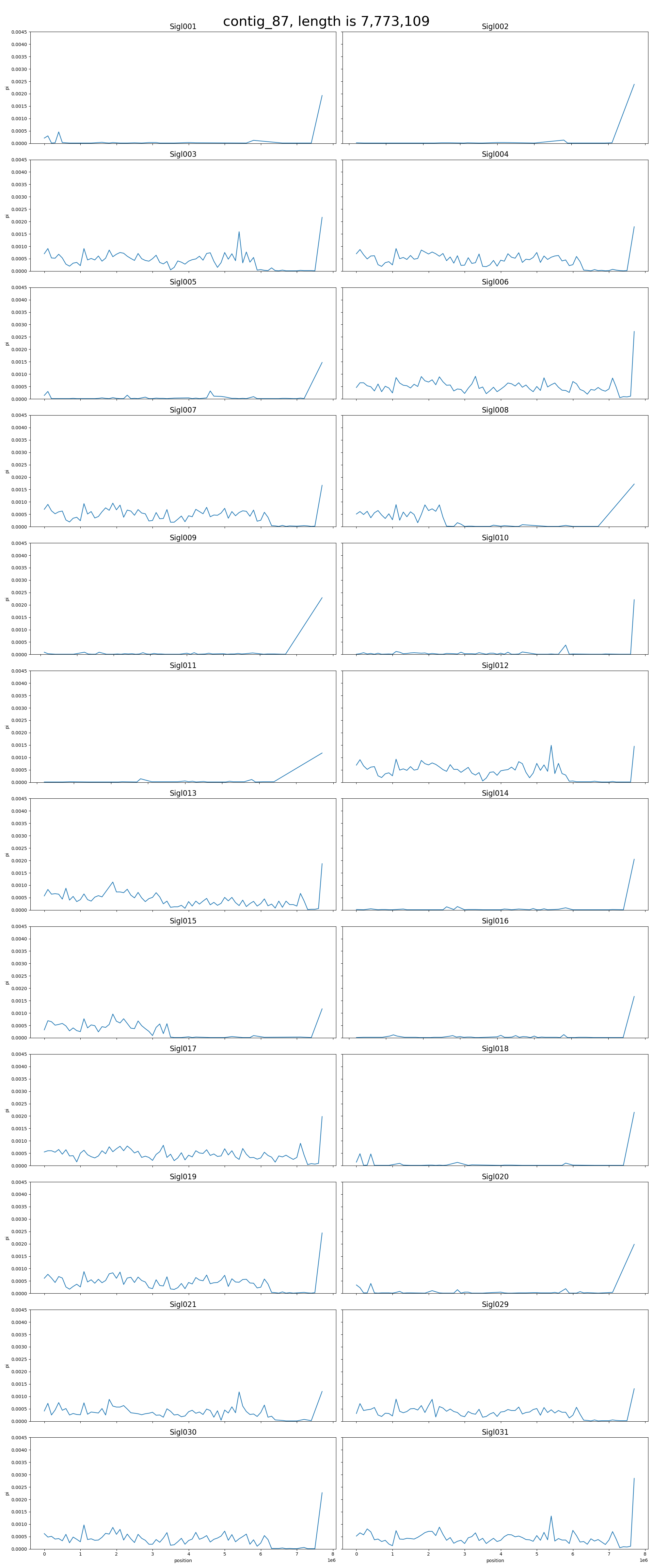

### contig_104_24_pi.png

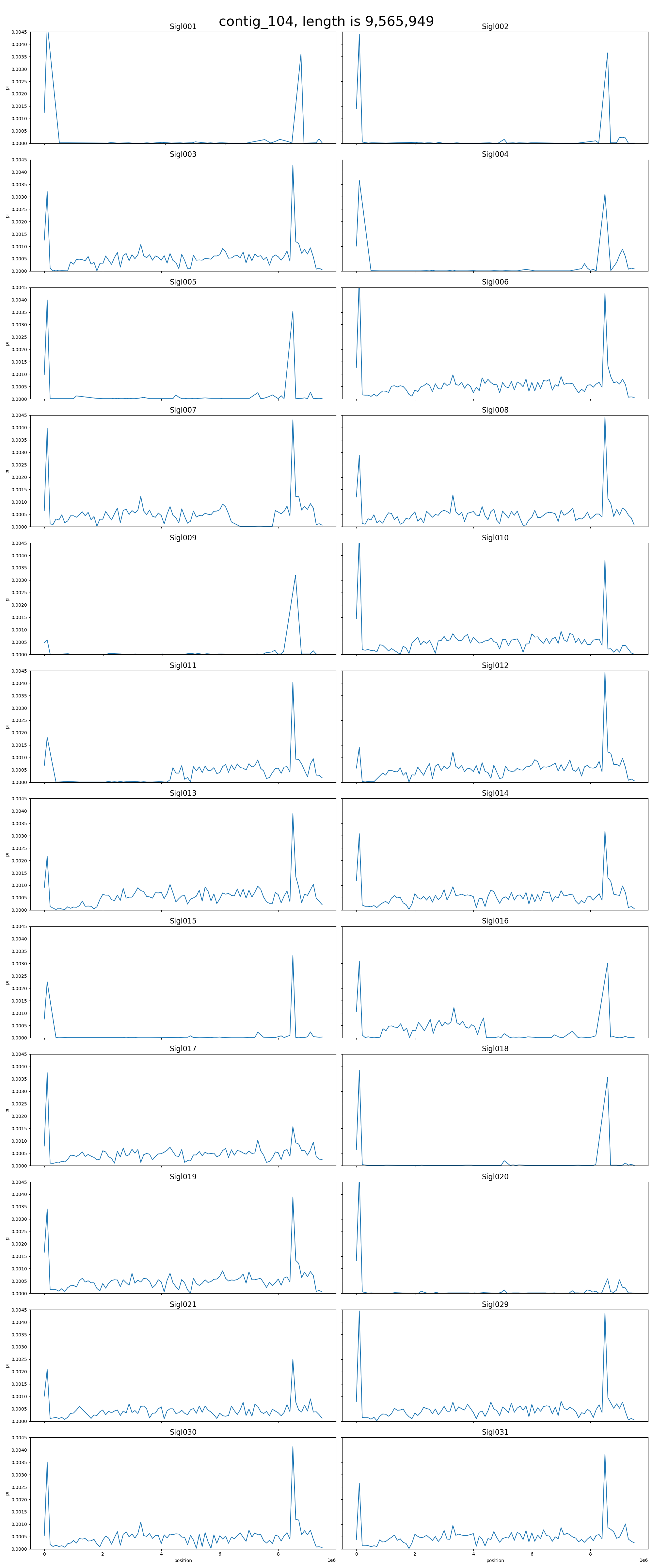

### contig_109_24_pi.png

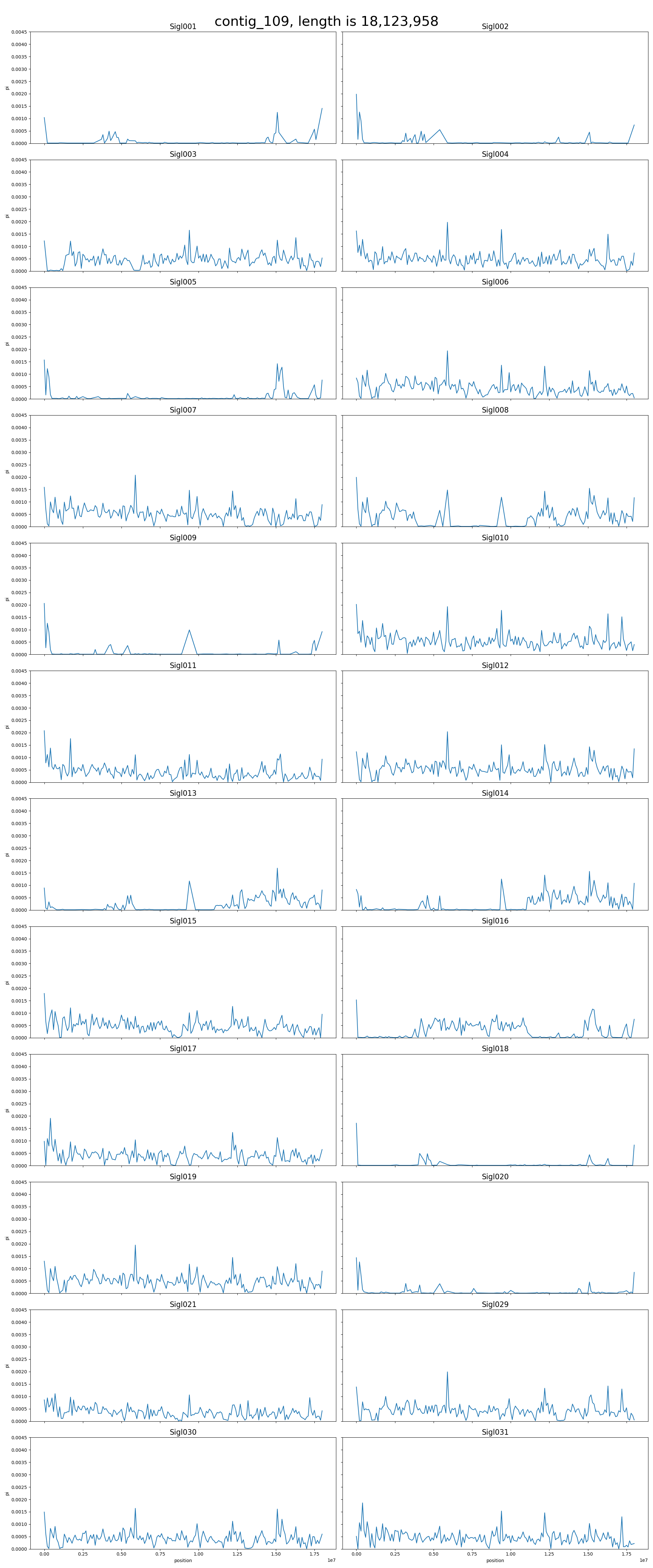

### contig_223_24_pi.png

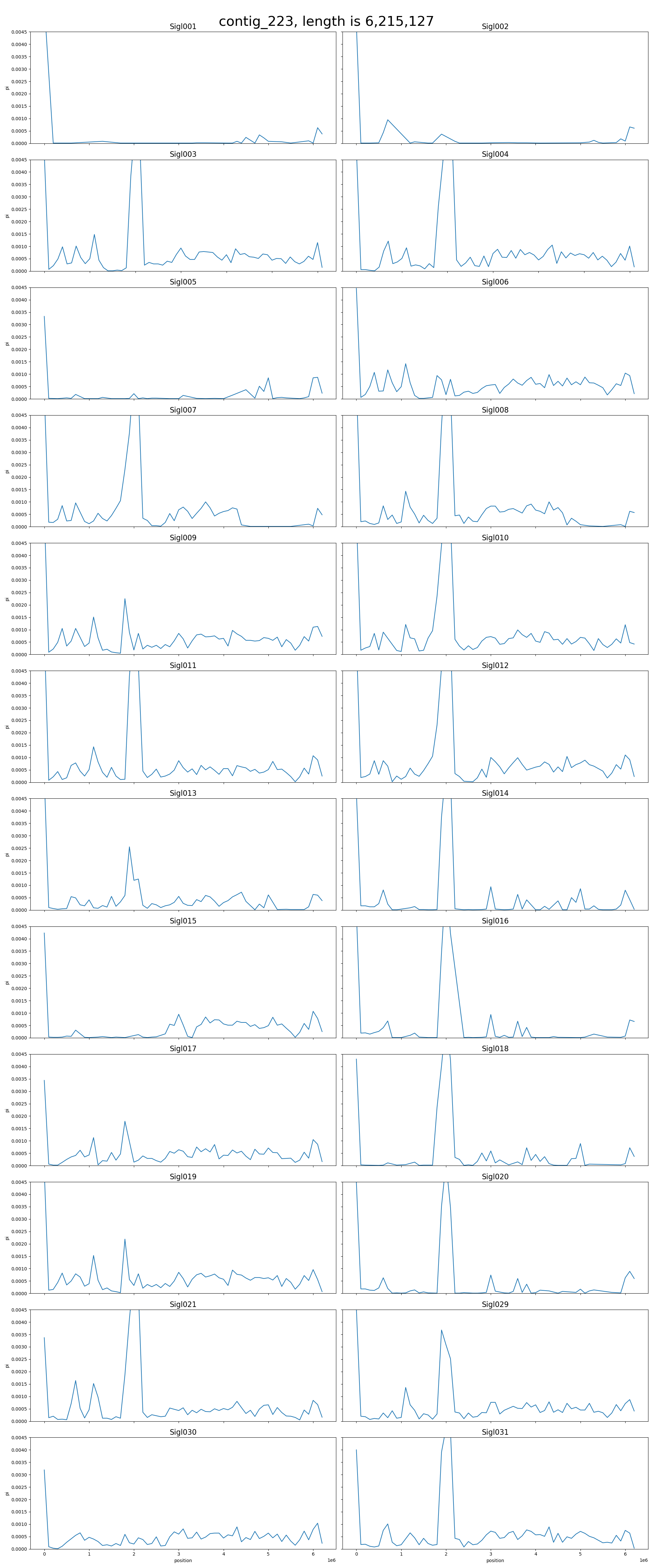

### contig_224_24_pi.png

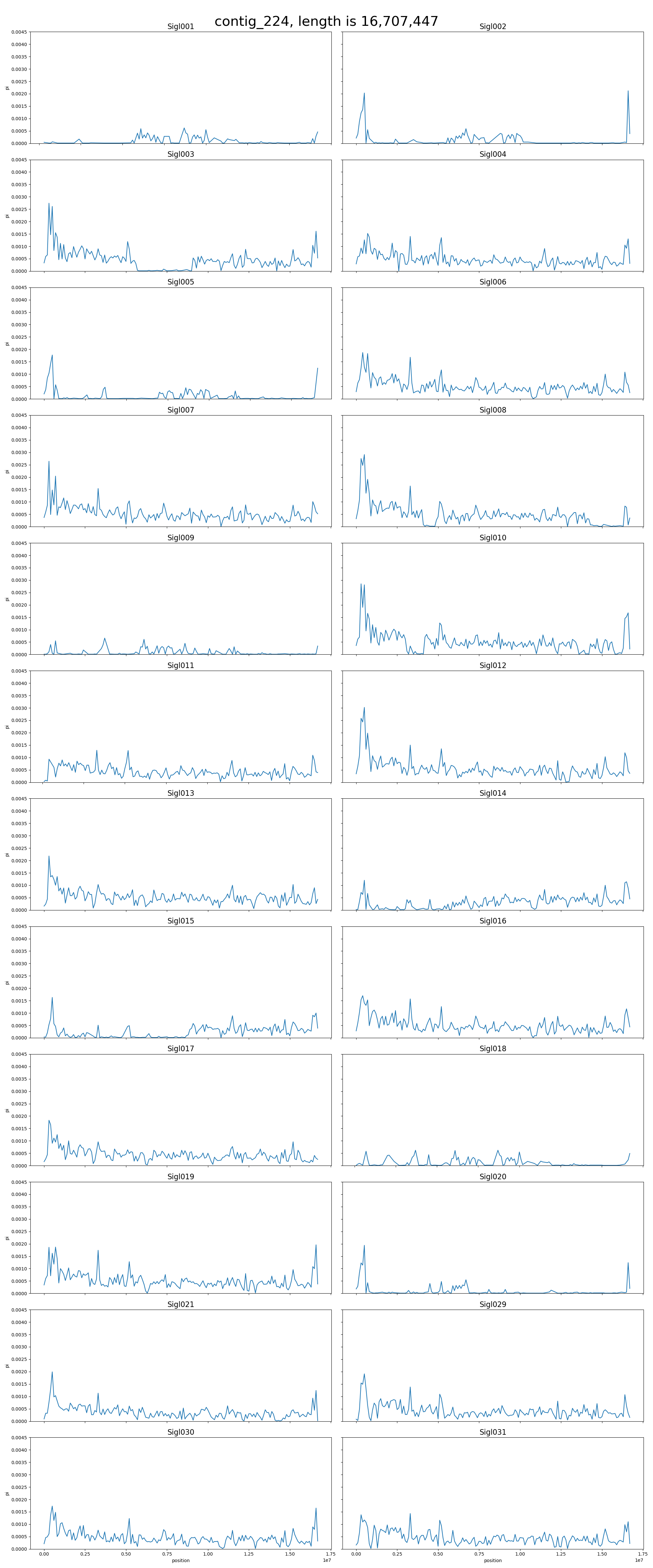

### contig_231_24_pi.png

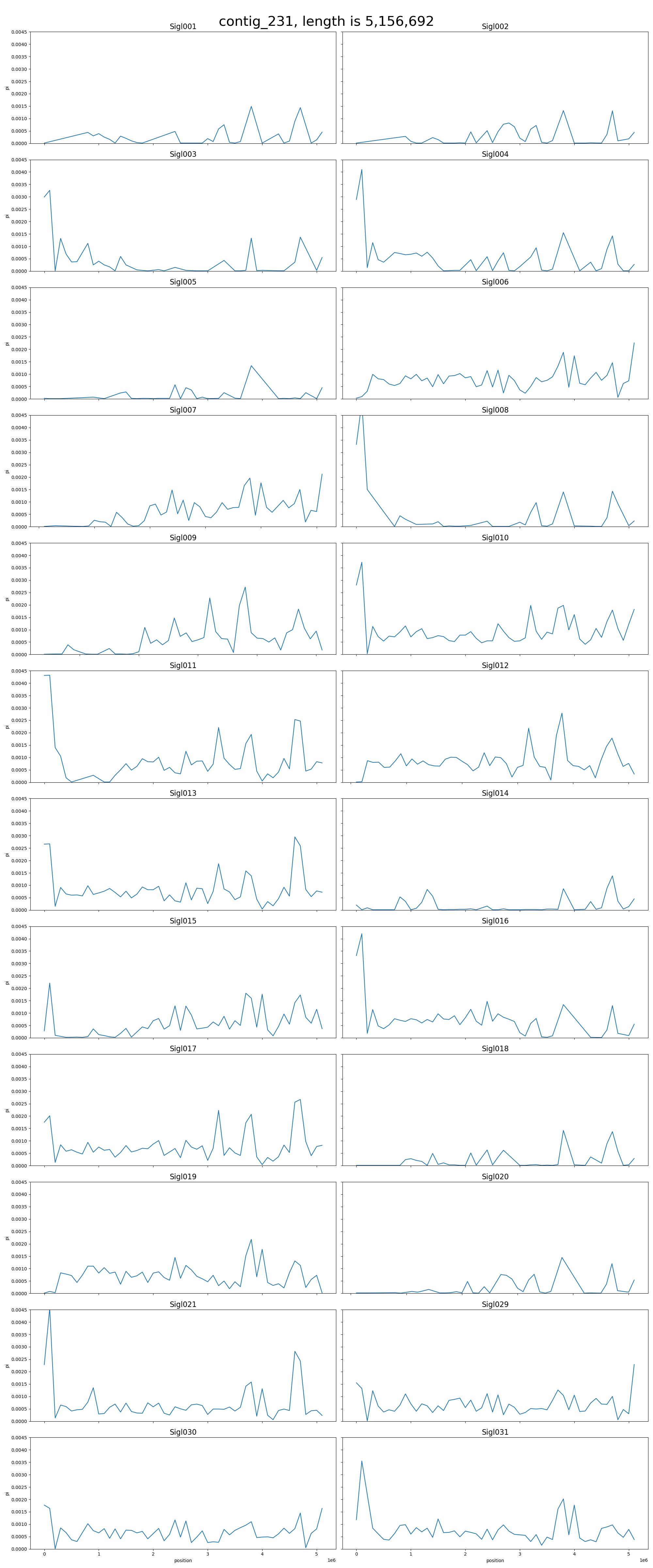

### contig_233_24_pi.png

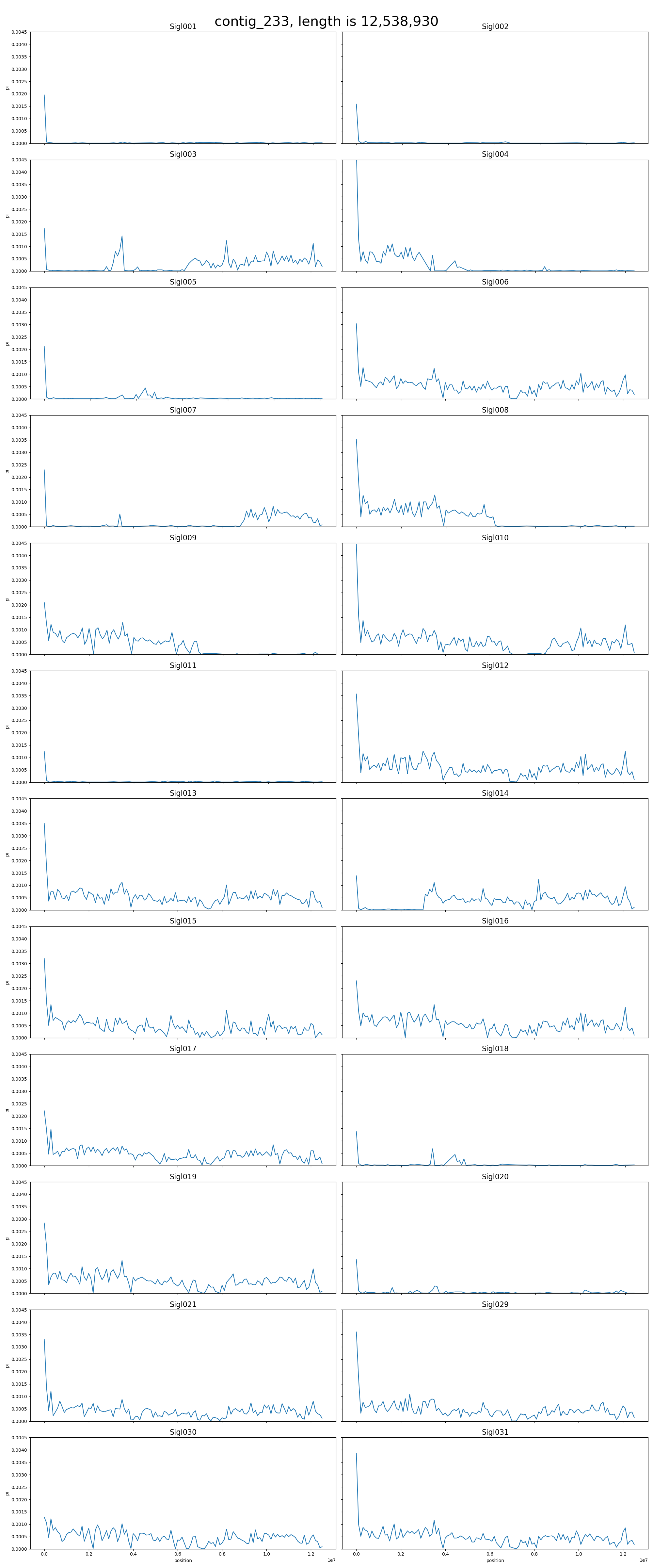

### contig_243_24_pi.png

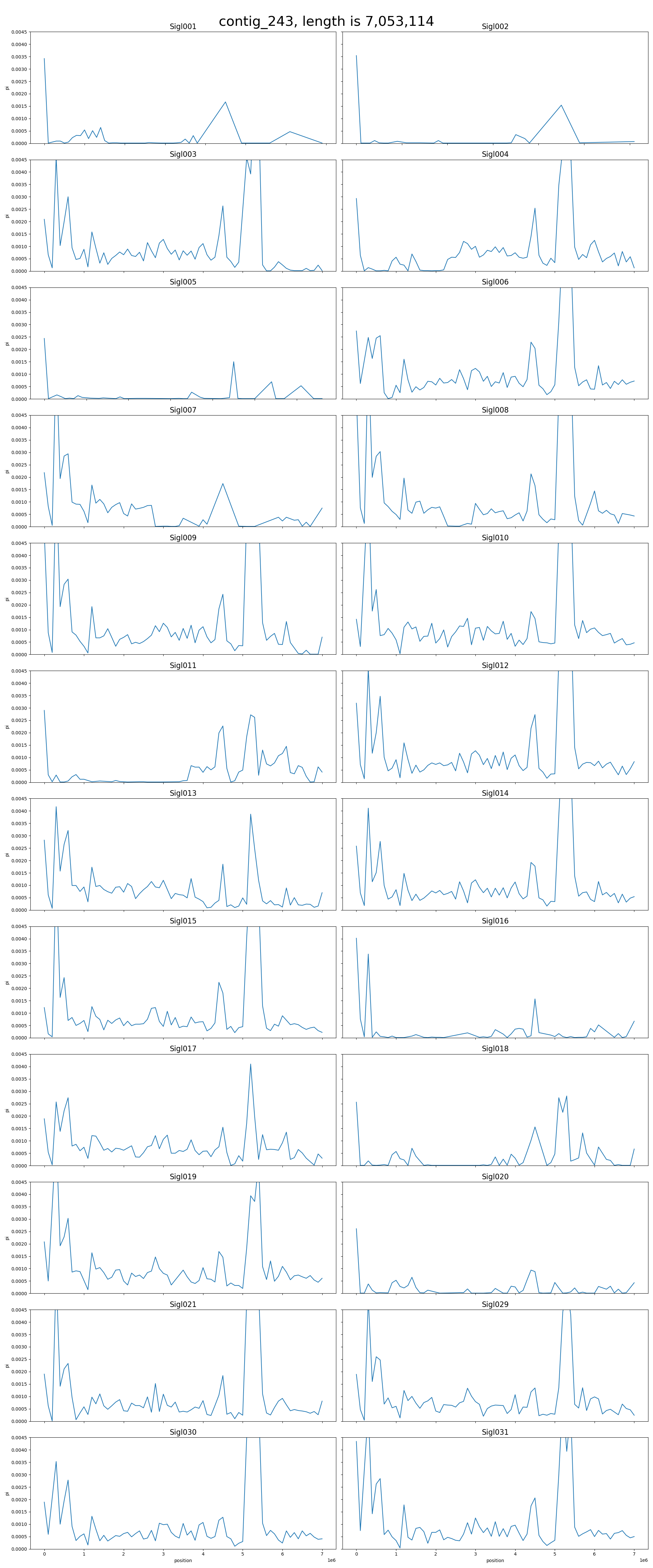

### contig_281_24_pi.png

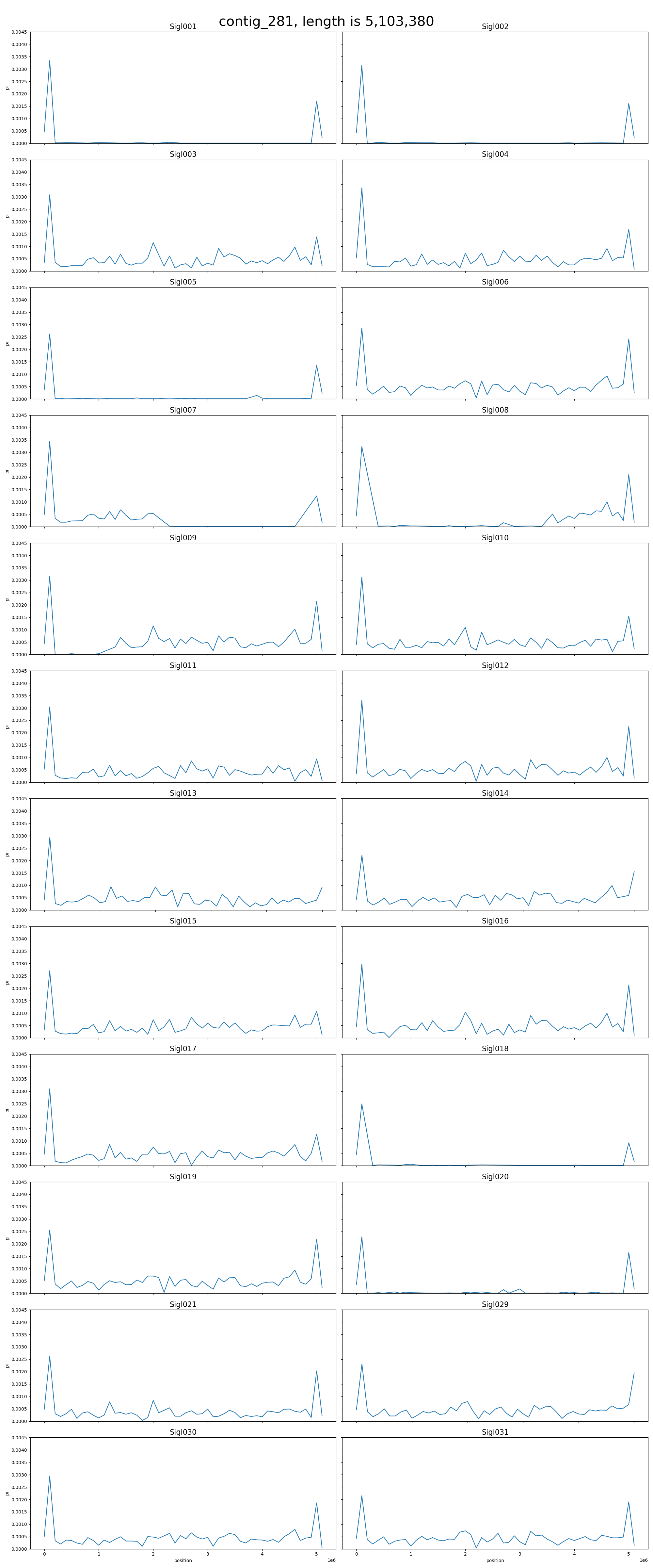

### contig_311_24_pi.png

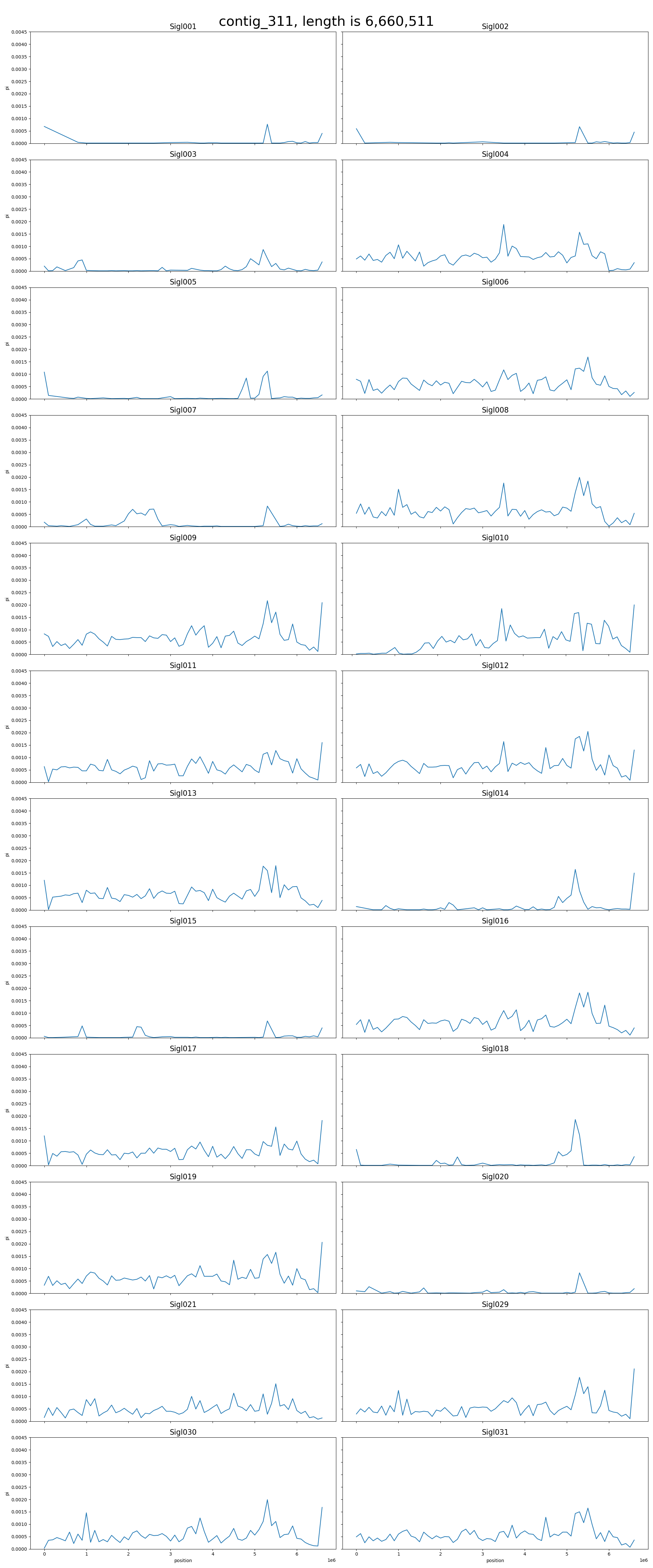

### contig_323_24_pi.png

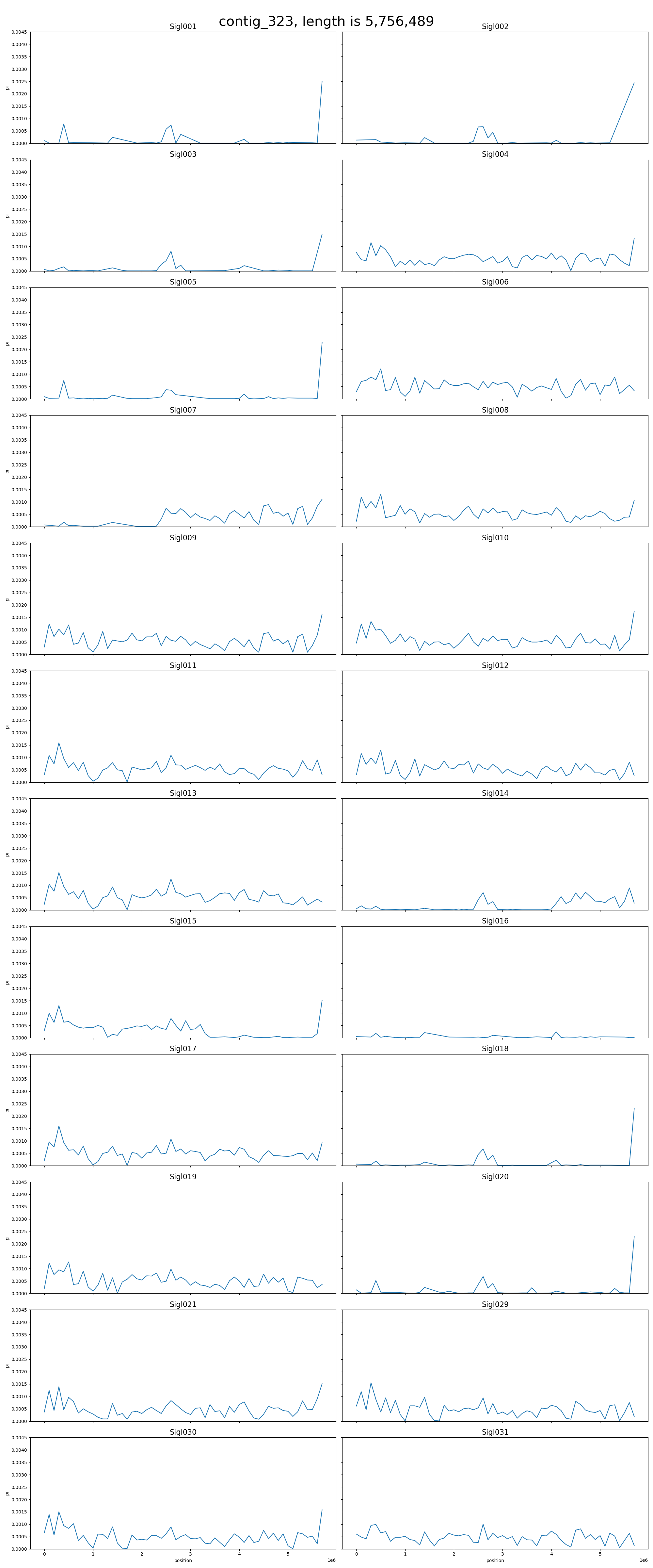

### contig_324_24_pi.png

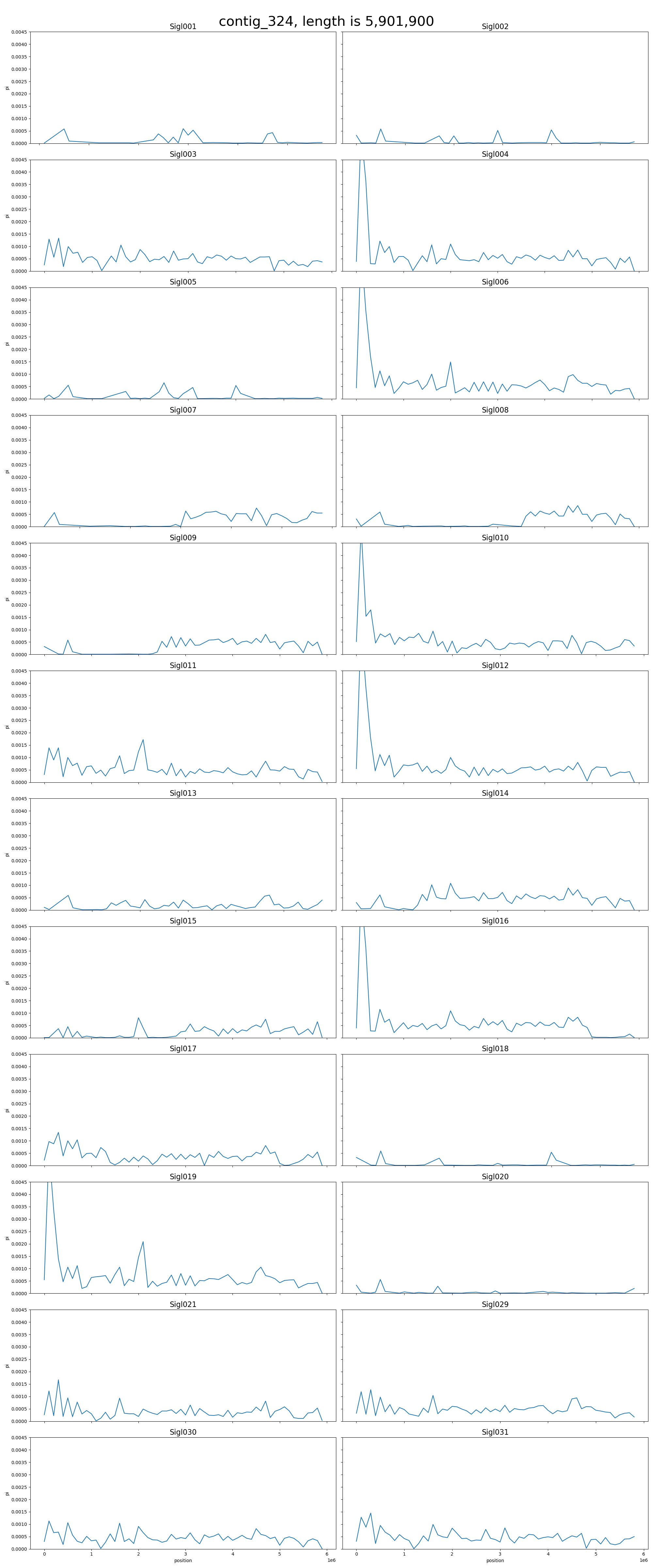

### contig_329_24_pi.png

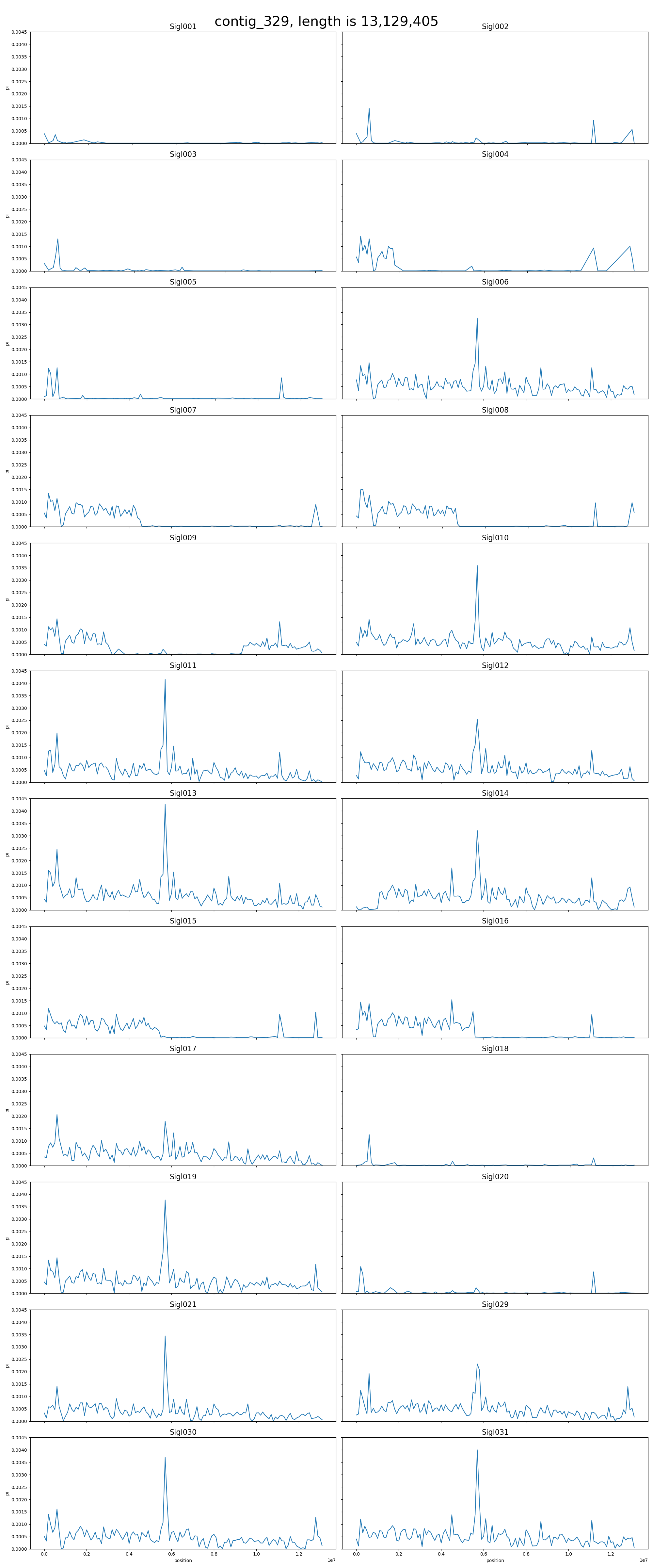

### contig_337_24_pi.png

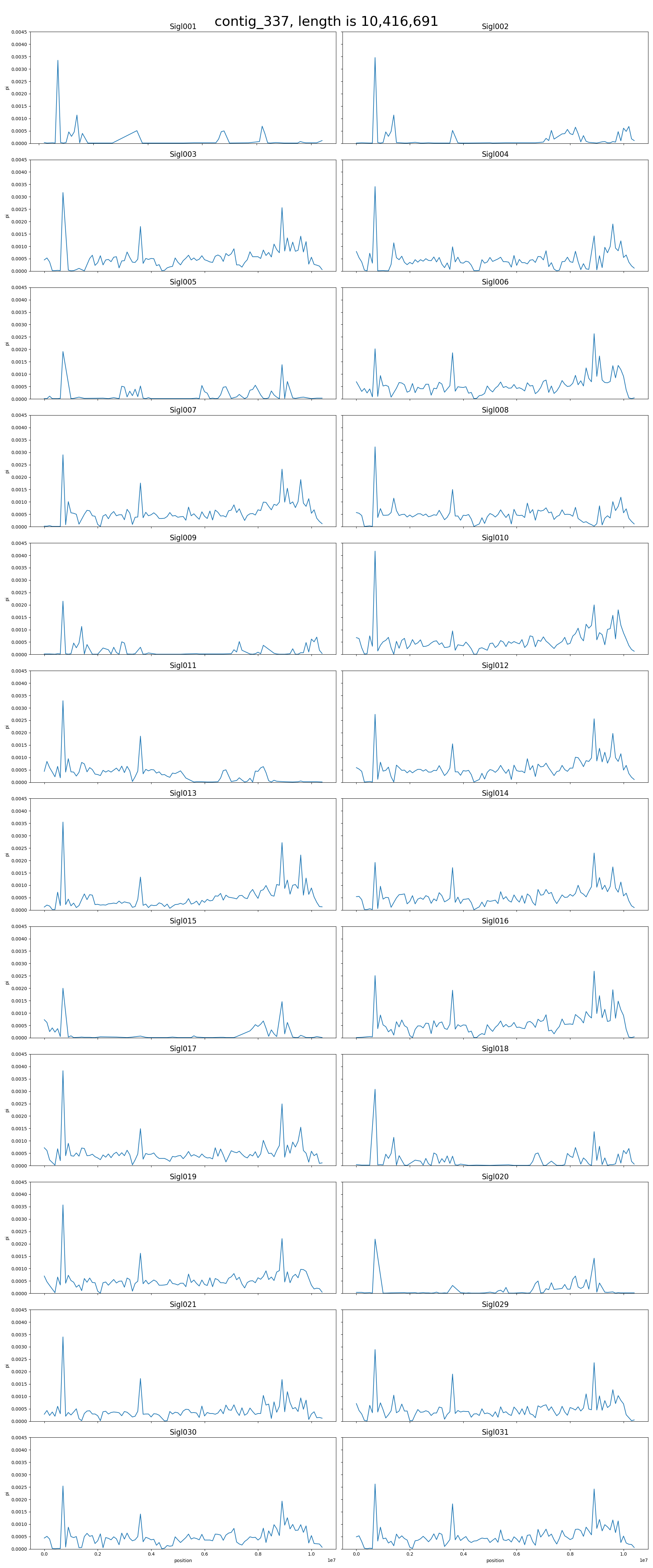

### contig_347_24_pi.png

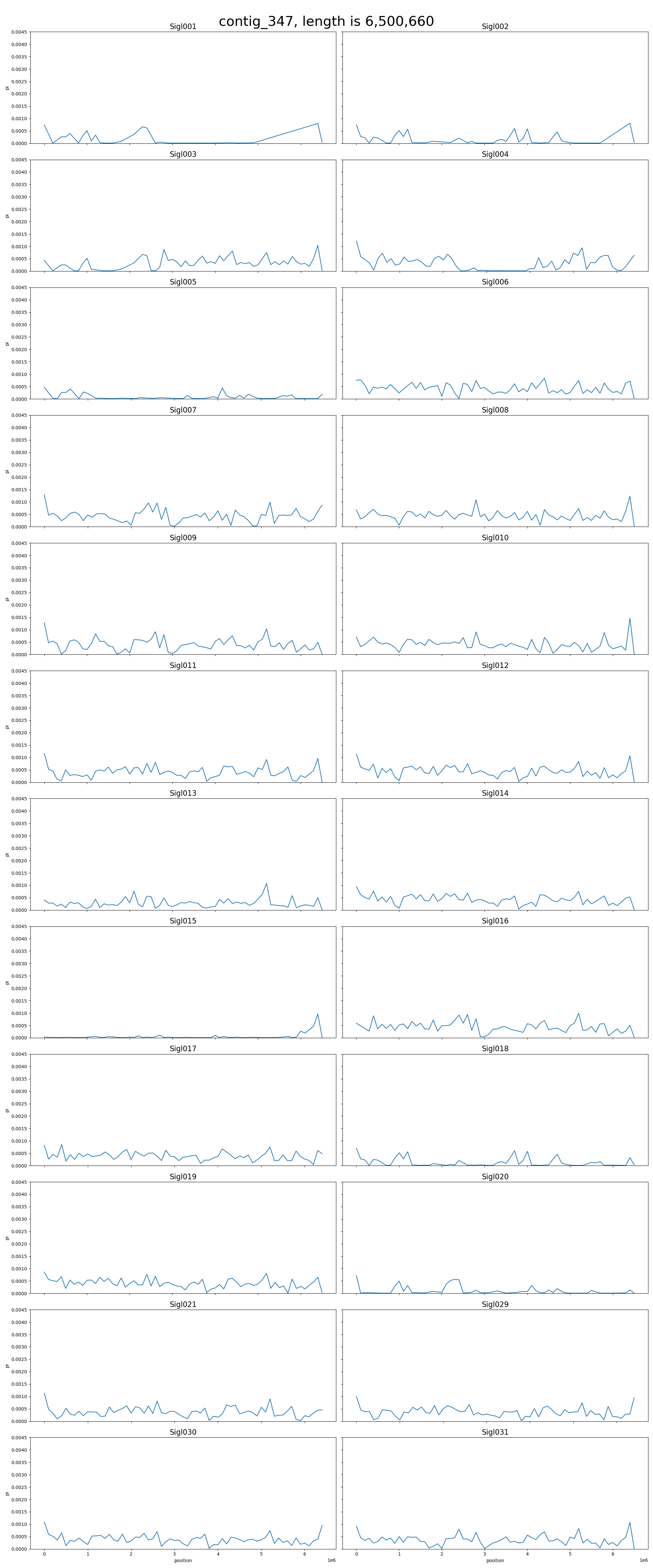

### contig_386_24_pi.png

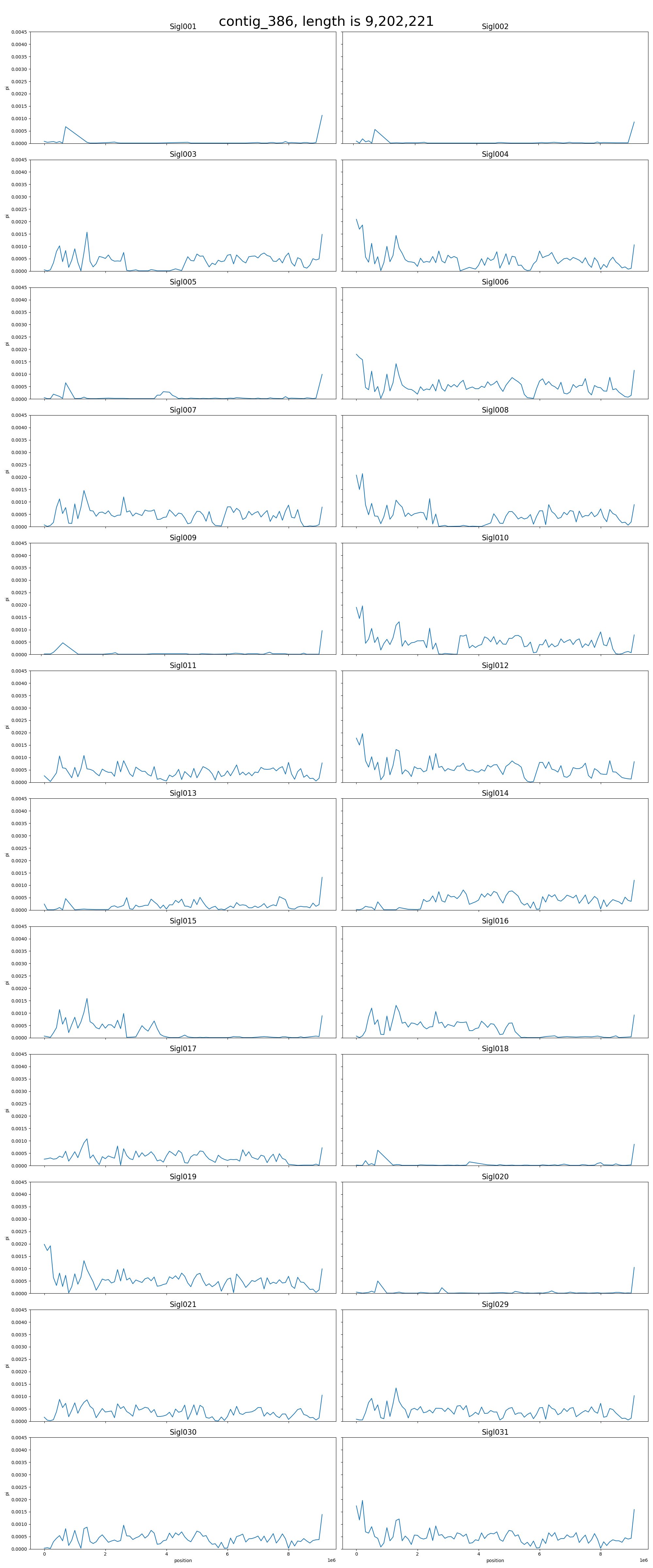

### contig_389_24_pi.png

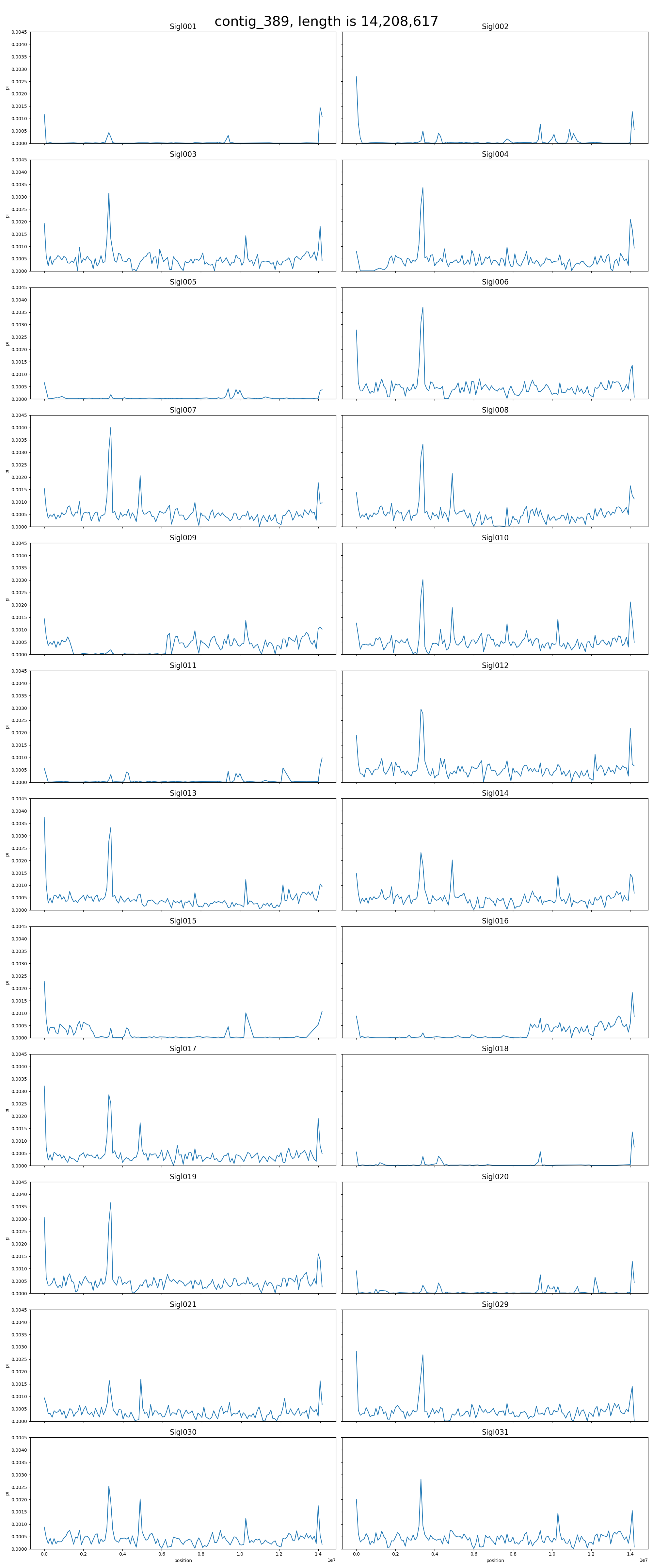

### contig_419_24_pi.png

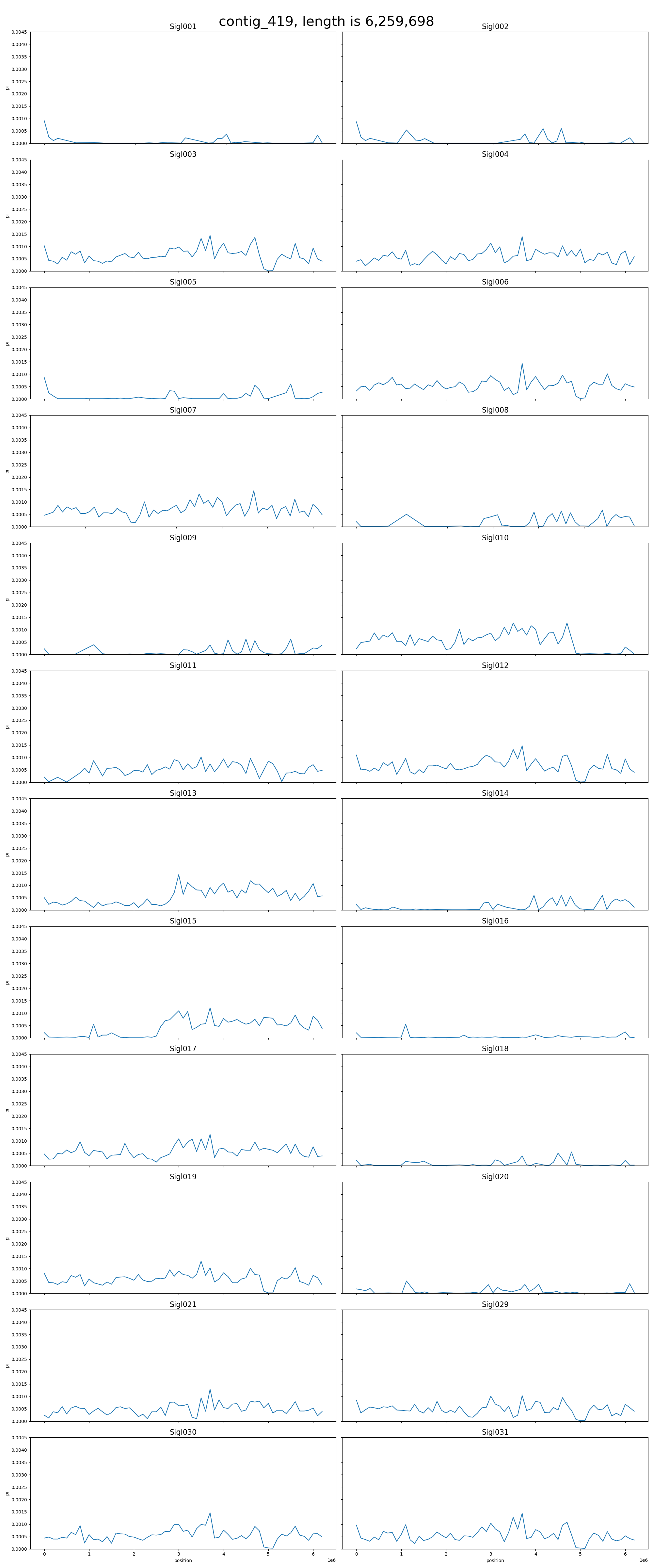

### contig_436_24_pi.png

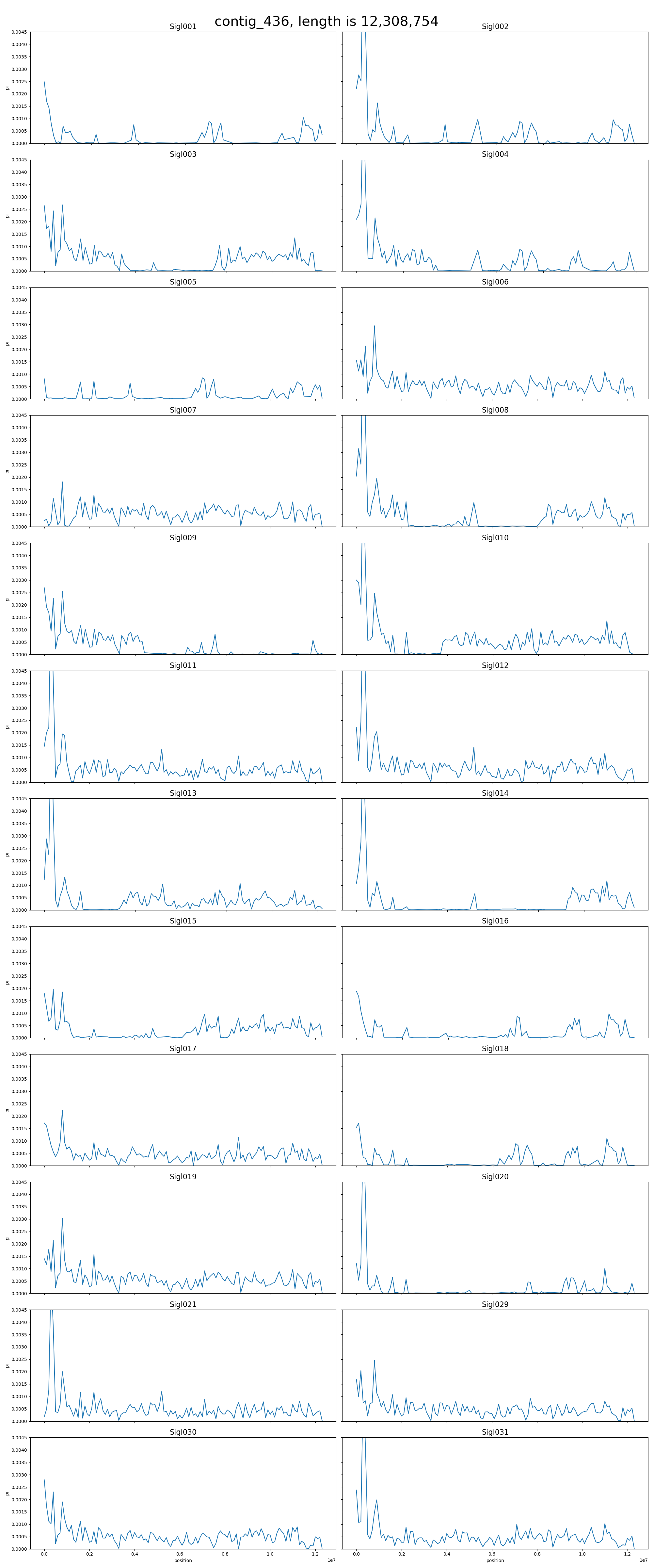

### contig_453_24_pi.png

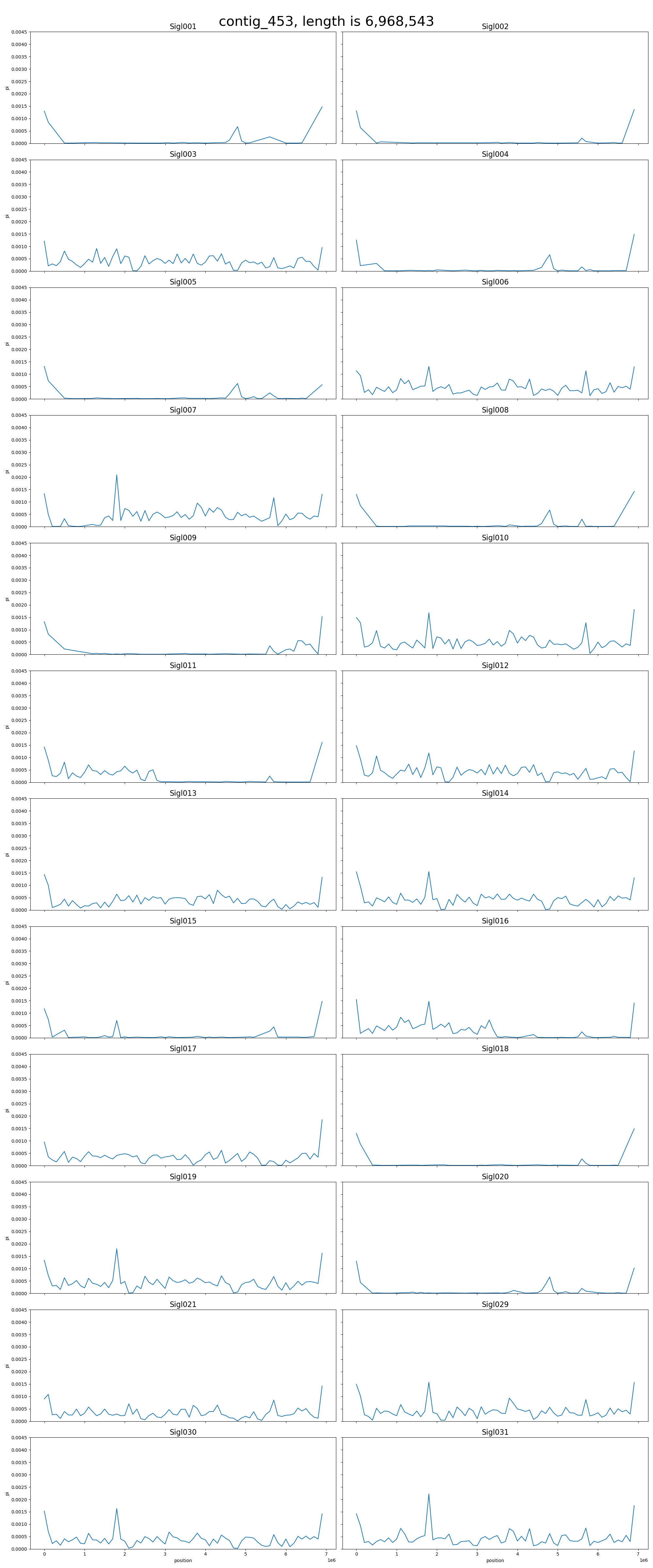

### contig_481_24_pi.png

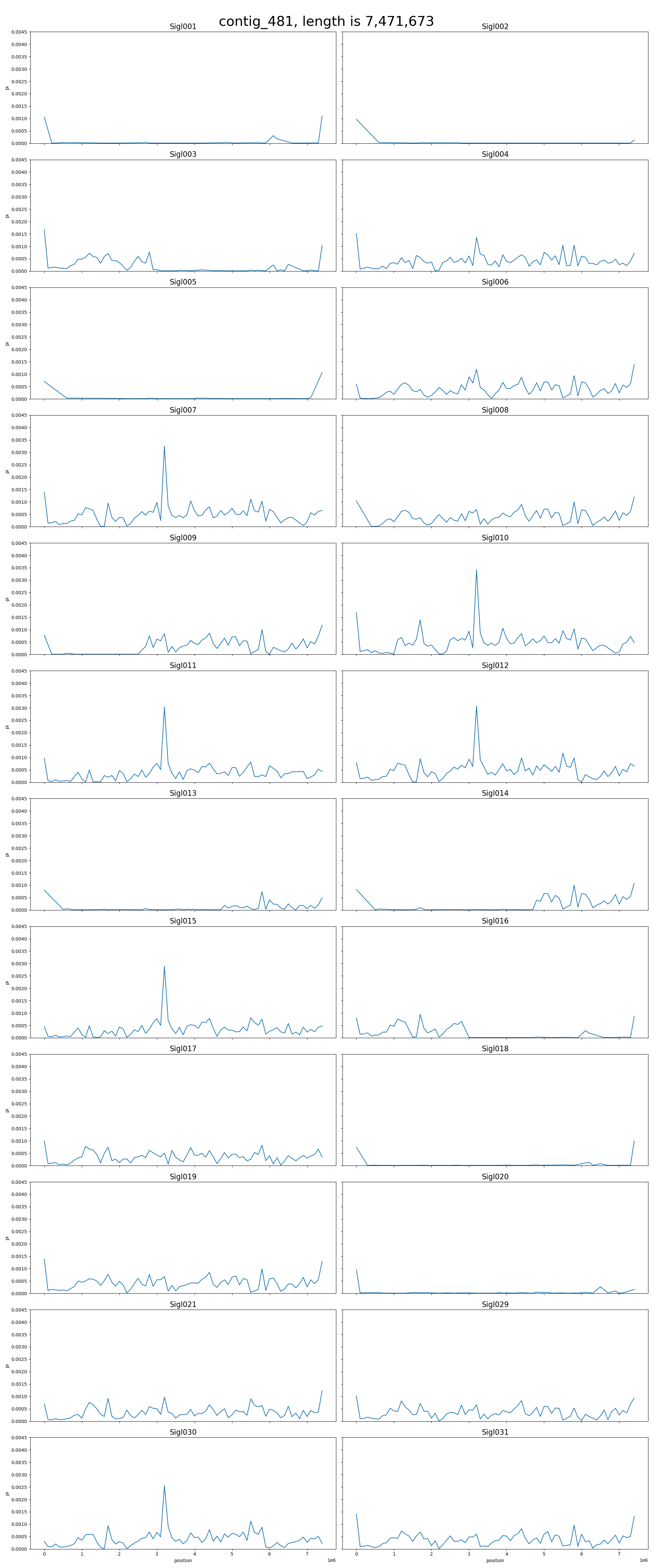

### contig_527_24_pi.png

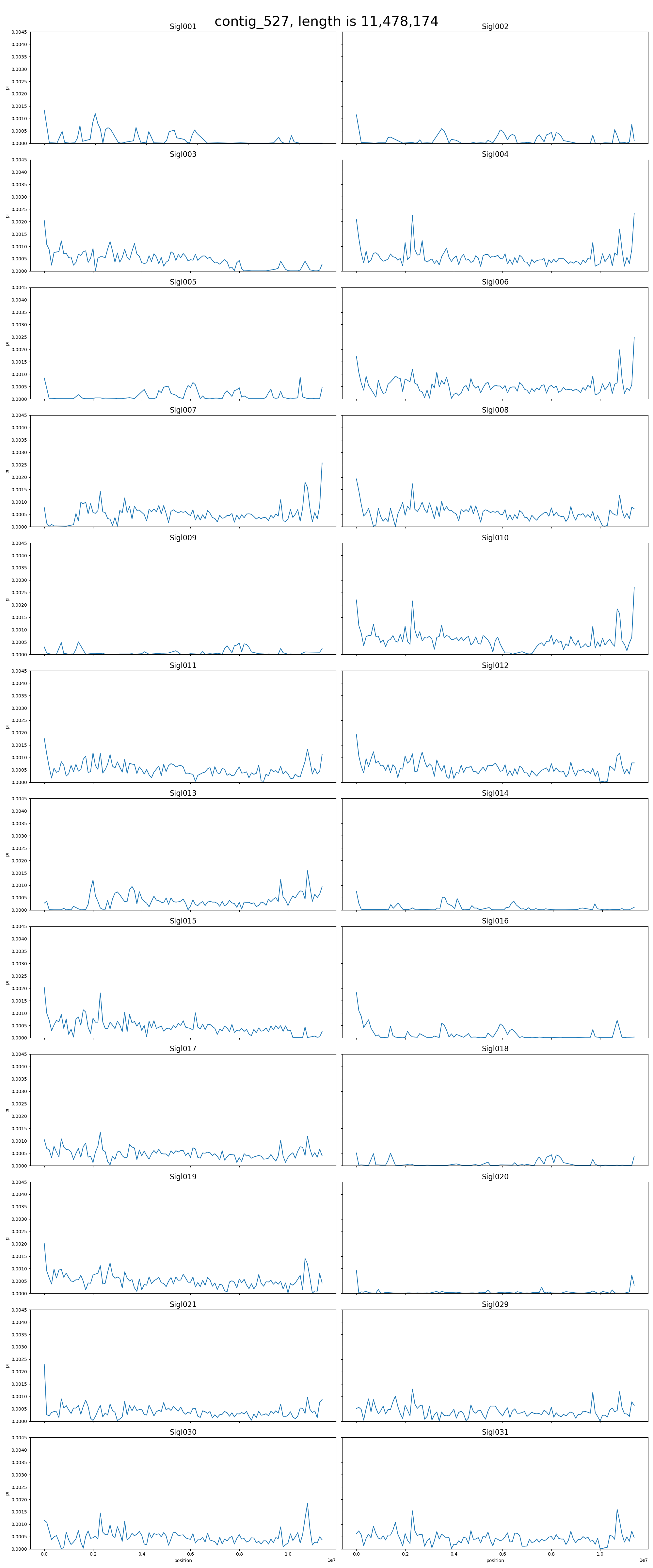

### contig_528_24_pi.png

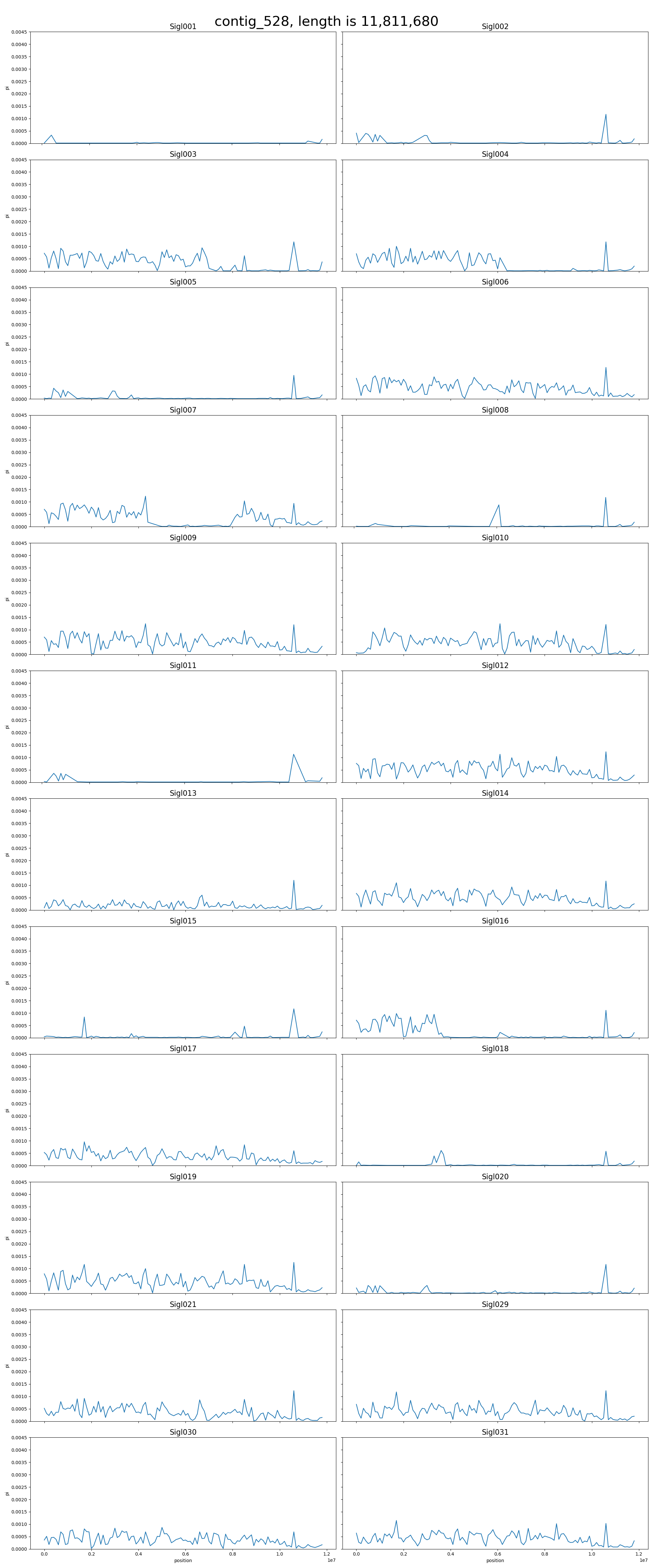

### contig_551_24_pi.png

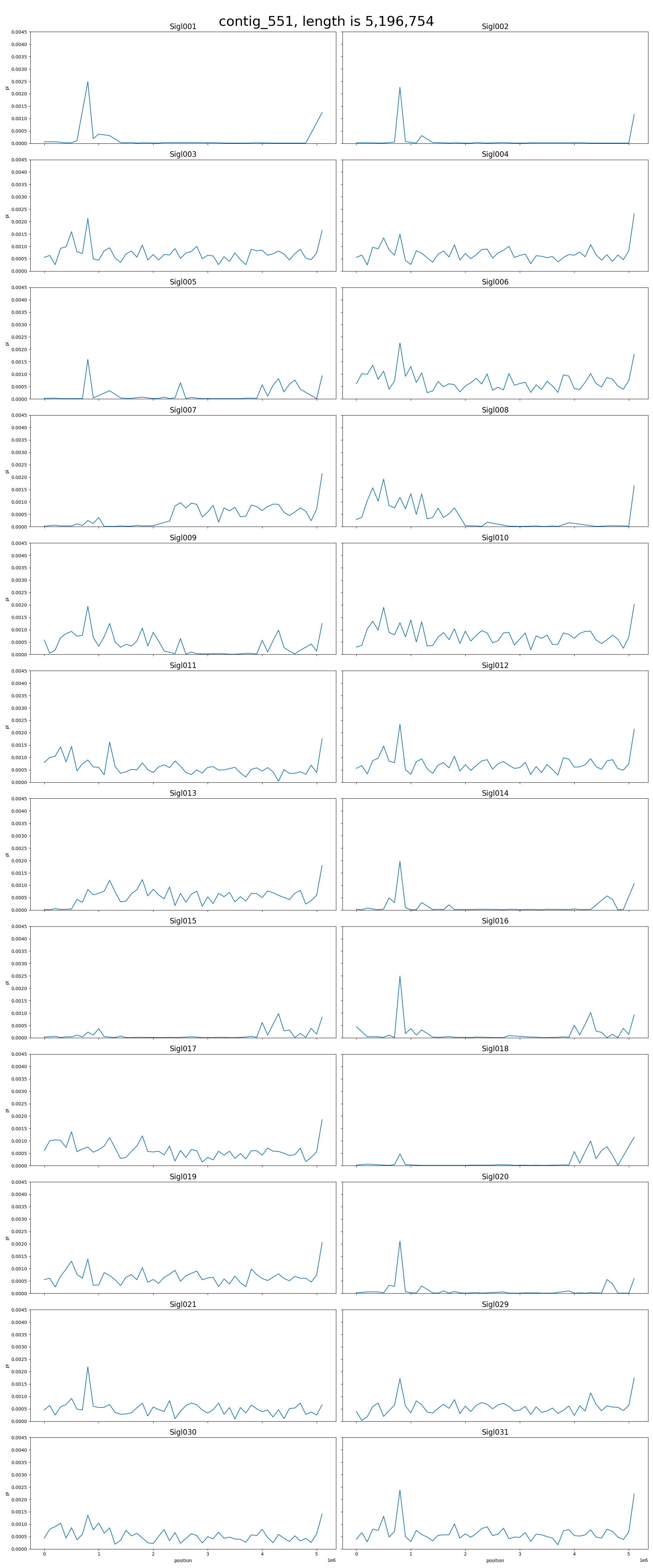

### contig_554_24_pi.png

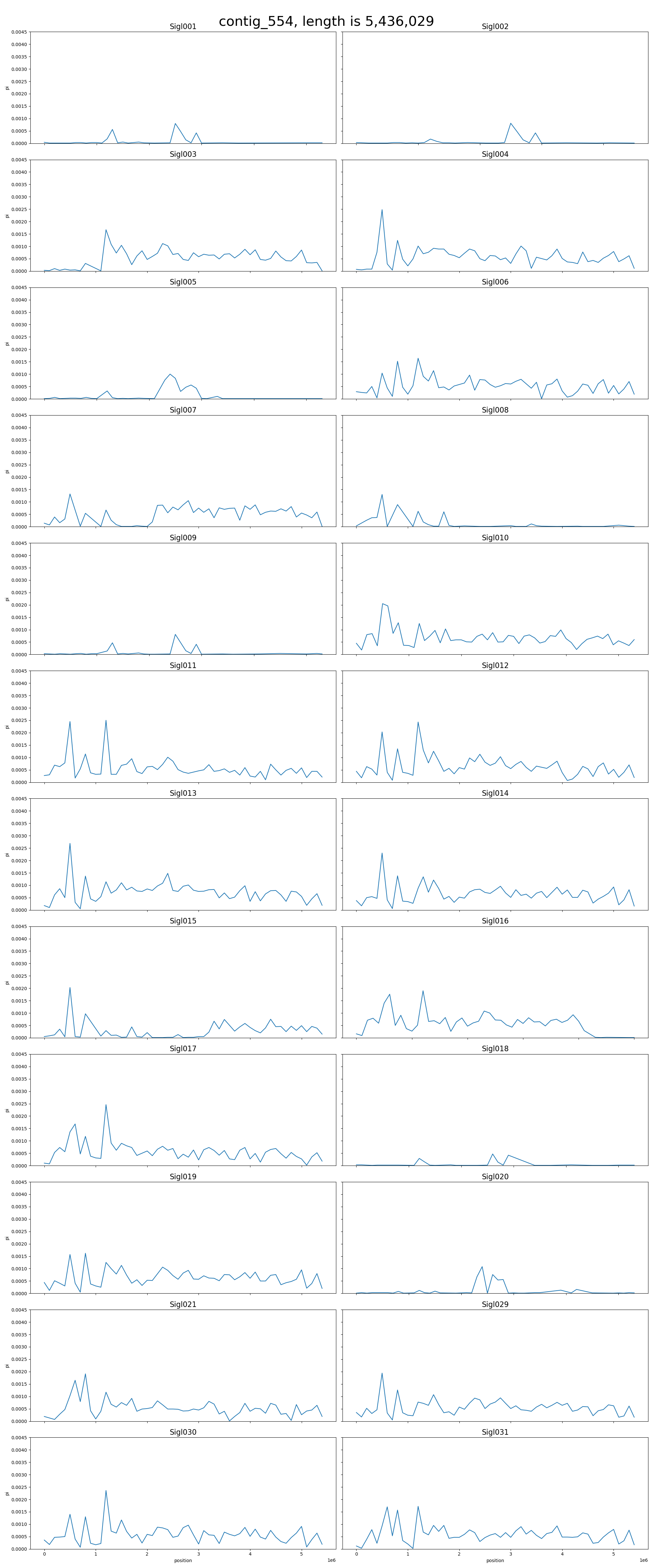

### contig_564_24_pi.png

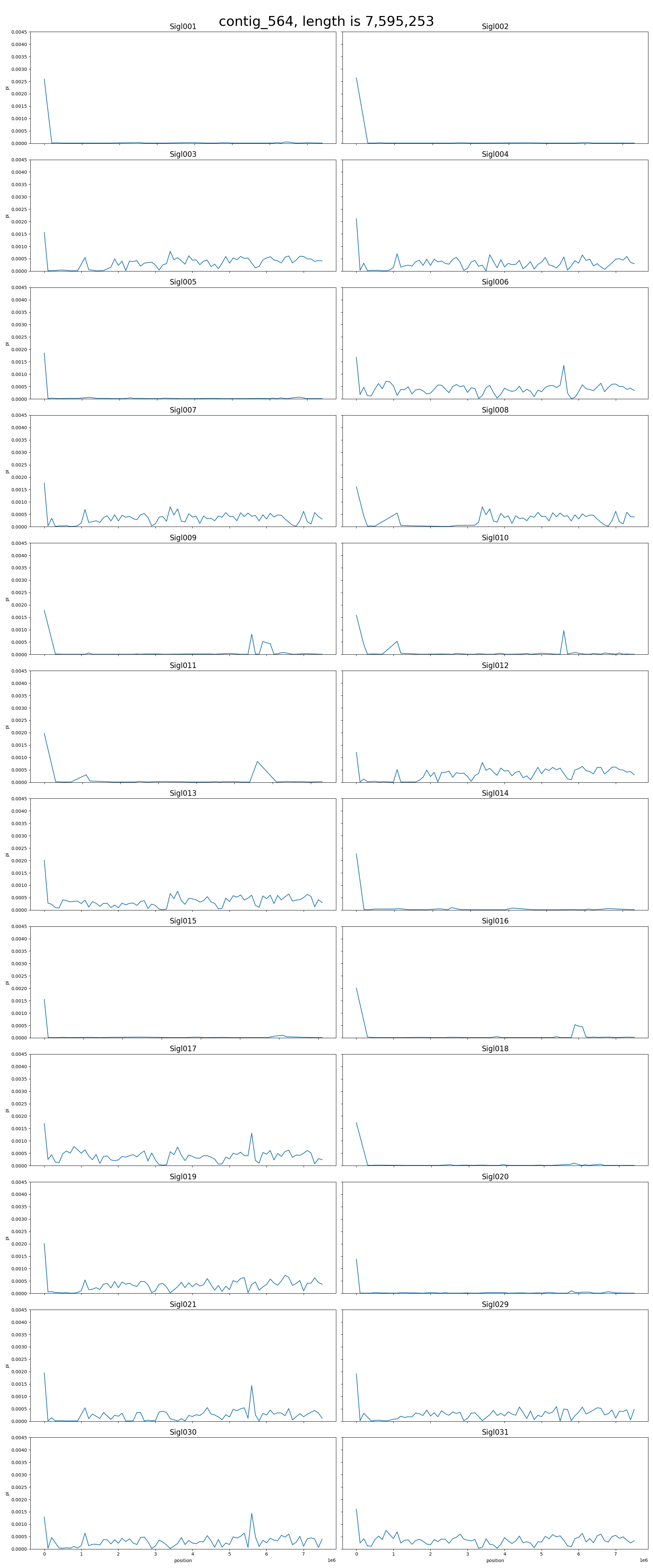

### contig_565_24_pi.png

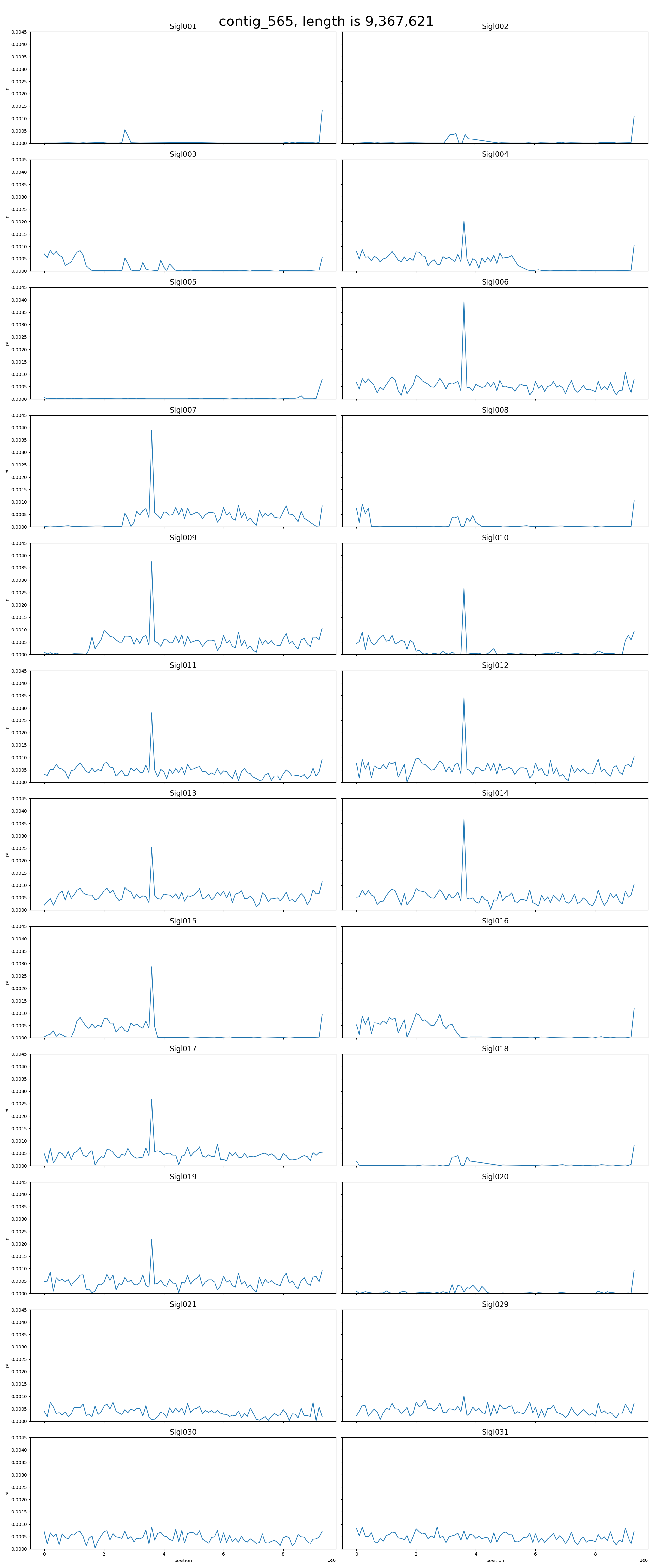

### contig_582_24_pi.png

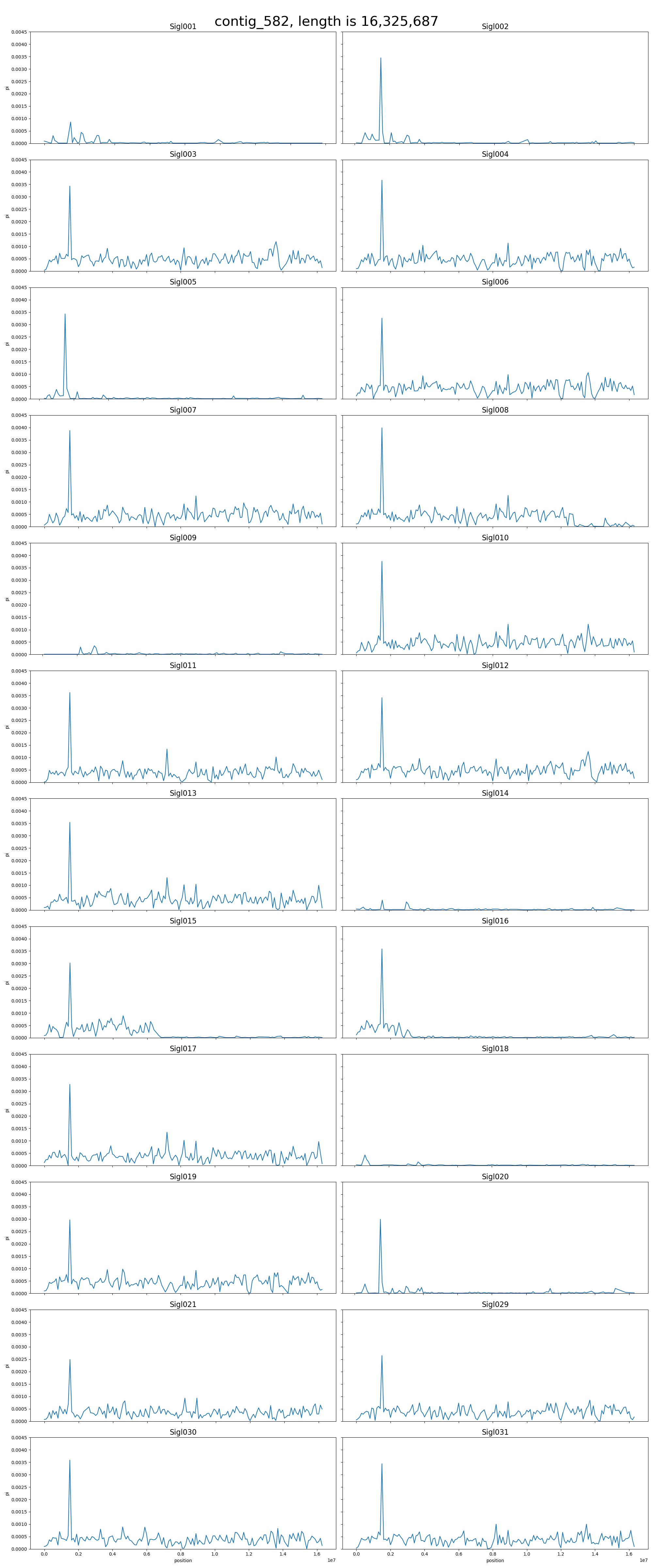

### contig_583_24_pi.png

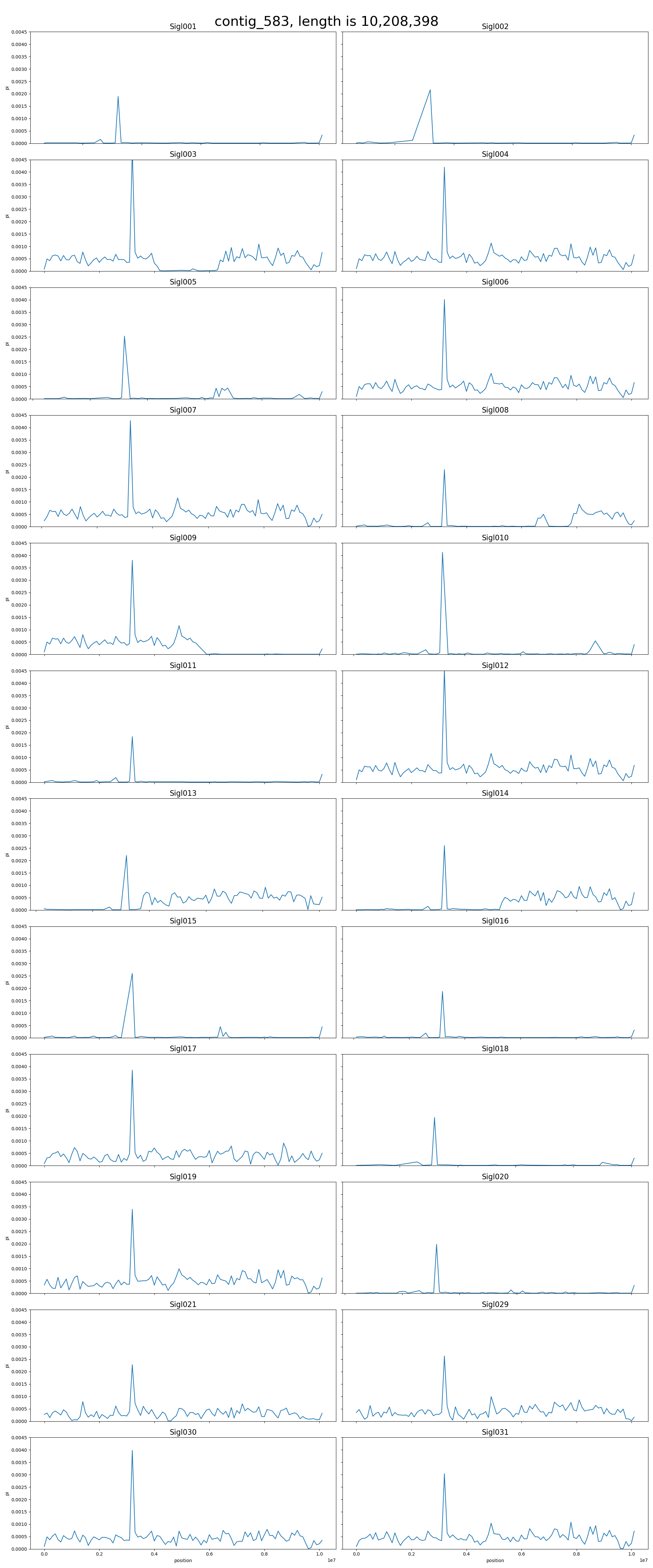

### contig_585_24_pi.png

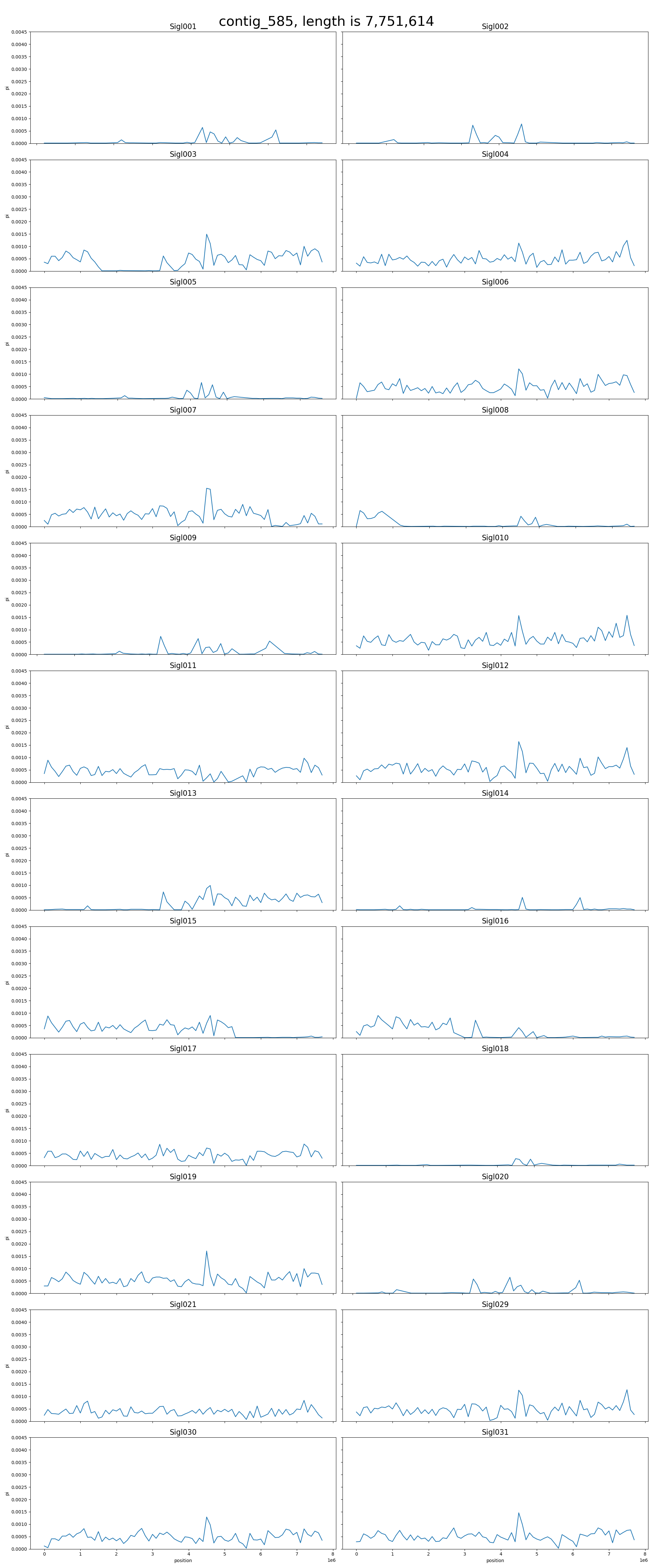

### contig_591_24_pi.png

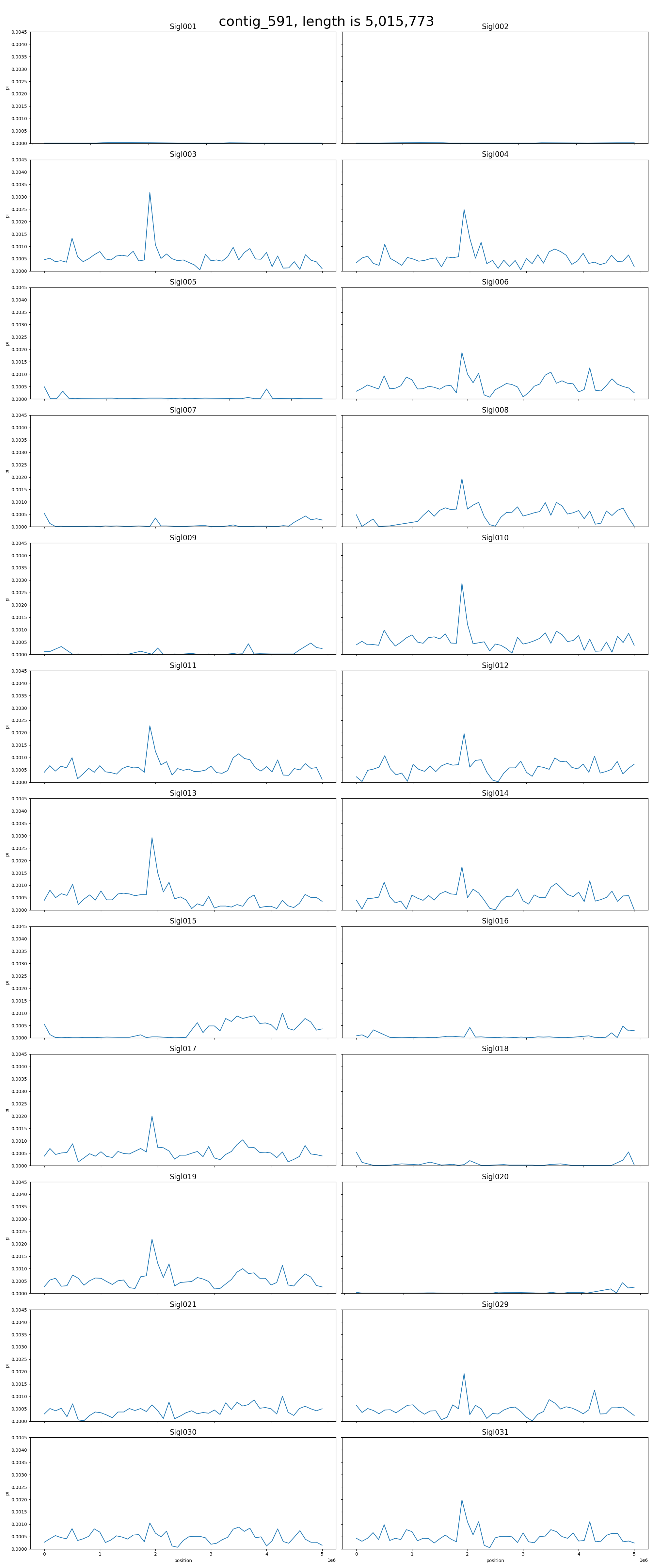

### contig_600_24_pi.png

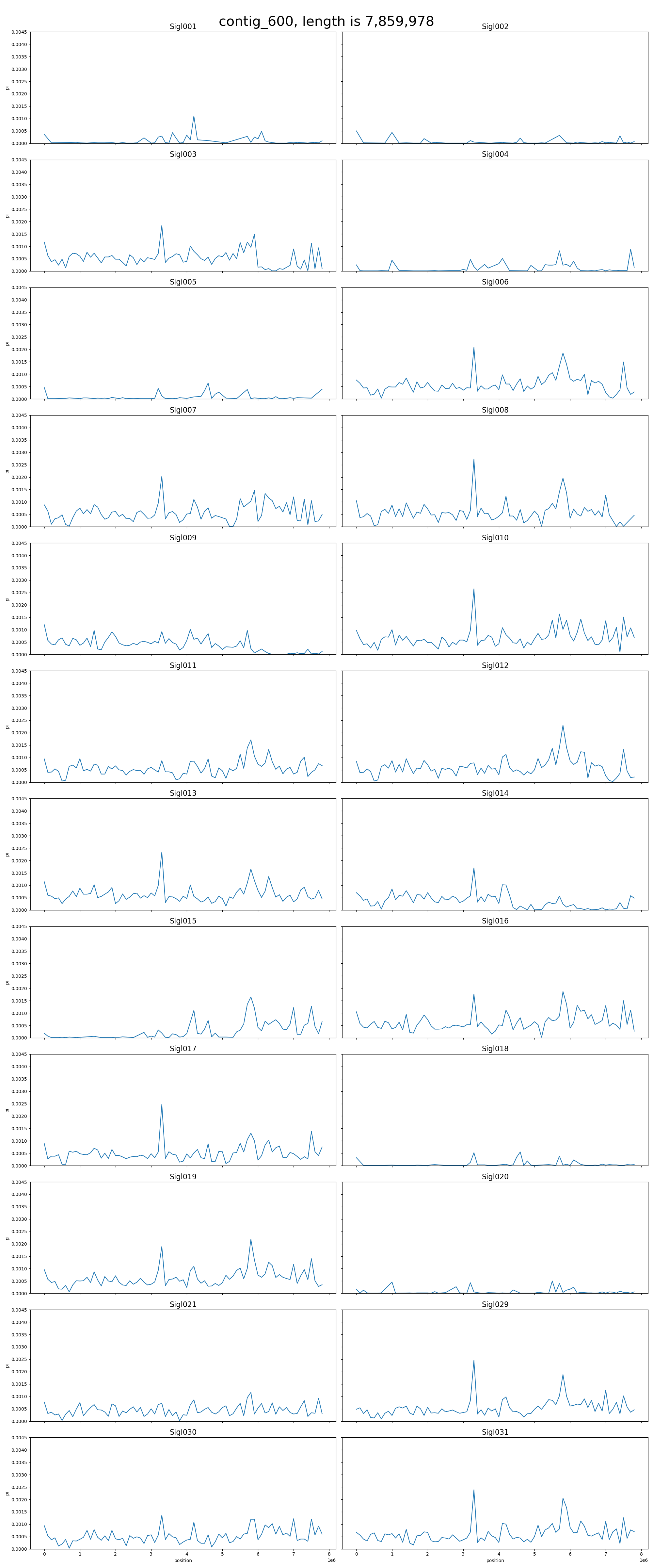

### contig_623_24_pi.png

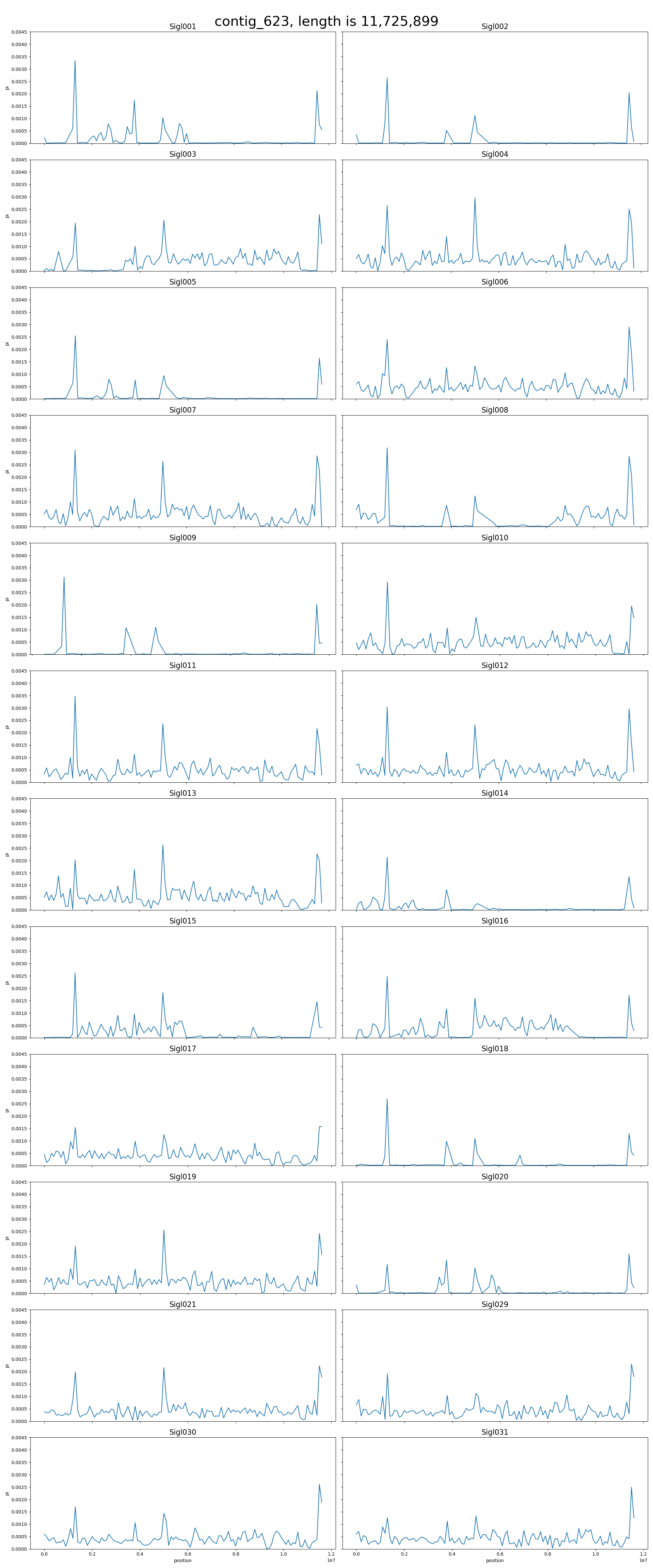

### contig_634_24_pi.png

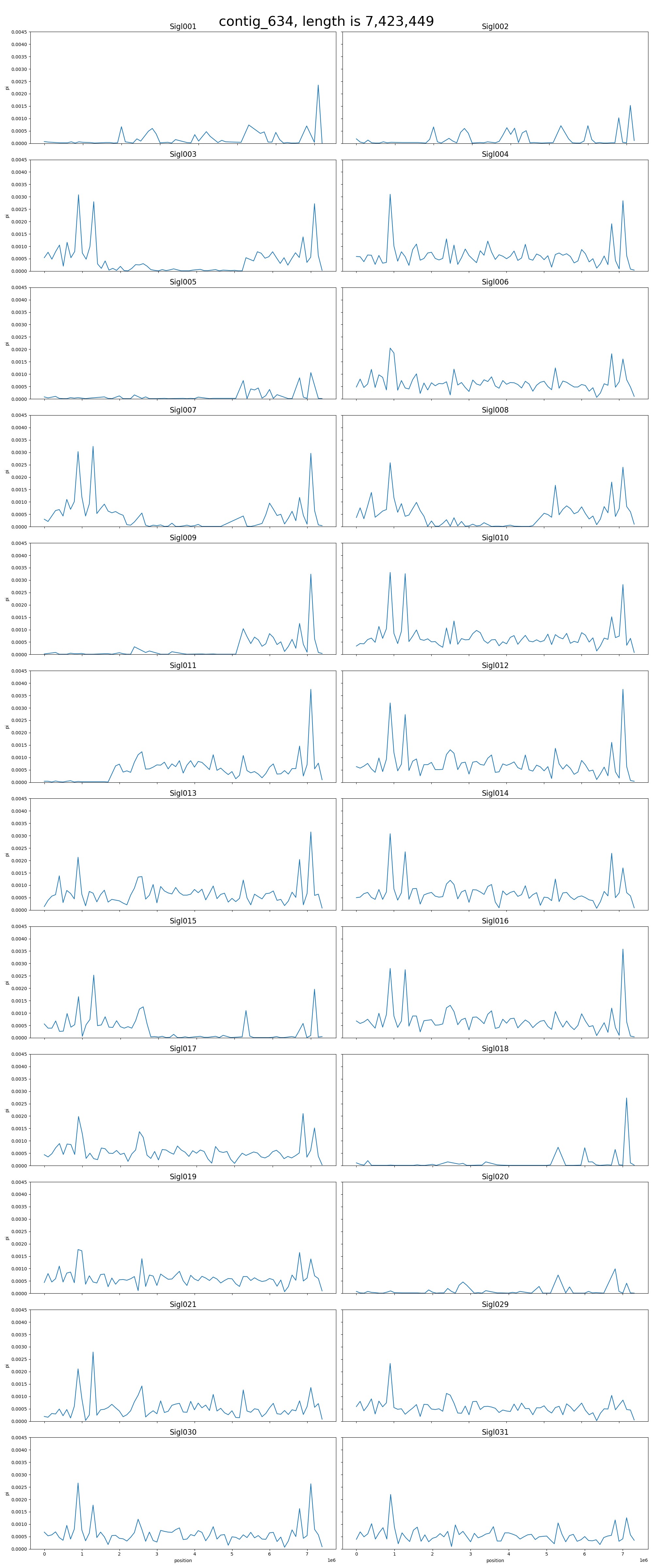

### contig_791_24_pi.png

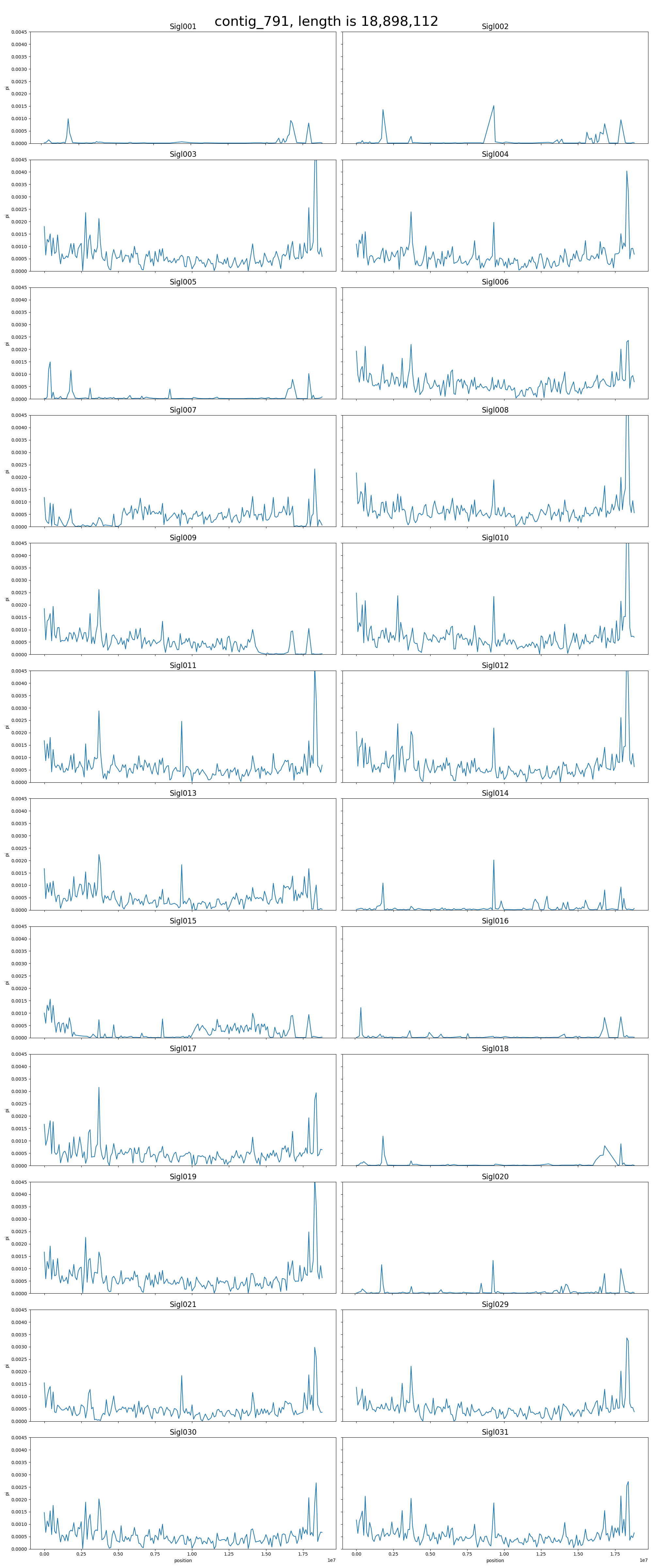

### contig_821_24_pi.png

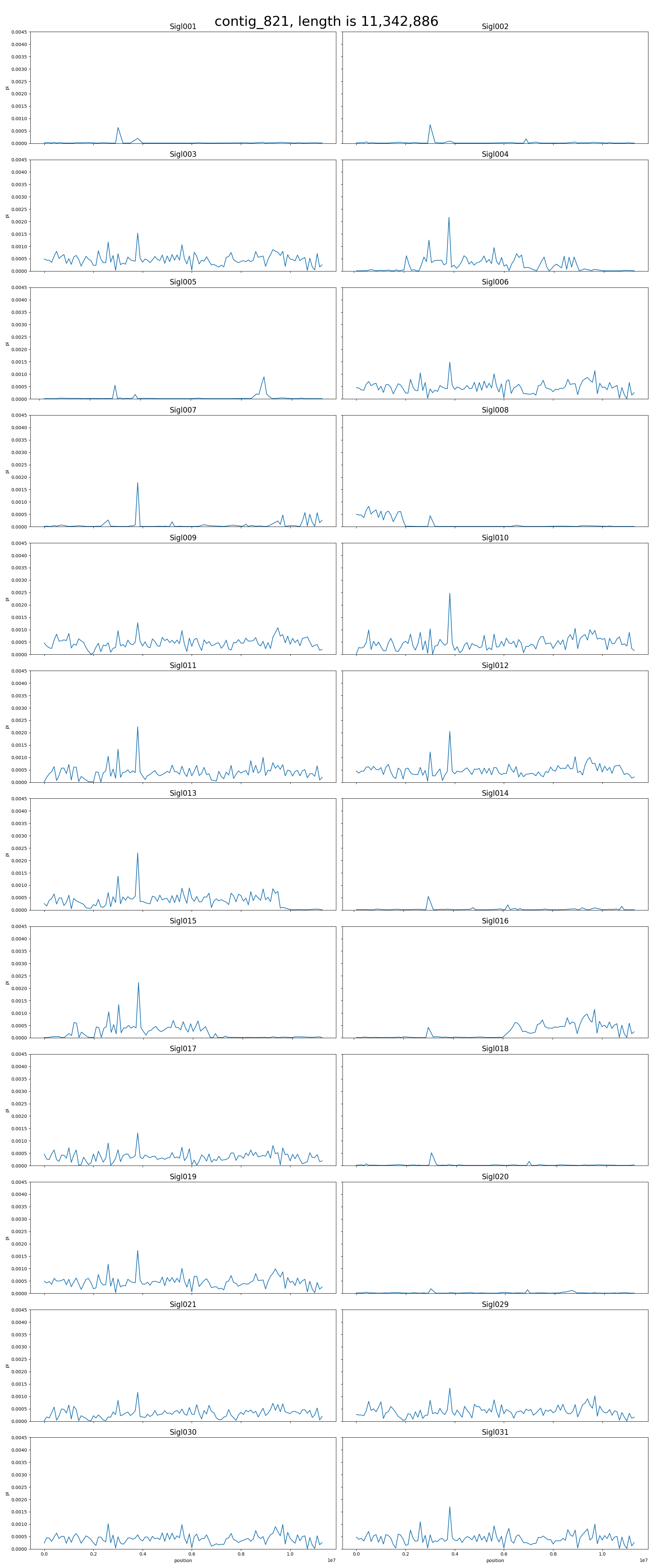

### contig_873_24_pi.png

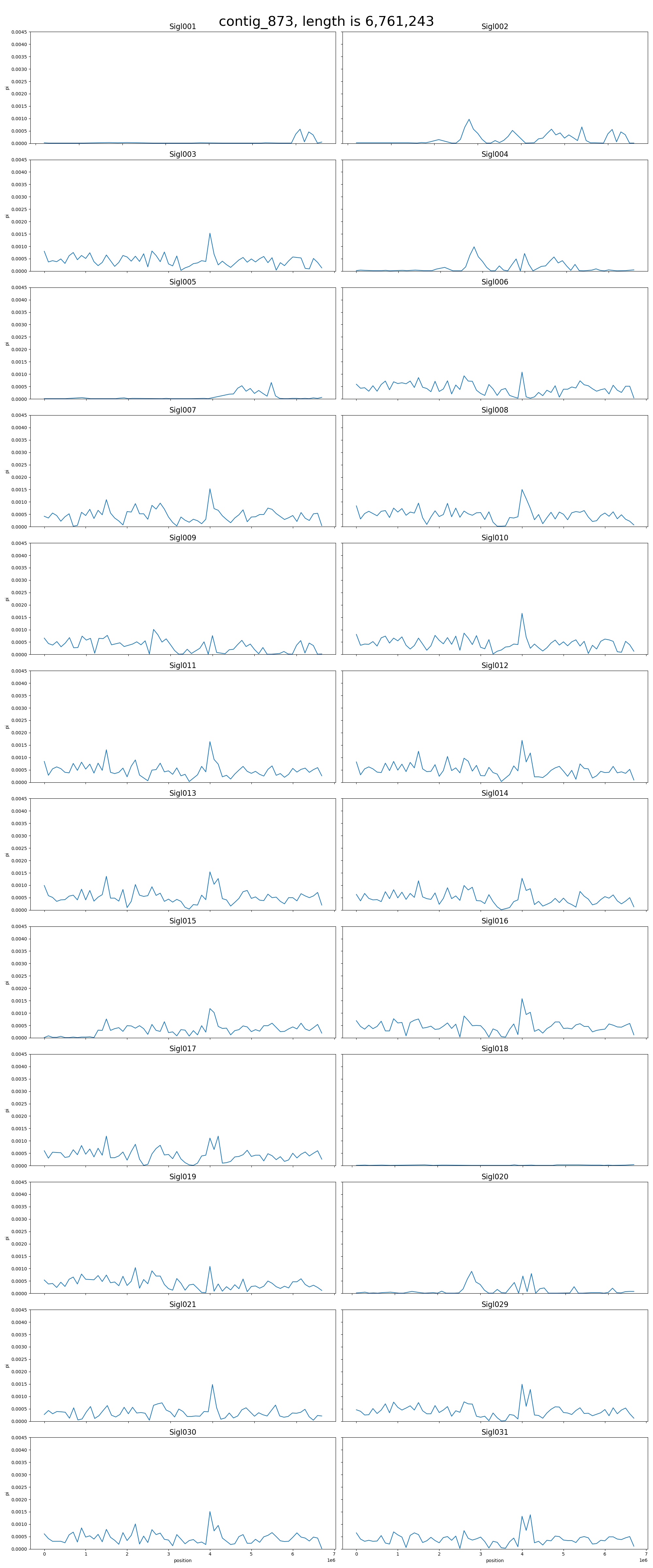

### contig_877_24_pi.png

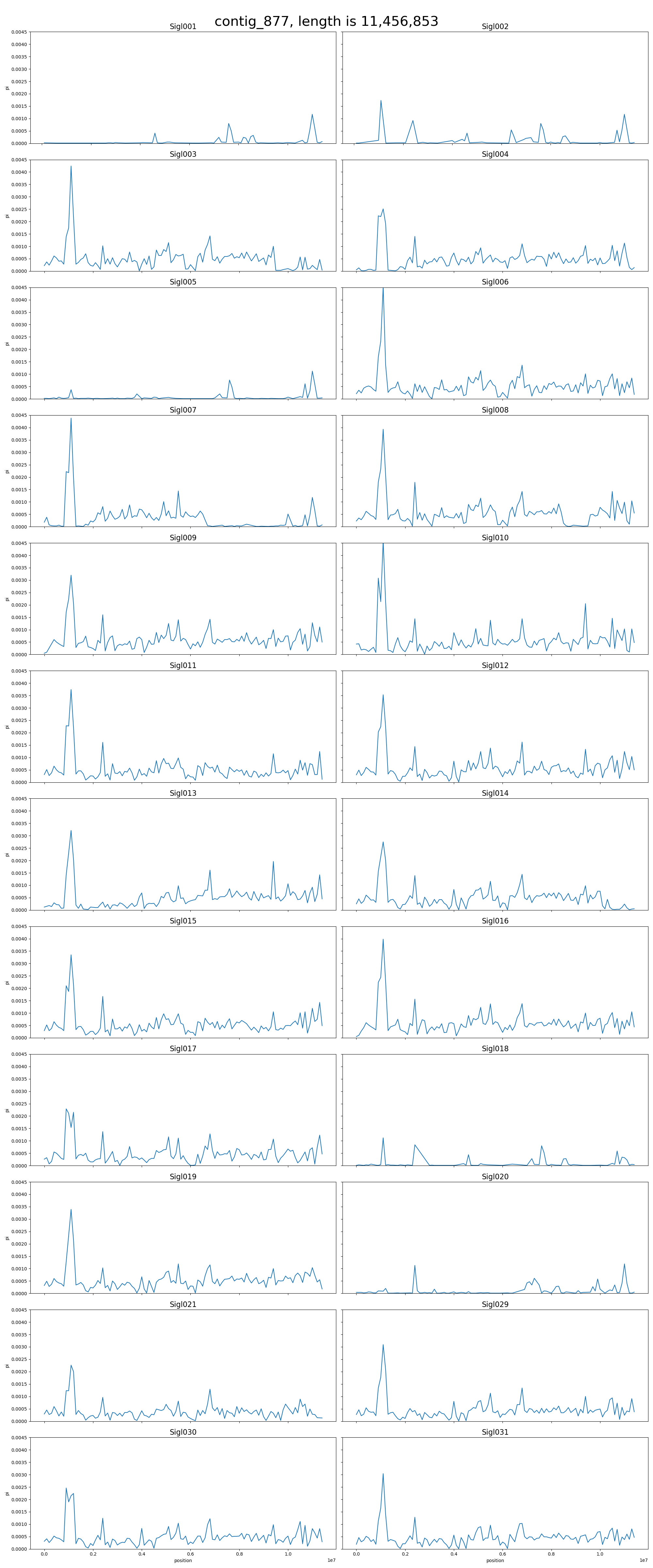

### contig_908_24_pi.png

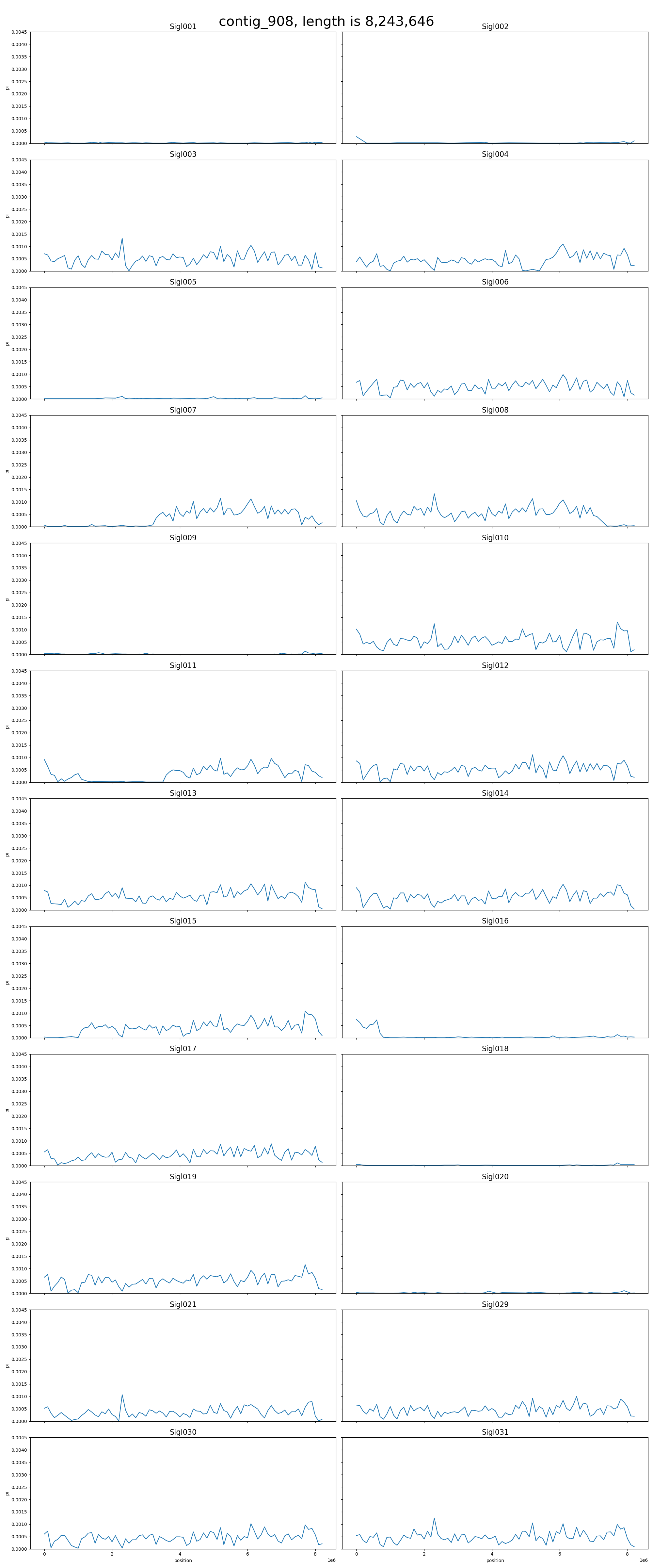

### contig_987_24_pi.png

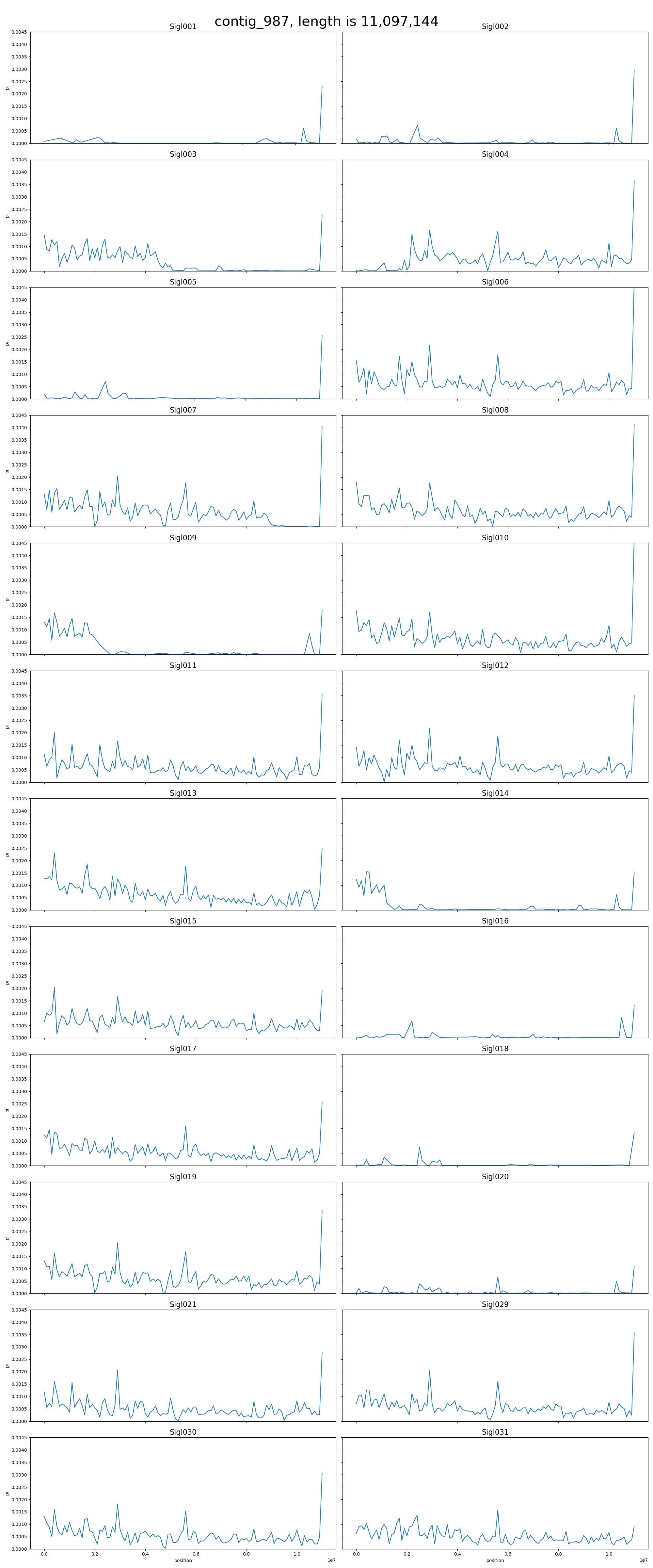

### contig_1078_24_pi.png

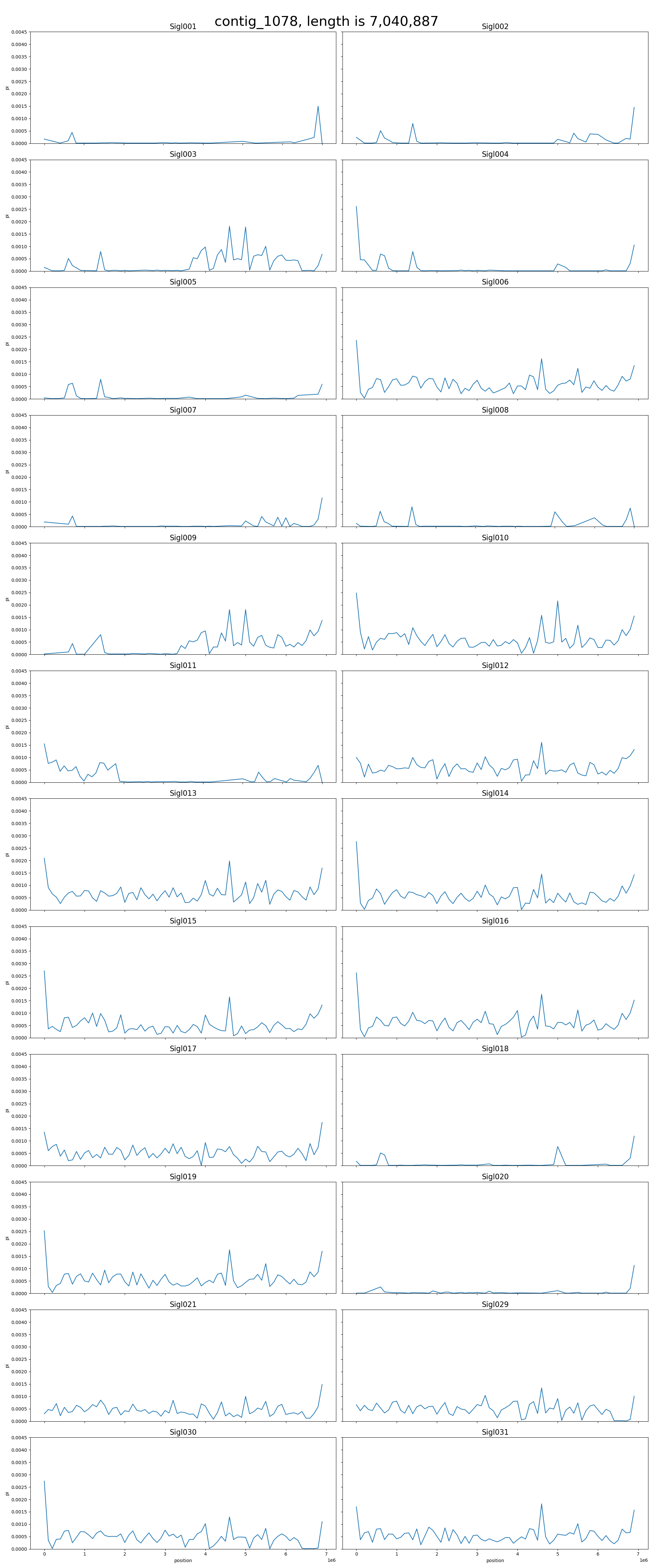

### contig_1215_24_pi.png

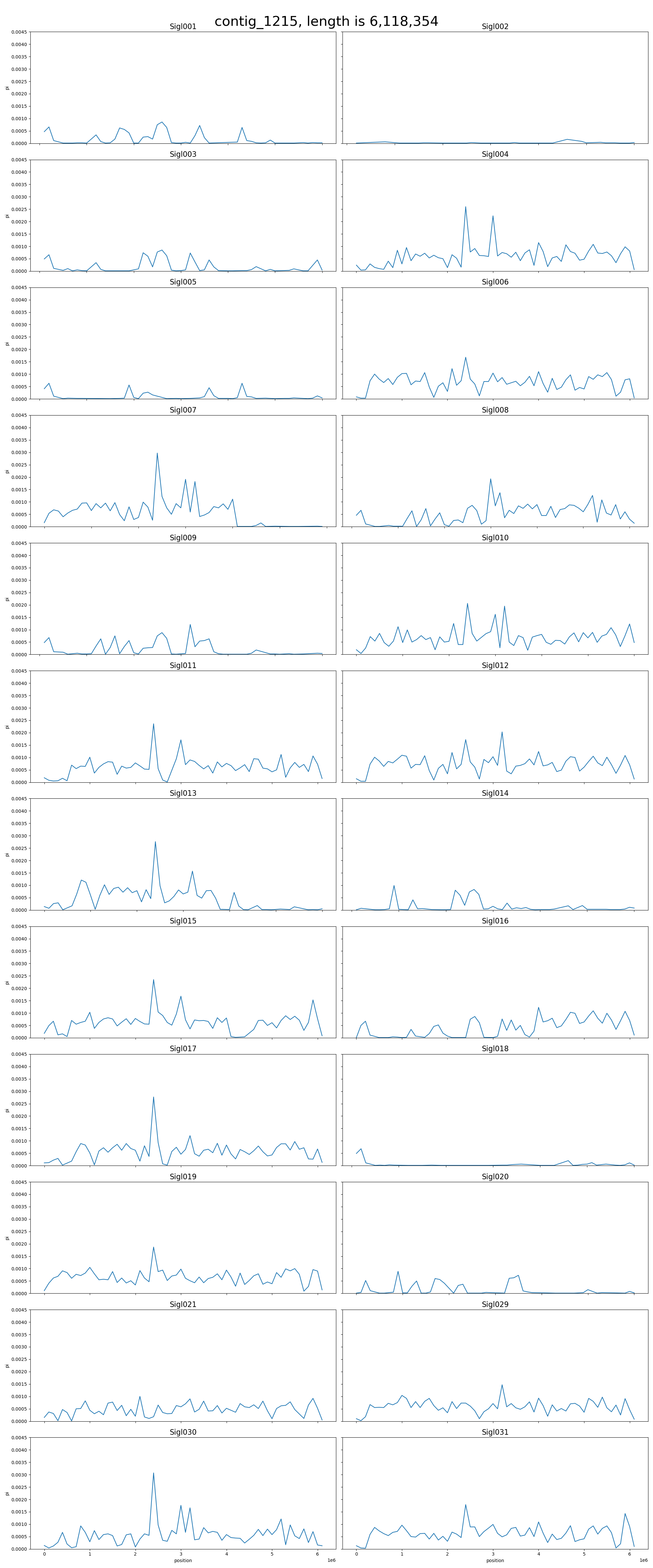

### contig_1261_24_pi.png

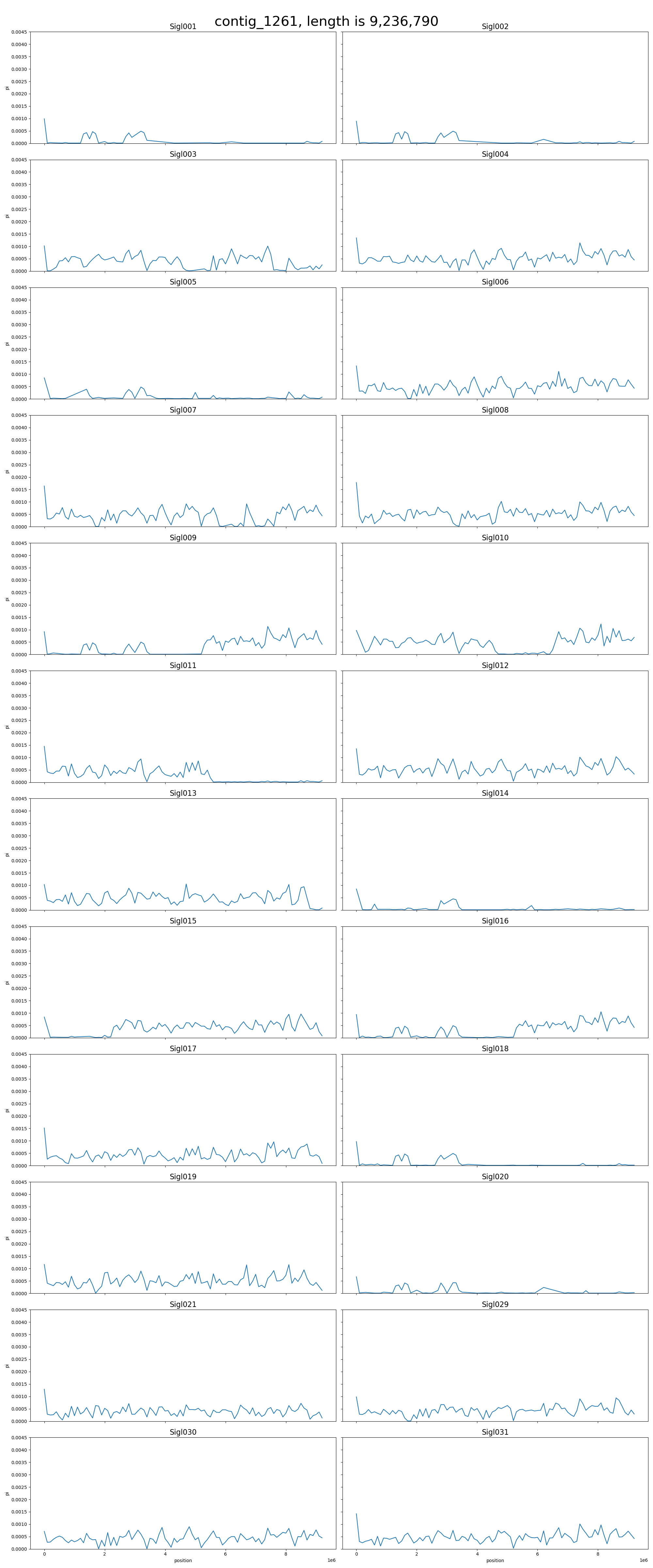

### contig_1305_24_pi.png

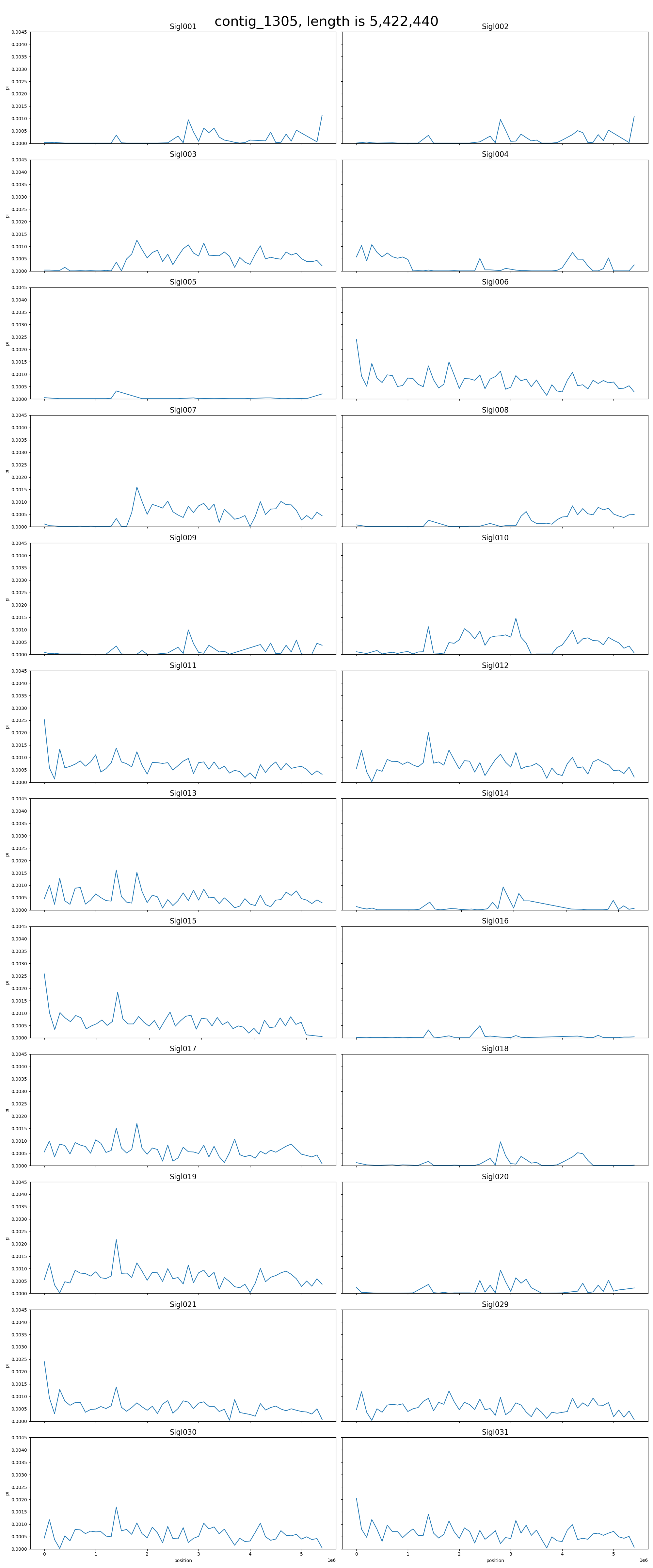

### contig_1343_24_pi.png

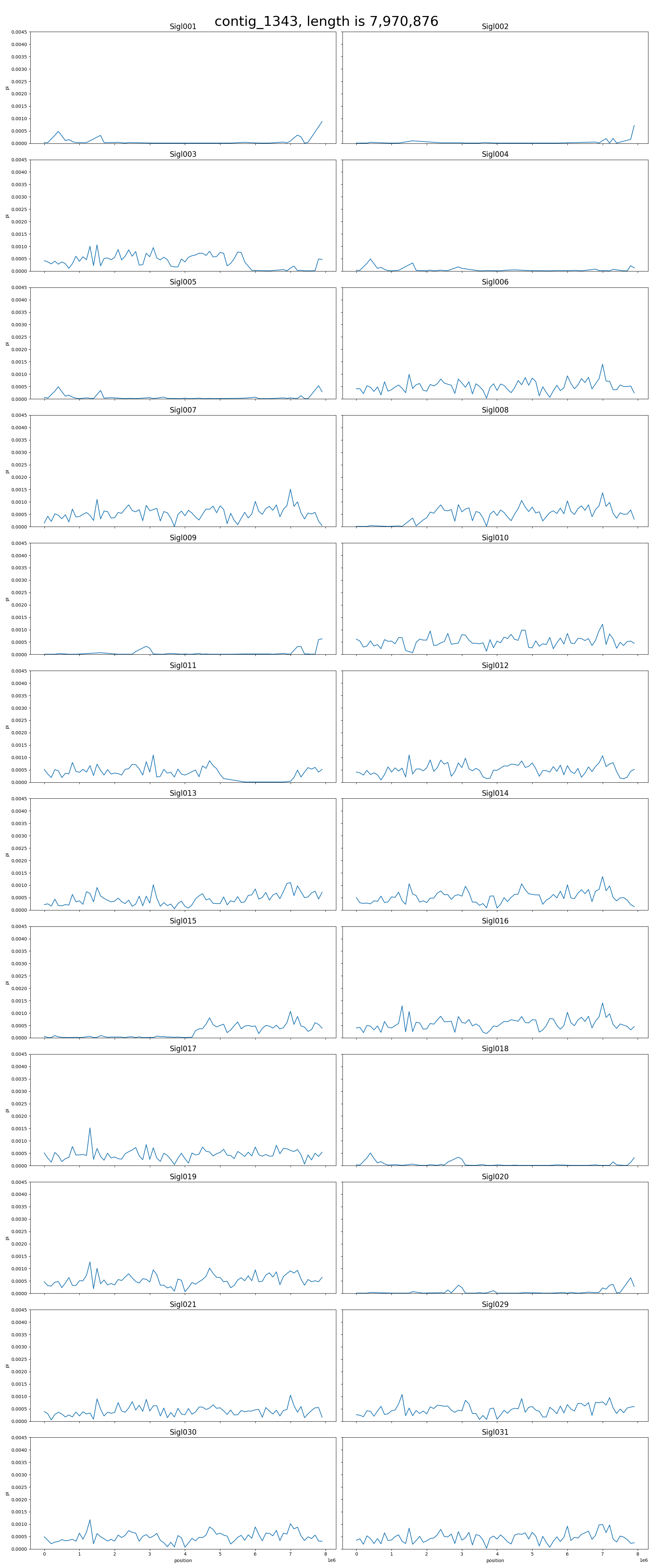

### contig_1369_24_pi.png

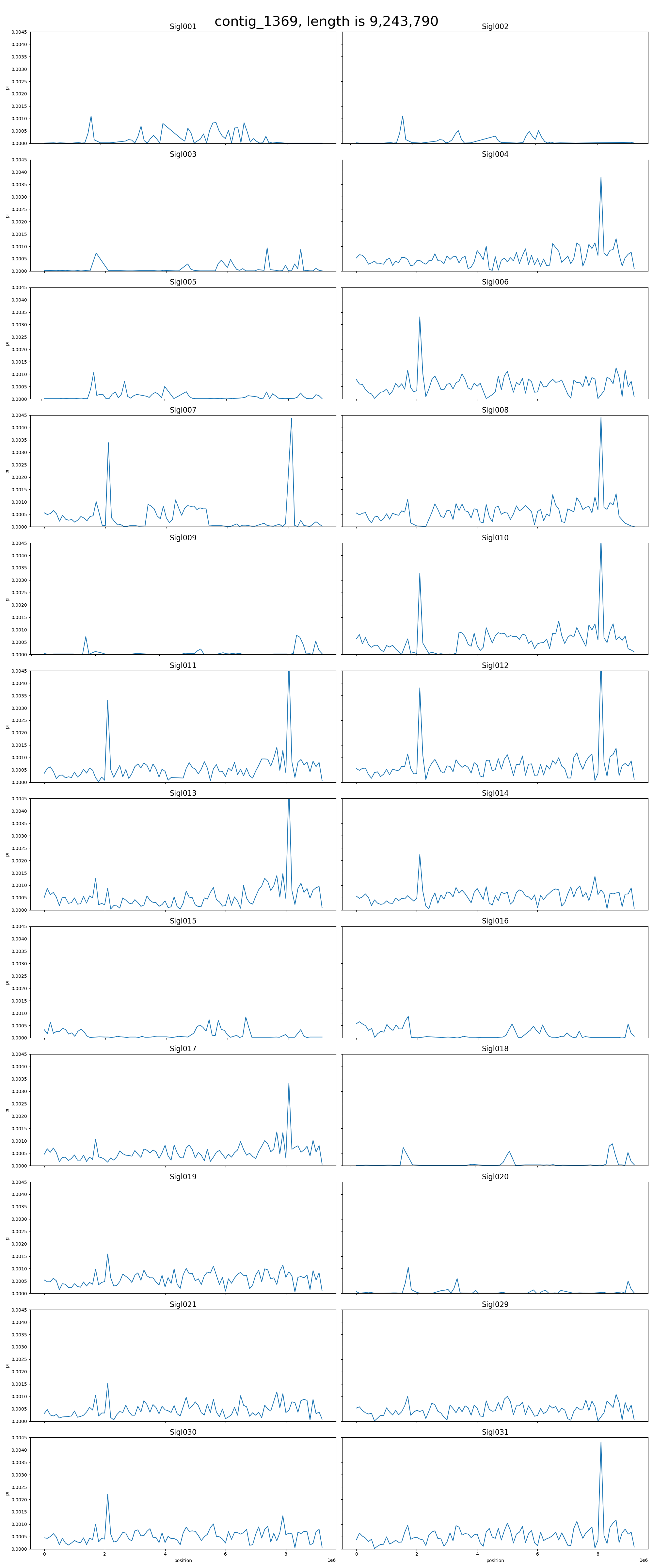

### contig_1388_24_pi.png

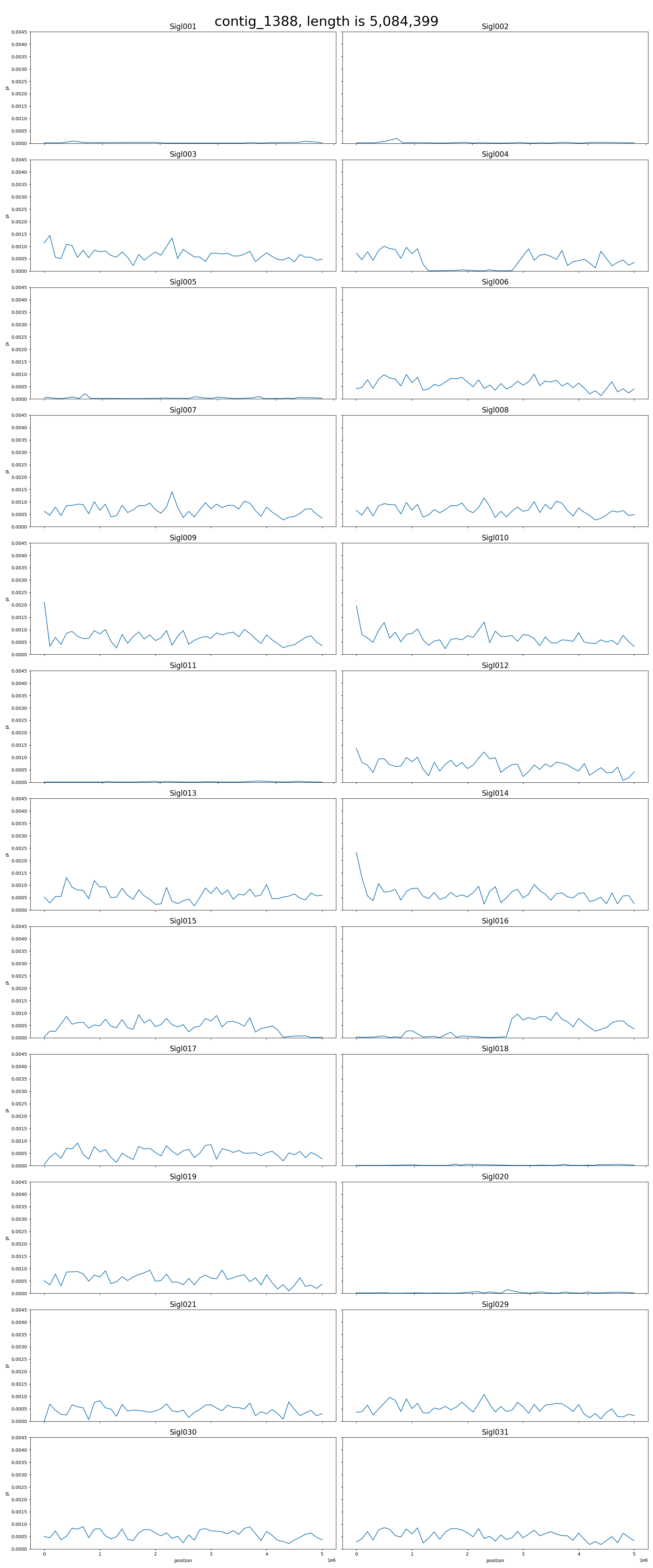

### Hapsharing24_Sigl001_contig_12_0.1.png

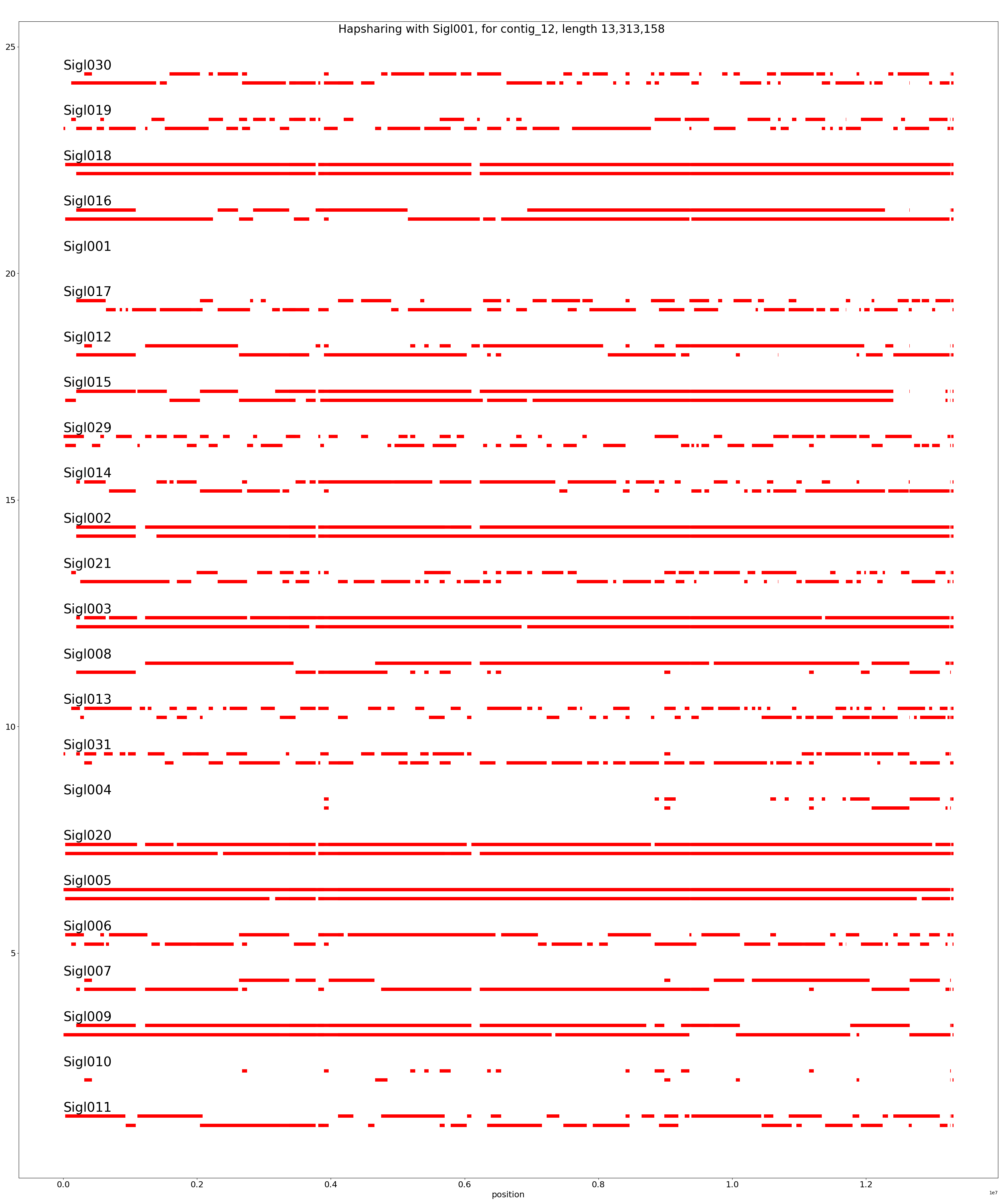

### Hapsharing24_Sigl001_contig_13_0.1.png

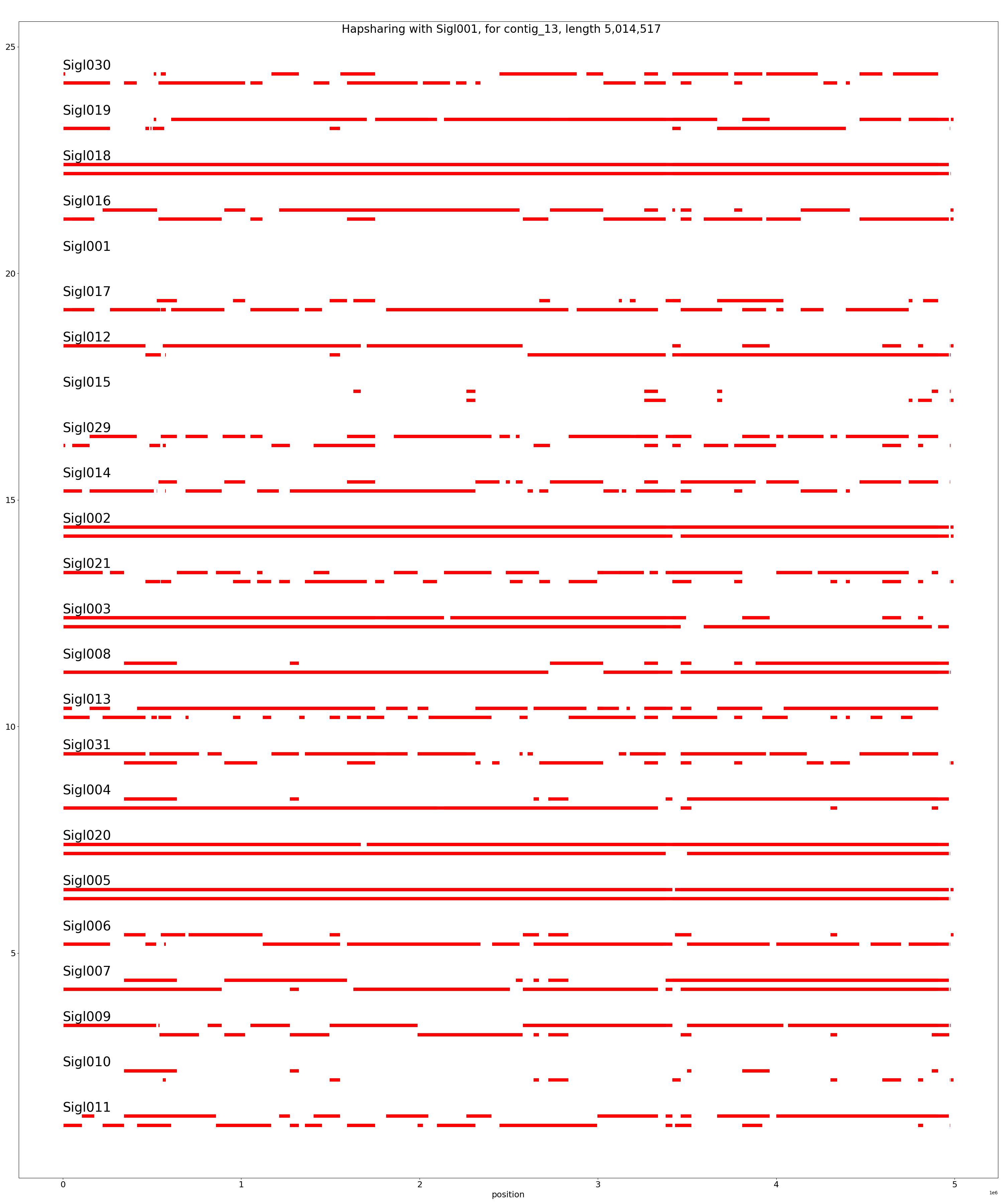

### Hapsharing24_Sigl001_contig_17_0.1.png

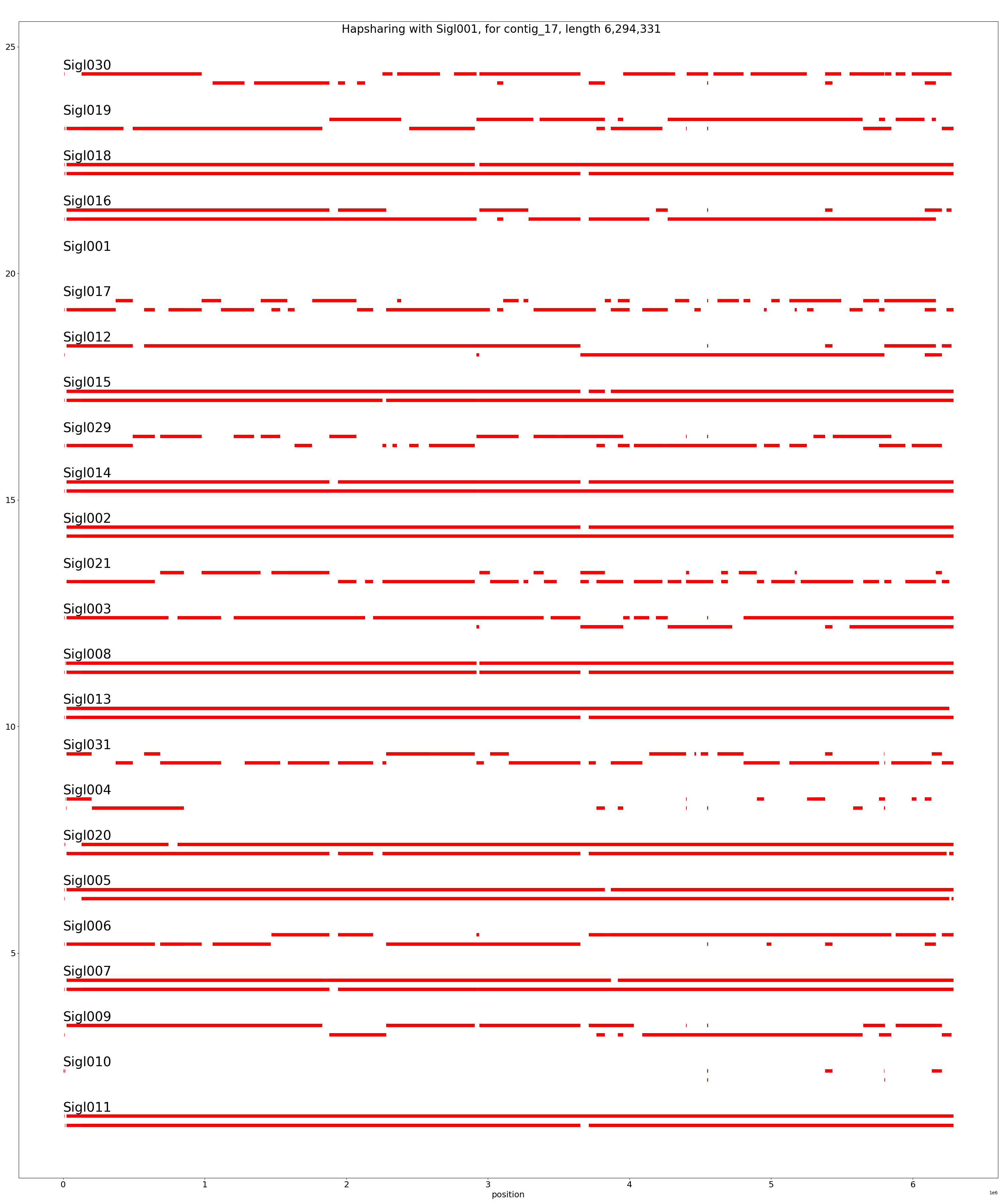

### Hapsharing24_Sigl001_contig_33_0.1.png

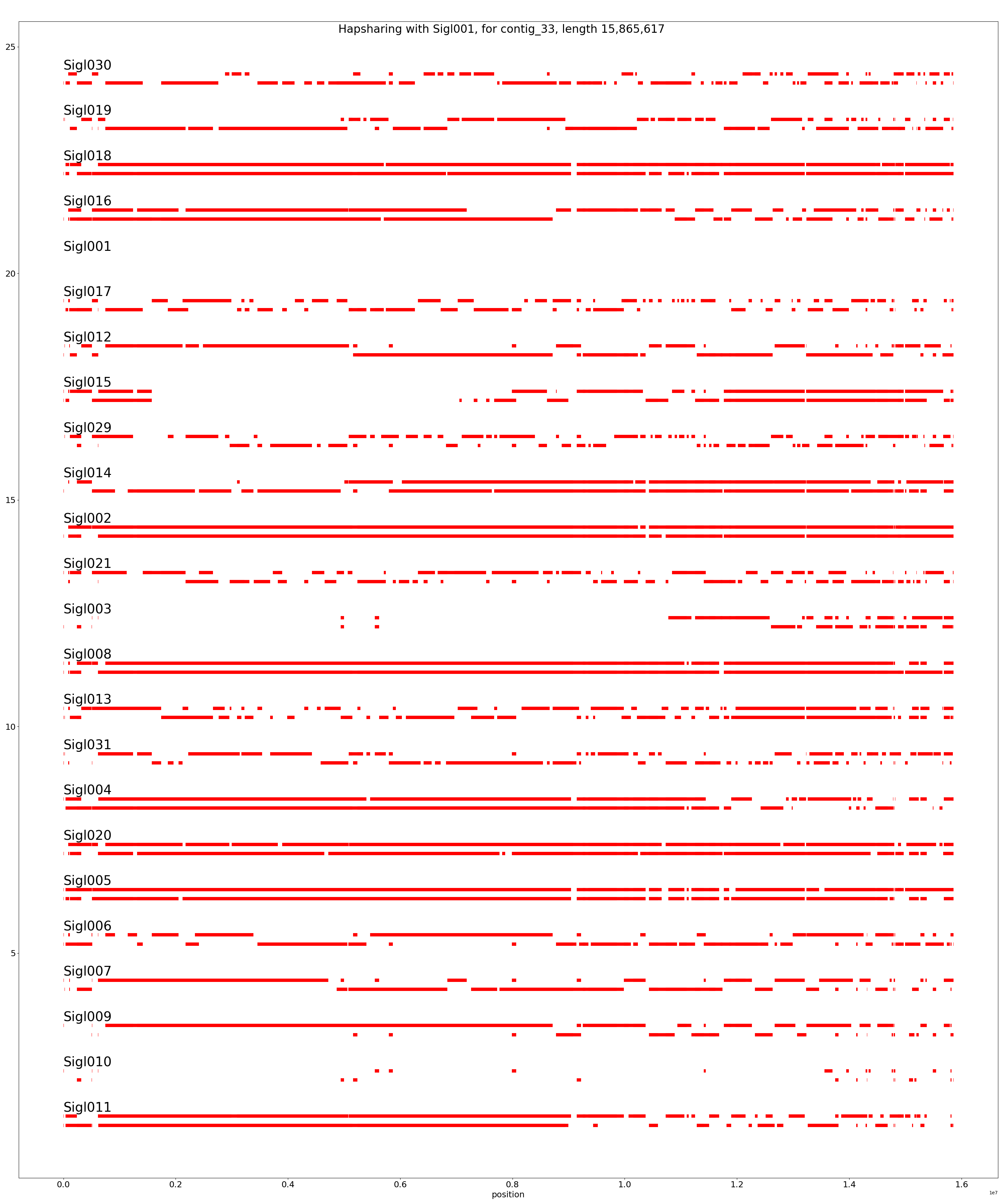

### Hapsharing24_Sigl001_contig_47_0.1.png

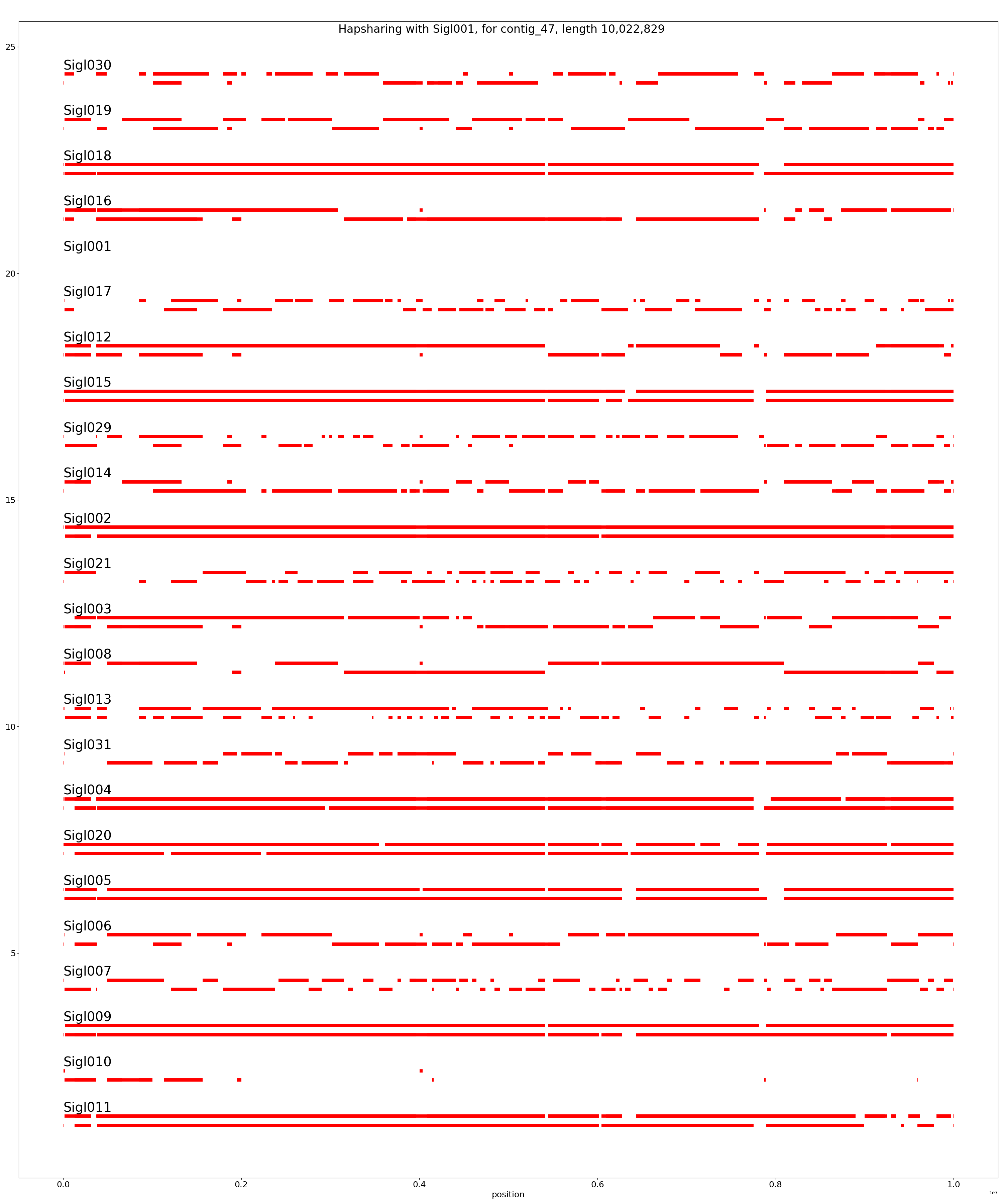

### Hapsharing24_Sigl001_contig_48_0.1.png

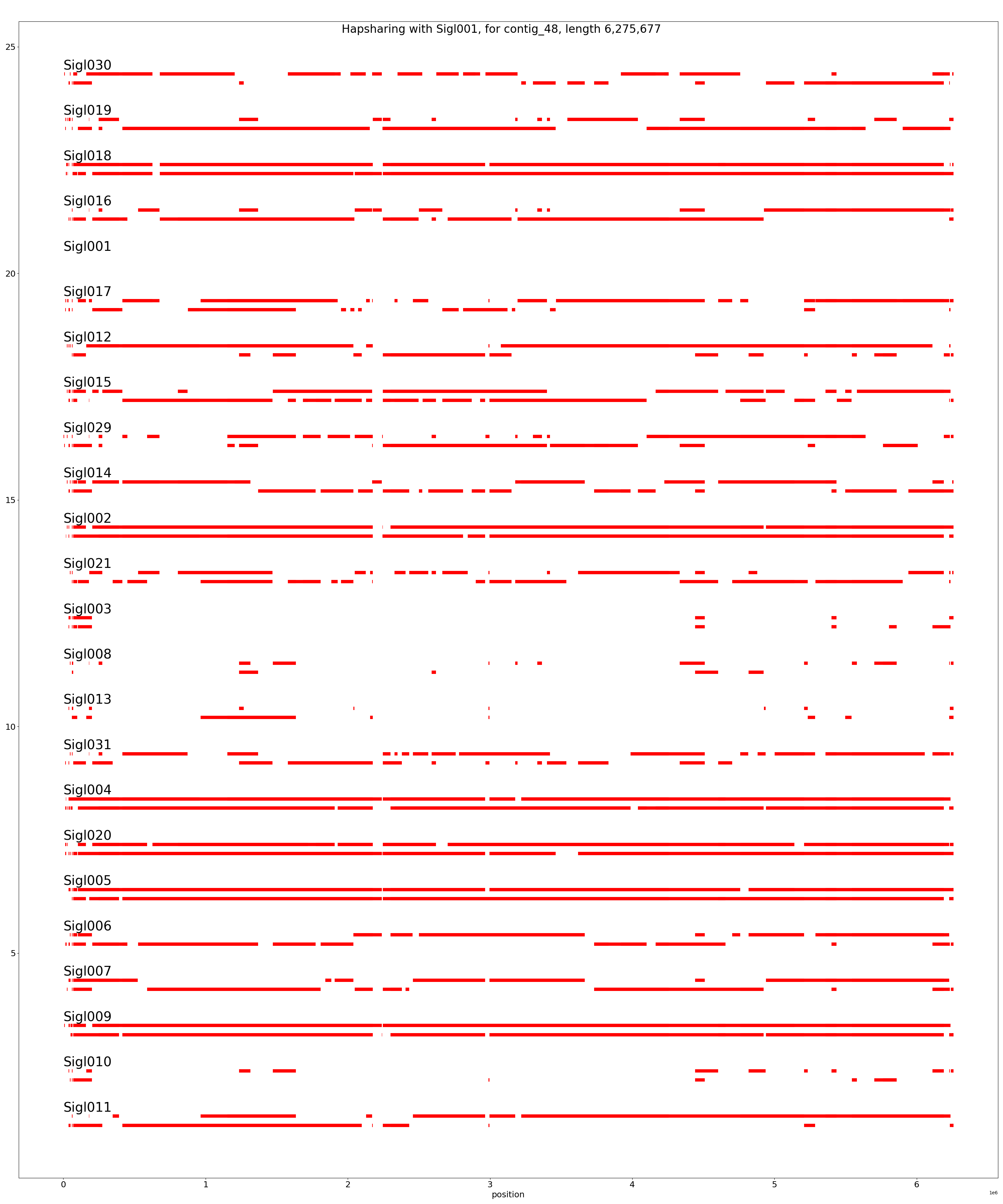

### Hapsharing24_Sigl001_contig_104_0.1.png

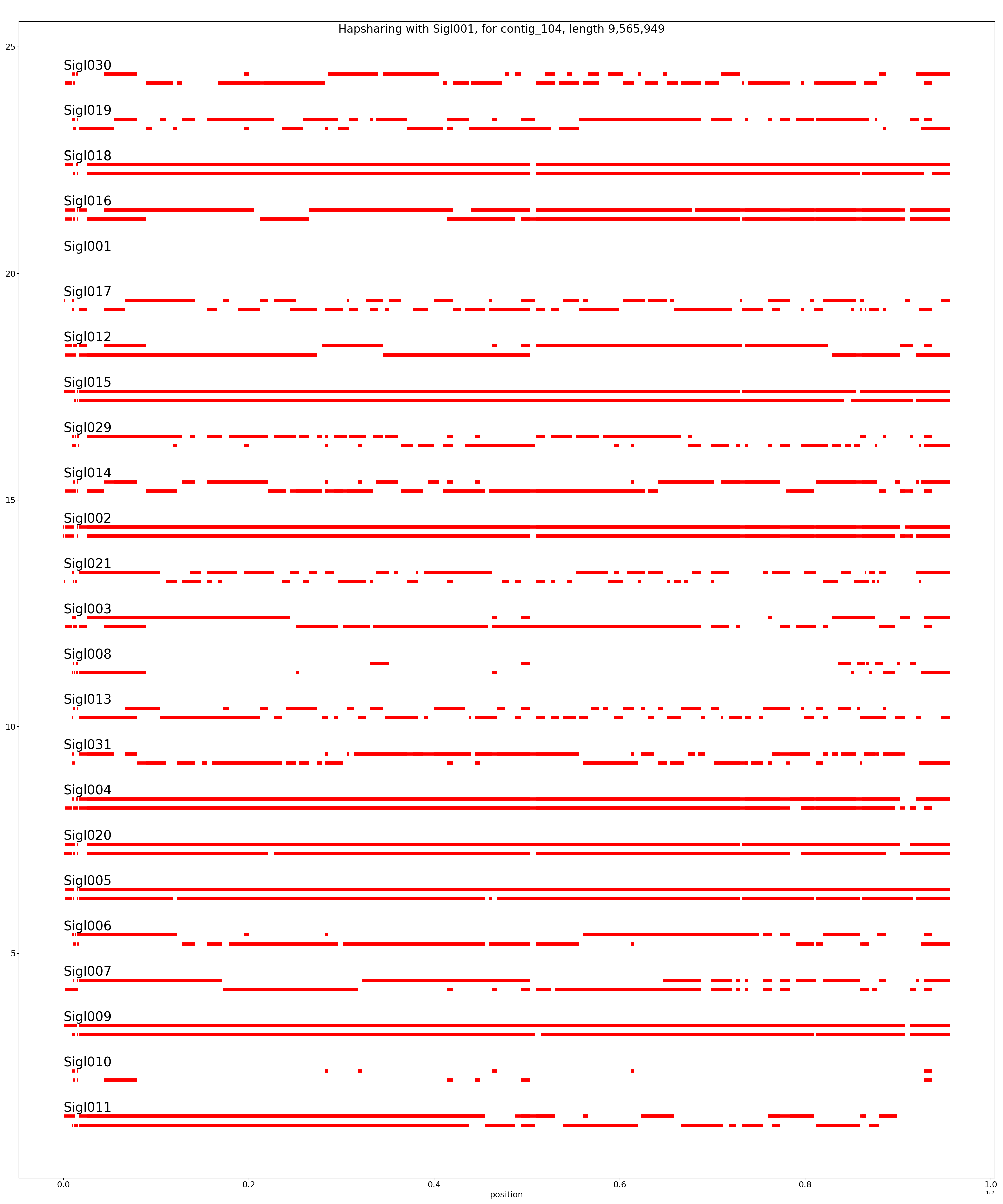

### Hapsharing24_Sigl001_contig_109_0.1.png

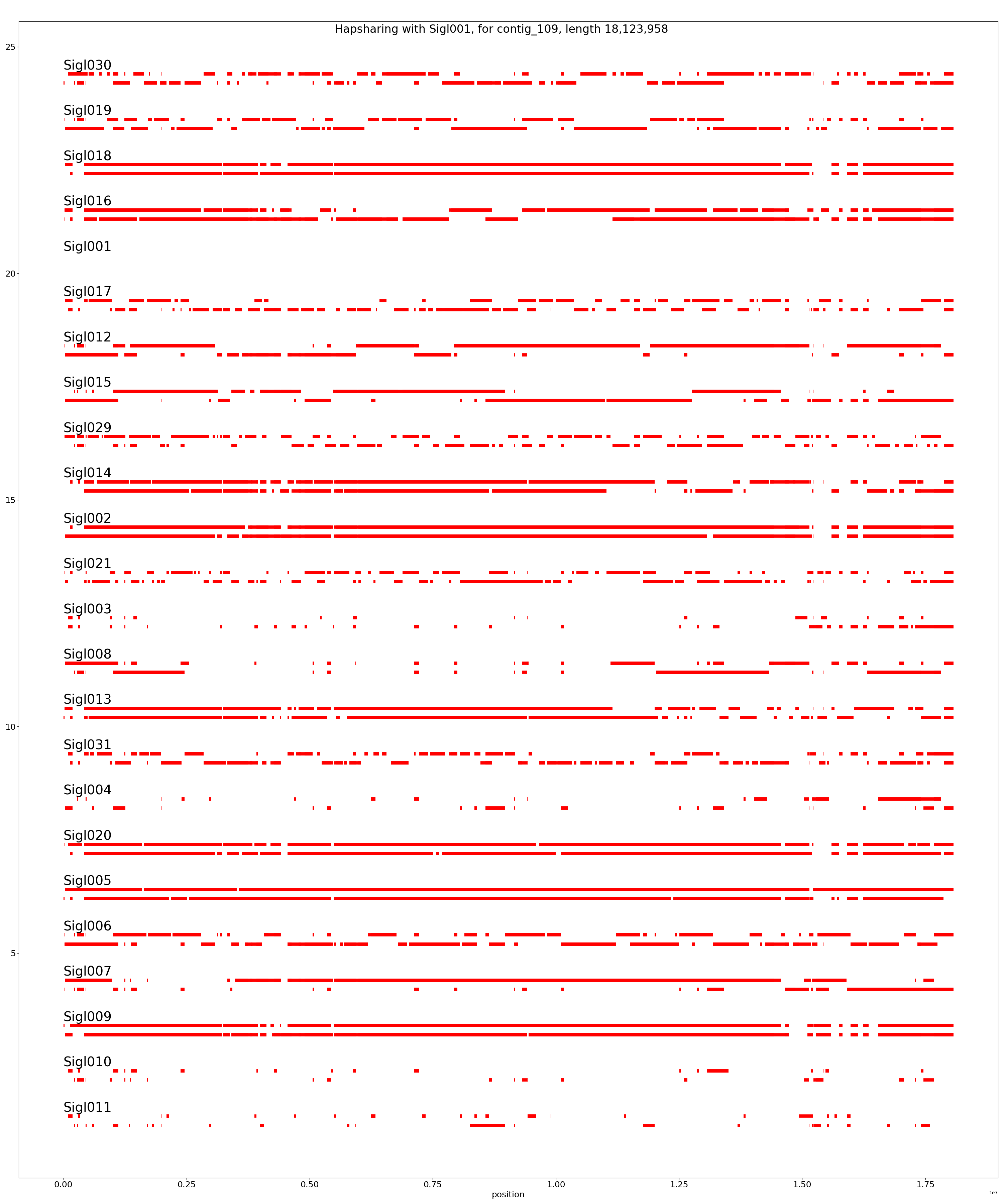

### Hapsharing24_Sigl001_contig_223_0.1.png

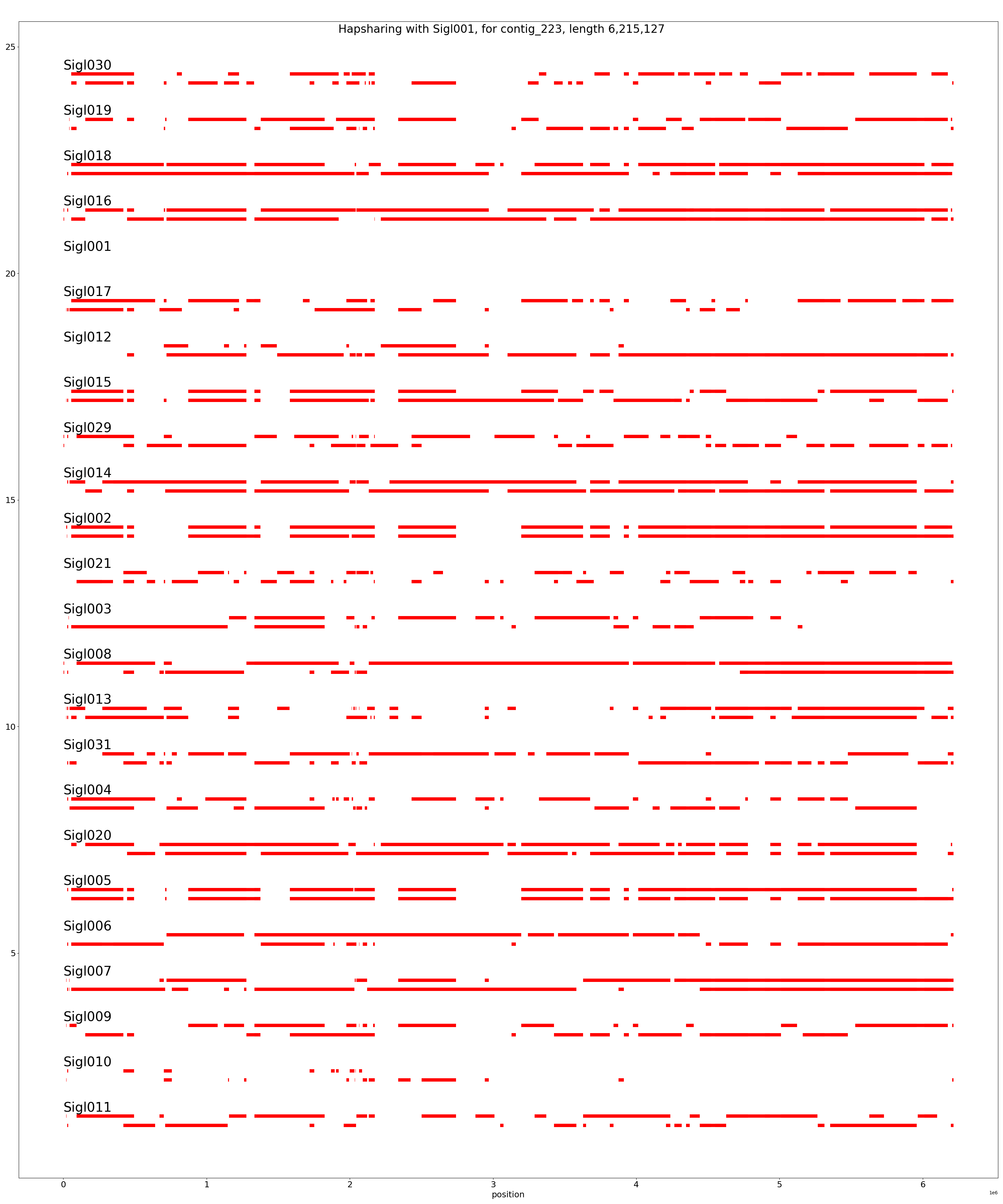

### Hapsharing24_Sigl001_contig_224_0.1.png

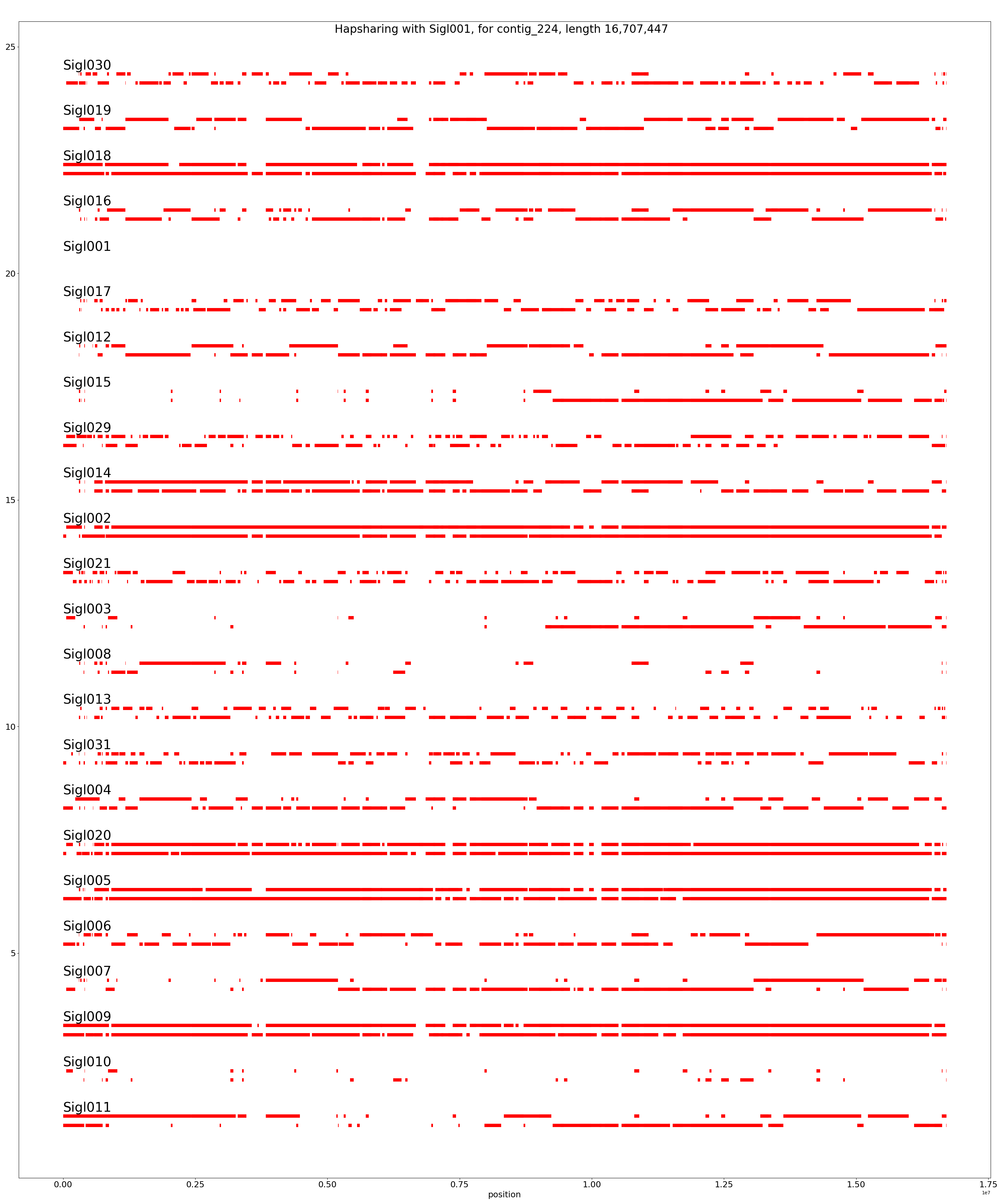

### Hapsharing24_Sigl001_contig_231_0.1.png

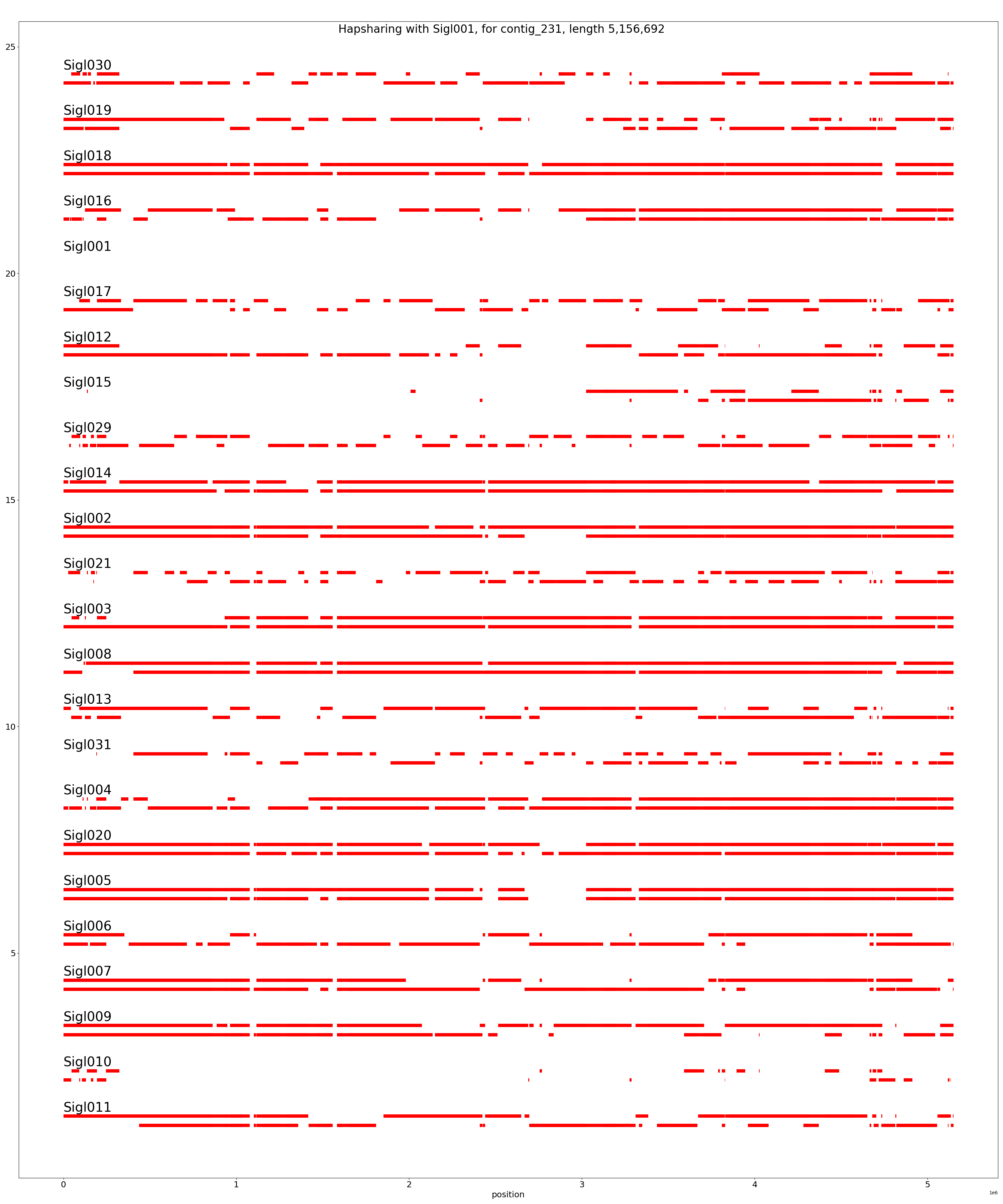

### Hapsharing24_Sigl001_contig_233_0.1.png

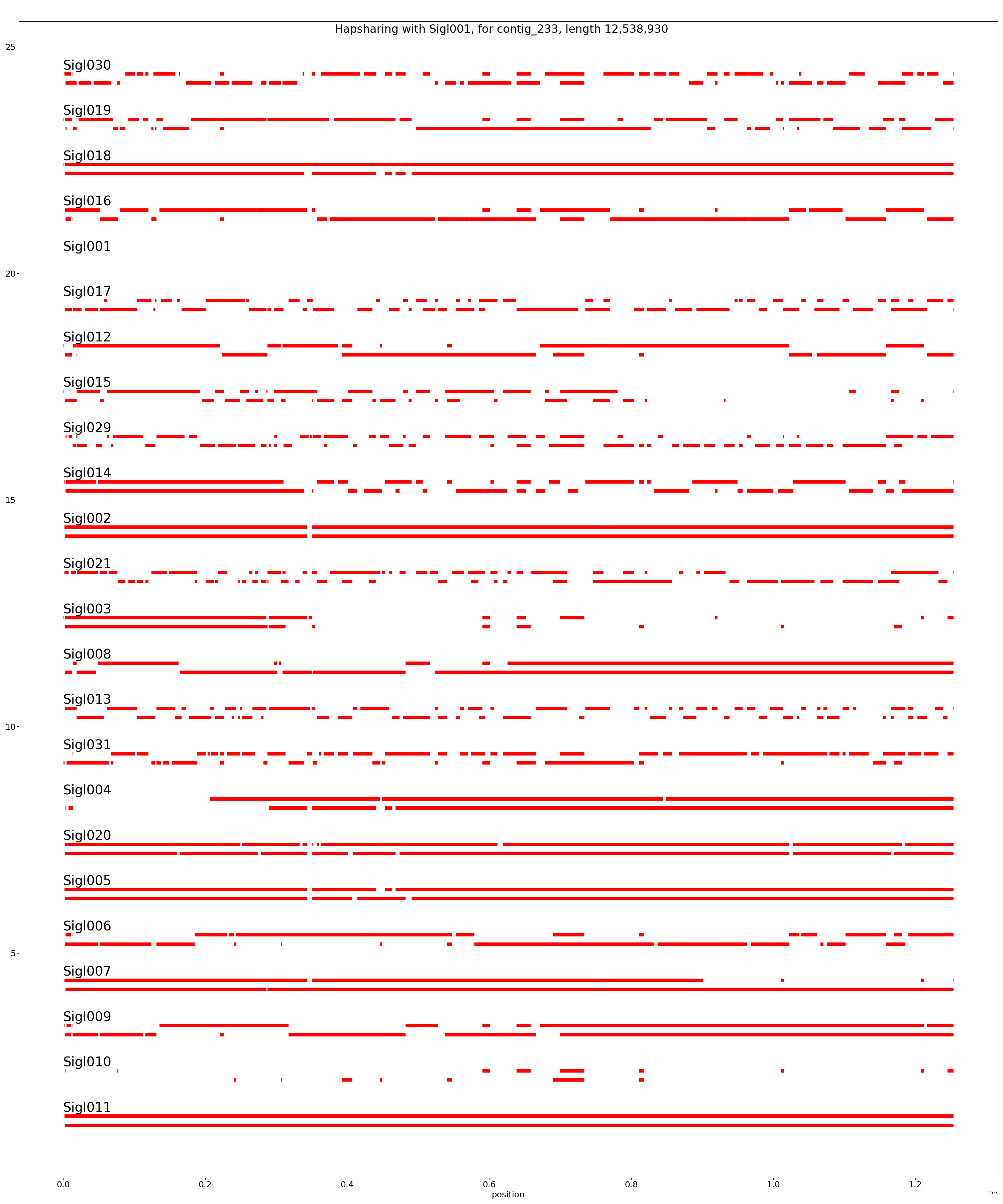

### Hapsharing24_Sigl001_contig_243_0.1.png

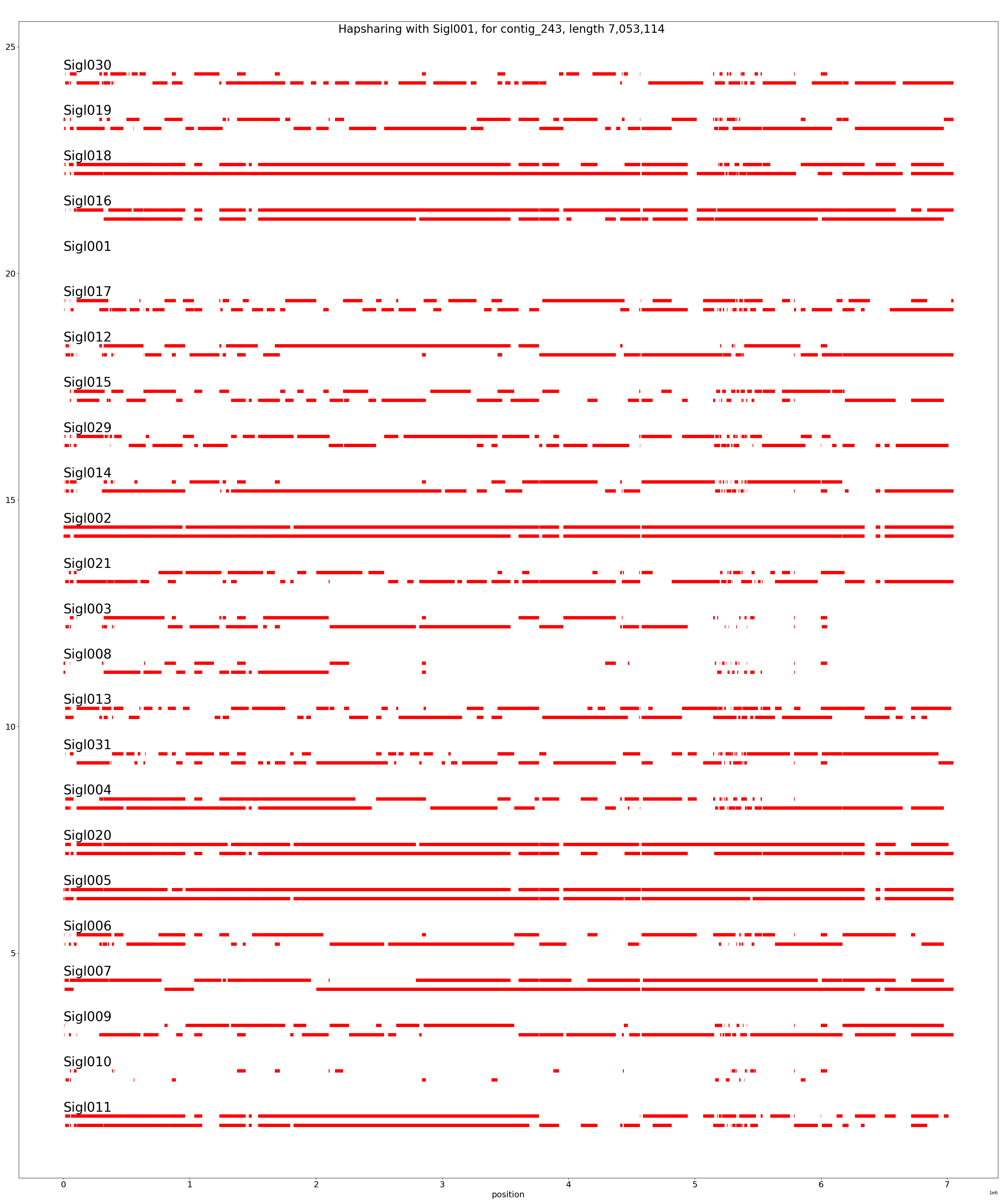

### Hapsharing24_Sigl001_contig_281_0.1.png

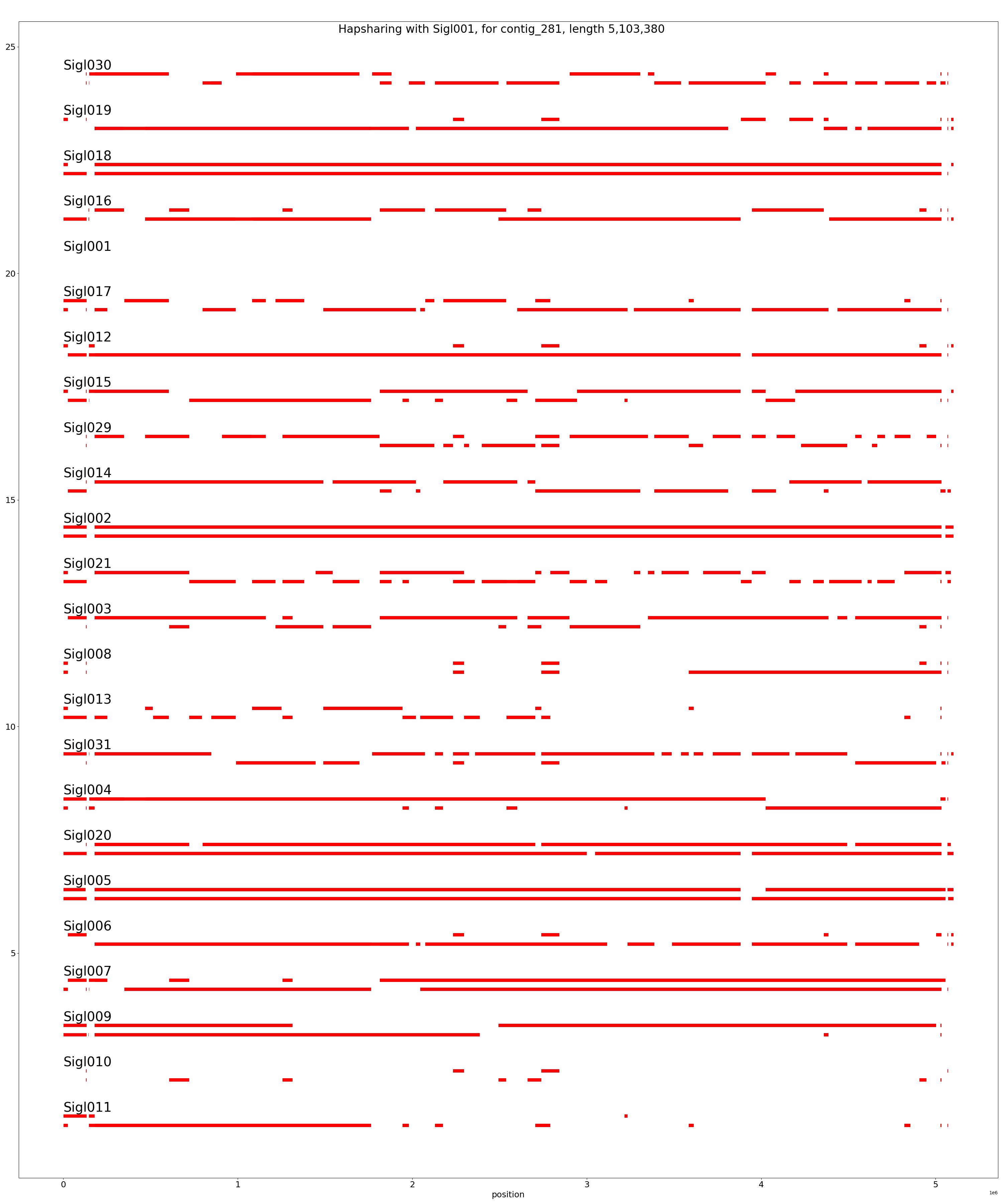

### Hapsharing24_Sigl001_contig_311_0.1.png

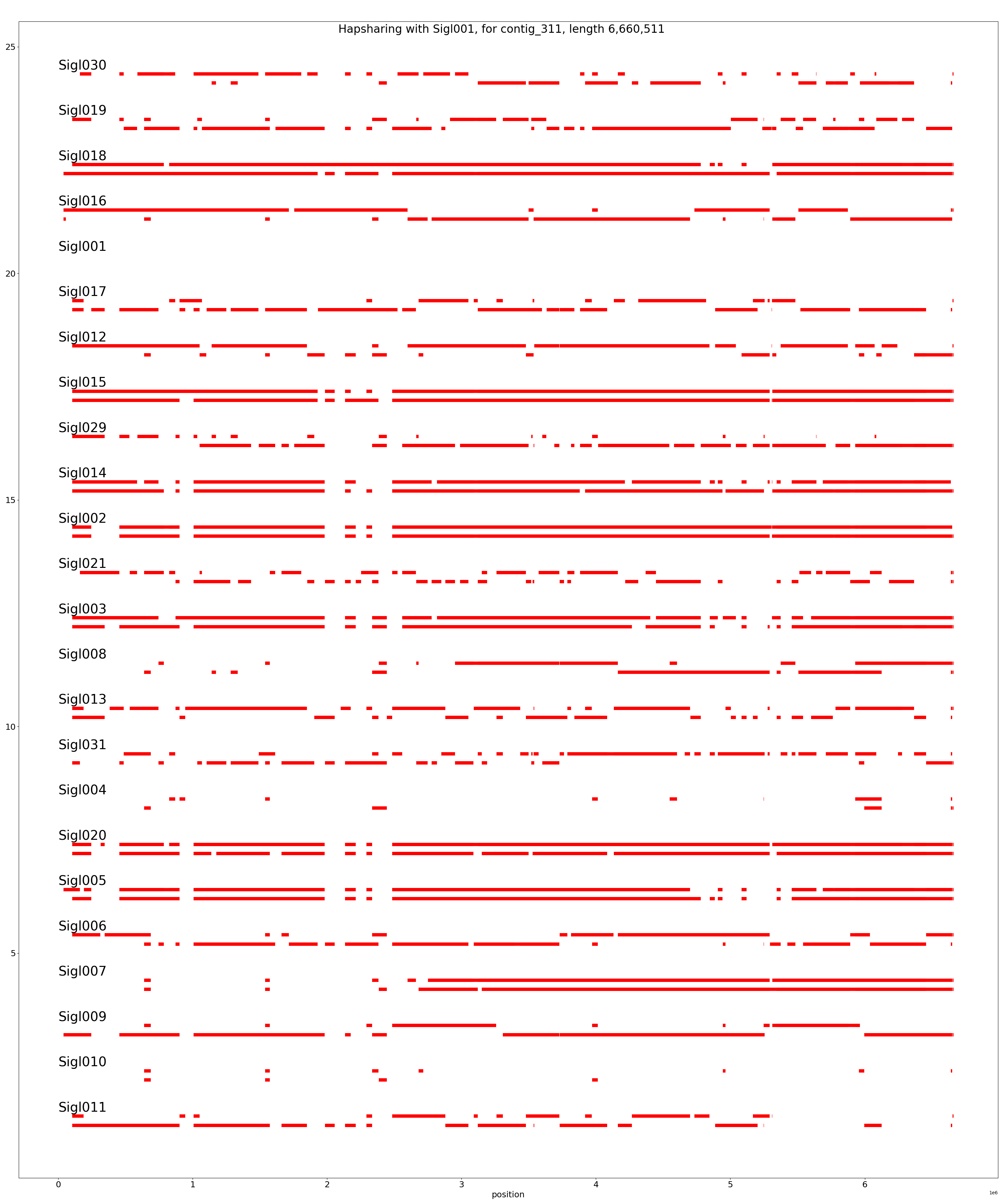

### Hapsharing24_Sigl001_contig_323_0.1.png

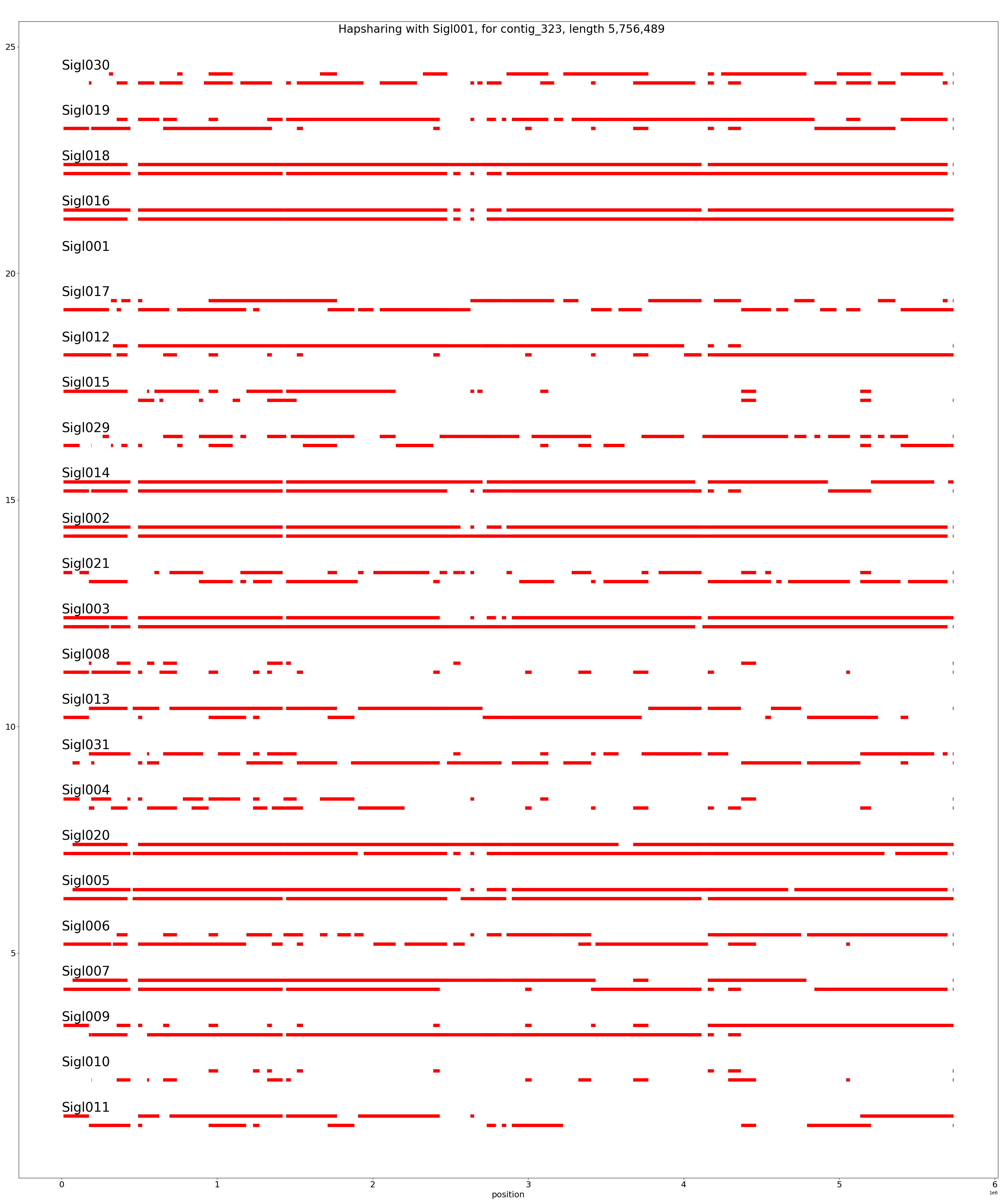

### Hapsharing24_Sigl001_contig_324_0.1.png

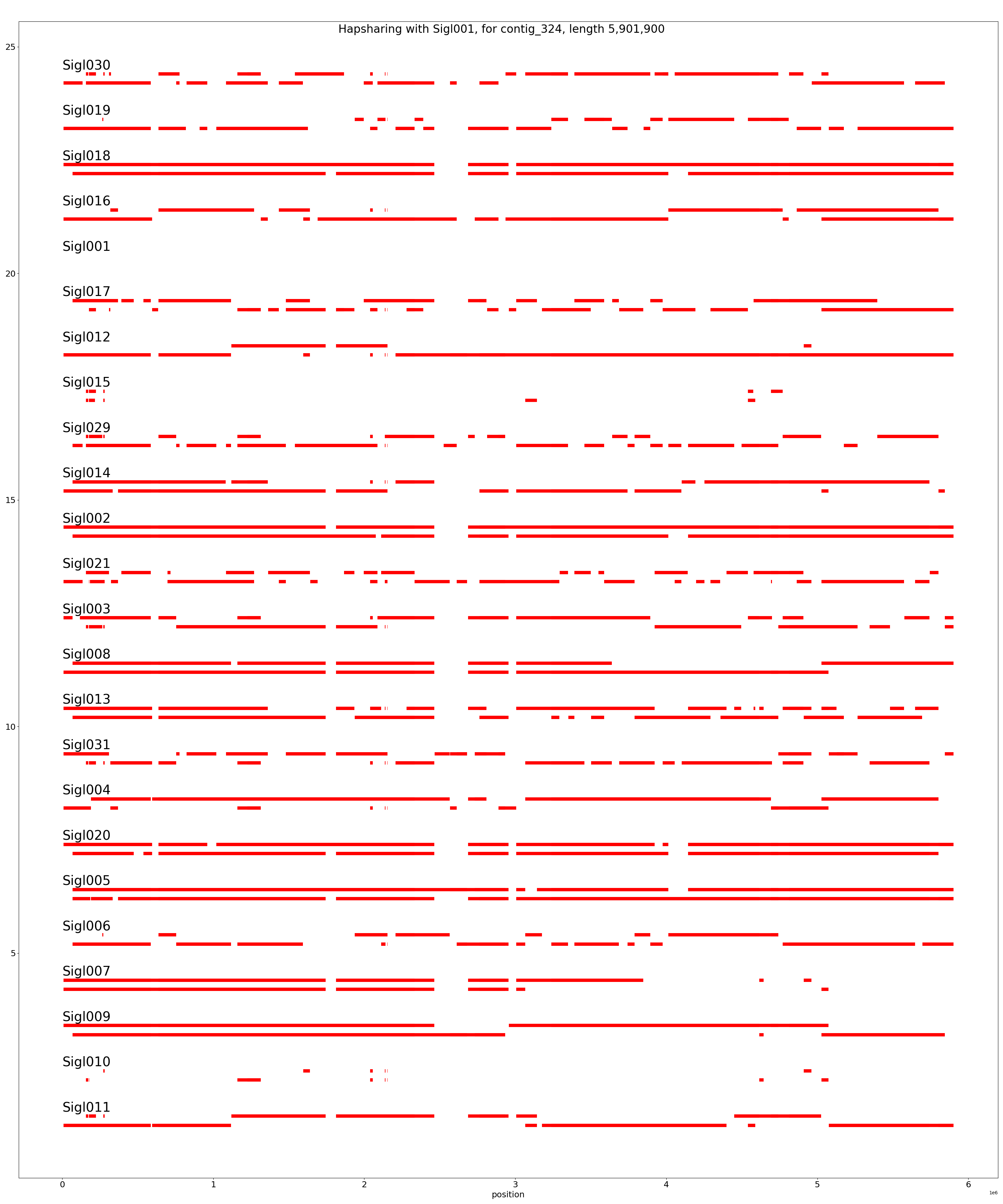

### Hapsharing24_Sigl001_contig_329_0.1.png

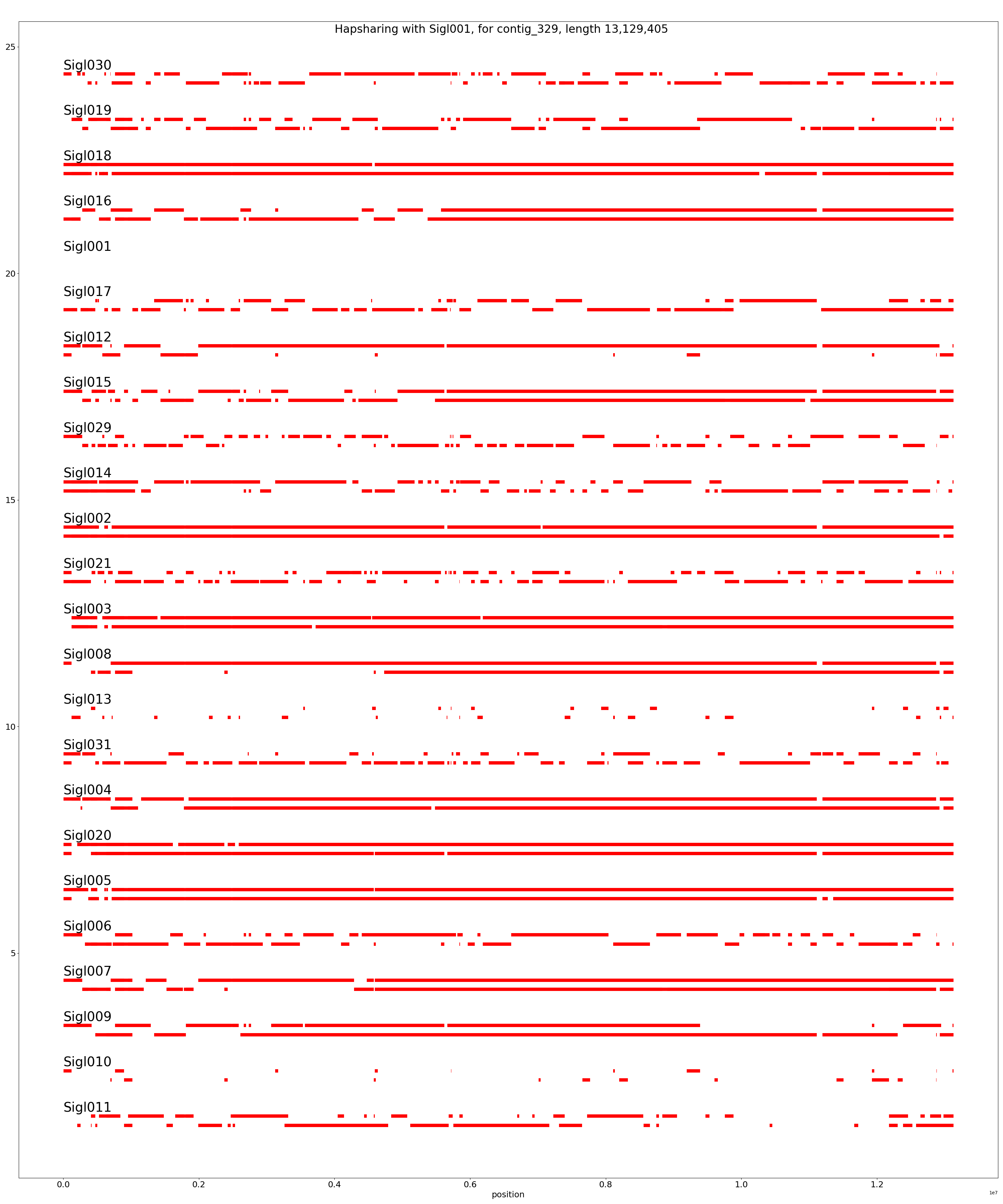

### Hapsharing24_Sigl001_contig_337_0.1.png

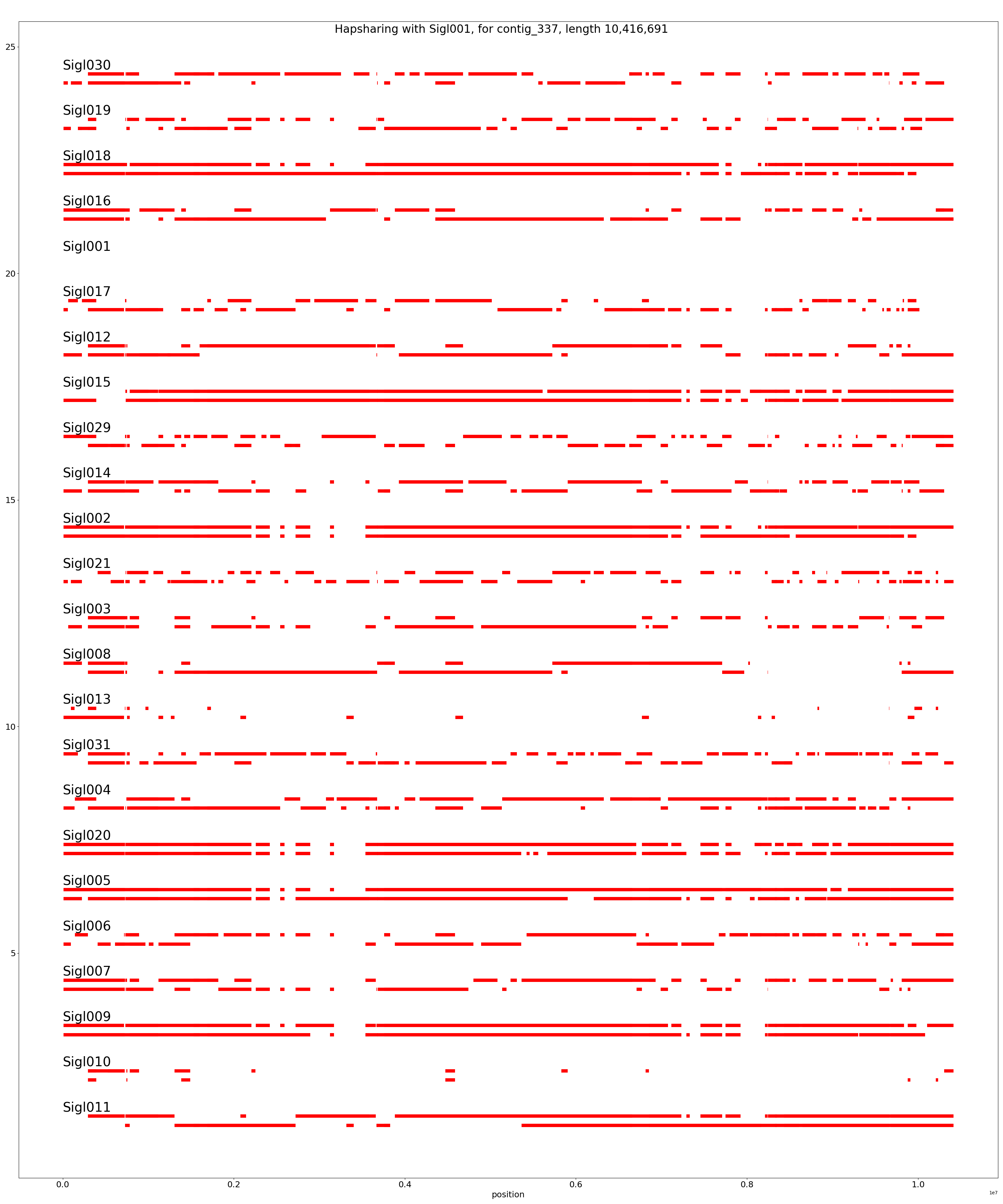

### Hapsharing24_Sigl001_contig_347_0.1.png

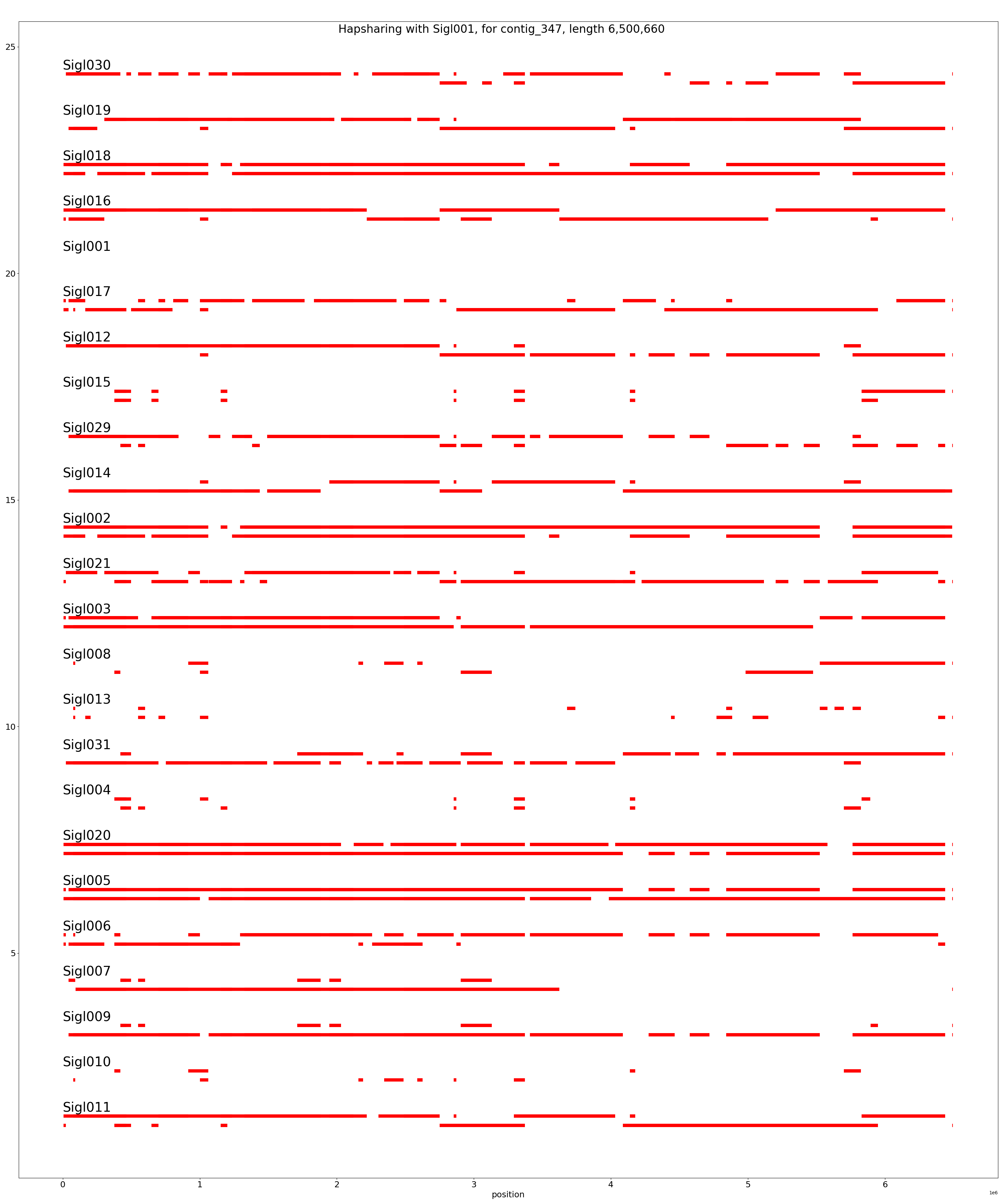

### Hapsharing24_Sigl001_contig_386_0.1.png

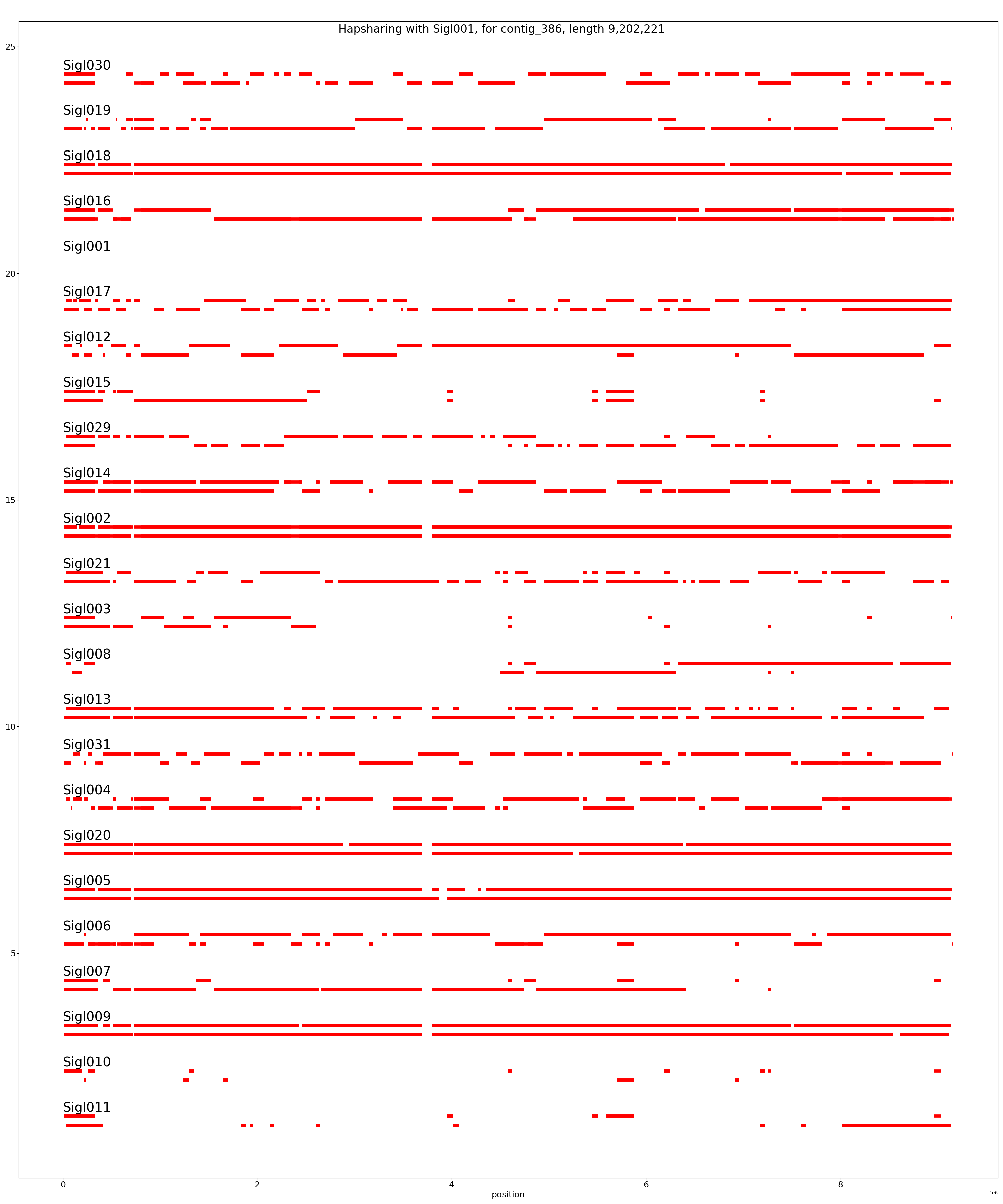

### Hapsharing24_Sigl001_contig_389_0.1.png

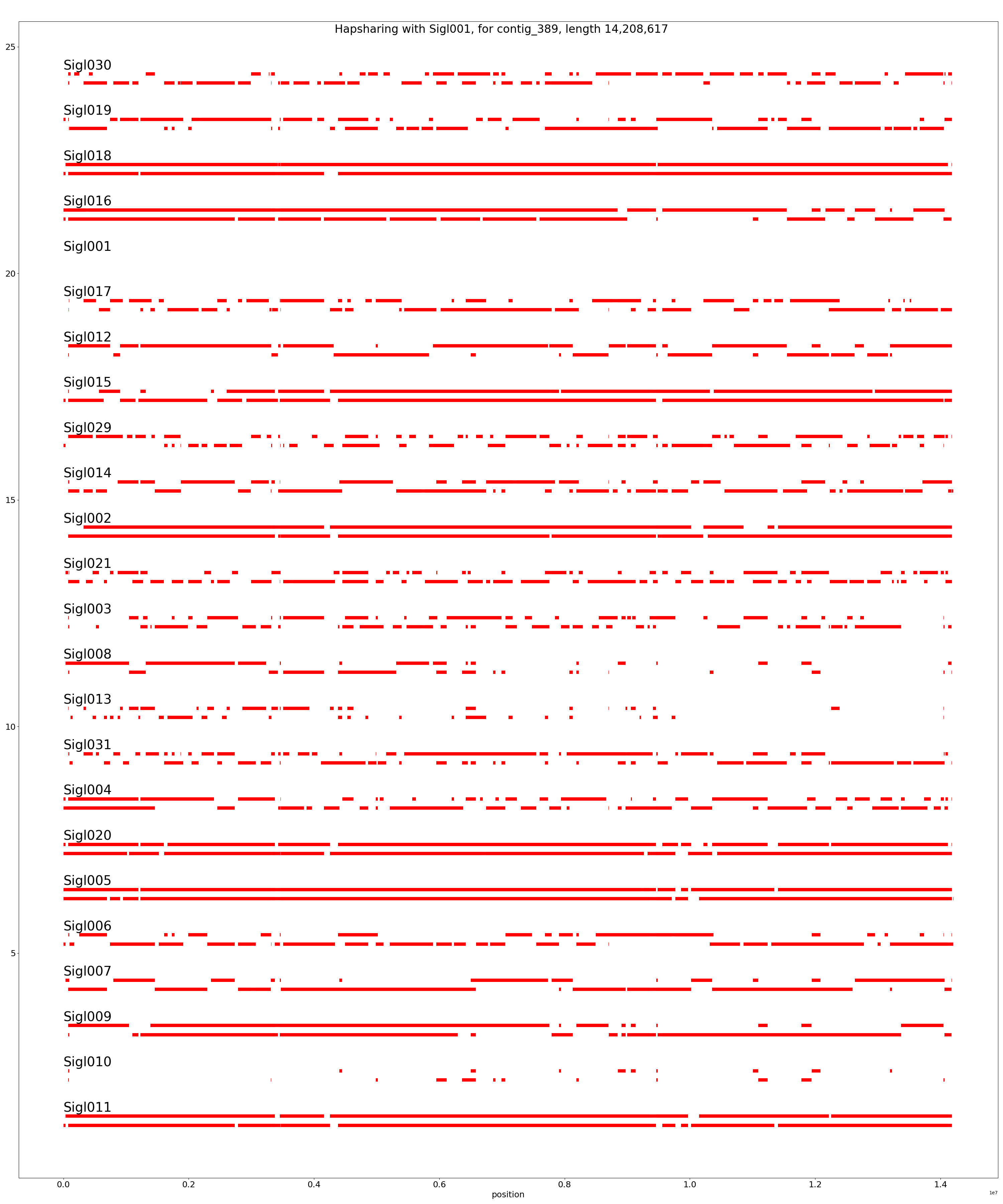

### Hapsharing24_Sigl001_contig_419_0.1.png

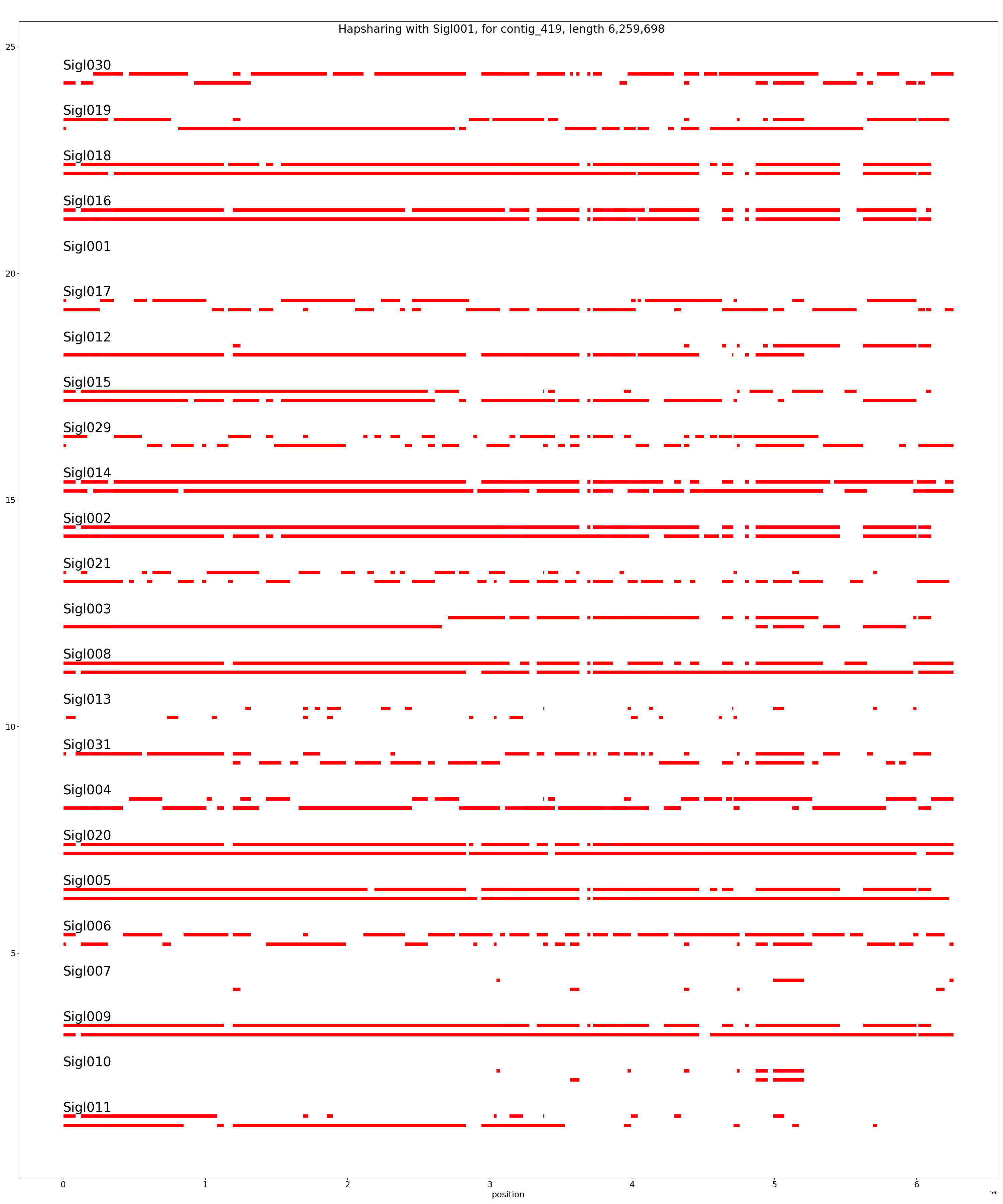

### Hapsharing24_Sigl001_contig_436_0.1.png

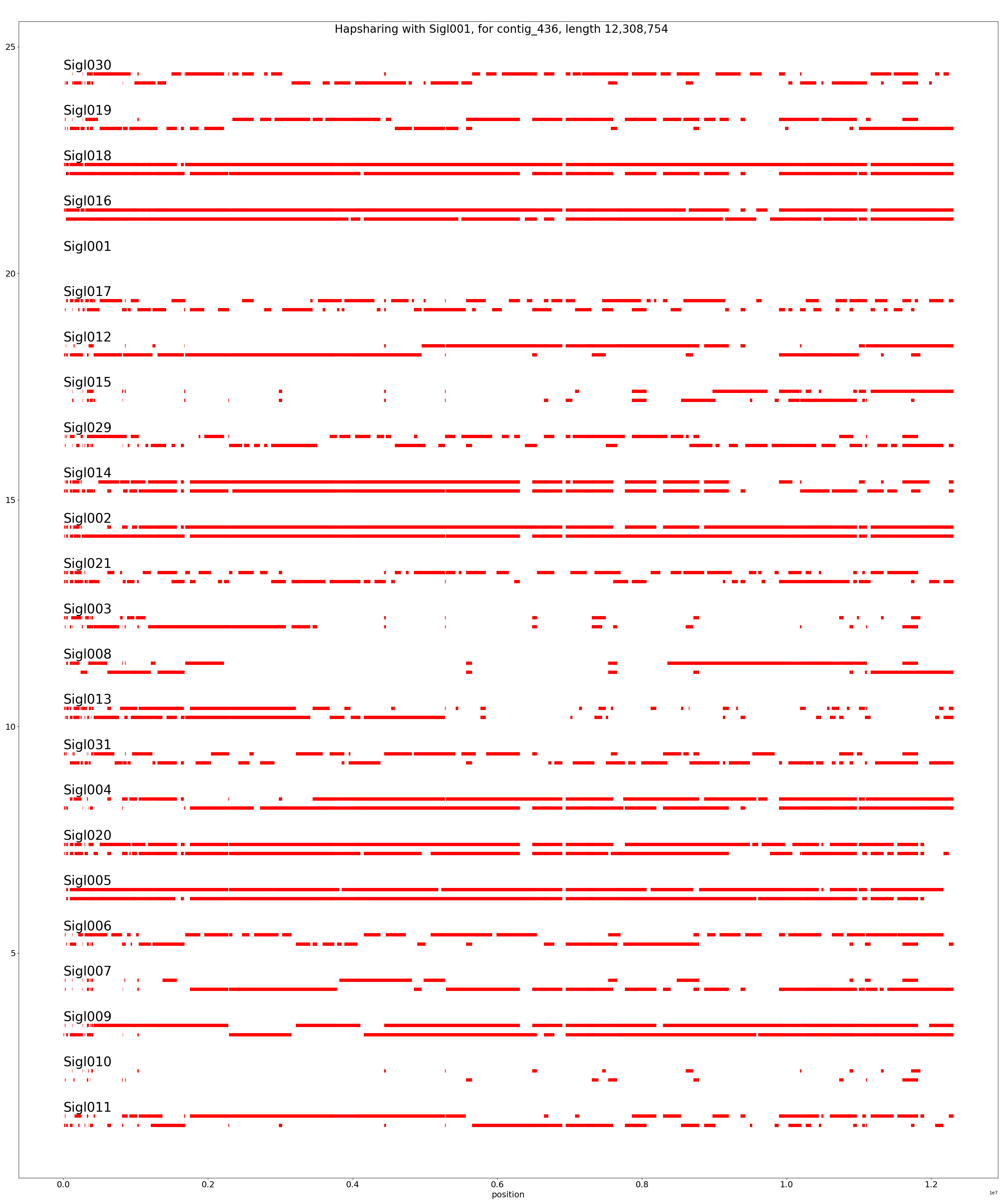

### Hapsharing24_Sigl001_contig_453_0.1.png

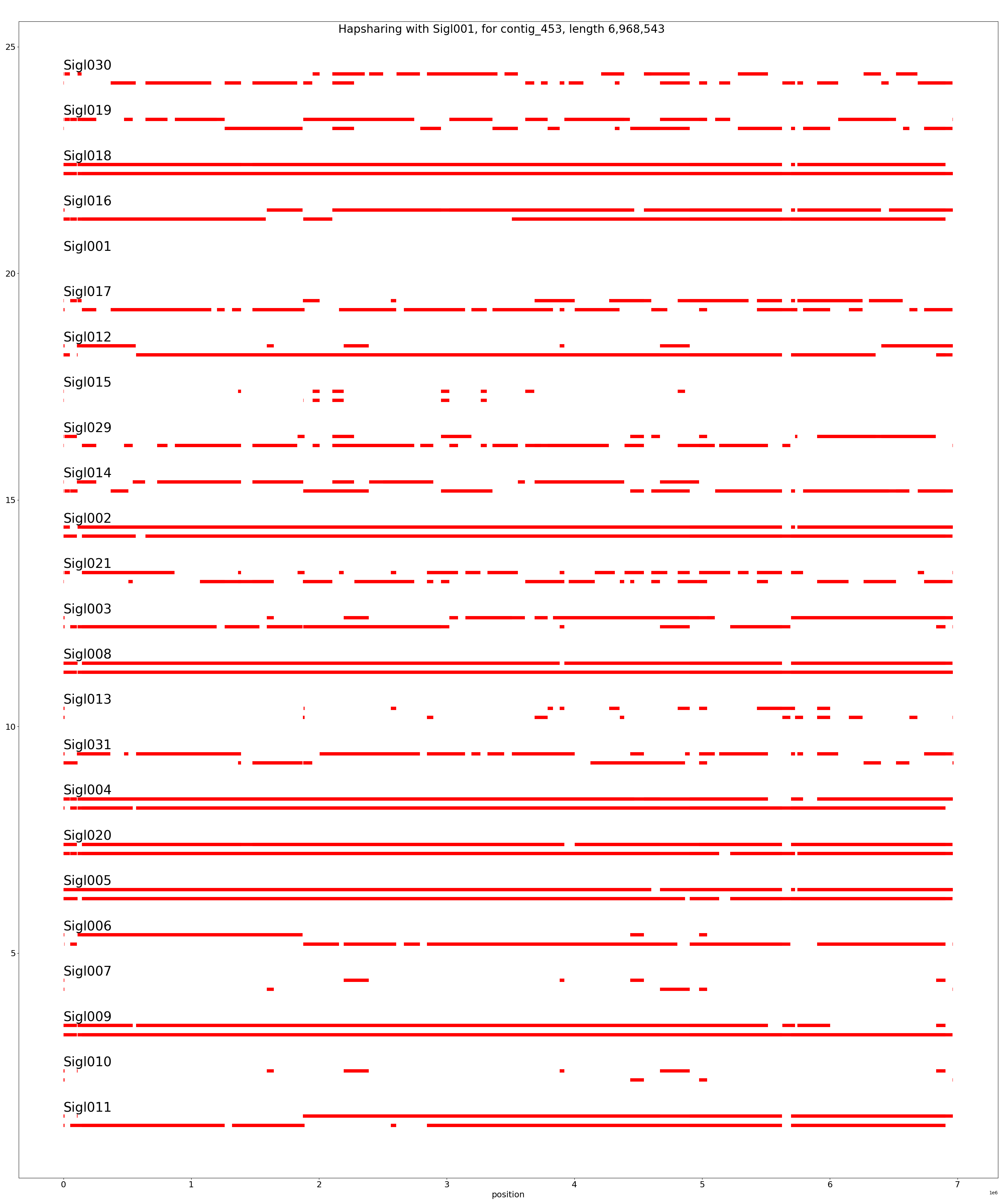

### Hapsharing24_Sigl001_contig_481_0.1.png

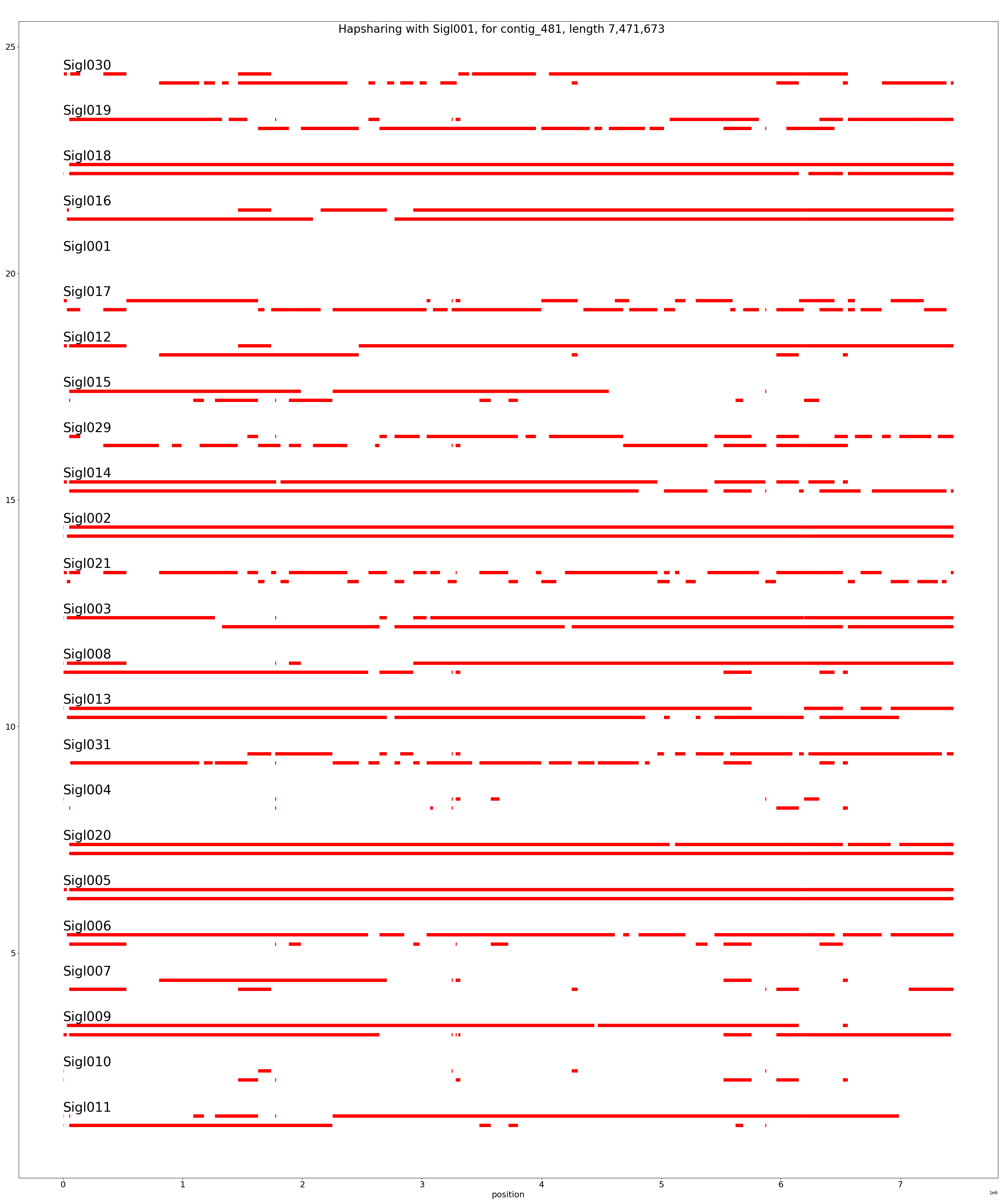

### Hapsharing24_Sigl001_contig_527_0.1.png

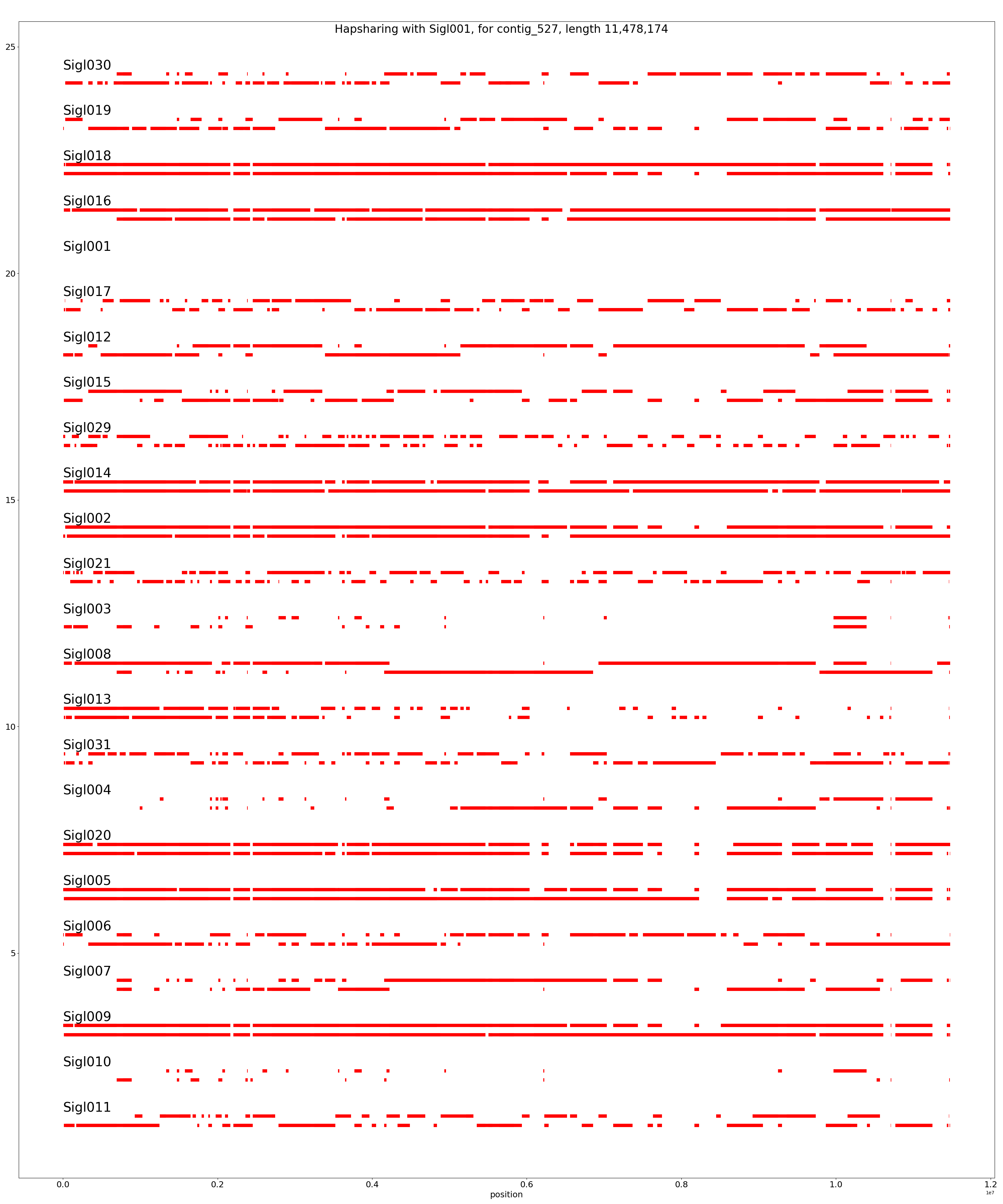

### Hapsharing24_Sigl001_contig_528_0.1.png

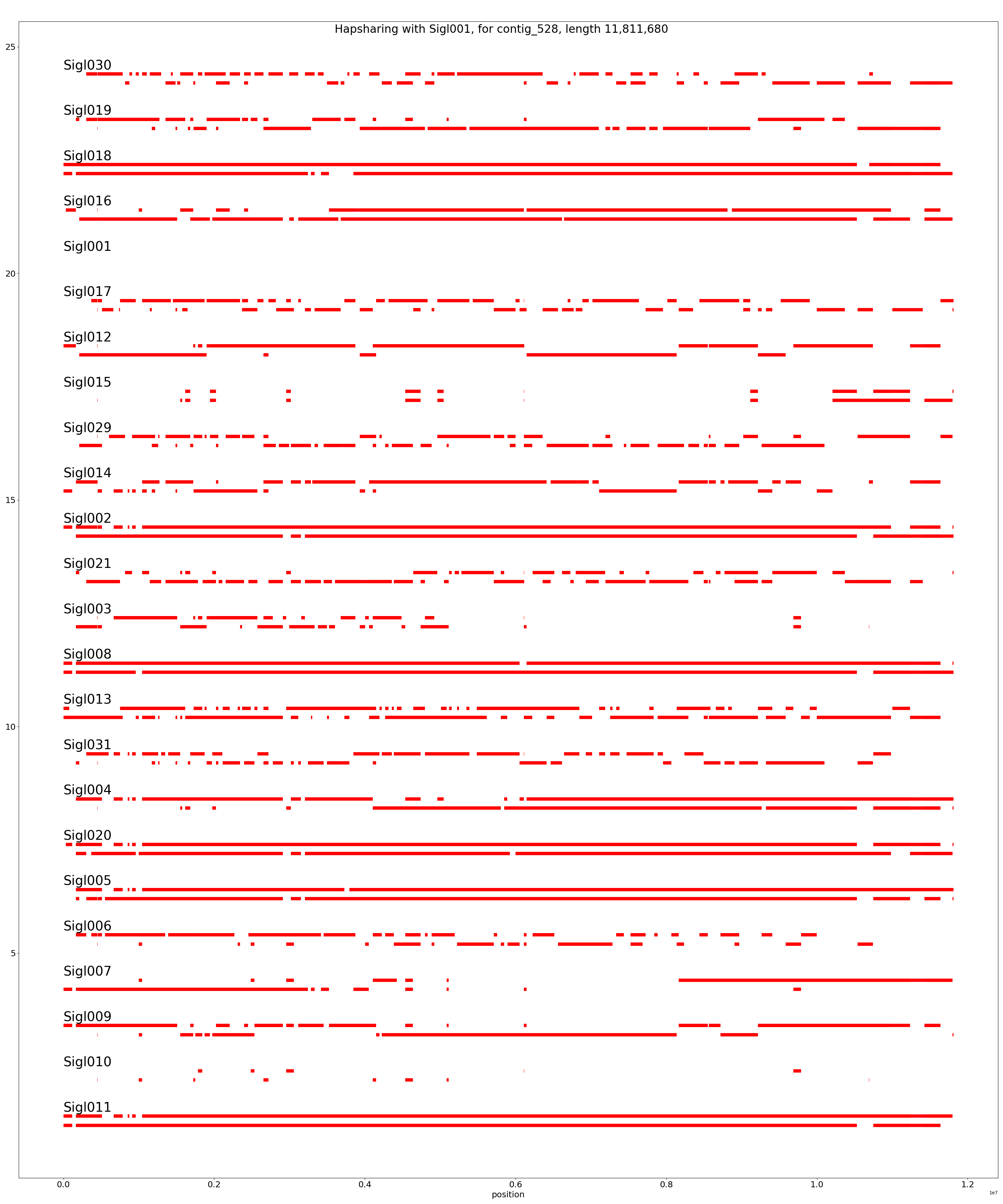

### Hapsharing24_Sigl001_contig_551_0.1.png

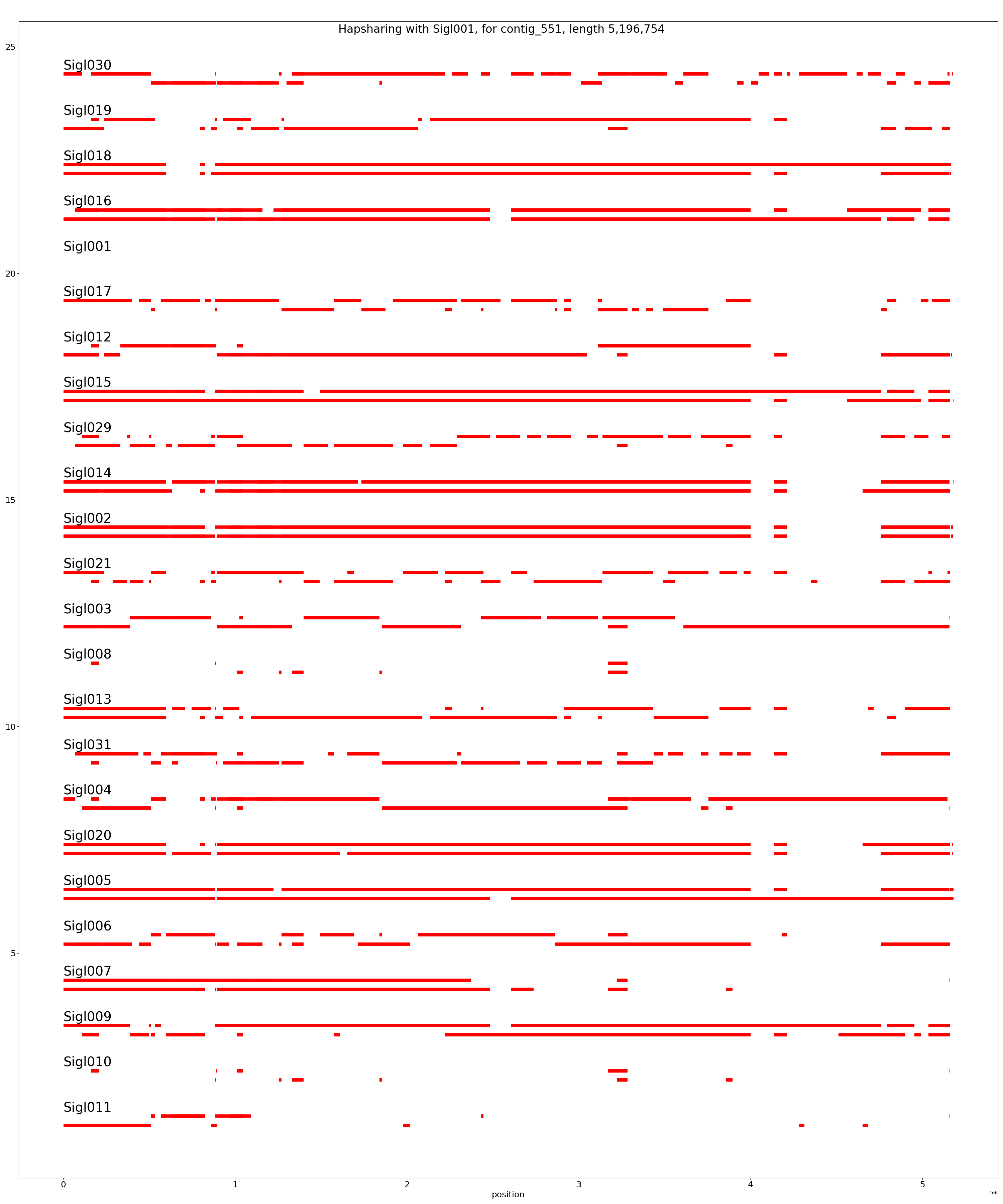

### Hapsharing24_Sigl001_contig_554_0.1.png

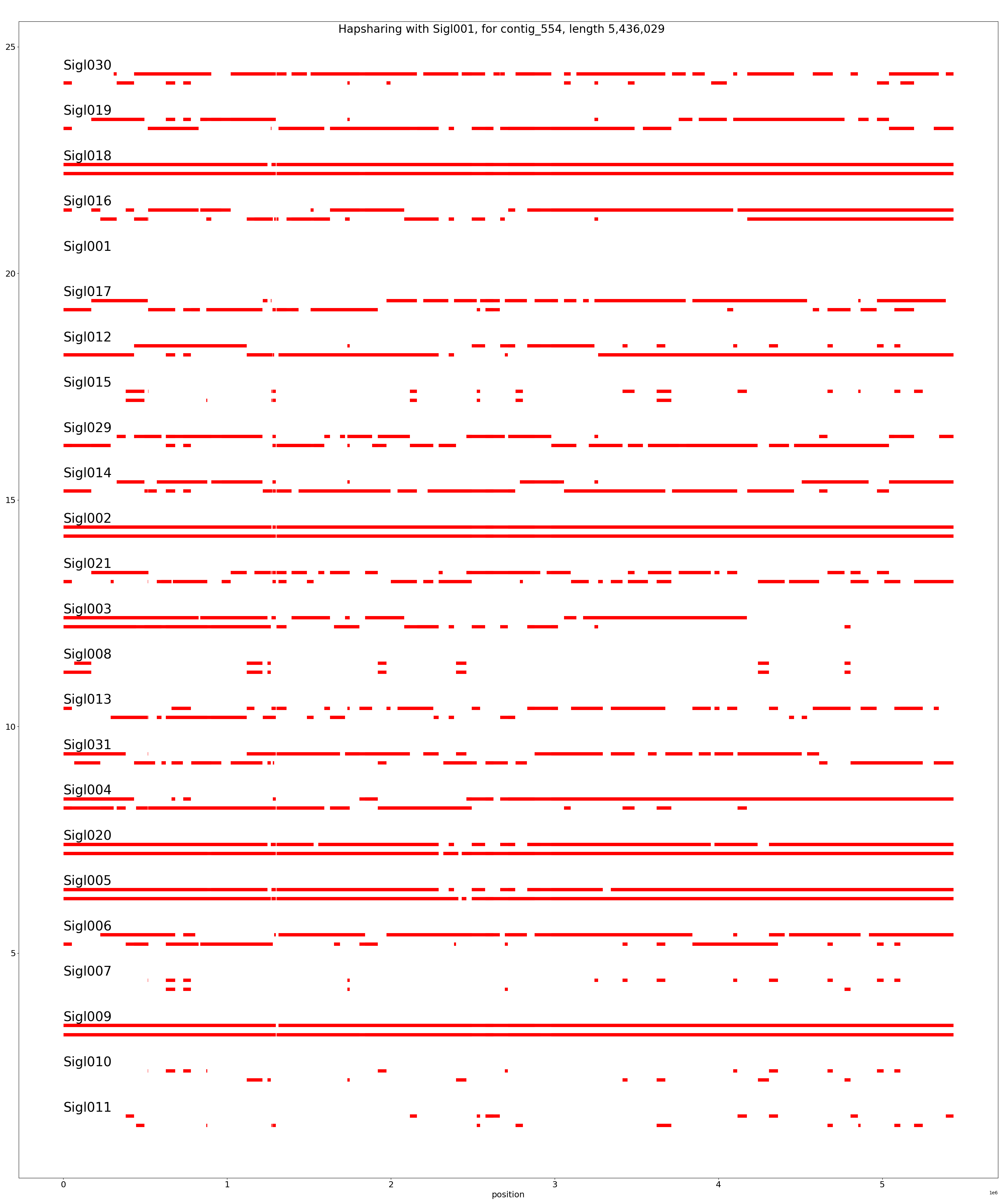

### Hapsharing24_Sigl001_contig_564_0.1.png

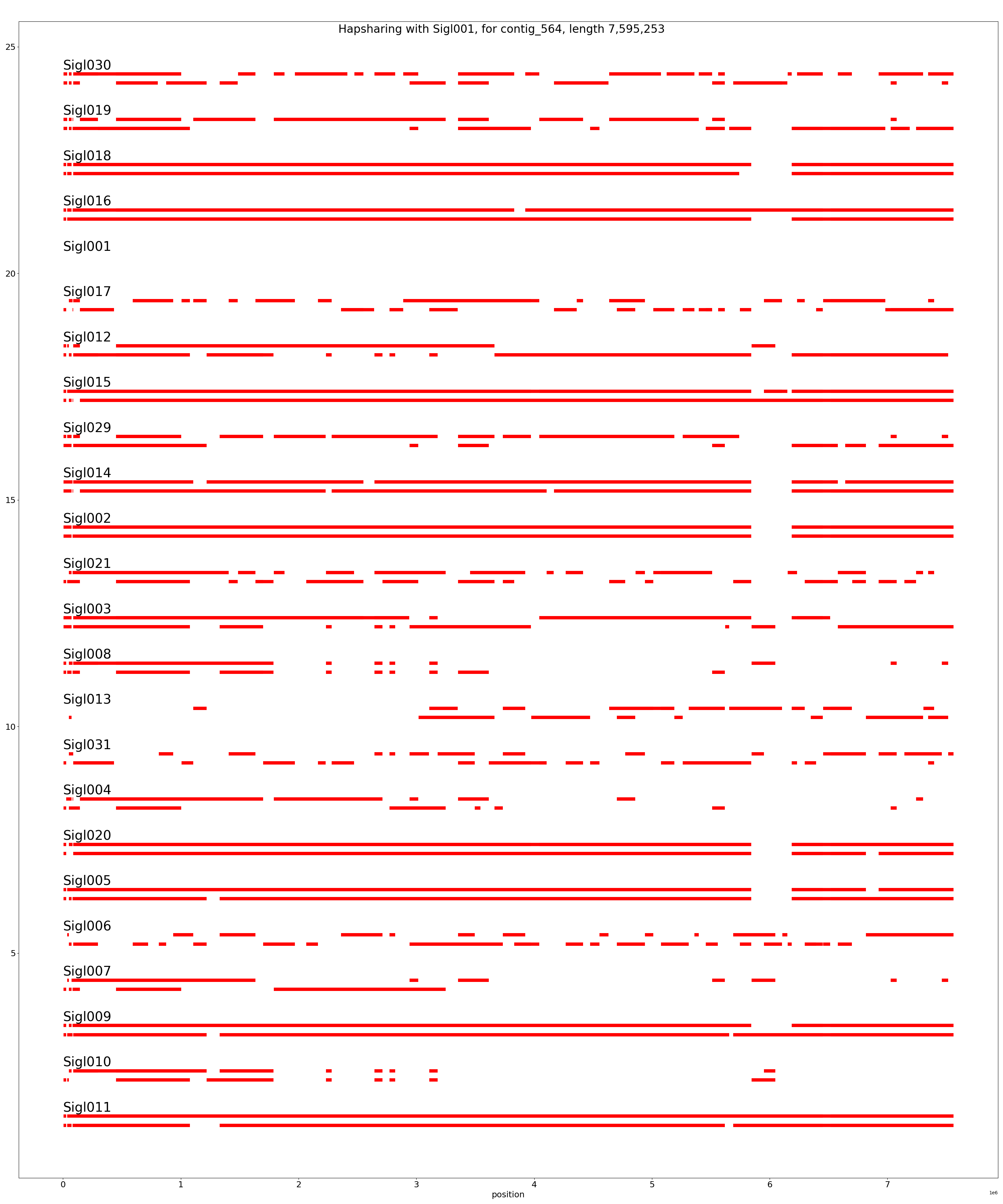

### Hapsharing24_Sigl001_contig_565_0.1.png

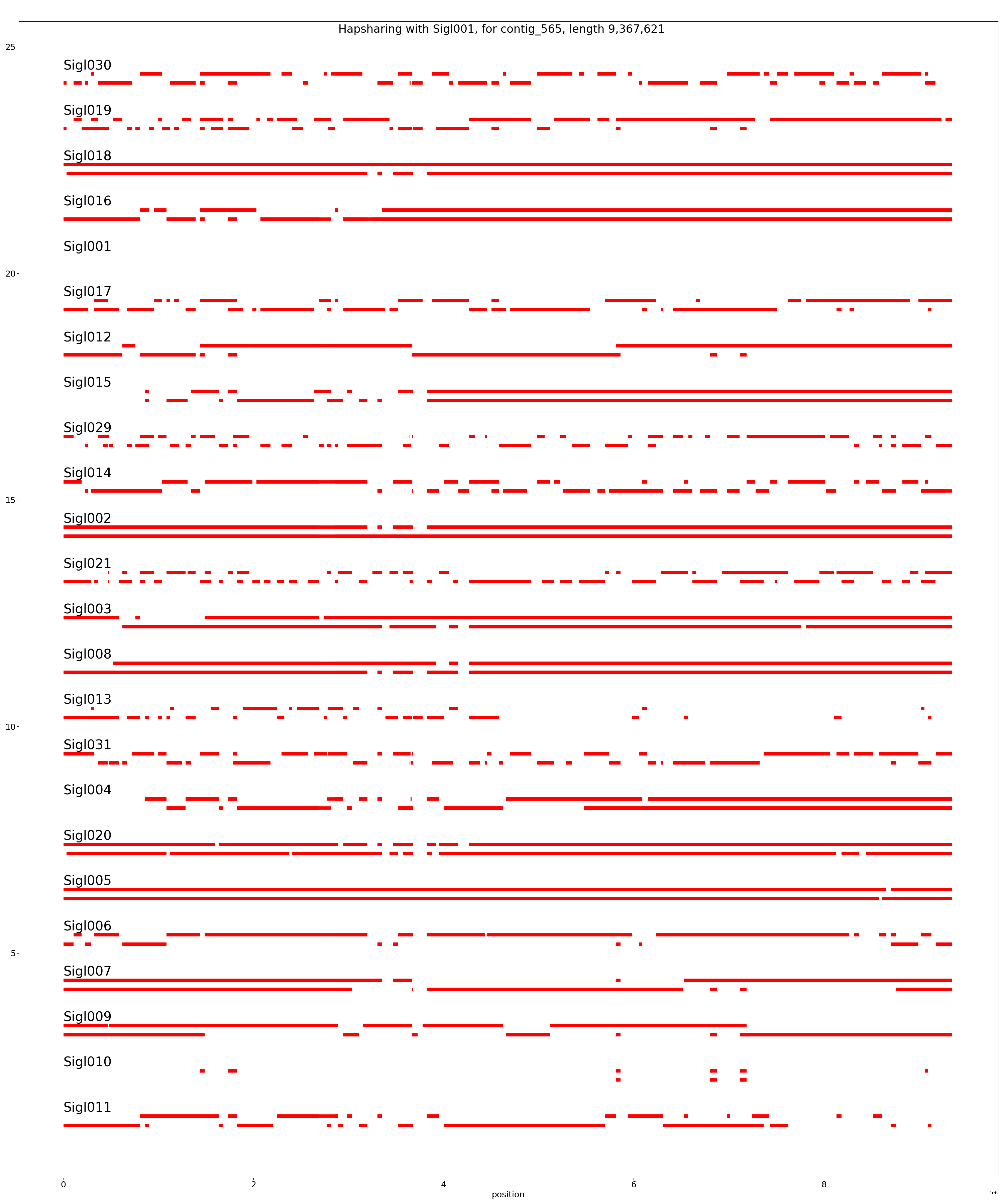

### Hapsharing24_Sigl001_contig_582_0.1.png

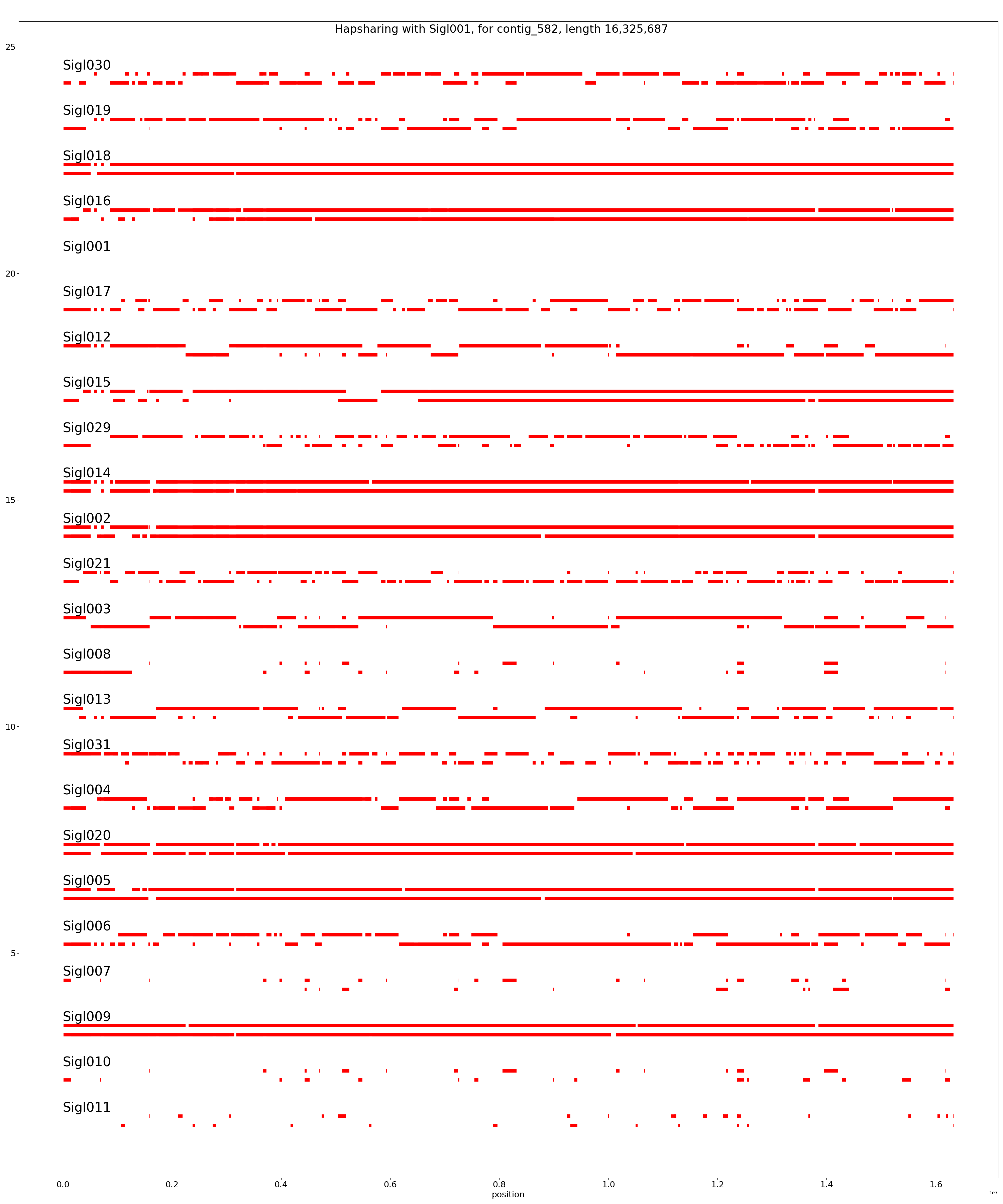

### Hapsharing24_Sigl001_contig_583_0.1.png

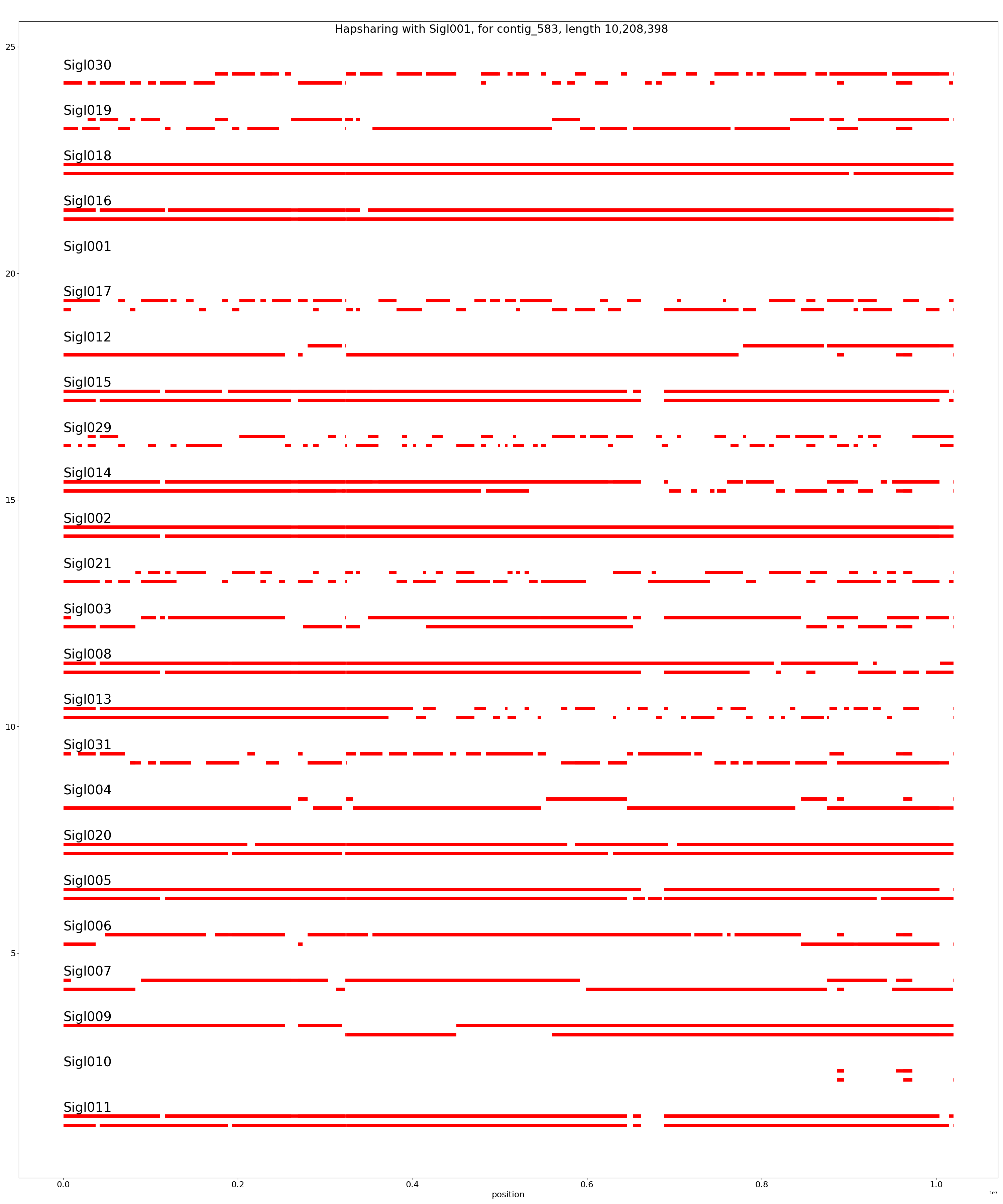

### Hapsharing24_Sigl001_contig_585_0.1.png

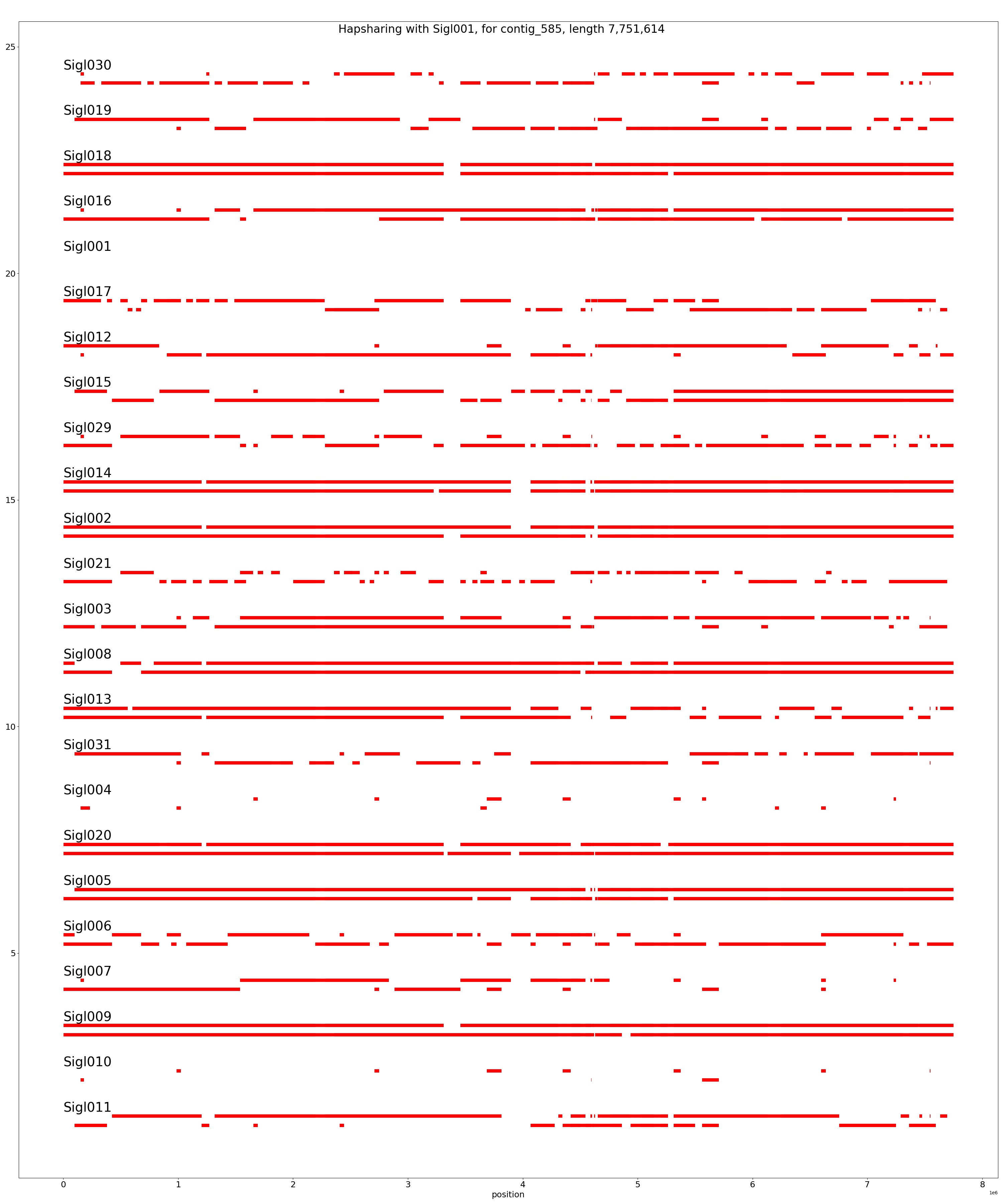

### Hapsharing24_Sigl001_contig_591_0.1.png

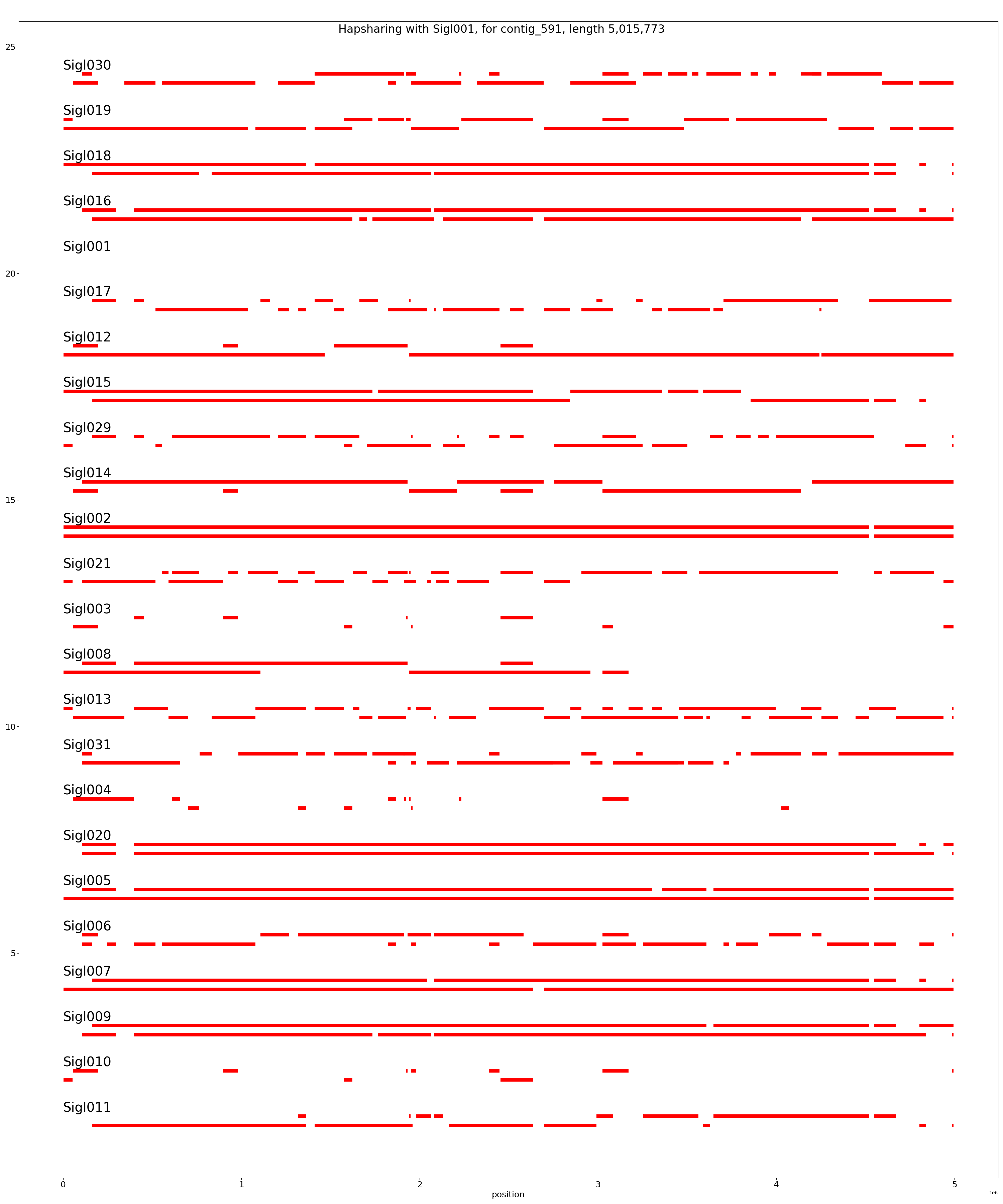

### Hapsharing24_Sigl001_contig_600_0.1.png

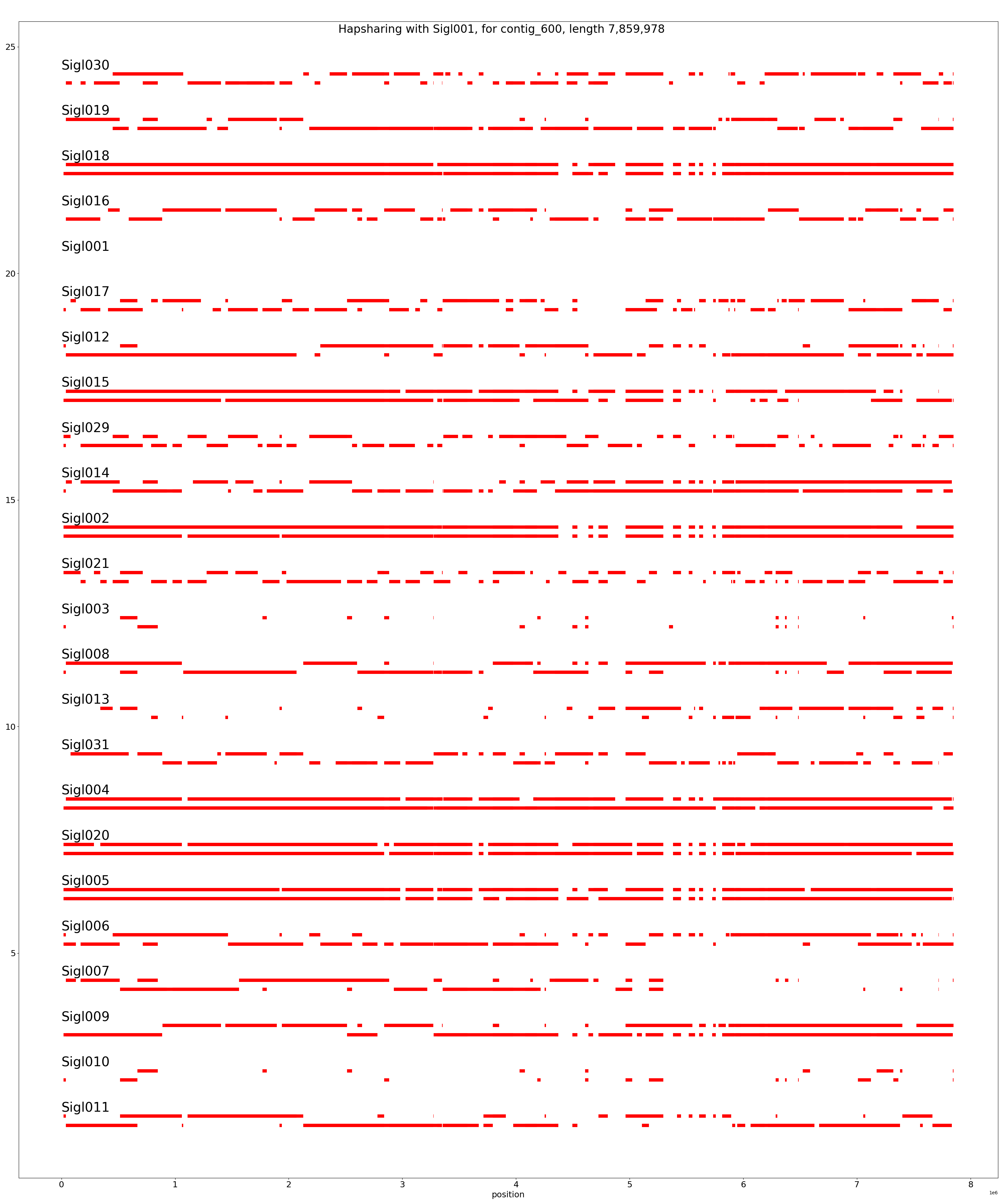

### Hapsharing24_Sigl001_contig_1078_0.1.png

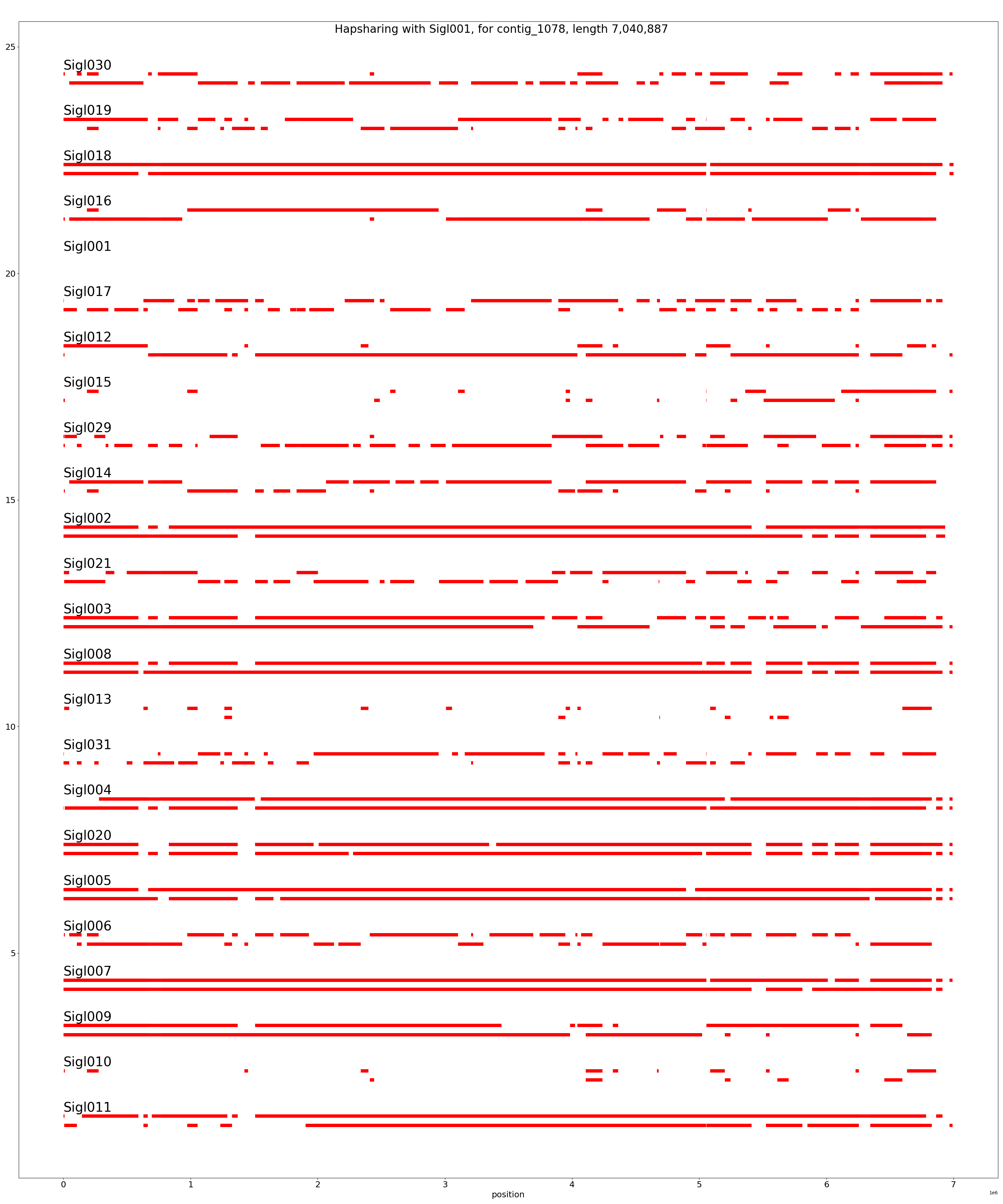

### Hapsharing24_Sigl001_contig_1215_0.1.png

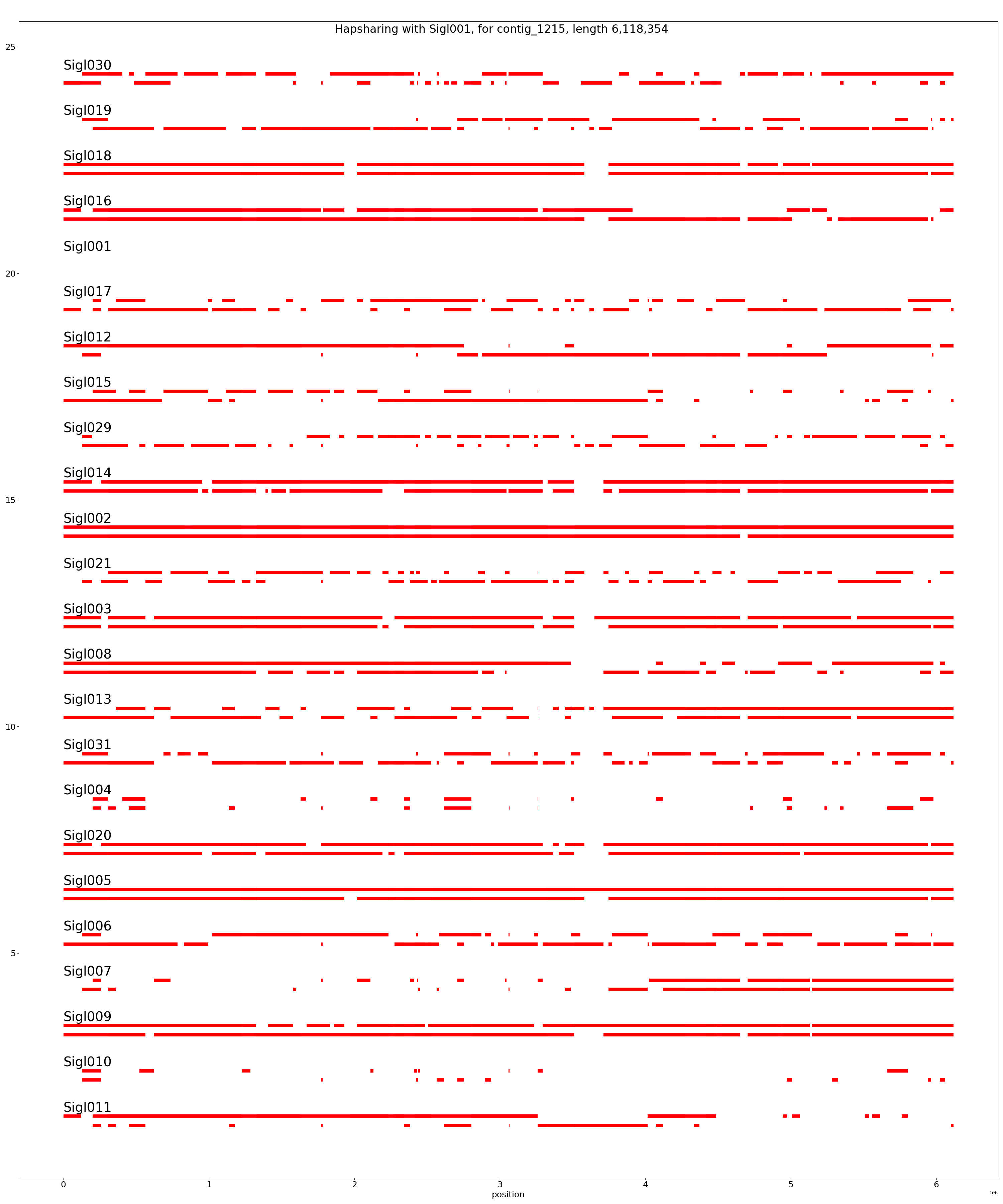

### Hapsharing24_Sigl001_contig_1261_0.1.png

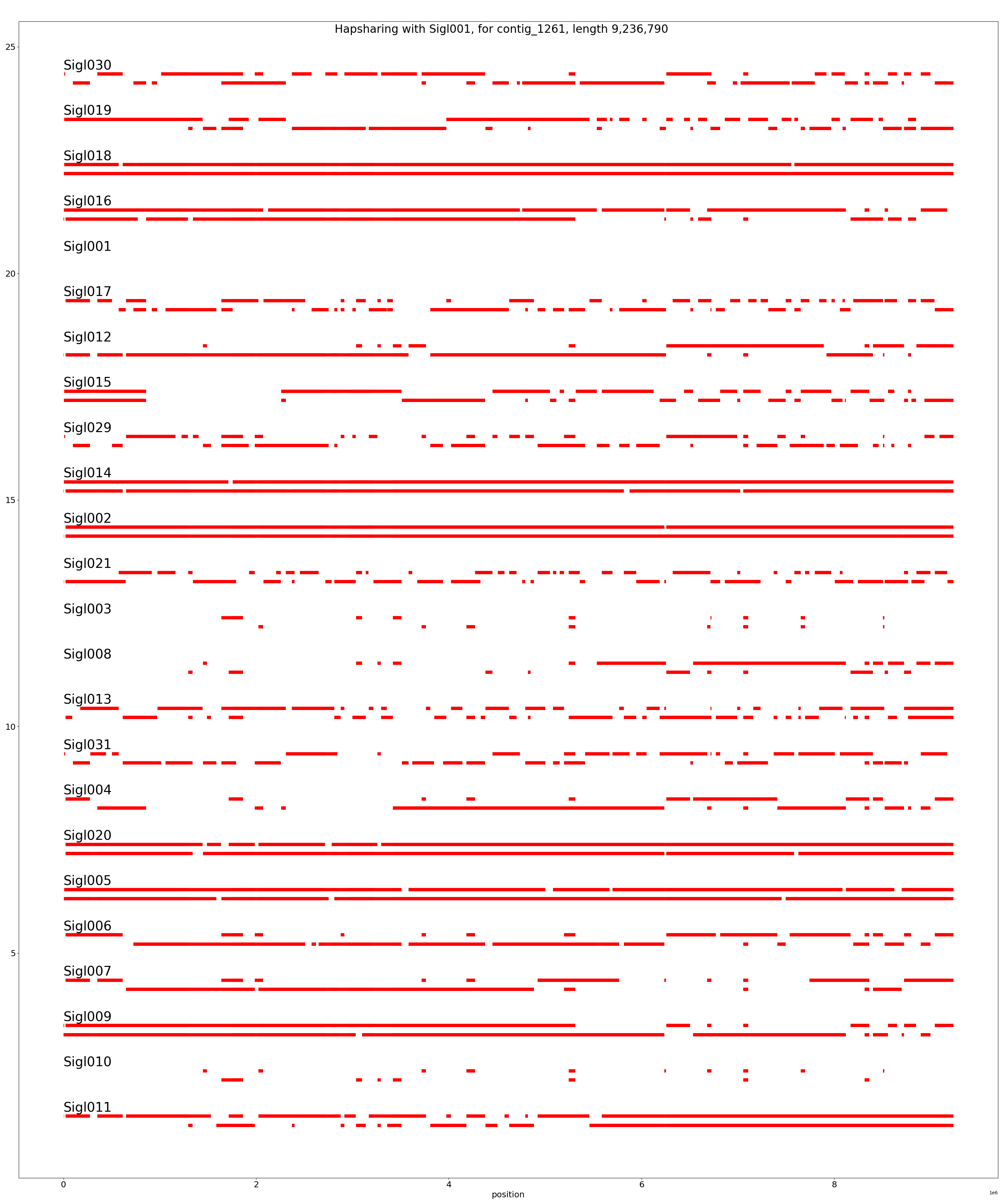

### Hapsharing24_Sigl001_contig_1305_0.1.png

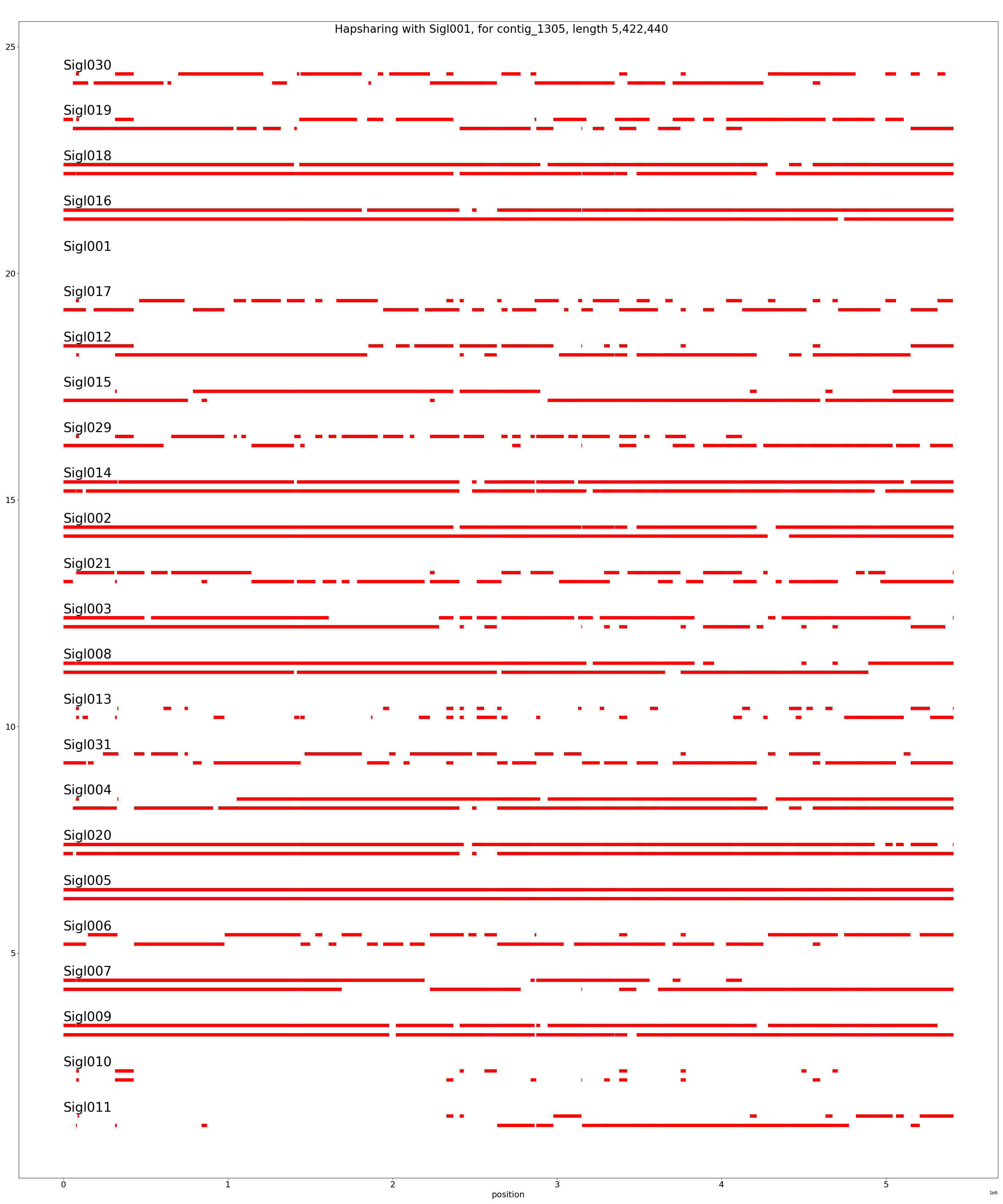

### Hapsharing24_Sigl001_contig_1343_0.1.png

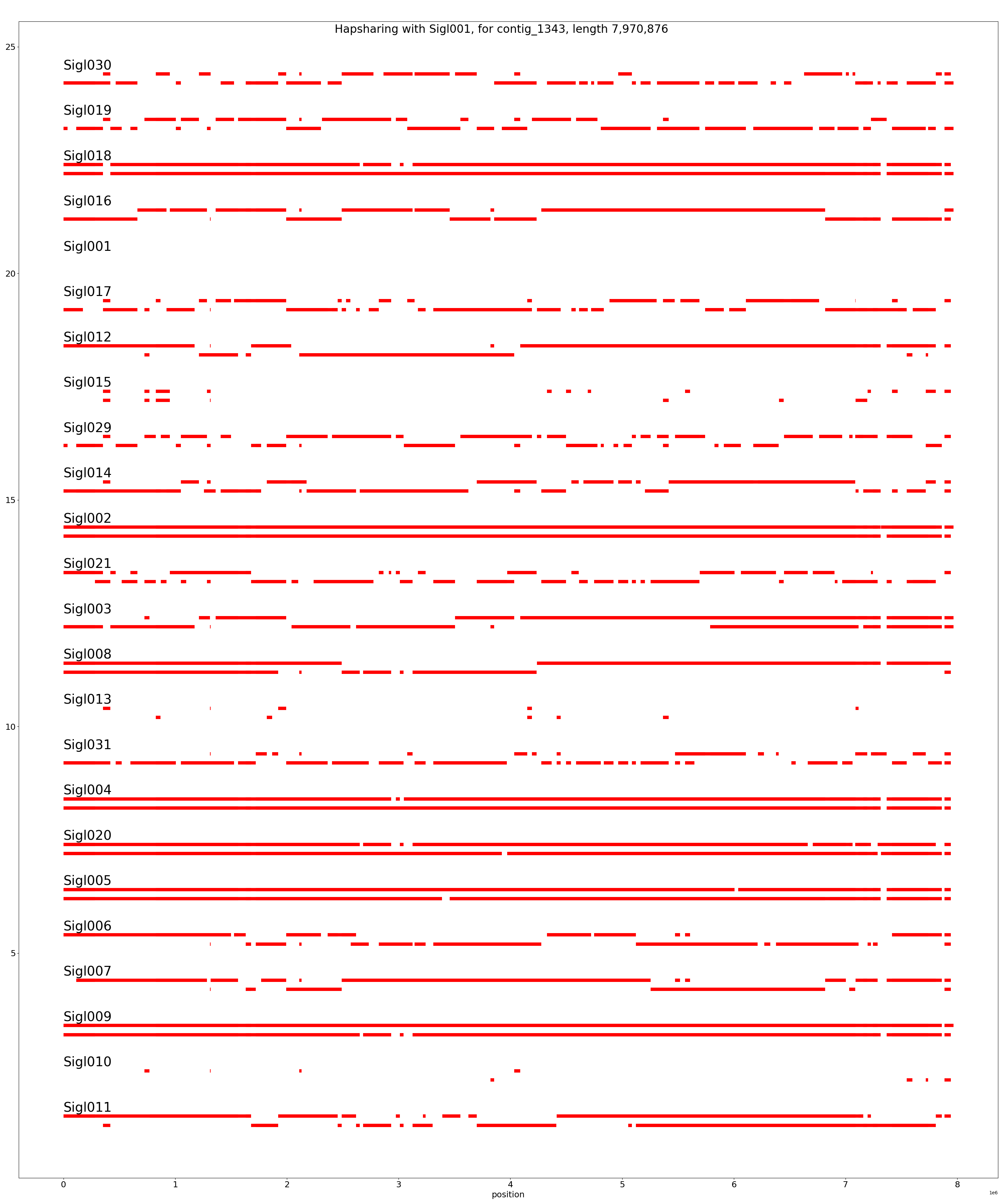

### Hapsharing24_Sigl001_contig_1369_0.1.png

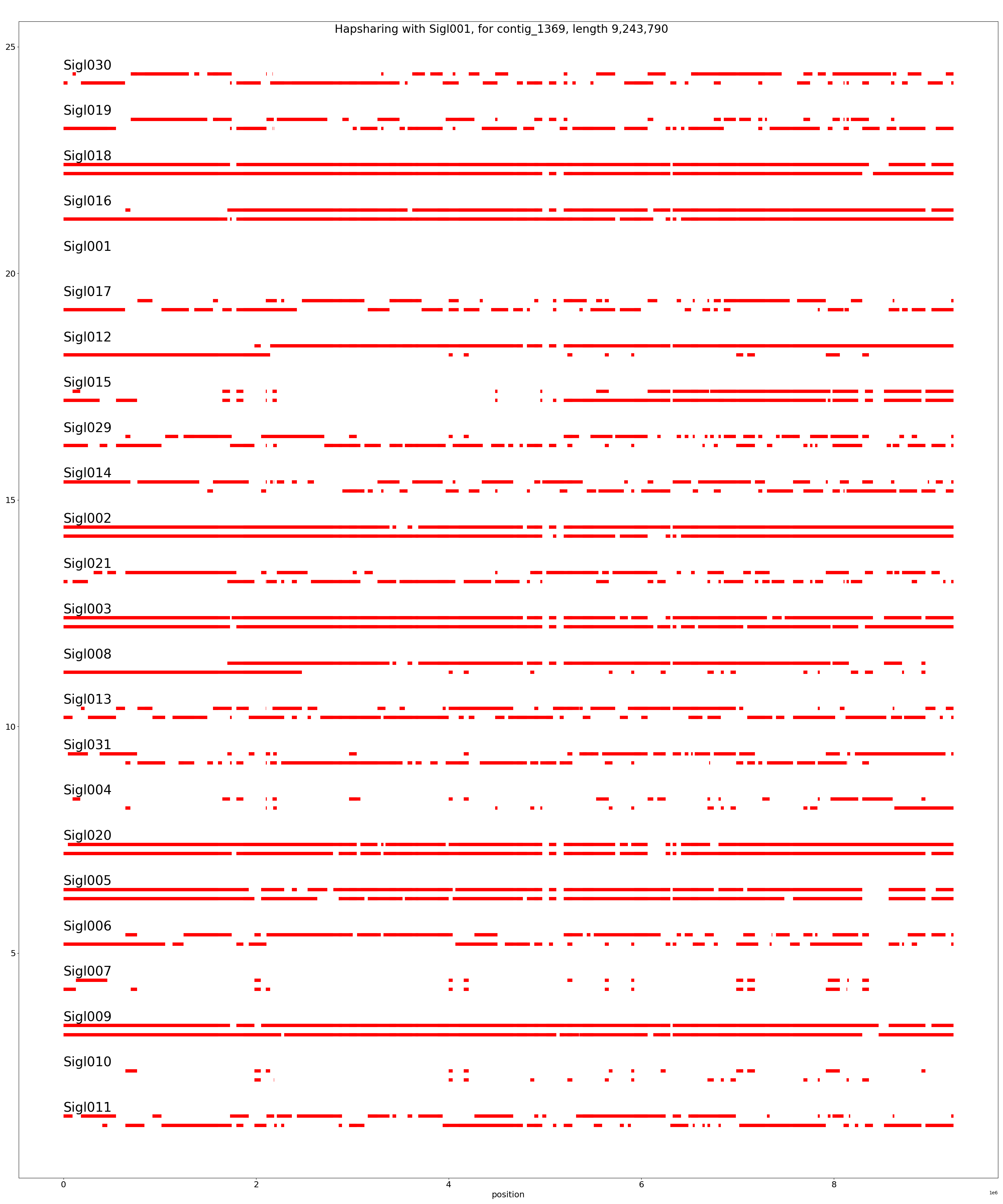

### Hapsharing24_Sigl001_contig_1388_0.1.png

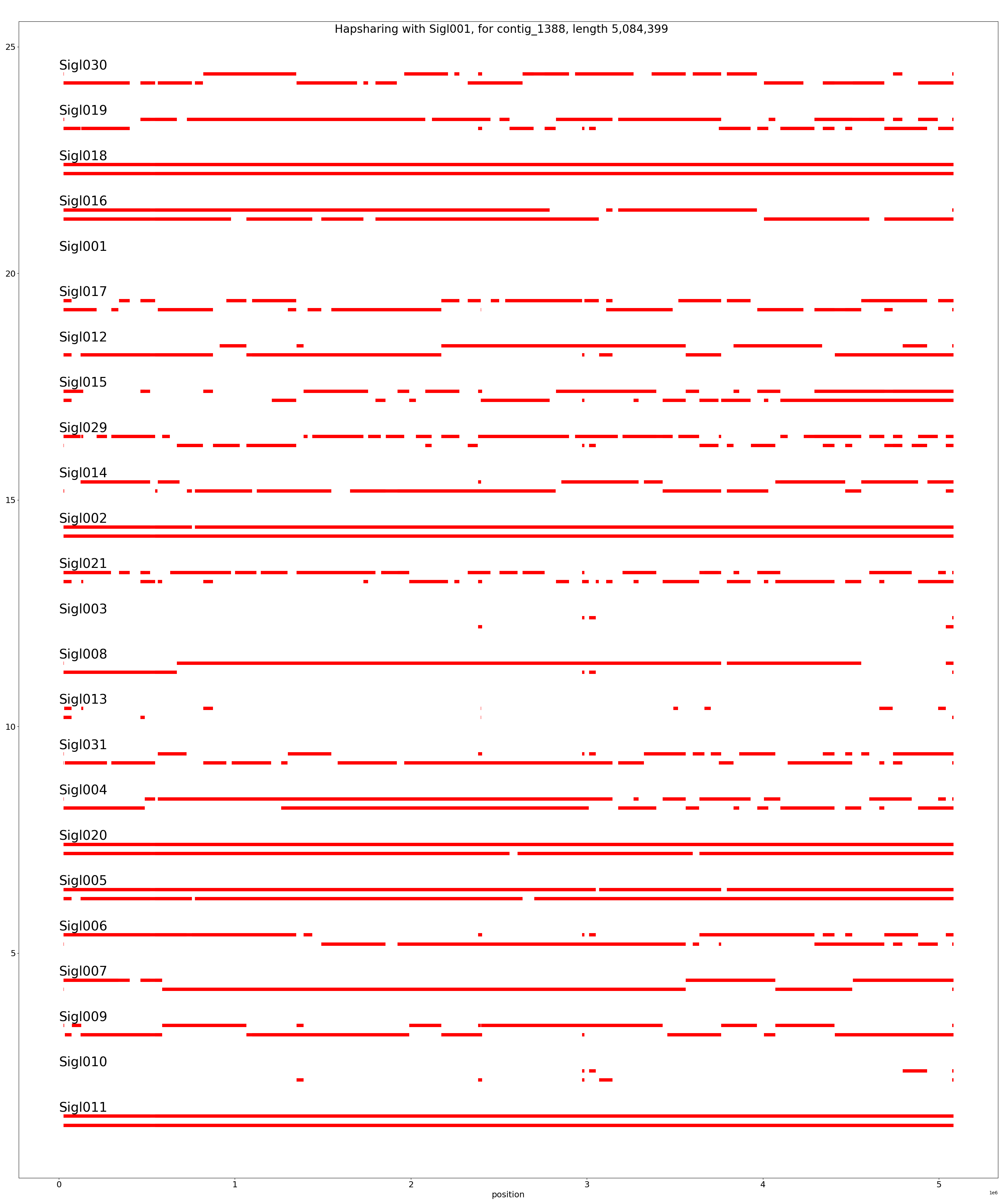
